# Correctness signals enable scalable human verification for AI-driven science

**DOI:** 10.64898/2026.12.15.774295

**Authors:** Chase Armer, Yiren Hou, Yimeng Cai, Linghang Kong, Bhramar Mukherjee, Mohammed AlQuraishi, Tian Gu

**Affiliations:** Department of Systems Biology, Columbia University, New York, USA; Department of Biostatistics, Yale School of Public Health, New Haven, CT, USA; Department of Biostatistics, Columbia Mailman School of Public Health, New York, USA; Center for Data Science, New York University, New York, NY, USA

## Abstract

Large language models (LLMs) offer new opportunities to accelerate scientific discovery, yet their reported capabilities have not translated into broad adoption across scientific workflows. A central barrier is the lack of scalable human verification: in fields where outputs cannot be checked automatically, reviewing every LLM output forfeits the efficiency gains, whereas reviewing none compromises scientific rigor. We introduce signal-guided oversight, a framework that uses four easily computable correctness signals to rank LLM outputs by their likelihood of error and concentrate human review on those most likely to be wrong. We evaluated 10 LLMs across the stages of one systematic review of long COVID, from screening through meta-analysis, using human reviewer decisions as the reference. The fraction of outputs requiring review varied by model, signal, and task. For example, we ranked 300 abstracts from lowest to highest GPT-5 confidence. The first 164 (54.7%) contained 35 of 38 errors relative to human abstract screening. When we used final inclusion after full-text screening as the reference, the first 140 (46.7%) contained 26 of 28 errors. If each abstract takes the same time to check, reviewing either subset would take about half as long as reviewing all 300. We did not measure reviewer time. At abstract screening, self-reported confidence was a stronger predictor of correctness in more capable models. These findings suggest that ranking outputs by error risk can help researchers prioritize human review. Whether comparable gains extend to other topics and scientific workflows remains to be tested.

## Introduction

Large language models are creating new opportunities to accelerate scientific discovery by automating complex research tasks that historically required specialized expertise. High-profile applications have been demonstrated across laboratory automation and instrument control [1–12], scientific discovery agents [13–18], objective-driven computational research [19–22], bioinformatics and omics [23–28], literature mining and database curation [29–36], and evidence synthesis [37–41]. The extent to which these capabilities have translated into novel scientific discoveries, however, has differed markedly across fields. In mathematics and theoretical computer science, LLMs have yielded record-setting constructions, new algorithms, and verified solutions to open problems and long-standing conjectures [42–47]. These domains support strong verification: programs can be evaluated objectively, proofs formally checked, and constructions validated by exact computation. By contrast, outputs from most other scientific fields cannot be verified automatically, such as those involving experimental design, data interpretation, or evidence synthesis. Despite prominent published examples of LLM-enabled workflows in these fields [1,2,14,16,26,30], broader scientific adoption has lagged behind reported capabilities, with use limited to manuscript writing and editing [48–51] rather than the workflows driving discovery.

This gap between demonstrated capability and real-world scientific adoption reflects two primary barriers. First, scientists lack a practical way to identify which LLM-generated outputs require human review. Most publications exploring LLM automation in science remain capability demonstrations or benchmarks that report average success rates across tasks. Yet the central concern for scientists is not whether LLMs perform well on average, but whether they can stand behind a specific LLM-generated output used in published research. Without a method for assessing the reliability of individual outputs, scientists face an untenable choice: verify every output and eliminate the labor savings, or verify none and allow unaudited outputs into the scientific record.

Second, responsibly incorporating LLMs into scientific workflows requires more than proof-of-principle demonstrations: practitioners need robust, domain-specific evidence for selecting models and balancing accuracy against cost. There is an ever-growing list of LLMs to choose from, alongside techniques for improving performance through model ensembles and repeated sampling [52–54]. The relative accuracy and cost of these options vary across tasks, yet the empirical data needed to inform their use in a given scientific workflow are too often unavailable.

To address the need for human verification of LLM outputs, we introduce *signal-guided oversight* (Fig. 1a), a framework that concentrates human attention on the LLM outputs most likely to be wrong. The framework rests on four easily computable metrics, which we term correctness signals, that reliably distinguish correct answers from incorrect ones. Ranking outputs by these signals enables a new mode of human-LLM collaboration: models perform research tasks at scale, while humans review only the subset of outputs most likely to contain errors. This approach aims to reduce the number of outputs that require manual checking.

**Figure 1:**
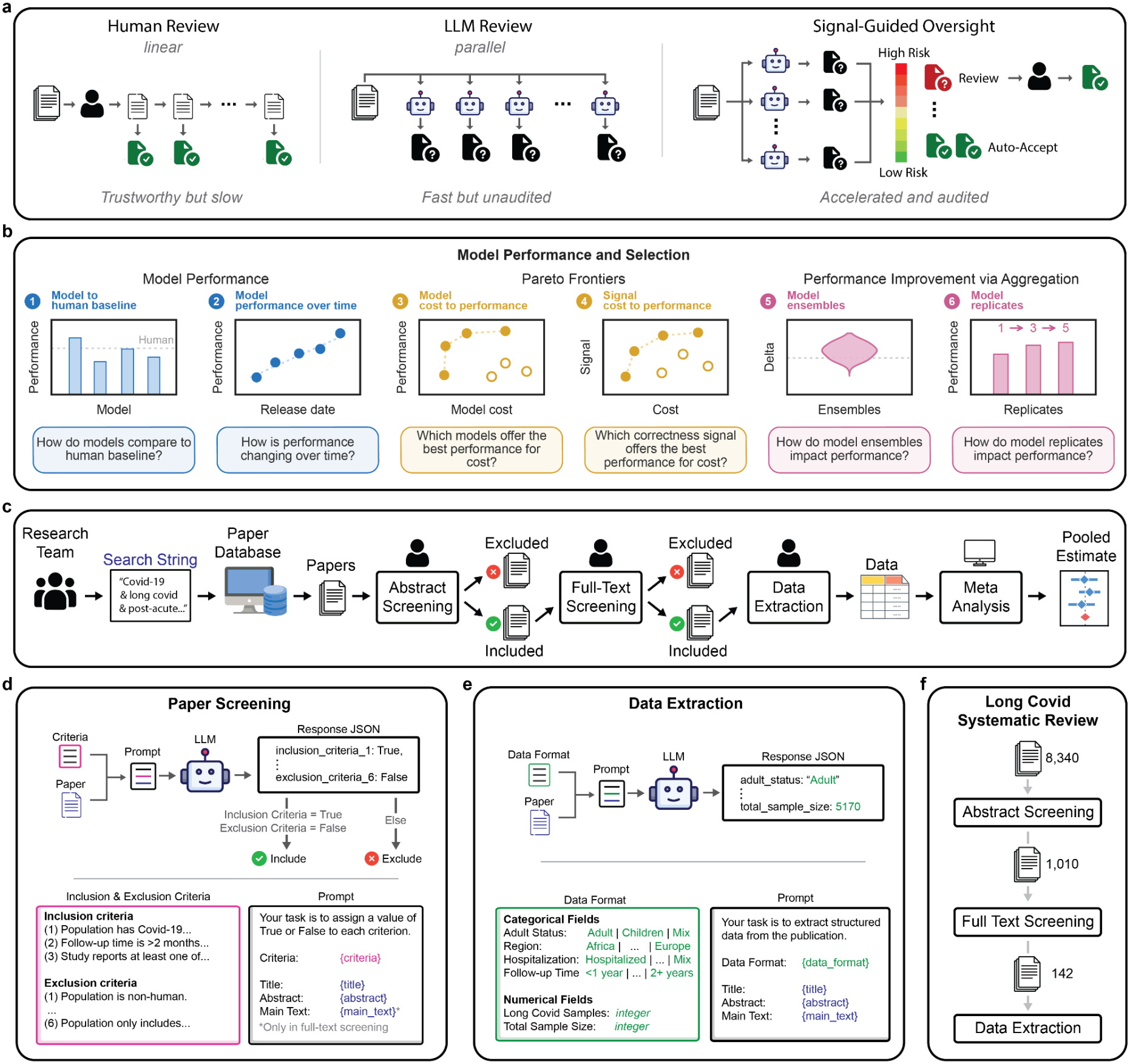
Signal-guided oversight and model evaluation in systematic reviews. **(a)** Comparison of human review, LLM review, and signal-guided oversight. Models process papers in parallel; signal-guided oversight ranks outputs by estimated error risk and directs human review to high-risk cases. **(b)** Framework for evaluating model performance against human baselines and over time, cost–performance Pareto frontiers for models and correctness signals, and gains from model ensembles or repeated sampling. **(c)** Systematic review workflow from literature search through abstract and full-text screening, data extraction, and meta-analysis. **(d)** Model-based screening. The paper and predefined inclusion and exclusion criteria are supplied to the model, which returns binary criterion judgments in structured JSON; a paper is included only when all inclusion criteria are true and all exclusion criteria are false. **(e)** Model-based extraction. The paper and predefined field schema are supplied to the model, which returns a format-constrained JSON object. **(f)** Benchmark sample sizes for the long COVID review after stage-specific filtering. We evaluated 8,340 abstracts, 1,010 full texts, and 142 publications for data extraction.

We evaluate signal-guided oversight in the context of systematic reviews. Systematic reviews are structured syntheses of research findings across published literature and serve as the cornerstone of meta-analyses, clinical guidance, and public health policy. Working with the authors of a systematic review of long COVID [55], we evaluated 10 LLMs across the review pipeline. When we ranked abstracts by GPT-5’s reported confidence, roughly half the records contained more than 90% of its errors whether we compared the model’s decisions with human abstract screening or final inclusion after full-text screening. The potential time savings depend on how long reviewers spend checking the flagged records.

Alongside signal-guided oversight, we establish a domain-specific evidence base for selecting models, improving performance, and balancing accuracy against cost across the systematic review pipeline (Fig. 1b).

While previous studies have largely evaluated individual stages of the review pipeline [37–39,56–63], or, when spanning multiple stages, have generally tested one model per stage [40,41,64,65], we provide the first cross-generational evaluation of LLM performance across the full systematic review pipeline. By benchmarking 10 models spanning multiple model families and release periods, we trace the trajectory of improvement across screening, extraction, and meta-analysis. We also evaluate multiple techniques for combining model outputs to improve accuracy and construct cost–performance analyses across models and correctness signals, defining Pareto frontiers for each stage. Together, these analyses move the field beyond isolated proof-of-concept demonstrations toward the responsible use of LLMs in systematic review.

At abstract screening, the ability of self-reported confidence to distinguish correct from incorrect decisions correlated strongly with the Artificial Analysis Intelligence Index [66] across models (Pearson r = 0.87 using human abstract-screening decisions and 0.88 using final inclusion decisions). Each model completed the benchmark pipeline, starting with 8,340 abstracts, in under 30 minutes. This runtime excludes human verification and cannot establish how much time a research team would save in practice.

## Results

### LLM performance across review stages

A systematic review follows a structured workflow (Fig. 1c). Researchers first formulate a research question and develop a review protocol defining study inclusion and exclusion criteria and a database search strategy. The resulting search may yield hundreds to thousands of candidate publications, which are then processed through four sequential stages: (1) abstract screening, in which titles and abstracts are evaluated against the inclusion criteria; (2) full-text screening, in which the complete manuscripts of included studies are reassessed against the same criteria; (3) data extraction, in which predefined variables of interest are recorded from each included study; and (4) meta-analysis, in which the extracted values are synthesized using standard statistical methods to produce pooled effect estimates.

We evaluated LLM performance across all stages of the systematic review pipeline, including abstract screening, full-text screening, structured data extraction, and downstream meta-analysis (Figs. 2–5). At each screening stage, we provided each LLM with the relevant publication text and prespecified inclusion and exclusion criteria. The LLM indicated whether each criterion was met, and a paper was included only if it met all inclusion criteria and no exclusion criteria (Fig. 1d). For data extraction, we provided the LLM with the publication and a predefined list of variables to extract, along with the required format for each response (Fig. 1e). In the original long COVID review, 1,407 of 8,340 records advanced to full-text screening and 442 studies met the inclusion criteria. After applying the stage-specific eligibility criteria described in Methods, we evaluated 8,340 abstracts, 1,010 full texts, and 142 publications for extraction (Fig. 1f).

**Figure 2:**
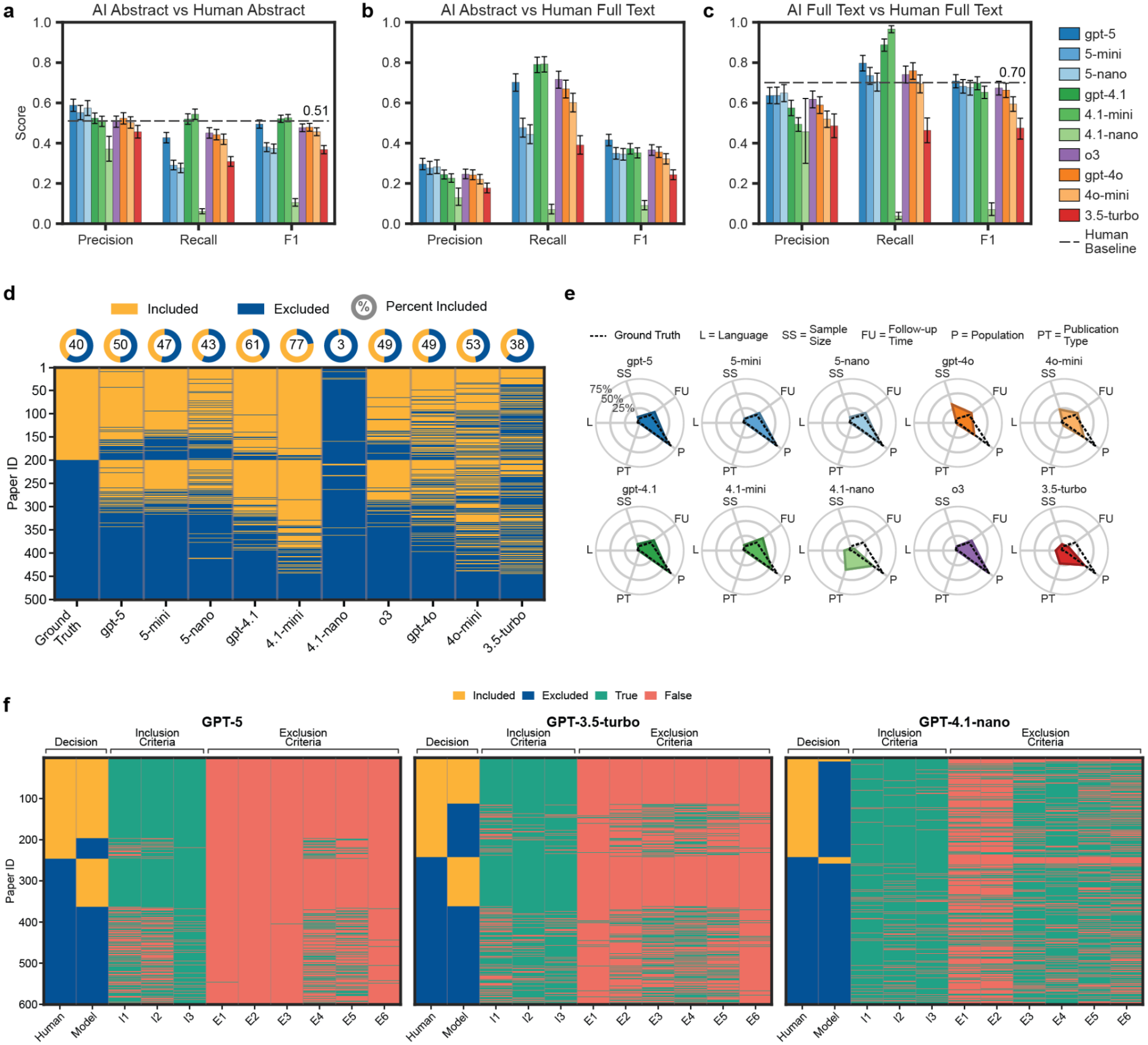
Paper screening at the abstract and full-text stages. **(a to c)** Precision, recall, and F1 score across ten models; error bars show 95% confidence intervals (Jeffreys for precision and recall; parametric bootstrap for F1), and dashed lines show human baselines defined by inter-reviewer agreement, with each reviewer alternately treated as the reference standard. **(a)** Model abstract-screening decisions versus human abstract-screening decisions. **(b)** Model abstract-screening decisions versus downstream human full-text decisions. **(c)** Model full-text decisions versus human full-text decisions. **(d)** Include/exclude decisions for 500 randomly sampled full-text papers. Rows are papers ordered by human decision and number of model-inclusion decisions; columns show human ground truth and ten models. Colors indicate include or exclude, and donuts summarize inclusion rates across all full-text papers. **(e)** Radar plots of exclusion-reason distributions after mapping model criteria to five human categories: population, follow-up time, sample size, language, and publication type. Model assignments are multilabel and normalized over assigned labels; the dashed line shows the single-label human distribution. **(f)** Criterion-level decisions for GPT-5, GPT-3.5-turbo, and GPT-4.1-nano. Columns show human ground truth, the model’s final decision, three inclusion criteria, and six exclusion criteria; colors indicate binary outcomes.

**Figure 3:**
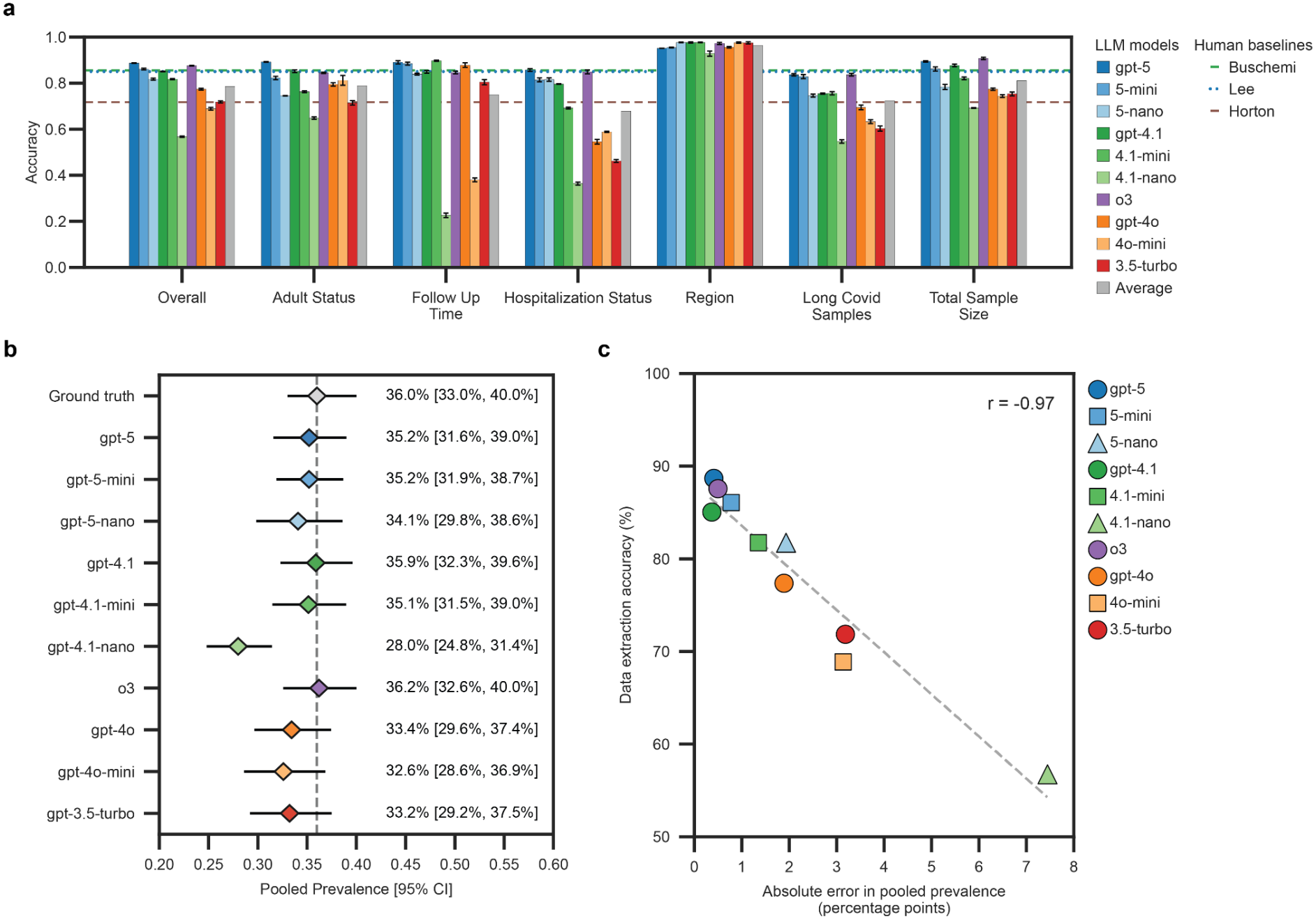
Data extraction and meta-analysis. **(a)** Structured data-extraction accuracy for ten models versus human ground truth, overall and across six fields; gray bars show the ten-model mean. Error bars show the standard error across replicate-combination accuracies from independent runs. Dashed lines show upper-bound human accuracies reported in reproducibility studies: Buscemi et al. (0.855), Li et al. (0.850), and Horton et al. (0.717). **(b)** Forest plot of pooled long COVID prevalence inferred from each model’s extracted data versus the manually curated estimate. Diamonds denote pooled prevalence, horizontal lines show 95% confidence intervals, and values at right report both. Human ground truth is gray at top; the dashed vertical line marks its pooled mean. **(c)** Overall extraction accuracy versus absolute error in pooled prevalence. Color denotes model family, and shape distinguishes standard, mini, and nano variants. The dashed line is the linear fit; Pearson r is shown.

**Figure 4:**
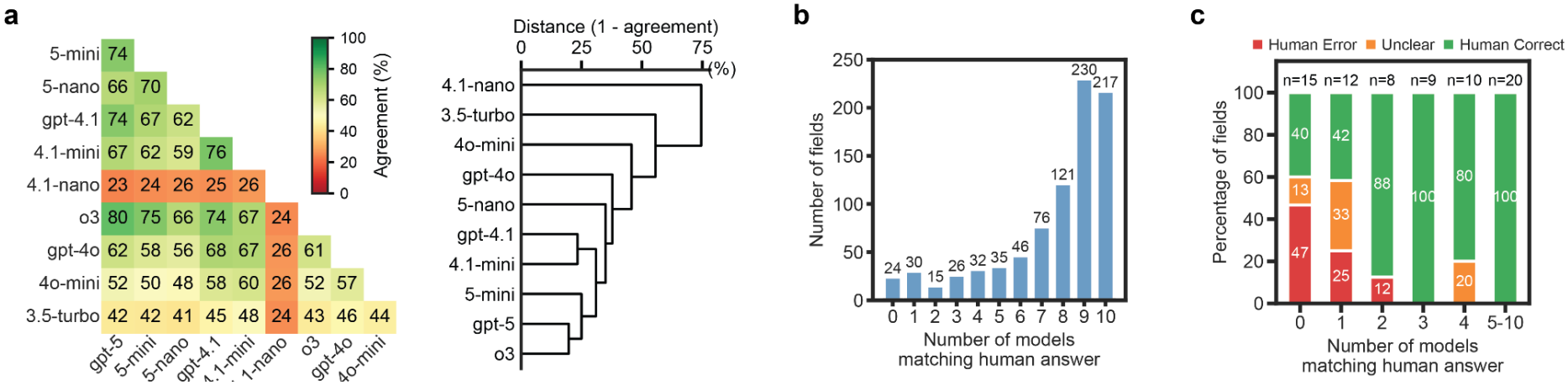
Model clustering and human–model discrepancies. **(a)** Combined-stage cross-model similarity across abstract screening, full-text screening, and data extraction. Left, lower-triangular heatmap of pairwise similarity. Screening similarity is the Jaccard overlap between sets of included papers. Extraction similarity is exact agreement across six fields after collapsing each model’s replicate values to their per-paper mode. The combined matrix is the mean of the three stage-specific matrices. Right, average-linkage hierarchical clustering (UPGMA), with distance = 1 − similarity. **(b)** Number of extracted fields for which exactly 0 to 10 models matched the human annotation; counts appear above bars. **(c)** Manual re-evaluation of human extraction annotations, stratified by model–human agreement. Fields were binned by the number of matching models (0, 1, 2, 3, 4, or 5 to 10), and random samples from each bin were reviewed. Stacked bars show Human Correct, Unclear, or Human Error classifications. Percentages are on the y axis and sample sizes (n) above bars.

**Figure 5:**
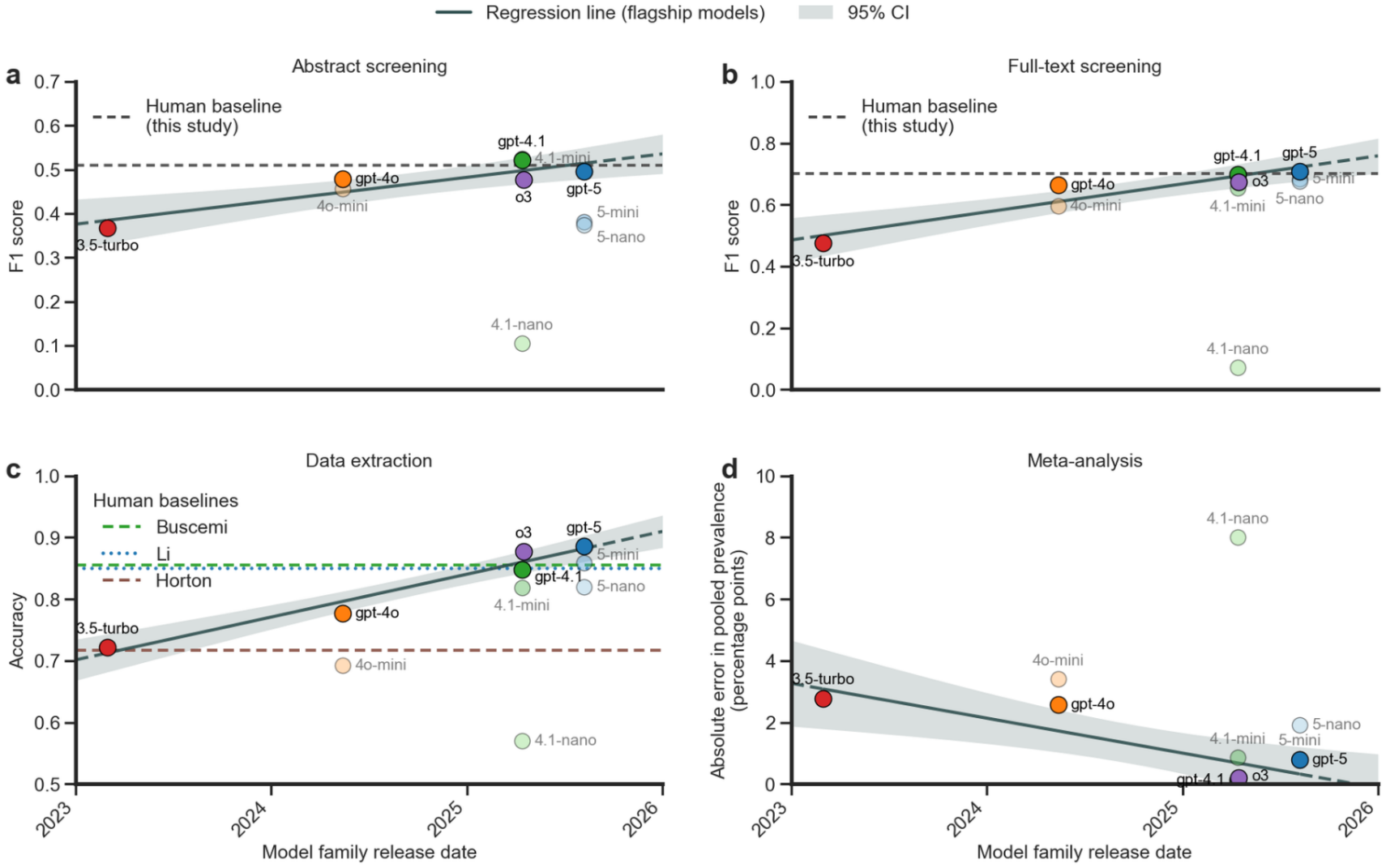
Performance scaling across model generations. **(a to d)** Performance versus model-family release date across ten models. Points show all variants; flagship models (GPT-3.5-turbo, GPT-4o, GPT-4.1, o3, and GPT-5) are fully opaque and used for linear regressions and 95% confidence intervals, whereas mini and nano variants are faded. Dark lines show regression fits, solid within the fitted data range and dashed where extrapolated. **(a)** Abstract-screening F1 score; the horizontal dashed line is the inter-reviewer human baseline. **(b)** Full-text-screening F1 score; the horizontal dashed line is the inter-reviewer human baseline. **(c)** Overall data-extraction accuracy; horizontal lines show upper-bound human accuracies reported by Buscemi et al. (0.855), Li et al. (0.850), and Horton et al. (0.717). **(d)** Absolute error in pooled prevalence, in percentage points; lower values indicate closer agreement with the human ground truth.

#### Abstract screening

Across ten LLMs, we evaluated abstract-screening decisions against the human ground truth (Fig. 2a). GPT-5 achieved the highest precision (0.59), while GPT-4.1-mini and GPT-4.1 achieved the highest F1 scores (0.53 and 0.52, respectively) and recall values (0.54 and 0.52, respectively).

Because some papers included by human reviewers at abstract screening are later excluded after full-text review, comparison to abstract-screening decisions alone can penalize models for correctly identifying exclusion reasons that humans initially missed. We therefore also evaluated model decisions at abstract screening against the final full-text screening ground truth (Fig. 2b). Recall rose sharply across all models (GPT-4.1: 0.79), suggesting that LLMs were detecting exclusion-relevant signals in abstracts before those exclusions were captured during human full-text review. Illustrating this pattern for GPT-5, 50% of abstracts included by both GPT-5 and humans survived full-text screening, compared with 31% of all human-included abstracts and 16% of abstracts included by humans but excluded by GPT-5.

#### Full-text screening

The GPT-5 family achieved the highest precision and the highest F1 score (GPT-5: F1 = 0.71) across all evaluated models (Fig. 2c). The GPT-4.1 family produced the highest recall (GPT-4.1-mini: 0.97; GPT-4.1: 0.89), with F1 scores comparable to the GPT-5 family (GPT-4.1: F1 = 0.70). GPT-4.1-nano was a striking exception, collapsing to an F1 of 0.07 driven by near-zero recall (0.04). Clear intra-family scaling trends were observed, with larger models consistently outperforming smaller counterparts within the GPT-5, GPT-4.1, and GPT-4o classes. Inclusion rates varied dramatically (Fig. 2d): GPT-4.1-mini produced the highest rate across all models (77.4%) while GPT-4.1-nano produced the lowest (3.3%).

We next compared the aggregate distribution of exclusion reasons assigned by each model to the human ground truth (Fig. 2e; Supplementary Section S1.2), where Population (65.3%) and Follow-up Time (23.4%) dominated. The GPT-5 family, GPT-4.1, GPT-4.1-mini, and o3 closely mirrored this distribution. The GPT-4o family uniquely exhibited elevated Sample Size exclusions (33% for GPT-4o, 24% for GPT-4o-mini), a pattern not seen in any other models. Strikingly, GPT-4.1-nano and GPT-3.5-turbo frequently cited Publication Type and Language as exclusion reasons. Publication Type has an expected rate of zero, since papers excluded under this category were removed prior to evaluation. Most models maintained near-zero rates (1–4%), but GPT-4.1-nano and GPT-3.5-turbo assigned it in 34% and 23% of cases, respectively.

We also examined the binary responses assigned to individual inclusion and exclusion criteria (Fig. 2f). GPT-5 displayed targeted activation, predominantly flagging the same dominant cues used by human reviewers (population, follow-up time, and sample size). GPT-3.5-turbo exhibited diffuse activation across exclusion criteria, indicating weaker consistency in how judgments were formed. GPT-4.1-nano showed the most extreme behavior, returning “True” at high rates across nearly all conditions: it incorrectly asserted a non-human population in 26.9% of cases (vs. 0.2% for GPT-5) and claimed the publication was not in English in 27.4% (vs. 0% for GPT-5).

#### Data extraction

Each model was prompted to extract six predefined fields from studies that passed human full-text screening: four categorical (Follow-up Time, Hospitalization Status, Age Group, and Geographic Region) and two numerical (Total Sample Size and Long COVID Case Count). Outputs were evaluated against the human-extracted values reported in the original meta-analysis paper (Fig. 3a).

GPT-5 achieved the highest accuracy (88.6 ± 0.12%), while GPT-4.1-nano performed the poorest (57.0 ± 0.33%). Clear intra-family scaling trends were again observed, with larger models outperforming smaller counterparts.

Accuracy varied considerably by field. Geographic Region was extracted most accurately (mean accuracy 96.4%), while Hospitalization Status was the most challenging (67.8%). The GPT-5 family and o3 maintained uniformly high accuracy across all six fields, whereas GPT-4o, GPT-4o-mini, and GPT-3.5-turbo exhibited field-specific weaknesses, most prominently in Hospitalization Status (and, for GPT-4o-mini, Follow-up Time). Notably, these models all showed a systematic bias toward classifying studies as “non-hospitalized,” the least common of three hospitalization categories in the human-annotated data (hospitalized, non-hospitalized, and mixed).

#### Meta-analysis

We passed each model’s extracted case counts and sample sizes through the same meta-analysis workflow and compared the resulting pooled prevalence estimates and 95% confidence intervals against the human reference (Fig. 3b).

The strongest models reproduced the human pooled estimate closely: five models (GPT-5, GPT-5-mini, GPT-4.1, GPT-4.1-mini, and o3) were within 1 percentage point of the 36.0% human reference estimate, with o3 closest at 0.21 percentage points from the reference. GPT-5-nano remained within 2 percentage points. GPT-4o, GPT-4o-mini, and GPT-3.5-turbo showed larger deviations of roughly 2.6–3.4 percentage points, while GPT-4.1-nano was the clear outlier, underestimating prevalence by 8.0 percentage points.

Deviation from the human pooled prevalence was strongly associated with overall extraction accuracy (Fig. 3c). Absolute error in pooled prevalence decreased monotonically as extraction accuracy increased (Pearson r = −0.97).

### Cross-model agreement and clustering

Patterns of model agreement were highly consistent across pipeline stages, with similarity concentrated among a small group of related high-performing models (Fig. 4a). The strongest agreement was observed between GPT-5 and o3, and between GPT-4.1 and GPT-4.1-mini. In contrast, GPT-4o-mini and GPT-3.5-turbo showed low similarity to most other models, while GPT-4.1-nano diverged most strongly from the rest.

### Collective dissent reveals human errors

While most fields in the data extraction step showed high agreement between humans and LLMs, we found 24 fields where all ten models disagreed with the human annotation (Fig. 4b). To assess whether such discrepancies reflected model failures or human annotation errors, we conducted a manual review of a stratified random sample across correctness tiers (0, 1, 2, 3, 4, and 5–10 models correct; Fig. 4c).

Among cases where no model agreed with the human annotation, 47% were judged human incorrect and another 13% ambiguous, indicating that a substantial portion of these discrepancies originated from annotation error. The rate of human error decreased sharply with increasing model agreement: 25% in the one-model-correct tier, 12% in the two-model tier, and 0% when three or more models agreed with the human annotation.

### Chain of thought reasoning

To make model decisions interpretable, we prompted each model to generate a reasoning trace before answering each screening criterion and extracting each data field, where the prompt instructed the model to “think step by step” about the criterion or field in question. These traces provide qualitative context for disagreements between model outputs and human annotations, allowing reviewers to assess whether discrepancies arose from model error, ambiguous source text, or potential human annotation error.

On inspection of the traces, we found high-performing models such as GPT-5 routinely cited specific textual evidence from the paper and applied the relevant screening or extraction criteria explicitly. In contrast, GPT-4.1-nano often produced non-substantive rationales that restated the criterion as a conclusion, such as “Study has non-human population” or “The full text and abstract of the study are not written in English”. Representative examples are shown in Supplementary Section S1.7.

### Performance scaling across LLM generations

To examine how model capabilities evolve across successive releases, we plotted performance against model-family release date for each pipeline stage and fitted linear regression lines with 95% confidence intervals (Fig. 5). Human baselines are overlaid: for screening, we estimate single-reviewer performance from the two reviewers’ pre-consensus annotations; for data extraction, we use the highest field-level accuracies reported across three published studies of human extractors (Buscemi 2006, Li 2019, and Horton 2010, detailed in Supplementary Section S1.8).

Across all four stages of abstract screening (Fig. 5a), full-text screening (Fig. 5b), data extraction (Fig. 5c), and downstream meta-analysis (Fig. 5d), we observed a consistent cross-generational improvement in performance. Importantly, this improvement corresponds to a clear crossing of the human-performance threshold that is only observed in the most recent frontier models: earlier generations generally fall below human baselines in screening tasks and below the upper bound of human performance in data extraction, whereas the strongest recent models match or exceed these references.

Notably, these gains are not uniform within model families. Smaller variants can diverge markedly from their larger counterparts, indicating meaningful within-generation dispersion. GPT-4.1-nano represents the most extreme case, performing below all other models across all four pipeline stages, including GPT-3.5-turbo, the earliest system evaluated.

### Combining LLM outputs to improve performance

While frontier models achieve strong performance individually, they continue to produce non-trivial errors at every stage of the pipeline. We therefore investigated whether combining model outputs could improve accuracy beyond the best single-model baseline. We considered two widely used strategies: aggregating across different models (ensembling) and aggregating across repeated samples from the same model (replicates).

#### Model ensembles

We first evaluated whether combining predictions from multiple models through majority voting improves performance (Fig. 6a). Across all possible combinations of the evaluated models, the impact of ensembling differed substantially across pipeline stages (Fig. 6b).

**Figure 6:**
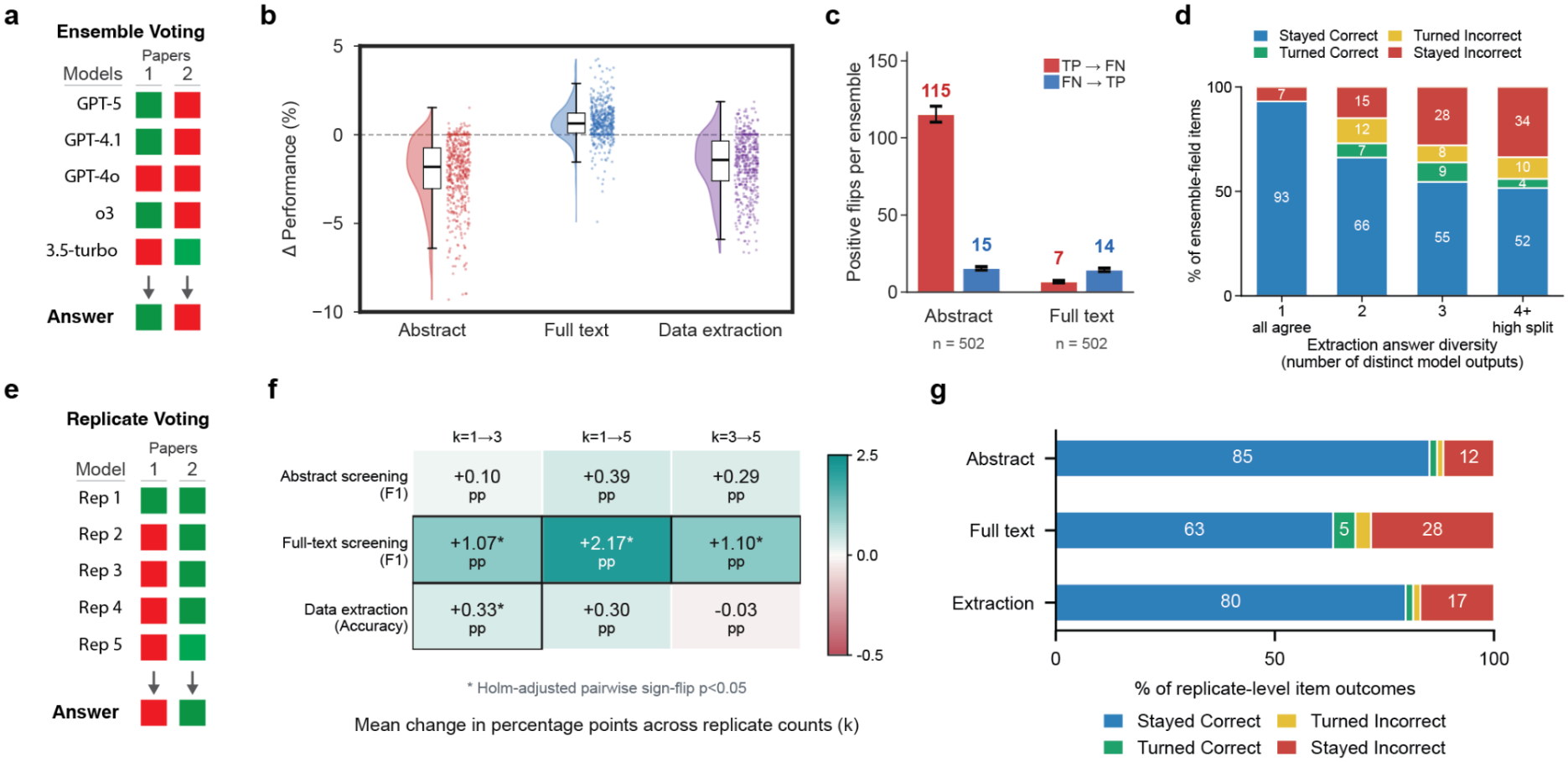
Combining model outputs: ensembles and replicates. **(a to d)** Ensemble majority voting. **(a)** Schematic of per-paper model-majority decisions. **(b)** Raincloud distributions of Δ performance versus the best member for all ensembles of 2 to 9 models across stages (abstract-screening F1, full-text-screening F1, and extraction accuracy); dashed line, Δ = 0. **(c)** Mean positive-class flips per ensemble relative to the best member: TP → FN (red, lost positives) and FN → TP (blue, recovered positives); error bars show 95% bootstrap confidence intervals (n = 502 per screening stage). **(d)** Stacked extraction-item percentages by answer diversity and outcome relative to the best member: Stayed Correct, Turned Correct, Turned Incorrect, or Stayed Incorrect; 1 indicates complete agreement and 4+ a high split. **(e to g)** Replicate majority voting. **(e)** Schematic of per-paper replicate-majority decisions. **(f)** Mean performance change for k = 1 → 3, 1 → 5, and 3 → 5 across three stages; asterisks and outlines mark Holm-adjusted pairwise sign-flip P < 0.05. **(g)** Stacked percentages of individual-replicate outcomes versus the five-replicate vote, using the four categories in **(d)**, by stage. GPT-4.1-nano was excluded throughout.

At abstract screening and data extraction, the majority of ensembles underperformed their best individual member, indicating that aggregation often degrades performance in these settings. In contrast, at full-text screening, ensemble predictions frequently outperformed individual models, suggesting that combining model outputs can provide meaningful gains under certain conditions. See Supplementary Section S2.1 for full enumeration of ensembles and statistical testing.

These differences reflect distinct operating regimes across tasks. In abstract screening, where the prevalence of included studies is low, correct decisions are often concentrated among contested cases; majority voting tends to resolve these in favor of exclusion, reducing recall (Fig. 6c). In data extraction, disagreements between models frequently involve different candidate values, leading to vote fragmentation that dilutes correct answers (Fig. 6d). In contrast, full-text screening exhibits a higher prevalence of positive cases and lower correlation of errors across models, allowing majority voting to correct individual model failures. Detailed analysis of voting regimes and feature comparisons is provided in Supplementary Section S2.1.

#### Model replicates

We next evaluated whether aggregating multiple stochastic outputs from the same model can improve performance (Fig. 6e). For each model and pipeline stage, we generated repeated predictions and applied majority voting across these replicates.

In contrast to model ensembles, replicate-based aggregation yielded only modest improvements (Fig. 6f). At abstract screening, no statistically meaningful gains were observed. At full-text screening, performance improved slightly with increasing replicate count, with an average gain of approximately two percentage points between single-run and five-run voting. At data extraction, improvements were small and inconsistent across models (See Supplementary Section S2.2 “Statistical tests”).

The limited benefit of replicate aggregation is explained by the high similarity of outputs across runs. Replicate predictions exhibit high agreement and strongly correlated errors, indicating that repeated sampling from the same model provides limited independent information (Fig. 6g). As a result, majority voting across replicates has little opportunity to correct errors, even when multiple samples are available (See Supplementary Section S2.2 “Replicate agreement and error correlation”).

These findings highlight a fundamental distinction between two sources of diversity in LLM systems. Structural diversity, arising from differences across models, can improve performance when errors are sufficiently independent. In contrast, stochastic diversity, arising from repeated sampling of the same model, provides limited gains due to strong correlation in outputs.

### Correctness signals identify LLM errors

Like human reviewers, LLMs produce errors throughout the review process. A reliable correctness signal, indicating which outputs were most likely to be wrong, would expand what AI-assisted reviews can achieve. High-risk items could be flagged for closer human scrutiny, and, in the limit of a well-calibrated signal, AI could complete the full pipeline with human review directed only at the subset of outputs most likely to contain errors. We therefore evaluated four such signals that can be computed at inference time: agreement across different models, agreement across repeated samples from the same model, the model’s self-reported confidence, and the log probabilities of the generated decision tokens (Fig. 7a). For each signal, we quantified discriminative power using the area under the receiver operating characteristic curve (AUROC) against ground-truth correctness at each pipeline stage (Fig. 7b).

**Figure 7:**
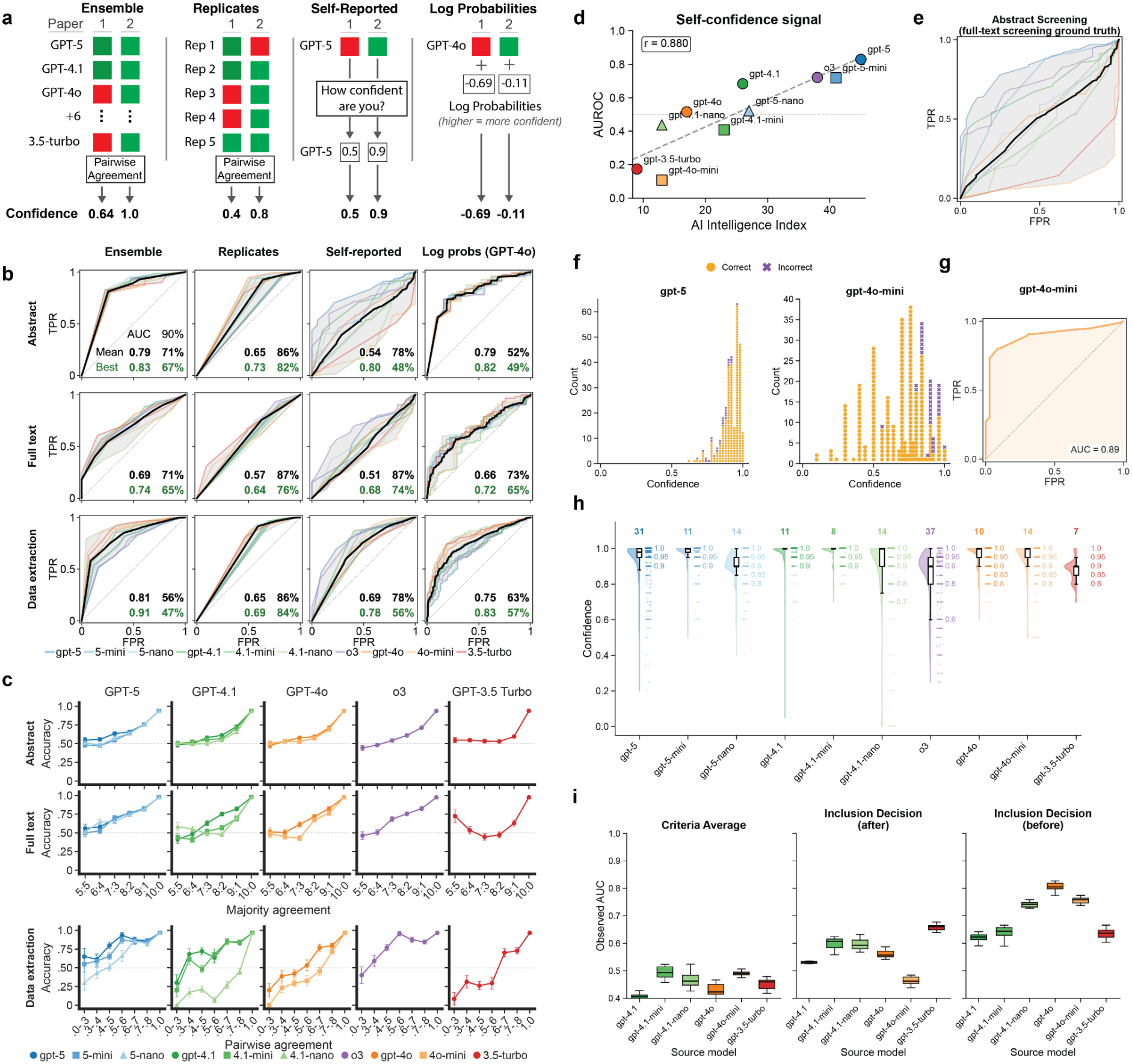
Signals for identifying incorrect model outputs. **(a)** Four correctness signals: cross-model agreement, within-model replicate agreement, self-reported confidence, and decision-token log probability. **(b)** ROC curves by stage and signal. Faint lines, colored by model, show per-model ROC curves; the dark line shows the aggregate ROC, and gray shading shows the range covered by the per-model curves. Annotations give mean and best AUROC and the fraction reviewed to identify 90% of errors. **(c)** Accuracy versus cross-model agreement by model family and stage; intervals are 95% binomial confidence intervals, and the dashed line marks 0.5 accuracy. **(d to h)** Self-reported confidence across ten models. **(d)** Abstract-screening confidence AUROC, against full-text ground truth, versus the AI Intelligence Index; dashed regression with Pearson r. **(e)** Corresponding individual and aggregate ROC curves and envelope. **(f)** Confidence values by correctness for GPT-5 and GPT-4o-mini. **(g)** GPT-4o-mini ROC with inverted confidence; AUROC = 0.89. **(h)** Data-extraction confidence distributions; numbers above columns count distinct values. **(i)** AUROC when one model’s token log probabilities predict other models’ abstract-screening errors, using averaged criterion probabilities or an overall decision token placed after or before the criteria; boxes summarize target models and colors identify the source model.

#### Ensemble consensus

When distinct LLMs independently agree on an answer, does that agreement indicate a higher probability of correctness? Conversely, does disagreement mark items that are more ambiguous, more difficult, or otherwise more error-prone? Some degree of association is expected because disagreement necessarily implies that some models are incorrect (e.g., when ten models split 5:5, half must be wrong). The meaningful test is whether each individual model, including the strongest among them, is on average more likely to err on items where the ensemble disagreed. To test this, we binned papers (for screening) or extracted fields (for data extraction) by the level of agreement across the ten-model ensemble, and computed the mean accuracy of each individual model within each bin (Fig. 7c).

Across all three pipeline stages, per-model accuracy increased monotonically with ensemble consensus. At abstract and full-text screening, accuracy rose from approximately 50% at the most contested papers (50:50 split) to approximately 94% at the most consensual (100:0) for the majority of models. Data extraction exhibited the same pattern, with the relationship more pronounced for lower-performing models and more modest for higher-performing models.

To quantify the strength of this relationship, we treated pairwise agreement as a continuous predictor of each model’s per-item correctness and computed the AUROC. At abstract screening, AUROC values were tightly clustered across models (range: 0.75–0.79; aggregate: 0.78). At full-text screening, discriminative power was lower overall and more variable (range: 0.60–0.71; aggregate: 0.69). At data extraction, AUROC values spanned the widest range (0.67–0.88; aggregate: 0.81), with the lowest-accuracy models showing the strongest discriminative signal and the highest-accuracy model the weakest.

In practical terms, a human reviewer manually checking papers in ascending order of ensemble agreement would catch 90% of a given model’s errors after inspecting a mean of 74.1% of papers at abstract screening, 76.1% at full-text screening, and 59.7% of fields at data extraction.

#### Replicate Consensus

We next examined agreement across repeated samples from the same model. Because screening outcomes are binary, five replicates yield only three meaningful consensus states (3:2, 4:1, and 5:0), limiting the resolution of the signal.

At abstract screening, replicate consensus produced meaningful but limited enrichment of errors. Non-unanimous papers comprised 11.1% of evaluated items but contained 36.2% of all errors, with per-bucket accuracies substantially lower than unanimous cases. Despite this enrichment, overall discriminative power was modest (pooled AUROC 0.65), and capturing 90% of errors still required reviewing 86.1% of papers.

At full-text screening, the same analysis produced weaker enrichment (pooled AUROC 0.56), with minimal practical reduction in review effort. At data extraction, replicate consensus showed stronger per-bucket enrichment, but overall discriminative power remained moderate (pooled AUROC 0.68), and the distribution was heavily concentrated at full agreement. As a consequence, capturing 90% of errors required reviewing 85.3% of fields.

Together, these results indicate that replicate consensus provides a useful but limited correctness signal: disagreement enriches for errors, but the dominance of unanimous predictions restricts practical gains.

#### Self-reported confidence

We next explored whether simply asking a model to report its own confidence would predict correctness. For every output, each model reported its confidence on a continuous 0.0–1.0 scale.

At abstract screening, the discriminative power of self-reported confidence varied widely across models. Frontier models showed a strong positive signal (GPT-5 AUROC 0.76; o3 0.69; GPT-4.1 0.67), while smaller and earlier models produced a signal well below chance (GPT-4o-mini 0.23; GPT-3.5-turbo 0.25; GPT-4.1-nano 0.38), indicating an inverse relationship between reported confidence and correctness. Across the ten models, confidence AUROC correlated with the Artificial Analysis Intelligence Index (Pearson r = 0.87, Supplementary Section S3.3). For GPT-5, the 164 of 300 abstract decisions with confidence at or below 0.93 (54.7%) contained 35 of 38 errors (92.1%) relative to the human abstract-screening decisions.

When we scored the same abstract decisions against final inclusion after full-text screening, the correlation was 0.88 (Fig. 7d–f). GPT-5 reached an AUROC of 0.83. Its 140 decisions with confidence at or below 0.92 (46.7% of 300) contained 26 of the 28 errors (92.9%). This was the smallest set covering at least 90% of errors when all decisions with the same confidence score were reviewed together. Linear interpolation between adjacent thresholds yielded an estimated review fraction of 42.4% at exactly 90% error coverage. GPT-4o-mini’s AUROC fell to 0.11. Inverting its confidence signal yielded an AUROC of 0.89 and an estimated review fraction of 28.1% at 90% error coverage (Fig. 7g).

At full-text screening, however, self-reported confidence produced a weak signal across all models. At data extraction, frontier models again showed a strong signal (AUROC ∼0.8), while weaker models exhibited reduced discriminative power.

Models also differed substantially in how they used the confidence scale (Fig. 7h). At data extraction, GPT-4.1-mini assigned 83.5% of answers a confidence of exactly 1.0, leaving little dynamic range for error detection. In contrast, o3 and GPT-5 used much broader confidence distributions, with 37 and 36 distinct values, respectively, while all other models used only 7–14. This saturation helps explain why some models’ confidence scores were poorly discriminative despite strong underlying performance.

#### Internal confidence (log probabilities)

We also evaluated token-level log probabilities as an additional correctness signal. Only six of the ten benchmark models exposed log probabilities through the OpenAI API (GPT-3.5-turbo, GPT-4.1, GPT-4.1-mini, GPT-4.1-nano, GPT-4o, GPT-4o-mini). For each of these models, we evaluated not only how well its log probabilities predicted its own correctness, but how well they predicted the correctness of every other model in the benchmark.

Averaging across models’ answers, GPT-4o produced the strongest signal at every stage (abstract screening AUROC 0.80, full-text screening 0.65, data extraction 0.74). Notably, GPT-4o log probabilities predicted every other model’s correctness more reliably than that model’s own log probabilities did, suggesting that, within this benchmark, GPT-4o can act as a near-universal “item-difficulty” detector: a confidence signal that can be queried independently of the model that produced the answer. (Supplementary Section S3.4, “Cross-stage summary”).

The abstract-screening AUROCs above reflect a prompt structure we converged on through controlled experiments (Fig. 7i). Aggregating per-criterion log probabilities into a single score yielded essentially no signal. Adding an explicit overall include/exclude token to the prompt and scoring its log probability substantially improved discrimination, but only when the decision token was placed before the per-criterion evaluations; placing it after collapsed signal (GPT-4o AUROC 0.80 versus 0.56; see Supplementary Section S3.4).

For data extraction, obtaining a log probability required a single-token answer for each field. We therefore reformulated the extraction prompt as a multiple-choice problem in which the model emitted one letter (A, B, C, …) mapped to candidate values. The reformulation left extraction accuracy unchanged for GPT-4.1, GPT-4.1-mini, and GPT-4o, but caused substantial decreases for GPT-4o-mini (−3.3 pp), GPT-3.5-turbo (−9.0 pp), and GPT-4.1-nano (−11.2 pp).

### Model selection and oversight by stage

The preceding sections characterized each model and each correctness signal in isolation. In practice, however, the four signal sources evaluated in this study (cross-model consensus, intra-model replicates, log probabilities, and self-reported confidence) need not be used alone. At any given stage, multiple signals can be layered together by combining their per-item scores into a single composite score that may be more predictive of correctness than any individual source. For each pipeline stage, we therefore evaluated every possible combination of the four signal sources (see Methods), yielding fifteen individual and composite signals per stage, and quantified the discriminative power of each using AUROC. We now integrate these signal-combination results with our model-selection analyses to produce stage-specific recommendations, summarized along the accuracy-cost Pareto frontier at each stage (Fig. 8a–c) and supplemented by per-stage signal-combination analyses for the recommended model or ensemble at that stage (Fig. 8d–f).

**Figure 8:**
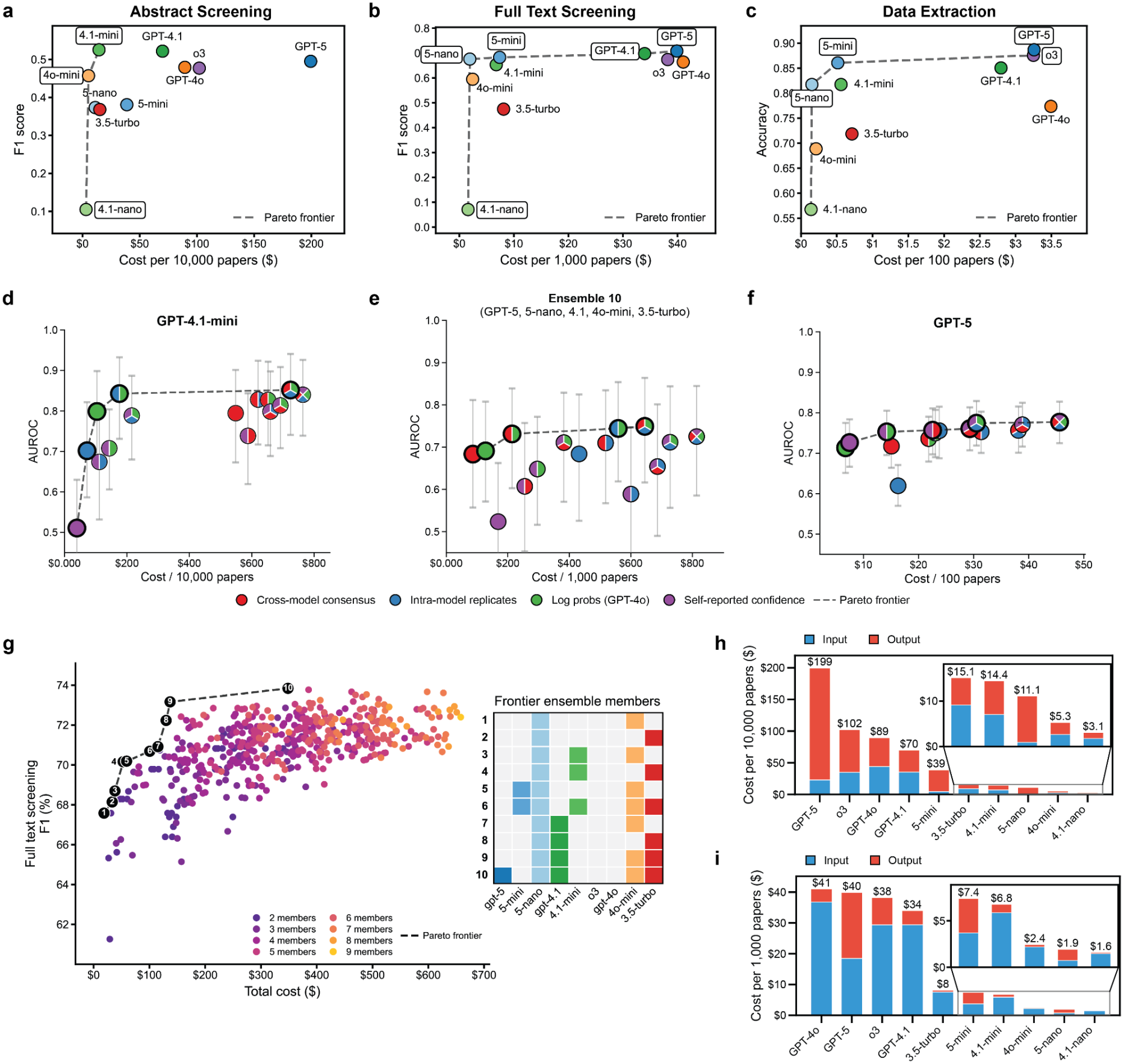
Performance, cost, and correctness signals by review stage. **(a to c)** Accuracy–cost Pareto frontiers for ten models; points are models, and dashed lines connect frontier models. **(a)** Abstract-screening F1 versus cost per 10,000 papers. **(b)** Full-text-screening F1 versus cost per 1,000 papers. **(c)** Data-extraction accuracy versus cost per 100 papers. **(d to f)** AUROC versus cost for 15 individual or composite correctness signals formed from cross-model agreement, within-model replicate agreement, GPT-4o log probabilities, and self-reported confidence. Marker sectors identify signal components; error bars are 95% confidence intervals; outlined points and dashed lines mark Pareto frontiers. **(d)** GPT-4.1-mini at abstract screening. **(e)** Ensemble 10 at full-text screening: GPT-5, GPT-5-nano, GPT-4.1, GPT-4o-mini, and GPT-3.5-turbo. **(f)** GPT-5 at data extraction. **(g)** Full-text-screening ensembles. Left, F1 versus cost for 502 candidates from nine eligible models, colored by ensemble size, with numbered frontier ensembles. Right, membership of each frontier ensemble; filled cells indicate members. **(h and i)** Per-model screening costs split into input-token (blue) and output-token (red) components; totals are shown above bars and insets expand the lowest costs. **(h)** Abstract screening. **(i)** Full-text screening.

#### Abstract Screening

Abstract screening dominated the total cost due to the large number of papers processed at this stage (8,340 vs. 1,407 at full-text screening and 142 at data extraction). Because abstracts are short, the per-paper cost was driven largely by output tokens rather than input tokens (Fig. 8h).

GPT-4.1-mini offered the best accuracy-cost tradeoff for abstract screening, achieving an F1 score within the top cluster of frontier models at $14 per 10,000 papers, roughly one-fourteenth the cost of GPT-5 at $199 per 10,000 papers (Fig. 8a). For correctness signal on GPT-4.1-mini, log probabilities alone and log probabilities combined with intra-model replicates occupied the AUROC-cost Pareto frontier among the fifteen signal combinations evaluated; self-reported confidence and cross-model consensus alone provided comparatively weaker signals at this stage (Fig. 8d).

#### Full-Text Screening

Unlike abstract screening, the full-text screening cost was dominated by input tokens, reflecting the length of the full-manuscript context (Fig. 8i). Among individual models, GPT-5-nano offered the best accuracy-cost tradeoff for full-text screening, sitting at the low-cost corner of the Pareto frontier at $1.92 per 1,000 papers (Fig. 8b). However, because full-text screening was the one pipeline stage at which ensemble majority voting produced a statistically significant performance gain, we recommend using a model ensemble rather than an individual model at this stage.

To identify promising ensembles, we plotted the F1 score and total cost for all 502 ensembles formed from the nine models considered for ensembling (excluding GPT-4.1-nano) and traced the accuracy-cost Pareto frontier. Ten ensembles lay on this frontier, spanning F1 scores of 67.6% to 73.8% at total costs of $18 to $345 per 1,000 papers, and GPT-5-nano was a member of every one (Fig. 8g). Evaluating the fifteen signal combinations across these ten Pareto-frontier ensembles, cross-model consensus and log probabilities sat on the AUROC-cost Pareto frontier in nearly every case, and their combination with intra-model replicates yielded the highest total signal; self-reported confidence was consistently the weakest signal at this stage (Fig. 8e).

#### Data Extraction

Because data extraction operated on the small number of papers that survived earlier screening (142 in this review), its total cost was low even for the most expensive, highest-performing model (GPT-5 at $3.26 per 100 papers, or $4.6 for the full 142-paper dataset). We therefore recommend GPT-5 at this stage (Fig. 8c). For correctness signals on GPT-5 extractions, self-reported confidence alone and self-reported confidence combined with log probabilities provided the best cost-to-signal tradeoff, while combining all four signal sources produced the highest total signal (Fig. 8f). Marginal accuracy gains can additionally be obtained at increased cost either by adding intra-model replicates, consistent with the small but statistically significant replicate-voting gains we observed for GPT-5 and o3 at data extraction, or, based on our ensemble results, by constructing small ensembles of other strong-performing models.

## Discussion

We introduce signal-guided oversight, a framework for responsibly integrating large language models into scientific workflows by making human verification scalable. In a single systematic review of long COVID, we showed how four easily computable correctness signals can help researchers prioritize outputs for human review. Through a comprehensive evaluation of LLM performance across the full systematic review pipeline, we also establish a domain-specific evidence base for selecting models, improving performance, and balancing accuracy against cost. Together, these contributions provide a practical path for accelerating scientific research with LLM automation while retaining human verification.

Our cross-generational analysis of LLMs in systematic review uncovers a finding not previously reported: older models generally underperform human reviewers, with only recent models matching or exceeding human performance. We also find that relative model performance depends on the systematic review stage. Our cost–performance analyses therefore support selecting models separately for each stage. Whether these trends persist across topics and future model releases remains an open question.

While previous studies have explored aspects of our correctness signals in isolation, ours is the first to compare their performance within a shared domain. Despite its prevalence in the published literature, we do not find repeated sampling to be useful for improving accuracy or as a correctness signal, likely because errors are highly correlated across model replicates. Furthermore, while we reinforce the finding that individual correctness signals can have strong discriminative power, we show that layering them yields even higher performance, at the expense of increased cost. Improved methods for layering these signals are a promising avenue for future work.

A notable finding was that GPT-4o’s log probabilities predicted output correctness better than any other model’s, in most cases predicting a model’s correctness better than that model’s own log probabilities. Why this ability peaked with GPT-4o and degraded in subsequent generations is an open question. Moreover, the unavailability of API log probabilities for the newer o3 and GPT-5-family models at the time of our evaluation points to a risk in relying on closed-source models, and favors their open-weights equivalents. Extending this study to evaluate signal-guided oversight with open-weights models is therefore a promising direction for future research.

While we found model ensembles to be a highly discriminative correctness signal across all stages of systematic review, majority-vote ensembles improved accuracy only at full-text screening, decreasing it at abstract screening and data extraction. One notable limitation of this analysis is that our ensembles combined LLMs across model generations rather than across providers within a single generation. Whether ensembles of comparably capable models from different providers (e.g., Anthropic’s Claude, Google’s Gemini) would behave differently remains an open question.

We measured how well each signal distinguished correct from incorrect outputs using AUROC. We also estimated the fraction of papers or extracted fields a reviewer would need to inspect to encounter 90% of observed errors. A reviewer might spend more time on ambiguous records and overlook some errors even after inspecting them. Prospective studies should measure both review time and the errors that reviewers actually correct. One could, however, envision other domain-specific targets for guiding the framework. For example, researchers in a given domain, such as bioinformatics or evidence synthesis, might define a satisfactory accuracy for their respective workflows. Such an accuracy-based objective would let the framework scale not only with improvements in correctness signal discrimination, but also with improvements in the accuracy of future LLMs themselves. As the total number of errors falls, so does the number of outputs requiring review, further increasing the leverage of signal-guided oversight.

While our study evaluated signal-guided oversight in the context of systematic review, the need for scalable human verification of LLM outputs extends to many other scientific workflows, including experimental design, bioinformatics, and database curation. PubMed alone adds more than 1.5 million citations annually, expanding the literature that expert curators must search to keep knowledge bases comprehensive and current [29]. Many specialized fields lack centralized repositories, while existing resources face precarious funding for continued curation and maintenance [67,68]. In fact, an 18-year assessment of 326 biological databases found that more than 60% had disappeared and another 14% were archived and no longer updated [69]. Applying signal-guided oversight across these workflows is an important direction for future work, both to characterize how its correctness signals perform in new domains and, in database curation, to determine whether scalable human verification can help established resources remain current and make new repositories feasible.

In this long COVID review, signal-guided oversight concentrated errors in a subset of model outputs that researchers could prioritize for verification. The size of that subset varied across models and tasks. Testing the approach in independent reviews and other scientific workflows will establish how widely these findings apply.

## Methods

### Study design and reference systematic review

We evaluated large language models (LLMs) in title-and-abstract screening, full-text screening, structured data extraction, and meta-analysis using a completed systematic review of long COVID [55]. Two reviewers independently screened records in Covidence and resolved disagreements by consensus, providing the screening reference standards. Human-extracted study characteristics and prevalence data provided the extraction and meta-analysis reference standards.

### Evaluation datasets and reference standards

We reconstructed the abstract-screening dataset from Covidence exports, combining included and excluded full-text records to identify those advancing to full-text review and using the abstract-screening export for excluded records. We removed records without titles or abstracts, duplicate titles within each set, and titles present in both sets. The resulting cohort contained 8,340 records: 1,407 advanced to full-text review and 6,933 did not.

The independently cleaned full-text exports contained 1,409 records (406 included, 1,003 excluded). Two also appeared in the abstract-exclusion export and were removed as cross-stage classification artifacts when constructing the abstract dataset. Both were subsequently ineligible for full-text analysis (“Abstract Only” and “Wrong Publication Type”). We treated 24 records labelled “Same Cohort” as included, harmonized “Wrong Index Date” to “Wrong Follow-up Time,” and consolidated related population and outcome categories. We excluded records labelled Abstract Only, Wrong Publication Type, or Duplicated, and documents outside a prespecified 4–50-page range. The exclusion-reason and page-length filters removed 371 and 288 records, respectively, with 260 overlapping, leaving 1,010 records (420 included, 590 excluded). Supplementary Section S1.2 provides the rationale and complete exclusion-reason mapping.

Of the original review’s 442 included studies, 429 contributed to quantitative syntheses. Our extraction benchmark used 144 study-level records from the overall long-COVID prevalence analysis, representing 143 publications. One publication reported two eligible survey cohorts; we excluded both rows because its document-level model output could not be uniquely assigned to either cohort, leaving 142 publication-level records. The original meta-analysis dataset supplied the paper list, bibliographic information, and reference values for six benchmark fields.

The repository contains abstracts, annotations, and archived model outputs for the complete analyses. Copyright restrictions limit fresh public API reproductions to deterministically selected redistributable subsets: 558 of 1,010 full-text-screening papers and 79 of 142 extraction papers. Per-paper sources and licenses are documented in the repository.

### Models, prompts, and inference

We evaluated ten OpenAI models: GPT-3.5-turbo, GPT-4o, GPT-4o-mini, GPT-4.1, GPT-4.1-mini, GPT-4.1-nano, o3, GPT-5, GPT-5-mini, and GPT-5-nano. Their respective snapshots were ‘gpt-3.5-turbo-0125’, ‘gpt-4o-2024-08-06’, ‘gpt-4o-mini-2024-07-18’, ‘gpt-4.1-2025-04-14’, ‘gpt-4.1-mini-2025-04-14’, ‘gpt-4.1-nano-2025-04-14’, ‘o3-2025-04-16’, ‘gpt-5-2025-08-07’, ‘gpt-5-mini-2025-08-07’, and ‘gpt-5-nano-2025-08-07’.

We submitted asynchronous OpenAI API requests within model-specific request and token limits, constraining responses with Pydantic schemas through ‘instructor’. Requests were retried up to three times after schema-validation, rate-limit, timeout, or connection failures. Primary experiments used no API-side seed or temperature override; seed 42 selected paper subsets deterministically in auxiliary experiments. Complete schemas and executable prompt builders are in the Supplementary Implementation section and repository.

Screening requests supplied the title and abstract, plus extracted manuscript text for full-text screening, and applied the same three inclusion and six exclusion criteria. Models returned a Boolean judgment for each criterion after a free-text rationale prompted by “think step by step.” Inclusion required all inclusion criteria and no exclusion criteria to be true. Extraction returned six fields: geographic region, hospitalization status, age group, follow-up-time category, total sample size, and long-COVID case count. Categorical responses used predefined labels; numerical responses were integers.

We iteratively developed the full-text prompt from the original reviewers’ criteria, testing intermediate variants with GPT-4o on a development subset of the same corpus. A member of the original review team examined approximately 75 model–human disagreements to distinguish misapplied written criteria from unstated reviewer decision rules. Clarifications informed the final v6 prompt. We then compared v1 and v6 across all ten models on all 1,010 papers. Supplementary Section S1.2 contains intermediate prompts and preserved review artifacts.

### Stage-specific performance evaluation and meta-analysis

Screening metrics used inclusion as the positive class. We calculated precision, recall, F1, accuracy, and confusion-matrix counts against human consensus. Abstract-screening outputs were evaluated against both abstract and downstream full-text references. For the latter, model-selected abstracts excluded by humans before full-text review counted as false positives; recall and negative-class metrics used only records reaching full-text review. Metrics used available outputs without imputing missing or failed responses.

Extraction fields were scored by exact match to human reference values, with overall accuracy averaged equally across six fields. Each model–paper pair generated five calls. Main-text single-call accuracy was estimated across the five one-replicate choices, with standard errors across those estimates. Missing reference or model values were excluded from each field’s denominator.

For meta-analysis, we selected the modal exact sample size and case count from each model’s five responses per paper, breaking ties with the earliest replicate containing a tied value. We excluded missing or invalid counts, non-positive denominators, negative events, and events exceeding denominators. For each model, we fitted an inverse-variance random-effects prevalence meta-analysis on the logit scale using the DerSimonian–Laird between-study variance estimator, then back-transformed pooled estimates and 95% confidence intervals to the probability scale. We compared these with human pooled prevalence (0.36; 95% CI, 0.33–0.40). Single-replicate and all-replicate fits provided sensitivity analyses (Supplementary Section S1.4).

GPT-3.5-turbo’s 16,385-token context limit restricted outputs to 647 of 1,010 full-text papers and 101 of 142 extraction papers (606 of 852 paper–field items). Primary metrics report available-case denominators. Full-text sensitivity analyses on the all-model common subset and excluding GPT-3.5-turbo reproduced the directional conclusions. Other models’ occasional schema-validation failures were handled similarly and are enumerated in the supplement.

### Human baselines, model similarity, and discrepancy adjudication

We estimated human screening performance from the two reviewers’ aggregate pre-consensus decisions. We alternated which reviewer served as the reference, averaged precision and recall across both directions, then calculated F1. Extraction comparisons used the most favorable field-level accuracy in three published human-extraction studies: Buscemi et al. (0.855), Li et al. (0.850), and Horton et al. (0.717). Supplementary Section S1.8 gives the full citations and derivations for these external benchmarks.

We measured pairwise model similarity by Jaccard overlap of included-paper sets at screening and exact agreement across six extraction fields, collapsing available replicates to modal values. We averaged the three stage-specific matrices and clustered models by unweighted pair-group average linkage with distance = 1 − agreement.

We adjudicated 74 extraction paper–field pairs. Using the benchmark available when sampling, we selected all pairs with zero, one, or two models matching the human value (13, 14, and 7 pairs); randomly sampled 10 each with three and four matches; and randomly sampled 20 proportionally across the five- through ten-model groups (1, 1, 2, 2, 4, and 10). A reviewer examined source PDFs, human values, and model outputs, classifying human values as Human Correct, Human Incorrect, or Ambiguous and recording corrections where possible. Three pairs changed agreement groups after rerunning the complete benchmark with exact-match numerical scoring.

### Combining outputs across models and replicates

We excluded GPT-4.1-nano from cross-model ensembles because its poor screening performance and exclusion bias could disproportionately affect voting. We evaluated all 502 combinations of at least two of the remaining nine models. Screening decisions and extraction fields used majority or plurality votes, with ties resolved by the member with the highest single-model score at that stage. We compared each ensemble with its best member using screening F1 and extraction exact accuracy.

Replicate experiments used five independent calls with identical prompts and no API-side seed or temperature override. Screening sampled 150 papers per stage; GPT-3.5-turbo processed 93 full-text papers because of its context limit. Extraction used 100 papers and their existing five responses. We evaluated all five single-replicate choices, all ten three-replicate subsets, and the five-replicate set. Screening used majority votes. Extraction used modal values; ties received fractional correctness equal to one divided by the number of tied answers if these included the human value, otherwise zero. Primary cross-model replicate analyses excluded GPT-4.1-nano; all-model results were sensitivity analyses.

### Correctness signals and signal-guided oversight

We evaluated four inference-time signals. Cross-model consensus was the fraction of model pairs agreeing on a paper’s screening decision or exact paper–field extraction value, using all ten models when available. Replicate consensus measured agreement among five calls: the majority vote split at screening and the fraction of the ten replicate pairs that agreed at extraction. Replicate-consensus correctness referred to the majority-voted output, not individual replicates. Self-reported confidence was elicited on a continuous 0–1 scale. Screening compared per-criterion and overall decision confidence, using the latter for main analyses; extraction used field-level confidence. Deterministic samples comprised 300 abstracts, 150 full-text papers, and 100 extraction papers. Token log probability was the log probability of a single structured decision token. Compatible models were GPT-3.5-turbo, GPT-4o, GPT-4o-mini, GPT-4.1, GPT-4.1-mini, and GPT-4.1-nano. Screening compared mean log probability across nine criterion values with an overall Include/Exclude token preceding or following those fields; main analyses used decision-before. Extraction used single-token multiple-choice letters. Log-probability experiments used 500 abstracts, 150 full-text papers, and 100 extraction papers. To evaluate transfer, we aligned each source model’s log probabilities with every destination model’s correctness on the same items.

We measured signal discrimination by AUROC against binary correctness for each model and stage. To estimate the fraction of outputs requiring review, we ranked items by increasing confidence and grouped tied scores. At each threshold, we calculated the fraction of items reviewed and the fraction of observed errors among those items. For the self-reported confidence analysis in Fig. 7e–g, we linearly interpolated between adjacent thresholds to estimate the review fraction at 90% error coverage. For GPT-5, we also report the lowest observed confidence threshold reaching at least 90% coverage under each reference standard. Extraction errors could also be aggregated by paper. Translating review fractions into time savings assumes equal time per item and no additional overhead. We did not measure reviewer time.

We converted signals to empirical percentile ranks over jointly observed items, assigning ties their average rank. Equal-weight averages for all non-empty subsets yielded 15 individual or composite signals per model and stage. AUROC confidence intervals used resampling of papers as clusters. Cost–signal plots showed discrimination magnitude, reflecting AUROCs below 0.5 about 0.5 for inversely associated signals.

### Statistical analysis, cost analysis, and reproducibility

Screening precision and recall used 95% Jeffreys binomial intervals; F1 intervals used 5,000 parametric bootstrap draws from the corresponding Jeffreys posteriors. Extraction error bars were standard errors across replicate-combination accuracies. Unless specified otherwise, tests were two-sided at a 0.05 significance threshold.

We compared each ensemble with its best member using paired paper-level bootstrapping (1,000,000 resamples) for screening and paired Wilcoxon signed-rank tests on per-paper accuracy for extraction, with Holm correction across 502 tests per stage. Mean effects across ensembles used 1,000 bootstrap resamples of ensemble-level differences. Replicate-voting trends (k = 1, 3, 5) used a one-sided Page-style test with 200,000 within-model permutations. Pairwise vote-size transitions used exact sign-flip tests with within-stage Holm correction. Per-model transitions used Wilcoxon signed-rank tests for extraction and McNemar-style tests for screening, with Holm correction across 30 model-by-transition comparisons. Individual and combined signal AUROC intervals used 2,000 paper-cluster bootstrap samples, or 1,000 for the Pareto-frontier ensemble analysis.

We regressed performance on model-family release date by ordinary least squares, selecting the best-performing model from each family (GPT-3.5, GPT-4o, GPT-4.1, o3, GPT-5) to avoid overweighting families with multiple sizes. Smaller variants were displayed but excluded from fits. Analytical 95% confidence bands used residual variance and leverage. Pearson correlations assessed extraction accuracy versus absolute pooled-prevalence error and self-reported-confidence AUROC versus the Artificial Analysis Intelligence Index (version 4.0, accessed March 2026).

Archived input and output costs used standard-tier per-million-token prices in ‘project_config.py’, normalized to 10,000 abstracts, 1,000 full-text papers, or 100 extraction papers. Composite-signal costs summed constituent calls: all models for cross-model consensus, five destination-model calls for replicate consensus, destination and GPT-4o source calls for transferred log probabilities, and the confidence-augmented call for self-reported confidence. Pareto-frontier points had no alternative with lower cost and equal or better performance or AUROC.

Analyses used Python 3.13 with NumPy, pandas, SciPy, scikit-learn, and other packages in the locked environment; meta-analyses used R with ‘meta’, ‘readr’, and ‘dplyr’.

## AI assistance

GPT-6 and GPT-6.1 (Sol and Astra), Opus 5–5.5, and Fable 5–5.2 assisted with analysis code development and manuscript editing.

## Data Availability

Data supporting this study, including screening annotations, bibliographic metadata, evaluation targets, manual-review artifacts, and archived model outputs, are available at github.com/Chasearmer/signal-guided-oversight (v1.0.0). The repository supports two forms of reproduction. First, the archived model outputs cover the complete study cohorts and can be used to reproduce every reported analysis, figure, table, and numerical result without making new API calls. Second, the repository provides the legally redistributable publication texts and executable workflows needed to repeat the model experiments on the complete abstract-screening cohort, 558 of the 1,010 full-text-screening papers, and 79 of the 142 data-extraction papers. Copyright restrictions prevent redistribution of the remaining full-text publications. Per-paper source and licensing information is provided in the repository. Source data underlying the figures and tables are also provided in the repository.

## Code Availability

All code, prompts, statistical-test implementations, analysis scripts, figure-generation scripts, and software-environment specifications required to reproduce every figure, table, and numerical result in this manuscript and its Supplementary Information from the archived model outputs are available at github.com/Chasearmer/signal-guided-oversight (v1.0.0)

## Acknowledgements

Research reported in this publication was supported by the National Institute of General Medical Sciences of the National Institutes of Health under award number R35GM150546 to M.A. The content is solely the responsibility of the authors and does not necessarily represent the official views of the National Institutes of Health. The funder played no role in study design, data collection, analysis and interpretation of data, or the writing of this manuscript.

## Author Contributions

C.A., T.G., M.A. and B.M. conceptualized the study. C.A. developed the methodology and software, conducted the investigation, and prepared the visualizations. C.A., Y.C. and L.K. performed the formal analyses. Y.H. and B.M. curated the data and provided resources. T.G. and M.A. supervised the research. C.A. wrote the original draft. All authors reviewed and edited the manuscript.

