## Supplementary Materials for "Correctness signals enable scalable human verification for AI-driven science"

#### Contents

- **Supplementary Material — Correctness signals enable scalable human verification for AI-driven science** **3**
- **Implementation** **3**
  - Pipeline overview 3
    - Screening criteria 3
    - Screening prompt with chain-of-thought 4
    - Data extraction fields 5
    - Data extraction prompt with chain-of-thought 6
    - Structured outputs with validation and retries 7
    - Parallel request processing 7
- **S1. End-to-end performance** **7**
  - S1.1 Abstract screening 7
    - Cross-model abstract-screening decisions 7
    - Predictive value of human–model agreement at abstract screening 8
    - Per-criterion model decisions across all ten models 10
    - Six-metric per-model panels 13
  - S1.2 Full-text screening 14
    - Methods note: exclusion-reason mapping (human → AI criteria) 14
    - Methods note: GPT-3.5-turbo context-limit caveat 23
    - Prompt evolution 23
    - Page-length filter rationale 26
    - Six-metric per-model panel 27
  - S1.3 Data extraction 28
    - Per-paper accuracy distribution 28
    - Per-field categorical distributions vs. ground truth 29
    - Per-category accuracy heatmaps 31
    - Systematic prediction bias by field 32
    - Numerical fields: distributions and per-model agreement 34
  - S1.4 Meta-analysis 36
    - Meta-analysis reproducibility 36
  - S1.5 Model clustering 36
    - Per-stage cross-model agreement and clustering 36
  - S1.6 Human-model discrepancies 39
    - Per-model agreement vs actual outcomes 39
    - Per-row sample grid 40
    - Workflow provenance 41
    - Bucket sample sizes 42
  - S1.7 Chain-of-thought reasoning 42
    - Browsing the full set of reasoning traces 42

    - A strong reasoning trace from GPT-5 ... 42
    - Tautological reasoning traces from GPT-4.1-nano ... 43
    - How often does the rationale agree with the answer? ... 44
  - S1.8 Performance scaling ... 47
    - Overview ... 47
    - Screening human baseline (this study) ... 47
    - Data extraction human baselines (published studies) ... 49
    - Regression methodology ... 50

- **S2. Combining model outputs** **51**
  - S2.1 Ensembles ... 51
    - Setup ... 51
    - Statistical testing of ensemble majority voting ... 54
    - Key features distinguishing improved vs degraded ensembles ... 56
    - Why? Three voting regimes ... 60
  - S2.2 Replicates ... 64
    - Overview ... 64
    - Methodology ... 64
    - Statistical tests ... 65
    - Replicate-vote outcome distributions ... 75
    - Replicate agreement and error correlation ... 77
    - Caveats ... 83

- **S3. Correctness signals** **84**
  - S3.1 Ensemble consensus ... 84
    - Setup ... 84
    - Per-family accuracy vs ensemble agreement ... 84
    - Why the U-shape at full-text? Dissent heatmap ... 85
    - Per-model ROC of pairwise agreement -> correctness ... 86
    - AUC + 90 % error-recall review effort summary ... 87
    - Robustness ... 89
  - S3.2 Replicate consensus ... 89
    - Overview ... 89
    - Methodology ... 89
    - S3.2.1 Abstract screening ... 90
    - S3.2.2 Full-text screening ... 91
    - S3.2.3 Data extraction ... 92
    - Cross-stage summary ... 93
    - Why the signal is bounded — and a pointer to S2.2 ... 95
    - Caveats ... 95
  - S3.3 Self-reported confidence ... 95
    - Overview ... 95
    - S3.3.1 Abstract screening ... 97
    - S3.3.2 Full-text screening ... 103
    - S3.3.3 Data extraction ... 105
  - S3.4 Log probabilities ... 109
    - Overview ... 109
    - Methodology ... 109
    - Abstract screening: prompt structure determines whether log-probs carry signal ... 110
    - Full-text screening: same pattern, fewer variants ... 114
    - Data extraction: open-ended vs. multiple-choice ... 117
    - Open-ended data-extraction baseline and robustness checks ... 120
    - Cross-stage summary ... 123

**S4. Recommendations** **125**

### Supplementary Material — Correctness signals enable scalable human verification for AI-driven science

This document is the supplementary material accompanying *Correctness signals enable scalable human verification for AI-driven science*. It contains implementation details, ablation studies, and per-stage analyses. Its section order follows the manuscript.

The analysis pipeline under `analysis/` regenerates the code-produced figures and tables from archived run data. Run `make supplement` from the repository root to rebuild those artifacts and assemble this document.

### Implementation

#### Pipeline overview

The code, archived model outputs, and redistributable source corpus are available at *https://github.com/Chasearmer/signal-guided-oversight*. The analysis can be rerun from the archived outputs with the Make targets documented in the repository. API recipes support fresh experiments on the bundled open-access corpus; publications that cannot be redistributed are omitted, and future hosted-model responses may differ from the archive.

Every evaluation in this benchmark reduces to the same four-step loop: pair a paper with a model, build a prompt, dispatch it to the OpenAI API as a schema-constrained request, and parse the structured response into a row of results. The loop is identical at abstract screening, full-text screening, and data extraction; only the prompt body and the response schema change.

This section describes how those pieces fit together: the screening and data-extraction prompts and their structured-output schemas, the validation-and-retry mechanism that keeps responses on-spec, and the asynchronous throttler that lets a single script issue tens of thousands of requests across ten models in parallel.

##### Screening criteria

Abstract screening and full-text screening evaluate each paper against the same nine criteria — three for inclusion, six for exclusion. Each criterion is shown to the model verbatim, both in the prompt body and as the field description in the structured response schema.

**Inclusion criteria**

1. Study population consists exclusively of individuals with confirmed (not suspected or probable) COVID-19 diagnosis through polymerase chain reaction (PCR) test, antibody test, or a clinical diagnosis.
2. Study specifies the follow-up time AND this follow-up time has either a median, average, or point estimate of at least two months (60 days). If the study only provides a range and no point estimate, the lower value of the range is at least two months.
3. Study provides at least one of the following:
   - an overall (not symptom-specific) prevalence outcome with a sample size ≥ 323;
   - a risk factor reported as an odds ratio or adjusted odds ratio (not a hazard ratio or relative risk);
   - a symptom-specific prevalence outcome with a sample size > 30.

   For the prevalence-based options, the paper must report the prevalence explicitly. Test-specific metrics (CT scans, plasma levels, frailty tests, etc.) are not valid substitutes.

**Exclusion criteria**

1. Study has a non-human population.
2. The full text and abstract are not written in English.
3. Study is a case study or review.
4. Study defines long-COVID as persistent symptoms lasting 28 days (or any value shorter than 2 months).
5. Study takes place in a long-COVID clinic or any long-COVID-specific population where all individuals are already symptomatic, rather than a general population followed up after a COVID diagnosis.
6. Study population only includes healthcare workers, residents of nursing homes, and/or those in long-term care facilities.

These nine criteria are concatenated into a single block that gets embedded directly into the screening prompt. Two short clarifications are appended to the bottom of the block — one for conditional clauses (“if X, then Y”) and one for AND clauses — added during prompt iteration when models were misinterpreting the intended logic.

##### Screening prompt with chain-of-thought

The full-text screening prompt instantiates the criteria block inside a short framing prompt and ships the paper’s title, abstract, and full text along with it. As sent to the model:

```
You are an expert researcher conducting a meta-analysis.
You are tasked with evaluating the provided study against the inclusion
and exclusion criteria for this meta-analysis.

Meta-analysis Objective:
The objective is to evaluate the global prevalence and risk factors of
long COVID, its subtypes and reported symptoms.

<criteria_block>     <!-- see "Screening criteria" above -->

Your task is to assign a value of True or False to each criterion.

Title:     <paper_title>
Abstract:  <paper_abstract>
Full text: <paper_full_text>     <!-- only during full-text screening -->
```

The abstract-screening prompt is structurally identical except that it omits the full-text body — the request takes only the title and abstract.

The model is required to answer in a fixed structured format. Each criterion gets a paired chain-of-thought reasoning field followed by a boolean verdict, in fixed order:

*Excerpt from analysis/s1_end_to_end_performance/s2_full_text_screening/prompts/prompts.py (lines 101–119) — FullTextScreeningCriteriaCoTResponse — chain-of-thought response schema.*

```python
class FullTextScreeningCriteriaCoTResponse(BaseModel):
    i_1_cot: str = Field(..., description="Think step by step about
 ↪  inclusion criteria #1.")
    i_1: bool = Field(..., description=CRITERIA_DESCRIPTIONS["i_1"])
    i_2_cot: str = Field(..., description="Think step by step about
 ↪  inclusion criteria #2.")
    i_2: bool = Field(..., description=CRITERIA_DESCRIPTIONS["i_2"])
    i_3_cot: str = Field(..., description="Think step by step about
 ↪  inclusion criteria #3.")
    i_3: bool = Field(..., description=CRITERIA_DESCRIPTIONS["i_3"])
    e_1_cot: str = Field(..., description="Think step by step about
 ↪  exclusion criteria #1.")
    e_1: bool = Field(..., description=CRITERIA_DESCRIPTIONS["e_1"])
    e_2_cot: str = Field(..., description="Think step by step about
 ↪  exclusion criteria #2.")
    e_2: bool = Field(..., description=CRITERIA_DESCRIPTIONS["e_2"])
    e_3_cot: str = Field(..., description="Think step by step about
 ↪  exclusion criteria #3.")
    e_3: bool = Field(..., description=CRITERIA_DESCRIPTIONS["e_3"])
    e_4_cot: str = Field(..., description="Think step by step about
 ↪  exclusion criteria #4.")
    e_4: bool = Field(..., description=CRITERIA_DESCRIPTIONS["e_4"])
    e_5_cot: str = Field(..., description="Think step by step about
 ↪  exclusion criteria #5.")
    e_5: bool = Field(..., description=CRITERIA_DESCRIPTIONS["e_5"])
    e_6_cot: str = Field(..., description="Think step by step about
 ↪  exclusion criteria #6.")
    e_6: bool = Field(..., description=CRITERIA_DESCRIPTIONS["e_6"])
```

The `_cot` field comes before its corresponding boolean. Because the API streams tokens left-to-right, this forces the model to write its reasoning before it commits to a verdict. The final include/exclude decision is computed downstream from the nine booleans (include if all `i_*` are True and all `e_*` are False).

#### Data extraction fields

The original systematic review included 442 studies after full-text screening, of which 429 contributed to at least one quantitative synthesis. The benchmark does not perform structured extraction on all 442 studies. It focuses on the 144 study-level records that contributed to the overall long-COVID prevalence analysis because the downstream benchmark meta-analysis uses the overall long-COVID case count and total sample size. Those 144 records represent 143 unique publications: Wu 2024 (“Factors Associated With Long COVID: Insights From Two Nationwide Surveys”) contributed separate BRFSS and NHIS cohort rows. Because the model processes one PDF per call and cannot distinguish multiple cohorts within a single publication, both rows from that paper were removed, leaving 142 papers for data extraction.

For each of these papers, the model populates six fields from the paper text — four categorical and two numerical:

| Field | Type | Allowed values |
| --- | --- | --- |
| `region` | categorical | Africa · Asia · Europe · North America · South America · Oceania · Multi-regional |
| `hospitalization_status` | categorical | Hospitalized · Non-hospitalized · Hospitalized and Non-hospitalized Mix |
| `adult_status` | categorical | Adults · Children · Mixed |
| `follow_up_time` | categorical | < 1 year · 1 – 2 years · 2+ years |

| Field | Type | Allowed values |
| --- | --- | --- |
| `total_sample_size` | integer | participants in the cohort for the selected follow-up time |
| `long_covid_samples` | integer | participants with long-COVID per the study’s definition |

The categorical values are enforced at the schema level using Pydantic `Literal` types. Instructor/Pydantic validates each returned response, and an off-list value is retried rather than accepted into a parsed result row.

Three of the four categorical fields ship with detailed natural-language guidance that is passed to the model alongside the field name. The descriptions resolve edge cases that surfaced repeatedly during the original meta-analysis.

For `hospitalization_status`:

> *Hospitalized*: participants having been treated in the hospital, intensive care unit (ICU), or are inpatients.
>
> *Hospitalized and Non-hospitalized Mix*: either no specific mention of either hospitalized only or non-hospitalized only (frequent in studies with mass survey data), OR specific mention that both hospitalized and non-hospitalized participants were recruited.
>
> *Non-hospitalized*: outpatients or explicitly stating non-hospitalized participants.
>
> If a study recruited participants who were hospitalized and later sent to an outpatient clinic for follow-up, the cohort belongs to the Hospitalized group.

For `adult_status`:

> *Adults*: explicitly mentions adults or $\geq$ 18-year-old participants. This usually occurs in the participant eligibility criteria in the methods section.
>
> *Mixed*: “No specific mention or either an adult only or children only cohort — this is the default answer when no specific information is provided.”
>
> *Children*: explicitly mentions children or non-adults who are $<$ 18 years old.
>
> If a study specifies that participants are adults $\geq$ 16 years old, the study cohort belongs to the Mixed group.

The quoted `Mixed` definition is retained verbatim from the executable historical prompt for reproducibility. Its “adult only or children only” clause is semantically inconsistent with the adjacent `Adults` and `Children` labels; the archived model outputs may reflect that ambiguity, so the publication snapshot does not silently revise it.

For `follow_up_time`:

> $<$ *1 year*: the single estimate provided is between 60 and 364 days inclusive, or between 2 and $<$ 12 months.
>
> *1 – 2 years*: between 365 and 729 days inclusive, or between 1 and $<$ 2 years.
>
> *2+ years*: $\geq$ 730 days, or at least 2 years.
>
> The study may report follow-up time as a single value, as a mean with standard deviation, or as a median with IQR or range. In the latter two cases, use the mean/median to select the follow-up time. The study may also report multiple independent follow-up times; in those cases, use the longest follow-up time to select your answer.

#### Data extraction prompt with chain-of-thought

The prompt for data extraction is intentionally minimal — most of the field-specific guidance lives in the schema descriptions above, not the prompt body. As sent to the model:

```
You are an expert researcher conducting a meta-analysis.
You are extracting structured data for a long COVID meta-analysis from
the provided research paper text.
For each field, think step by step about your answer before providing it.
Return your answer strictly in the specified response schema.

Source file: <filename>
Full text:   <paper_full_text>
```

The chain-of-thought variant of the schema interleaves a `<field>_cot: str` reasoning field before each of the six values, mirroring the screening pattern. The model writes its reasoning for each field, then commits to a value drawn from the allowed set in the table above.

##### Structured outputs with validation and retries

Both stages use `instructor` layered on top of the OpenAI SDK to enforce response-shape compliance. We hand instructor a Pydantic class; it translates that into a JSON schema, sends it to the API as the response format, and validates the returned response against the schema on receipt.

When validation fails, the request is retried — but with one important addition. The original validation error is appended to the conversation as a follow-up user message before the retry: *“Be absolutely sure to follow the structured format. Invalid responses will generate errors such as this: ”*. The model’s next attempt thus sees its previous (invalid) output and a concrete description of what was wrong. In practice this is enough to recover from the vast majority of schema violations within one or two retries; the cap is `MAX_ATTEMPTS=3` before a request is recorded as failed.

The same retry mechanism also handles rate-limit errors, transport timeouts, and connection errors, with each class incrementing its own counter on the run’s status tracker for end-of-run diagnostics.

##### Parallel request processing

The throttler in `pipeline/request_parallel_processor.py` is the runtime engine that turns a list of independent API requests into a coordinated parallel batch. Each model has its own pair of OpenAI rate limits — a maximum requests-per-minute and a maximum tokens-per-minute — and the throttler maintains a continuously-refilling budget for both. A request is dispatched only when its model has both a free request slot and enough token headroom to cover the request’s predicted token cost (estimated from the prompt length, the JSON-serialized response schema, and a moving average of completion tokens observed on recent successful calls).

Within those per-model budgets, requests are issued asynchronously and retried automatically on rate-limit, timeout, connection, and validation errors. The runner can dispatch requests across all ten models concurrently while respecting each model’s configured limits. Actual wall-clock time depends on account rate tiers, model latency, retries, and corpus size.

### S1. End-to-end performance

#### S1.1 Abstract screening

##### Cross-model abstract-screening decisions

Each row in the heatmap below is drawn from the 8,330-paper complete-case intersection across the human labels and all ten models (sampled to 500 for visual clarity). The full ground-truth corpus contains 8,340 papers; ten are absent because GPT-4.1-nano has no parsed result for those records. The first column shows the human reviewer decision and each subsequent column shows one of ten LLMs’ include/exclude decisions for the same paper. The donut charts show the percentage included across the 8,330 complete cases.

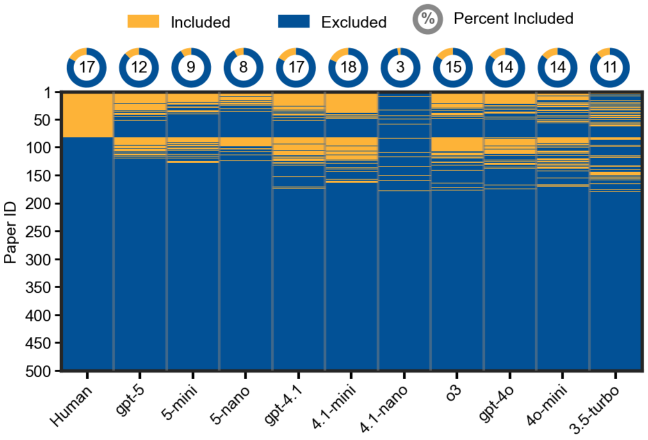

Figure 1: Cross-model abstract-screening decision heatmap. Yellow indicates inclusion, blue indicates exclusion. Rows are sampled papers ordered by the human decision and then by total model agreement; columns are the human reviewer (left) followed by each of the ten LLMs in `MODEL_ORDER`. Donut charts show the proportion of papers each column included across the 8,330-paper complete-case intersection.

#### Predictive value of human–model agreement at abstract screening

The headline precision / recall / F1 figure in the main text scores each model’s abstract-screening decisions against the *human abstract-screening* labels — so any paper the human reviewer dropped at abstract is fixed as a “True negative” by construction, regardless of what would have happened at full-text review. This section reframes the same data against a different endpoint: of the papers the human reviewer *included* at abstract, which ones actually survived full-text screening, and does the LLM’s abstract-level decision carry independent information about that outcome?

We use GPT-5 to illustrate the breakdown, then generalise the same quantity across all ten models.

**The GPT-5 illustration** Of 8,340 abstracts in the corpus, human reviewers included 1,407 — a 17% include rate — and excluded the remaining 6,933. Within that human-included slice, GPT-5 split the papers roughly evenly: 601 were *also* included by GPT-5 (human + GPT-5 agree to include), and 806 were excluded by GPT-5 even though the human had included them (human-only includes).

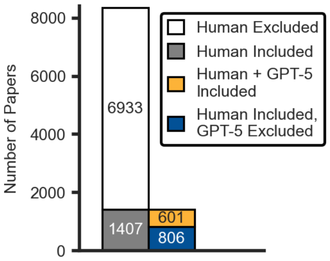

Figure 2: Human reviewers included 1,407 abstracts and excluded 6,933. Within the human-included slice, GPT-5 agreed to include 601 papers and excluded the remaining 806.

That split is interesting only if the two GPT-5 subsets behave differently at the next gate. They do. Of the 1,407 human-included abstracts, 430 were ultimately included at full-text (31% — the baseline conversion rate for any paper the human waved through at abstract). But that 31% is an average across the two GPT-5 subsets, which look very different:

- The 601 papers **GPT-5 also included** convert at 302/601 = **50%** at full-text — well above the baseline.

- The 806 papers **GPT-5 excluded at abstract** convert at 128/806 = **16%** at full-text — well below the baseline.

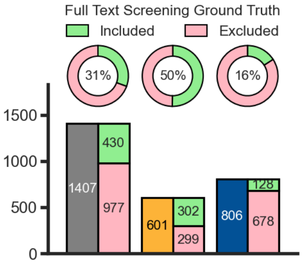

Figure 3: Full-text screening outcomes for the 1,407 abstracts included by the human reviewer, stratified by GPT-5’s abstract-screening decision. Left bar: all 1,407 human-included abstracts, of which 430 (31%) were ultimately included at full-text. Middle bar: the 601 abstracts where human + GPT-5 both included, of which 302 (50%) were included at full-text. Right bar: the 806 abstracts where the human included but GPT-5 excluded, of which only 128 (16%) were included at full-text. Donuts above each bar show the corresponding full-text inclusion rate.

So when the human reviewer and GPT-5 agree to include, the paper is roughly 1.6× as likely to survive full-text as the average human-included abstract; when they disagree, it’s roughly half as likely. The GPT-5 disagreements aren’t noise — they’re picking up exclusion signal the human abstract-screener missed.

**Generalisation across all ten models** The same pattern holds for every model in the panel, with the size of the gap tracking model capability. For each of the ten LLMs we recompute the two full-text conversion rates: papers both the human and that model included at abstract, versus papers the human included but the model excluded.

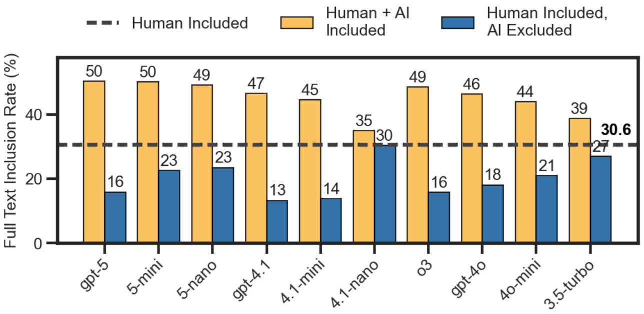

Figure 4: Full-text inclusion rate for human-included abstracts, stratified by each model’s abstract-screening decision. Yellow bars: human + model both included at abstract. Blue bars: human included, model excluded. Dashed line: 30.6% baseline (full-text inclusion rate across all 1,407 human-included abstracts). Every model except GPT-4.1-nano shows a positive yellow vs blue gap; GPT-5 and GPT-4.1 share the largest gap (34 percentage points).

Across the panel, the yellow bar (model + human agree to include) sits above the dashed baseline and the blue bar (human includes, model excludes) sits below it. The gap between the two bars is the per-model effect size of the same signal demonstrated for GPT-5 above: GPT-5 and GPT-4.1 share the largest gap (34 percentage points), o3 is just behind (33pp), and the remaining models in the GPT-5, GPT-4.1, and GPT-4o families fall between 23 and 31pp. GPT-4.1-nano is the one exception, with a gap of only 5pp — its yellow and blue bars are nearly tied, indicating that its abstract-screening decisions are not predictive of the downstream full-text outcome.

The practical implication is that human and model abstract-screening decisions are complementary rather than redundant. Requiring agreement between the two before passing a paper to full-text would substantially enrich the full-text caseload for studies that ultimately get included, while passing only papers that the human included alone would not.

#### Per-criterion model decisions across all ten models

The cross-model heatmap above collapses each model's reasoning to a single include/exclude column. The criteria-level heatmaps below show the same set of papers with the underlying per-criterion judgements exposed: one column per inclusion criterion (`i_1`, `i_2`, `i_3` — population, follow-up time, sample size) and one per exclusion criterion (`e_1`–`e_6`), with the final include/exclude decision in the first two columns. The 10-model figure does not fit on a single supplement page, so it is split into the first five and last five models in `MODEL_ORDER`.

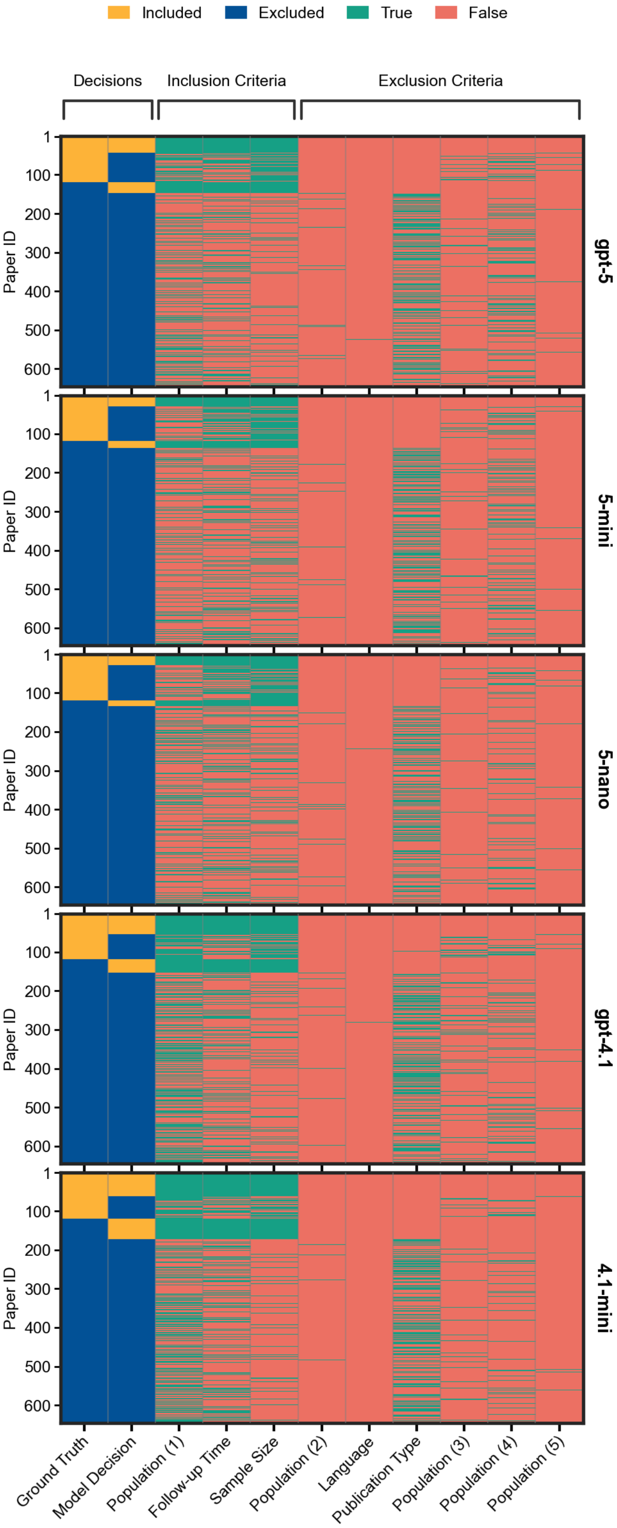

Figure 5: Criteria-level abstract-screening decisions for the first five models (gpt-5, gpt-5-mini, gpt-5-nano, gpt-4.1, gpt-4.1-mini). Each row is a paper; the first two columns are the human and model include/exclude decisions, followed by three inclusion-criteria columns and six exclusion-criteria columns. Yellow/blue: included/excluded. Green/red: criterion True/False. Papers are ordered within each panel by the human decision and then by the model decision.

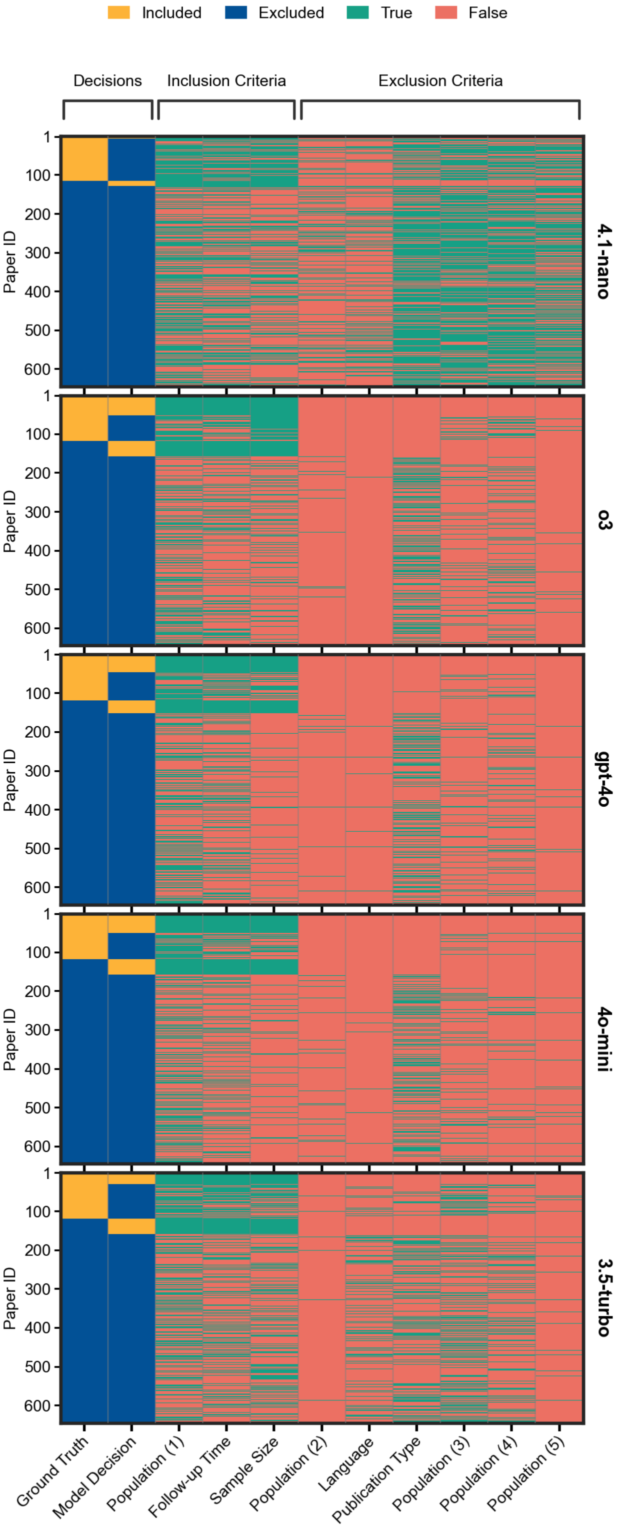

Figure 6: Criteria-level abstract-screening decisions for the remaining five models (gpt-4.1-nano, o3, gpt-4o, gpt-4o-mini, gpt-3.5-turbo). Column layout and ordering match the figure above.

#### Six-metric per-model panels

For completeness, the figures below give Accuracy, Precision, Recall, F1, Specificity (TNR), and False Positive Rate per model at abstract screening. The main-text figure shows only Precision, Recall, and F1; these panels add the remaining three classification metrics, evaluated against both the Abstract-screening (human abstract-screening) and Full-text-screening (human full-text-screening) ground truths.

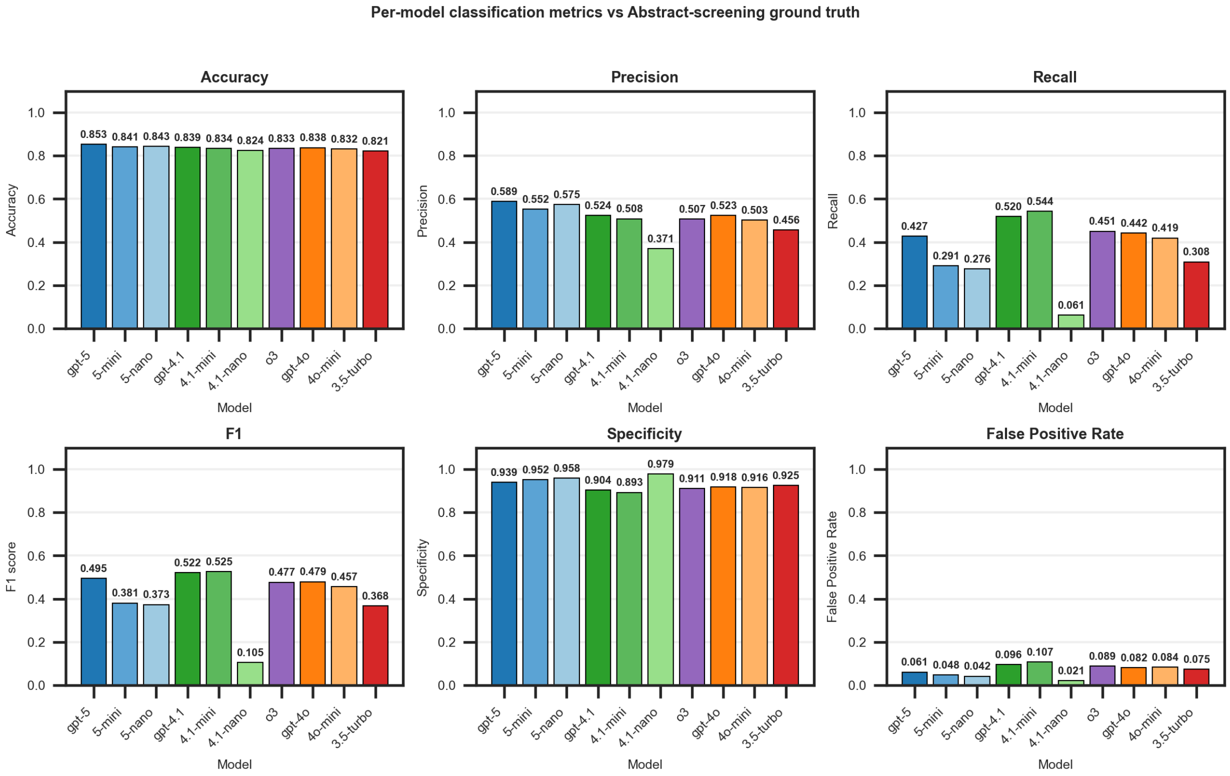

Figure 7: Six-metric per-model panel evaluated against the Abstract-screening (human abstract-screening) ground truth.

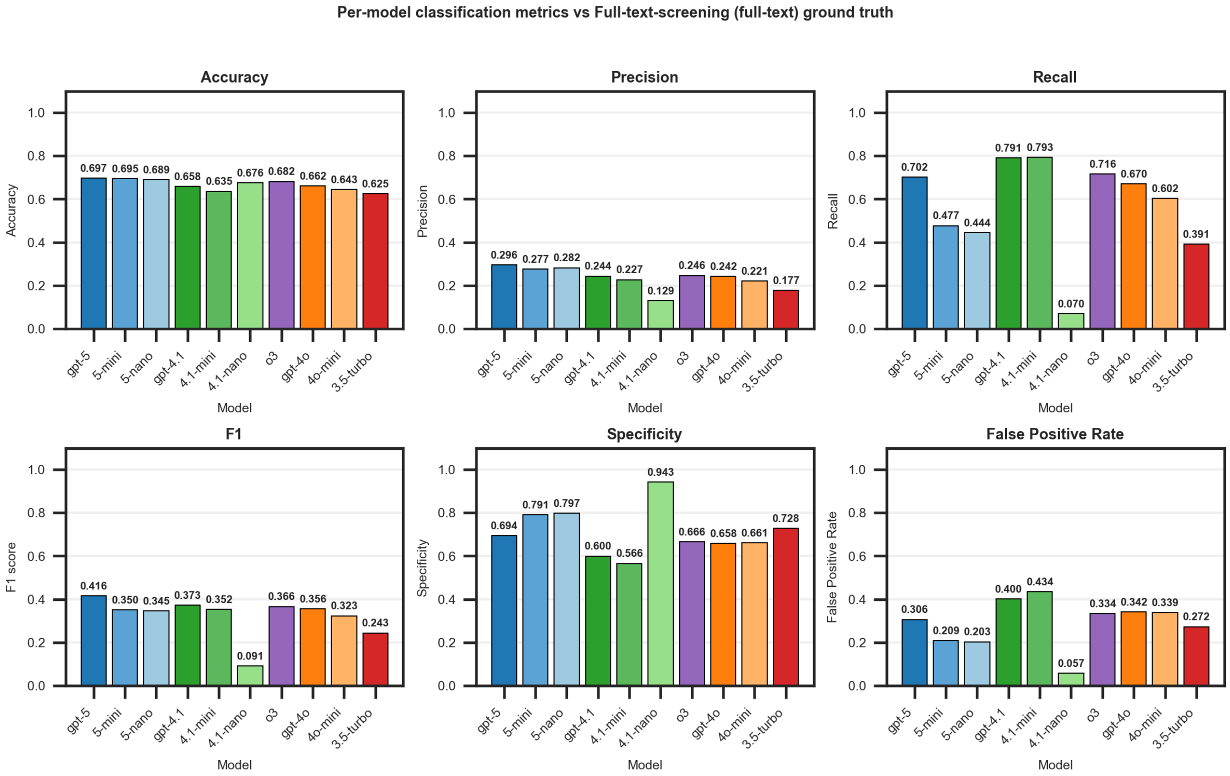

Figure 8: Six-metric per-model panel evaluated against the Full-text-screening (human full-text-screening) ground truth.

#### S1.2 Full-text screening

##### Methods note: exclusion-reason mapping (human → AI criteria)

**Setup** We want to know not just whether models reach the same include/exclude decisions as the human reviewers, but whether they reach those decisions for the *same reasons*. This section documents how we mapped the human exclusion reasons recorded by the original reviewers to the AI's per-criterion judgements, the cleanup steps the human-side data required first, and the methodological choices that shape the resulting comparison.

**The 10 raw human exclusion reasons** From a direct Covidence export, every excluded paper carries one of the following ten reason tags:

| Raw human reason | Count |
| --- | ---: |
| Wrong Outcome | 226 |
| Wrong Population | 171 |
| Wrong Follow-up Time | 138 |
| Wrong Publication Type | 88 |
| Sample Size | 42 |
| Language | 28 |
| Same Cohort | 24 |
| Duplicated | 16 |
| Wrong Index Date | 4 |
| Abstract Only | 266 |
| **Total** | **1,003** |

**Cleanup pipeline: filter, flip, rename, merge** Before the AI evaluation, the raw ground truth goes through four transformations, each motivated by a specific issue with the data. These are implemented in `lib/data_loaders.py`.

**1. Three categories filtered out as outside the AI’s evaluable universe.** The AI is given each paper’s full text; if there is no full text or the paper is not really a full-text research article, no meaningful per-criterion judgement is possible:

| Filtered reason | Count | Why |
|---|---:|---|
| Abstract Only | 266 | No full text was available; the AI has nothing to evaluate. |
| Wrong Publication Type | 88 | Conference abstracts and similar non-articles. |
| Duplicated | 16 | Duplicate database entries. |
| Page-length filter (< 4 or > 50 pages) | 18 | Outliers like errata or full books mis-tagged as articles. See the page-length section below. |

**2. `Same Cohort` (24 papers) is flipped to *included*.** A “Same Cohort” tag means the paper studied the same study population (with the same outcomes and similar follow-up time) as another paper that was already included. This is a cohort-level redundancy decision, not a per-paper criteria failure — the paper itself satisfies the inclusion criteria. Detecting it would require comparing every candidate paper against the rest of the corpus, which is outside the scope of this single-paper screening task. We therefore flip these to `Is_Included = True` and let the AI be evaluated on whether it would include each paper on its own merits.

**3. `Wrong Index Date` (4 papers) is renamed to `Wrong Follow-up Time`.** “Wrong Index Date” means the study did not provide a start/index date, so a follow-up duration could not be computed. This is a sub-failure of the same criterion (`i_2`, follow-up time $\geq$ 60 days), so the two are merged into one label.

**4. `Wrong Outcome` and `Wrong Population` are merged into `Population`.** Through conversation with the original-paper authors, we learned that these two tags were used semi-interchangeably during review: their decision-making framework had overlapping concerns between the two concepts and the choice between them was often arbitrary. Treating them as separate reasons would propagate that arbitrariness into the AI evaluation. We merge them into a single `Population` bucket.

Across all four steps, 1,003 raw exclusions reduce to **590 excluded papers across 5 analysis categories**: 371 dropped by the named filters (267 + 88 + 16), 24 moved to Is_Included by the Same Cohort flip, and 18 removed by the page-length filter. The page-length filter also removes 10 papers from the included set, so the analysis dataset is 1,010 papers total (420 included + 590 excluded).

**Mapping the 5 analysis categories to AI criteria** Each surviving human reason is mapped to the set of AI criteria whose failure (inclusion-False or exclusion-True) would correspond to that same reason:

| Human reason | AI criteria mapped | Criterion text (abridged) |
|---|---|---|
| Sample Size | `i_3` | Required outcome with adequate sample size. |

| Human reason | AI criteria mapped | Criterion text (abridged) |
| --- | --- | --- |
| Follow-up Time | `i_2` | Follow-up ≥ 60 days specified. |
| Population | `i_1`, `e_1`, `e_4`, `e_5`, `e_6` | Confirmed COVID diagnosis (i_1); non-human (e_1); short long-COVID definition (e_4); long-COVID-only clinic (e_5); HCWs / nursing-home only (e_6). |
| Publication Type | `e_3` | Case study or review. |
| Language | `e_2` | Full text not in English. |

The mapping in code:

*Excerpt from analysis/s1_end_to_end_performance/s2_full_text_screening/processing/exclusion_analysis.py (lines 70–77) — get_exclusion_reason_mapping (combine_population_outcome=True).*

```python
            "Publication Type": ["e_3"],
            "Language": ["e_2"],
        }
    return EXCLUSION_REASON_TO_CRITERIA

def normalize_human_exclusion_reason(reason: str,
↪   combine_population_outcome: bool = True) -> str:
    """Normalize raw Covidence exclusion reasons into the published
    ↪   categories."""
```

`Publication Type` is in the table for completeness but has zero papers in the analysis set: every paper humans tagged this way was already filtered out as a non-article (step 1 above).

The resulting per-reason distribution is dominated by Population, with a long tail through Follow-up Time, Sample Size, and Language:

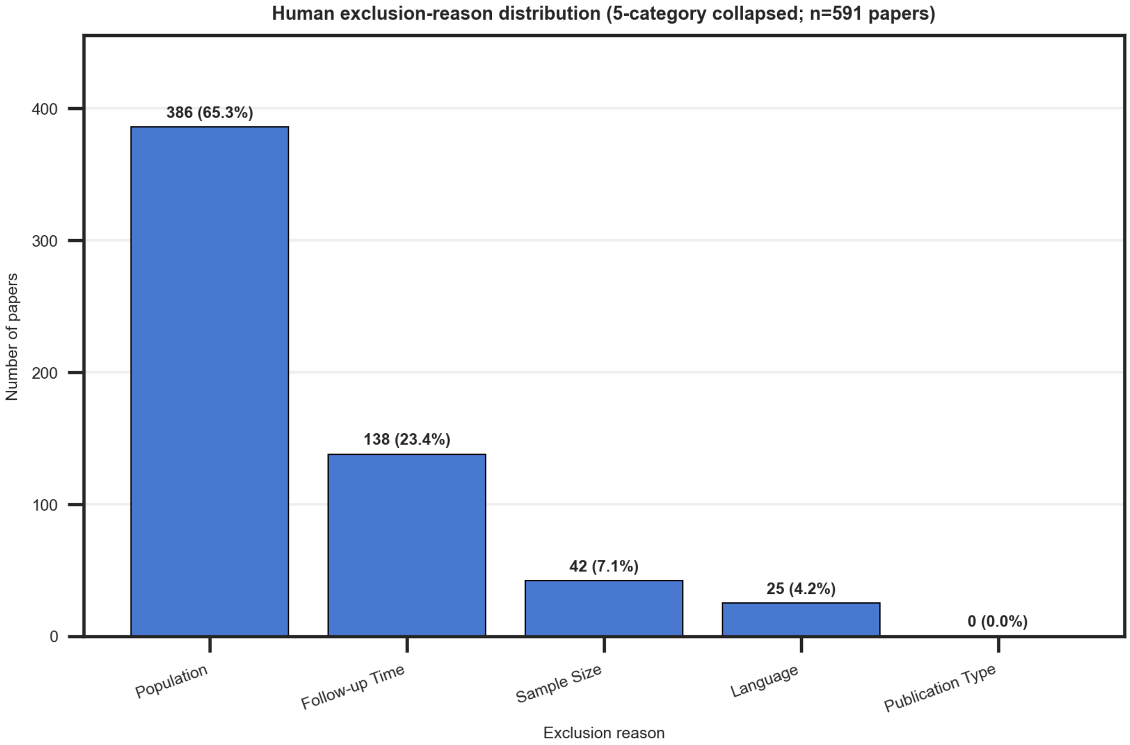

Figure 9: Distribution of human exclusion reasons after filtering and merging (5 analysis categories; n=590 excluded papers).

**Why we don’t compute a precision-style agreement metric** The original reviewers used Covidence for full-text screening, which requires a single “exclusion reason” tag per excluded paper even when several criteria from the protocol apply. The AI’s `criteria_cot` evaluation, in contrast, scores every inclusion and exclusion criterion independently and frequently flags multiple reasons for the same paper. So on any paper where multiple criteria genuinely fail, we know the AI’s full set of flags but only one of the human’s possible reasons, and we have no record of which others were considered or rejected.

This rules out the standard precision/recall framing. We cannot tell whether an AI that flags two reasons is right twice or right once and wrong once, since we don’t know what the human’s full set of applicable reasons was. The two natural simplifications each have limitations:

- **Lenient (AI’s flagged set contains the human’s tag).** No precision component: an AI that flags every criterion on every paper scores 100% by construction.
- **Strict (AI’s flagged set equals exactly the human’s tag).** The AI is penalised for flagging additional reasons even when those flags may be legitimate failures the human did not record.

We report both views as per-model averages, side by side, since neither alone is conclusive. $n$ under each model is the number of papers excluded by both human and AI; GPT-3.5-turbo’s n is artificially small because context-length failures prevented it from evaluating ~36% of papers — see the GPT-3.5-turbo caveat below.

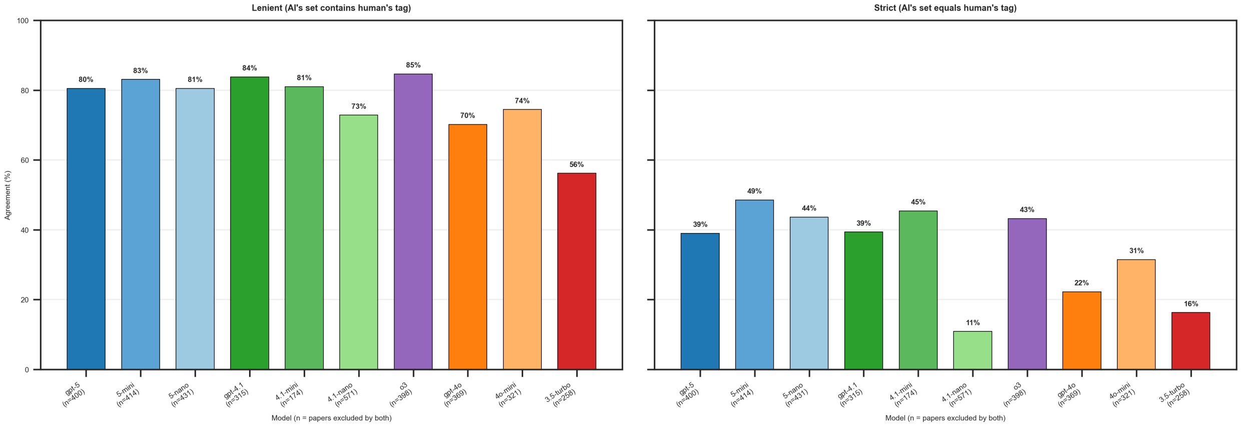

Figure 10: Per-model exclusion-reason agreement under the lenient (left, AI's set contains human's tag) and strict (right, AI's set equals human's tag) definitions. GPT-4.1-nano collapses from 73% lenient to 11% strict, confirming that its lenient score is driven by broad flagging rather than precise reasoning.

**Per-reason breakdown (lenient)** Decomposing the lenient metric by which human reason was tagged shows where the score comes from. Cells show the lenient agreement rate; $n$ is the number of both-excluded papers in that (model, reason) pair.

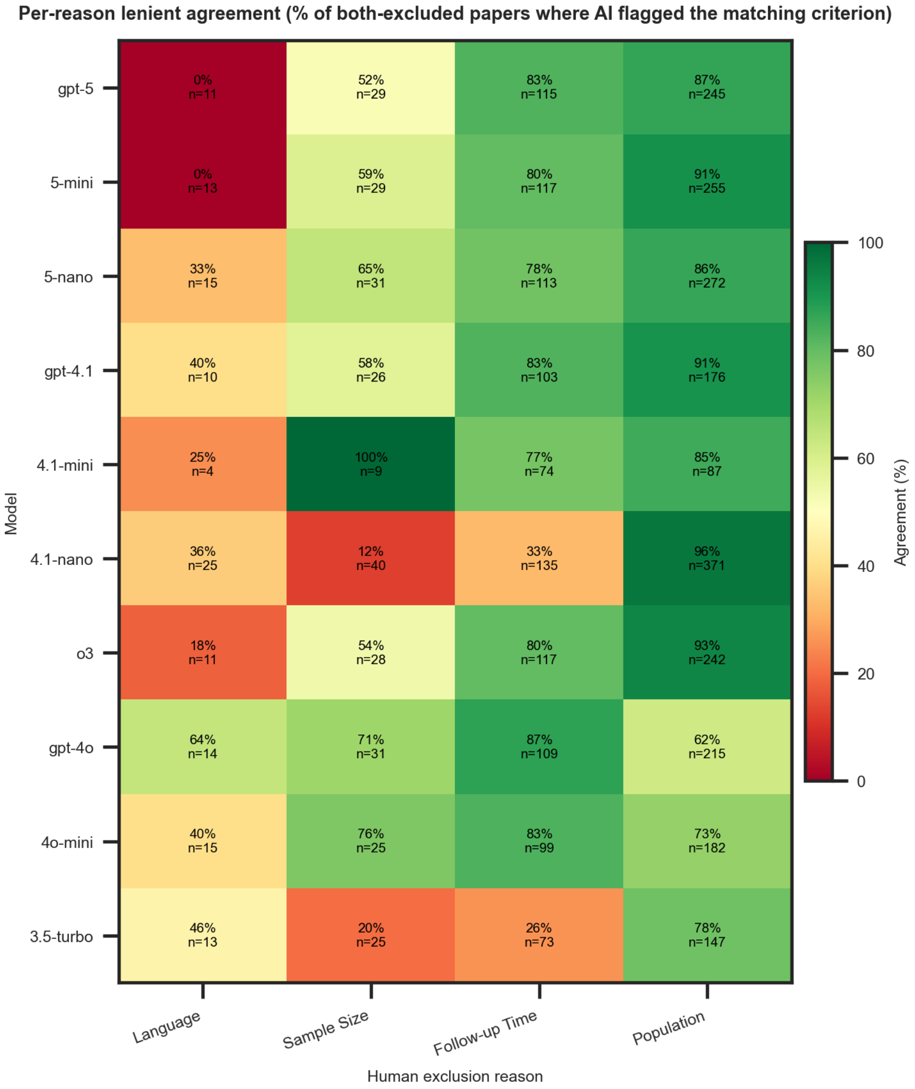

Figure 11: Per-(model, human reason) lenient agreement heatmap. Publication Type is omitted because all human-tagged Publication-Type papers were filtered out before AI evaluation.

Two things stand out:

- **Population dominates the headline lenient score.** It is both the largest bucket (386 papers) and the easiest to “agree” on, because five AI criteria map to it and flagging any one suffices. GPT-4.1-nano’s Population column is 97% — largely a function of how broadly it flags exclusion criteria, which is why its strict score in the bar chart above collapses to 11%.
- **The GPT-5 family never agrees on Language (0% across all three models).** GPT-5 / 5-mini / 5-nano almost never set `e_2 = True`, even when the paper has been tagged Language by humans. They reach the exclude decision a different way (via i_1 or i_3). This is the cleanest example of “right *what*, different *why*” in the data.

**AI-criteria activation rates** Per-model activation rates for each of the 9 criteria, as a percentage of total criteria flags (so each model’s trace integrates to 100%). Ground truth is intentionally omitted: the human-vs-AI mapping is asymmetric in exactly the way described above, so a single ground-truth trace would be misleading. Models are grouped by family for readability.

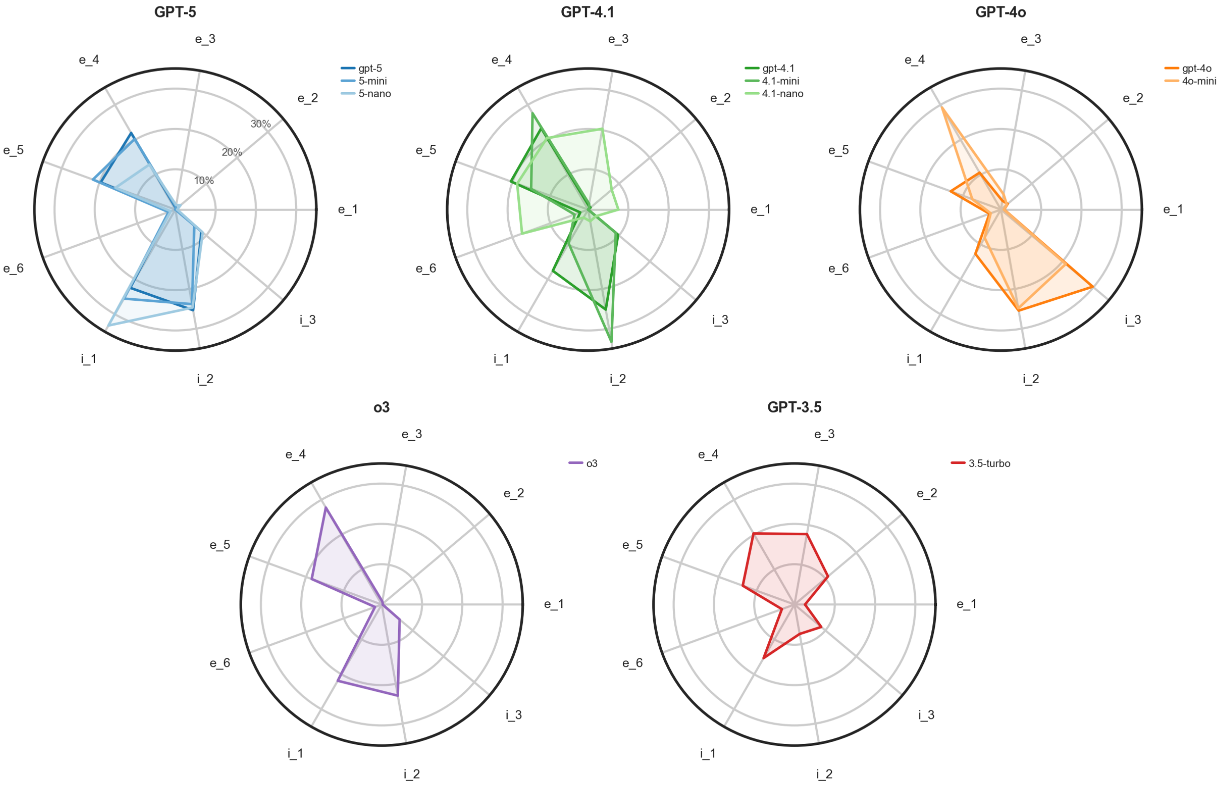

Figure 12: Per-criterion activation rate, grouped by model family (radar). GPT-4.1-nano covers a much larger area than the other GPT-4.1 family members — its broad flagging is what powers the lenient agreement score.

The radar above aggregates activation rates across all papers. The two figures below show the same information per-paper for all ten models: each row is a paper; the first two columns are the human and model include/exclude decisions; the next three columns are the inclusion criteria (`i_1`–`i_3`: population, follow-up time, sample size); the final six are the exclusion criteria (`e_1`–`e_6`). The main-text Figure 2f shows the same view restricted to GPT-5, GPT-3.5-turbo, and GPT-4.1-nano. The 10-model figure does not fit on a single supplement page, so it is split into the first five and last five models in `MODEL_ORDER`.

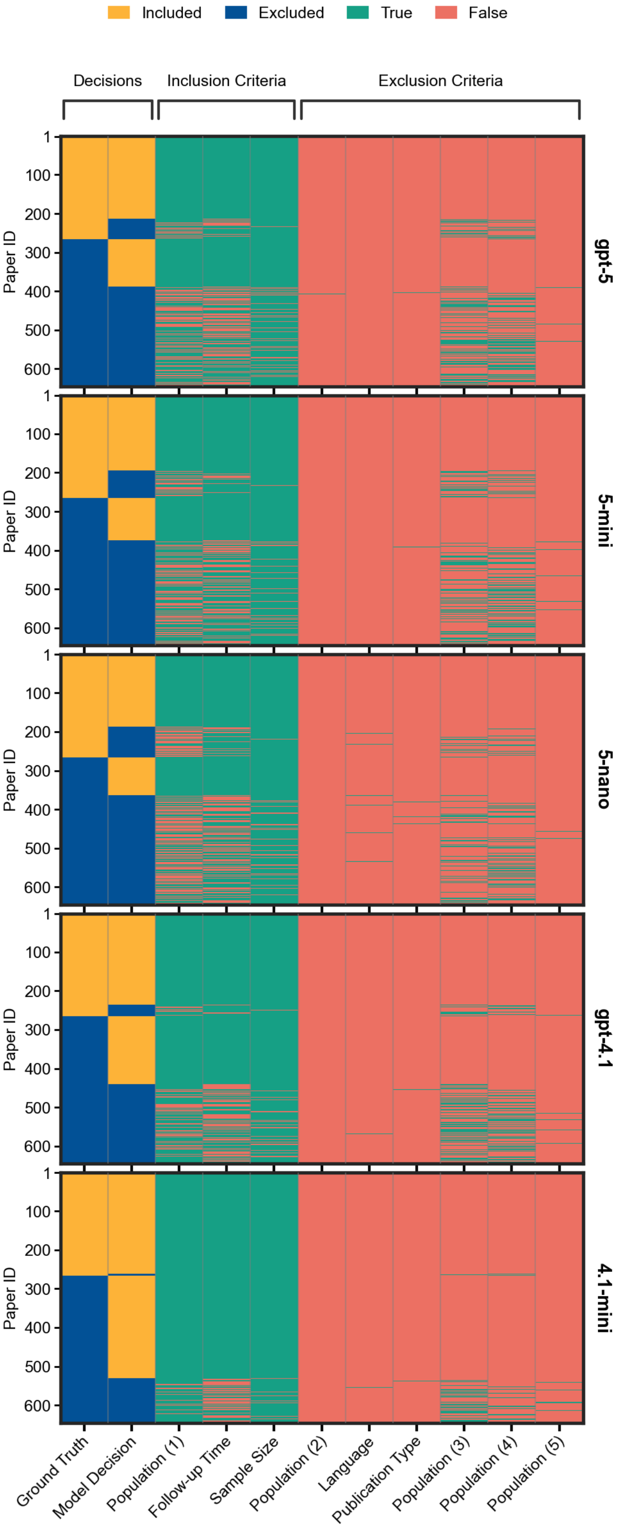

Figure 13: Criteria-level full-text screening decisions for the first five models (gpt-5, gpt-5-mini, gpt-5-nano, gpt-4.1, gpt-4.1-mini). Yellow/blue: included/excluded. Green/red: criterion True/False. Papers are ordered within each panel by the human decision and then by the model decision.

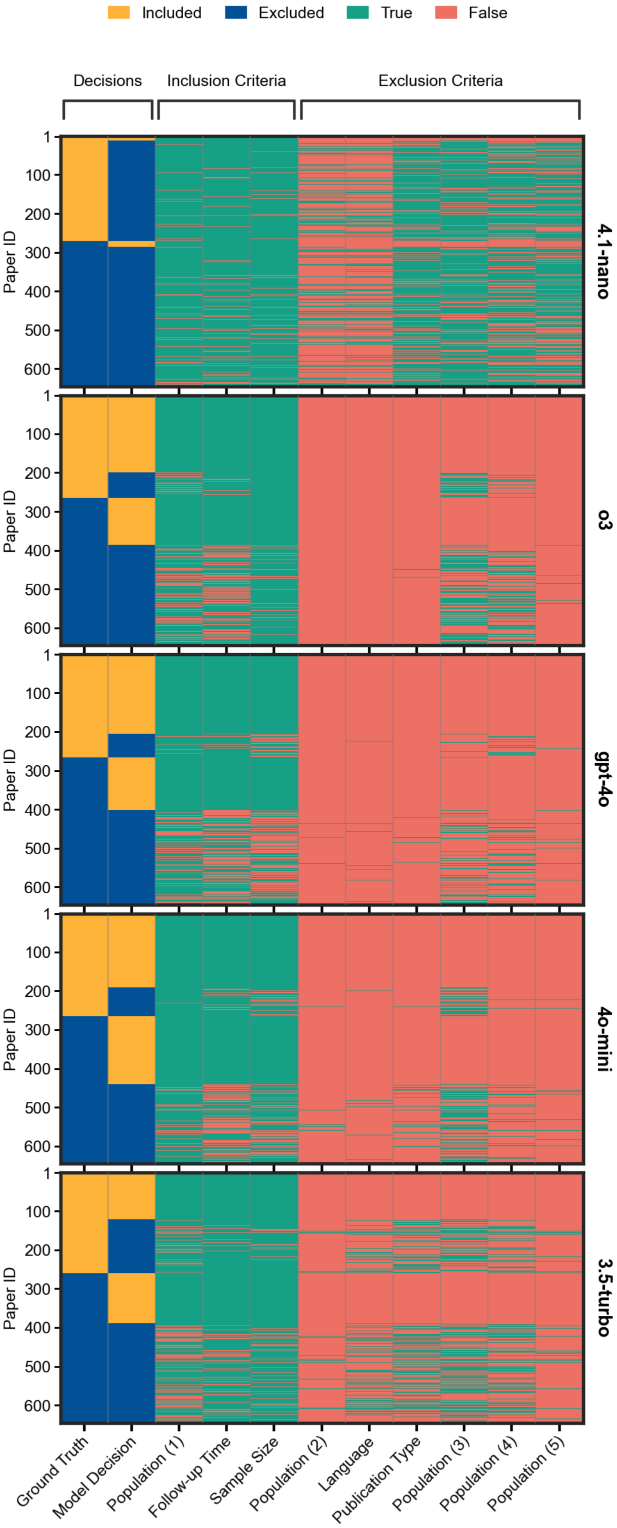

Figure 14: Criteria-level full-text screening decisions for the remaining five models (gpt-4.1-nano, o3, gpt-4o, gpt-4o-mini, gpt-3.5-turbo). Column layout and ordering match the figure above.

**What we use in the main text** Because no scalar agreement metric fully resolves the one-tag-per-paper constraint, the main text instead compares the *distribution* of reasons. Each individual human tag may be one of several applicable, but averaged across hundreds of papers, the distribution should still be informative — and it does not require us to assume that the human's tag was the only applicable one. The radar chart in the main text overlays each model's per-reason distribution against the human distribution.

#### Methods note: GPT-3.5-turbo context-limit caveat

**Issue** GPT-3.5-turbo has a 16,385-token maximum context length, much smaller than the other models in this benchmark ($\geq$ 128k). Many full-text papers exceed this limit when combined with the prompt and structured-output schema.

**Result** GPT-3.5-turbo successfully processed only **647 of 1,010 papers (64%)** in the Full-text-screening evaluation; 363 papers (36%) have no parsed result. The archived outputs do not retain a reliable, mutually exclusive failure taxonomy, so we do not assign those 363 missing results to more specific error categories here. Context-window and structured-output failures were known constraints of this model, but their separate counts cannot be reconstructed from the publication snapshot.

**Impact on cross-model heatmap** The cross-model heatmap is computed over the intersection of papers all 10 models successfully evaluated:

| Model | Papers processed | % |
| --- | ---: | ---: |
| gpt-5, gpt-5-mini, gpt-5-nano | 1,010 | 100% |
| gpt-4.1, gpt-4.1-mini | 1,010 | 100% |
| gpt-4.1-nano | 1,008 | 99.8% |
| gpt-4o, gpt-4o-mini | 1,010 | 100% |
| o3 | 1,010 | 100% |
| **gpt-3.5-turbo** | **647** | **64%** |
| **Intersection (all 10)** | **645** | |

GPT-3.5-turbo's metrics in this study should be interpreted as a lower bound, computed on the easier/shorter subset of papers that fit in its context window.

#### Prompt evolution

**Why we iterated** Running the original meta-analysis criteria as written (v1) produced a usable baseline result: a mean F1 of about 0.52 across the 10 models, which is to say a working full-text screener out of the box. The iteration described here did not push that number into a different regime — the final prompt's mean F1 is about 0.59, a real but ultimately modest improvement. What the iteration did do, however, was *expose which parts of the original criteria were load-bearing and which were incomplete*.

When we examined where the model disagreed with the published human decisions, the picture that emerged was not “the model is interpreting the criteria incorrectly.” It was that the original criteria, drafted by the human reviewers for their own manual use, had not comprehensively captured all of the decision-making rules the reviewers were actually applying. Several criteria relied in practice on conventions that the reviewers shared tacitly but had never written down: what counts as a long-COVID outcome, how to handle ambiguous follow-up time descriptors, when a cohort recruited from a long-COVID clinic should be treated as a different population. The model was applying the criteria *as written*, and the humans were applying the criteria *as written, plus a small set of unwritten conventions*. The iteration was the process of surfacing those conventions and writing them into the prompt.

**Four stages**

| Stage | What changed | Why |
| --- | --- | --- |
| **v1 — original criteria** | Direct port of the published meta-analysis criteria. 4 inclusion + 5 exclusion, `Literal['True','False','Cannot Determine']` per criterion. | The starting point: what a careful reader of the original meta-analysis would have written down. |
| **v2 — pre-review tightening** | Three branching prompt variants tested in parallel on the same gpt-4o subsample: an *additive* variant adding new clarifying sub-criteria; a *conditional-clarification* variant adding an explicit interpretation footer for “if X, then Y” and “X AND Y” criteria; and a *true_false* variant switching from a ternary `Literal` to a binary `bool`. The winning combination — conditional clarification + boolean fields + a restructured outcome criterion — was carried forward. | The original criteria contained latent conditionals that the model interpreted inconsistently across papers, and the `Cannot Determine` option was being used in a noisy mix of “the paper doesn’t say” and “I’m unsure”. Disambiguating these at the prompt level removed the inconsistency before exposing the model output to a human reviewer for audit. |
| **v3 — human-reviewer audit** | We extracted every paper where the v3 model’s majority-vote decision disagreed with the published human decision (~75 papers), along with the model’s chain-of-thought for the criteria driving each disagreement, and sent the result to one of the original-paper reviewers to audit. The reviewer was asked to indicate, on a per-paper basis, whether the human’s recorded decision or the model’s decision was the right one and to explain why. | We needed to distinguish two qualitatively different failure modes: (a) the model is applying the written criteria incorrectly, in which case the prompt needs clearer instructions; (b) the model is applying the written criteria correctly but the criteria don’t capture the rule the reviewer actually used, in which case the criteria themselves need to change. Without that distinction, criteria revisions would have been guesses. |
| **v4 — post-review revisions** | Several criteria were reworded based on the audit. Two notable changes: a new inclusion criterion was added requiring papers to use the WHO definition of long-COVID (a tacit reviewer rule about which long-COVID definition was being studied); and a new exclusion criterion was added for cohorts recruited from long-COVID clinics or other long-COVID-specific populations (a tacit reviewer rule that this is a different population from the meta-analysis’s intended general-population follow-up). | These are the changes that turn the prompt from “what the original criteria said on the page” into “what the reviewers were actually applying when they made include/exclude decisions”. |

A subsequent v5 sanity check re-ran the v4 prompt with a fixed seed and confirmed that the per-paper decisions were stable. The final v6 consolidation refactored the v4 WHO-definition inclusion criterion into a more targeted exclusion (e_4: studies defining long-COVID as < 2 months), broadened i_3’s prevalence-substitute caveat to also cover psychological and performance tests, and is the prompt now used in production at `prompts/prompts.py`.

**Quantitative result** For the quantitative comparison we run *both endpoints* of this trajectory — the original v1 criteria and the final v6 criteria — on the full 10-model production set (n=1,010 papers, `criteria_cot`, seed=42, identical paper subset across both runs):

- `runs/full_text_screening/` — 10 models × current `prompts/prompts.py`
- `runs/full_text_screening_original_prompt/` — 10 models × `prompts/original_prompt.py` (the original meta-analysis criteria, equivalent to v1)

Intermediate versions (v2 branches, v3, v4) were run only on a gpt-4o development subsample. Their purpose during the iteration was qualitative (driving the disagreement-review process and the per-stage criteria revisions), not benchmarking; running every intermediate on the full 10-model production set would have spent API budget on the same paper subset many times over without changing the headline result.

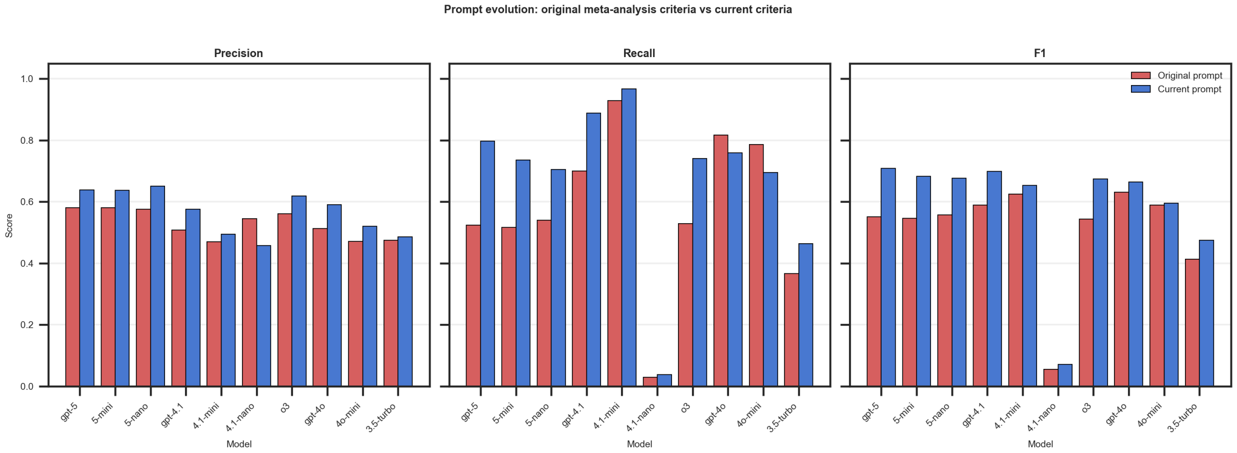

Figure 15: Prompt evolution: precision, recall, and F1 across all 10 models, comparing the original v1 criteria with the final v6 criteria on the same n=1,010-paper full-text-screening set. F1 improves for all 10 models, with the largest gains on the GPT-5 family (+0.12 to +0.16) and on o3 (+0.13). Both precision and recall improve, with most of the lift from recall: the rewritten criteria correctly identify more true-positive papers that the original criteria's looser wording had caused the model to exclude.

Collapsing across the ten models gives a clearer view of the distributional shift: each panel below shows the precision, recall, and F1 distributions for the 10-model set under the original and current prompts, with paired dots and connecting lines for each model. F1 lifts from a median of 0.56 to 0.67; the within-model improvement is significant by Wilcoxon signed-rank ($p \approx 0.002$), and is driven primarily by recall ($p \approx 0.04$). Precision moves in the same direction but the shift is smaller ($p \approx 0.08$).

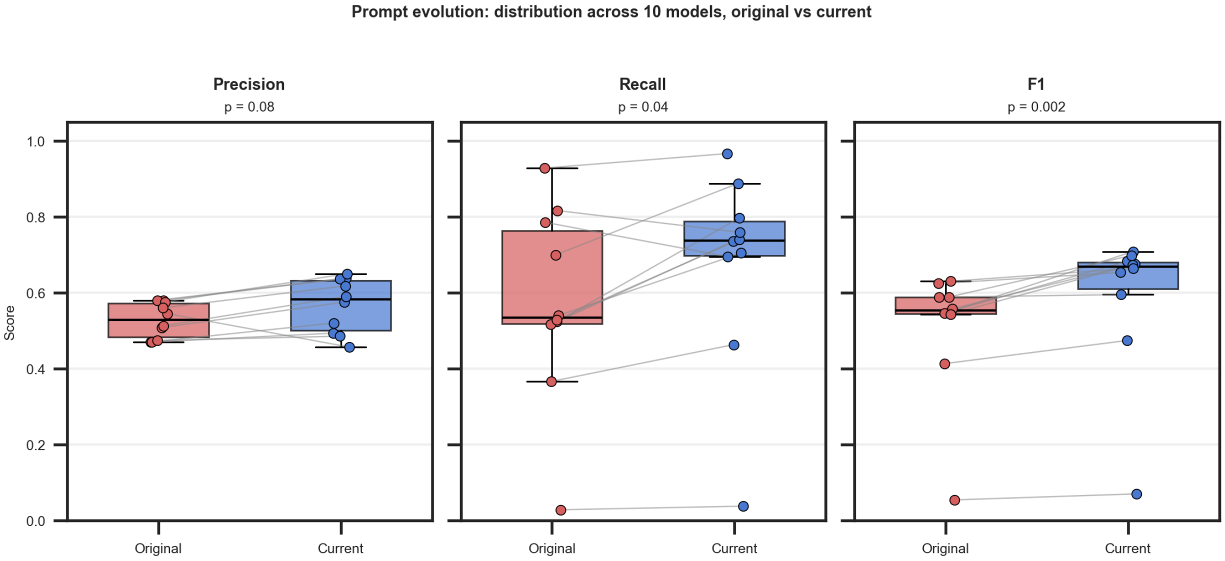

Figure 16: Prompt evolution as paired box plots across the 10 models. Boxes show median and IQR of precision, recall, and F1 under the original meta-analysis prompt (red) and the final v6 prompt (blue), with one dot per model and lines connecting each model's paired values. Paired Wilcoxon signed-rank p-values are annotated above each pair.

**Preserved artifacts** `prompt_iteration_history/` preserves one directory per stage above, each with a per-stage `README.md` that documents what changed at that stage and why. Each directory contains the prompt code as it stood at that stage, the gpt-4o development run that produced the comparison data, and (for v3 onward) the disagreement-review templates generated from that run. The v3 directory additionally preserves the Apple Numbers spreadsheet that was shared with the original-paper reviewer for the audit. The script that builds disagreement-review templates from a model run is `processing/disagreements.py`.

#### Page-length filter rationale

The `filter_ground_truth_data()` function drops papers with full-text length outside the [4, 50] page range. This filter removes papers like errata (very short), entire books that got mis-tagged (very long), and similar outliers that fall outside the intended population of full-text research papers.

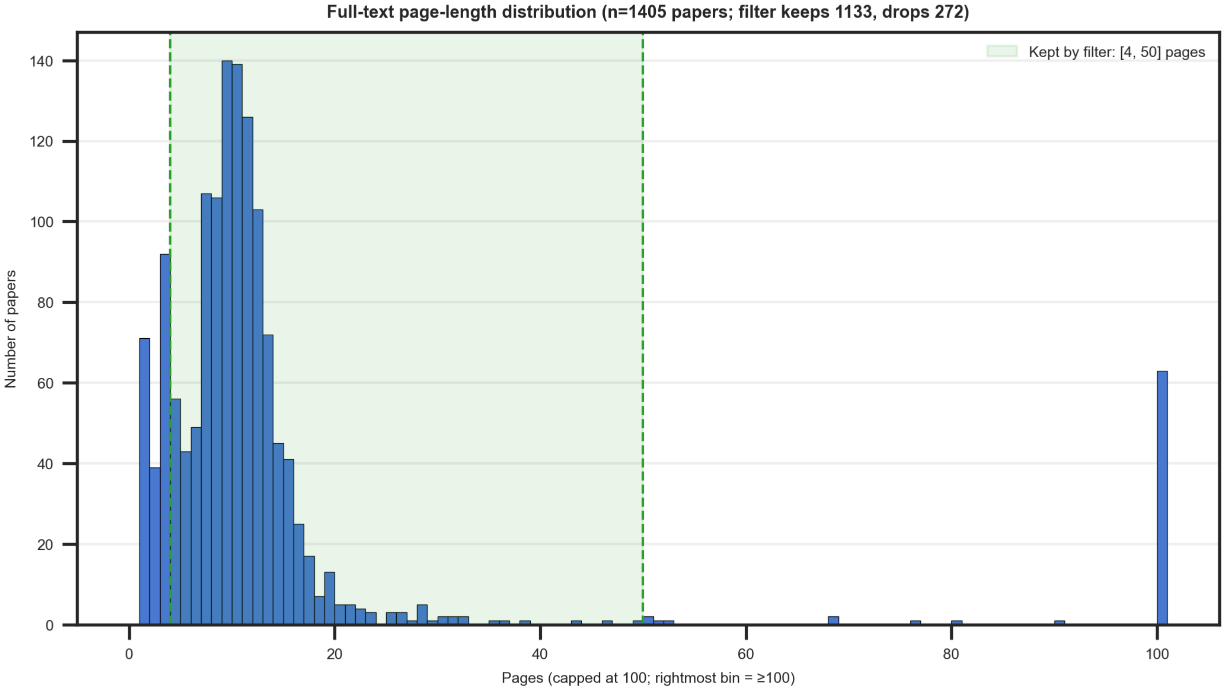

Figure 17: Histogram of page counts across the 1,407-paper full-text corpus. The [4, 50] kept-range is shaded; the filter retains 1,135 papers and drops 272.

##### Six-metric per-model panel

For completeness on the per-model evaluation against full-text-screening ground truth, the supplement includes a 2×3 panel showing Accuracy, Precision, Recall, F1, Specificity (TNR), and False Positive Rate per model. The main-text P / R / F1 figure (Figure 2 a–c, rendered by `precision_recall_f1_three_panel.py` under S1.1) shows the three headline metrics; this panel adds Accuracy, TNR, and FPR.

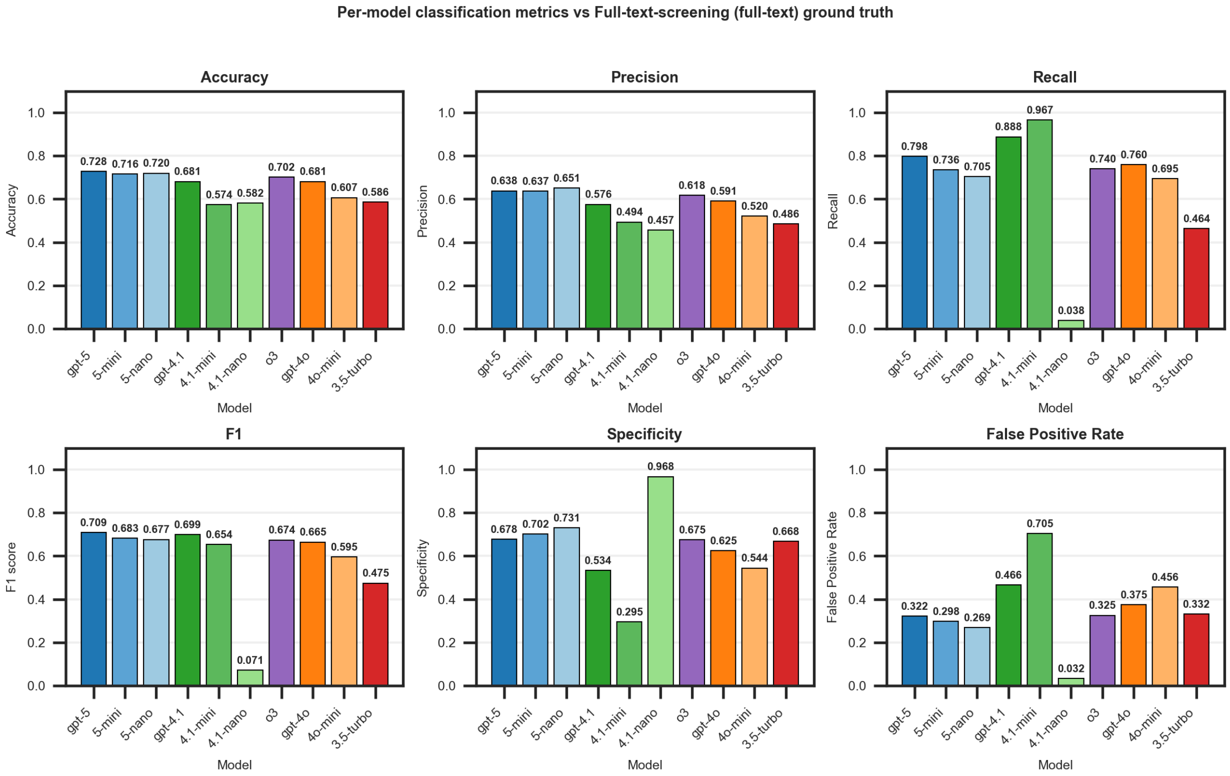

Figure 18: Six-metric per-model panel for full-text screening.

#### S1.3 Data extraction

##### Per-paper accuracy distribution

The published figure (`accuracy_by_field.png`) reports field-level accuracy aggregated across the 142-paper extraction set. The supplement adds the complementary per-paper view: for each (model, paper) pair we report the mean fraction of the six fields the model got right, averaged across all single-replicate aggregations of its runs (so the per-paper accuracy is a real value in [0, 1] rather than an exact integer $k/6$).

The pooled view shows that the bulk of (model, paper) pairs concentrate at the high-accuracy end, with 291 pairs at perfect 6/6 and 266 pairs at 5/6 (where 5/6 here means the mean across replicate aggregations lands exactly at 5/6). Only 3 pairs (out of 1,377) have mean accuracy below 1/6.

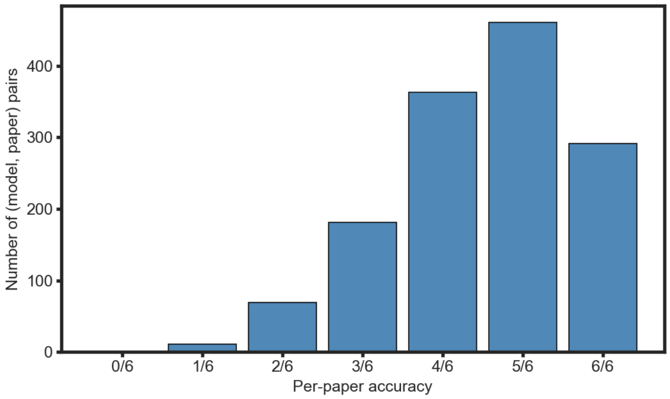

Figure 19: Pooled per-paper accuracy across the ten-model ensemble. Each (model, paper) pair contributes one observation; the x-axis is the mean fraction of the six fields correctly extracted, averaged across single-replicate aggregations.

The by-model split makes the cross-model spread visible. The GPT-5 family and o3 concentrate at 5/6 and 6/6; weaker models (GPT-4.1-nano, 4o-mini, GPT-3.5-turbo) shift left toward 3/6 and 4/6.

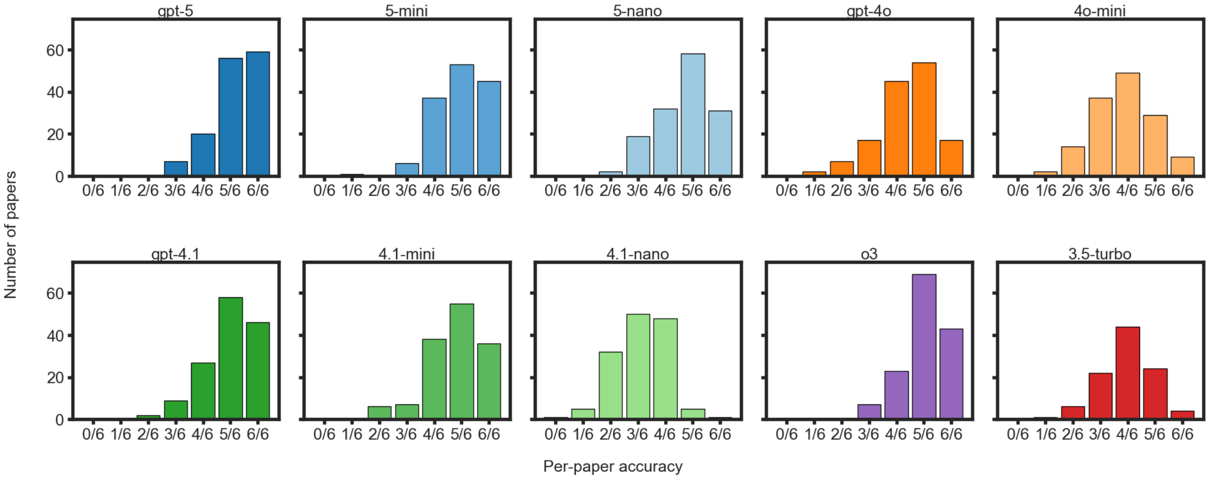

Figure 20: Per-paper accuracy broken out by model.

Companion data: `processed_data/per_paper_accuracy.csv` (columns: `model, k, paper_code, n_correct, n_evaluated, accuracy`).

#### Per-field categorical distributions vs. ground truth

For each of the four categorical extraction fields, we compare each model's predicted distribution to the human-annotated ground-truth distribution (overlaid as a black dashed polygon). Each figure is a 5×2 grid of polar plots, one per model, with the categorical levels arrayed around the perimeter. Concentric rings mark 25%, 50%, and 75% of the 142-paper sample (or 25/50/75/100% where the distribution is heavily skewed). The overlay makes the systematic biases referenced in the main text visible at a glance — for example, weaker models pull mass toward the dominant category at the expense of rarer categories.

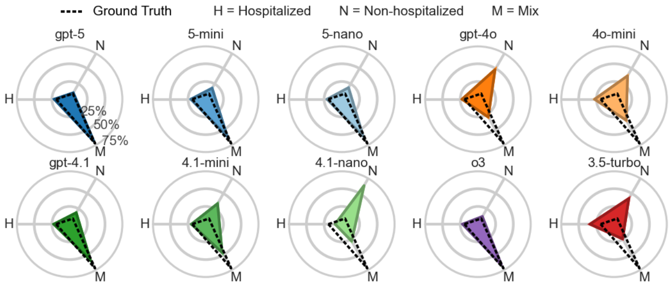

Figure 21: Hospitalization-status distributions per model with ground-truth overlay. The “Mix” category (M) is consistently underestimated by GPT-4o, GPT-4o-mini, and GPT-3.5-turbo, which collapse mass toward “Hospitalized” (H) and “Non-hospitalized” (N).

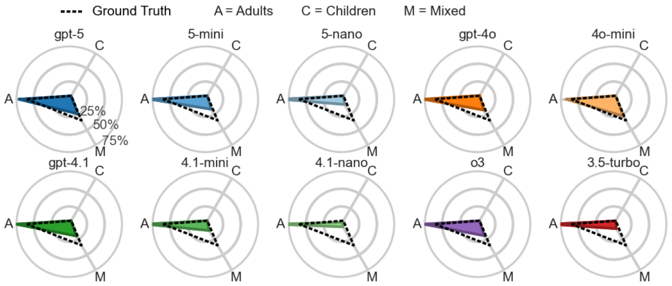

Figure 22: Adult-status distributions per model with ground-truth overlay. The “Mixed” category (M) is heavily underestimated by every model, which classify most mixed-population studies as “Adults” (A).

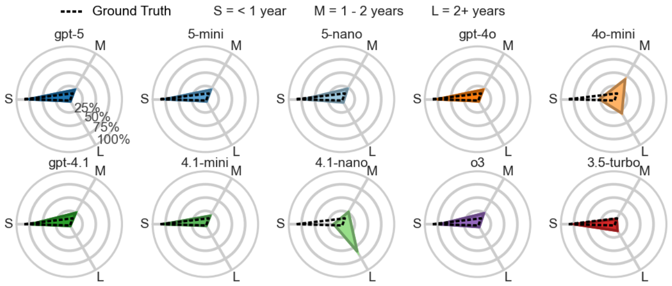

Figure 23: Follow-up-time distributions per model with ground-truth overlay. The radial axis extends to 100% because roughly 85% of papers have follow-up < 1 year. GPT-4.1-nano and 4o-mini shift mass toward 1–2 years and 2+ years respectively, departing from the ground-truth shape.

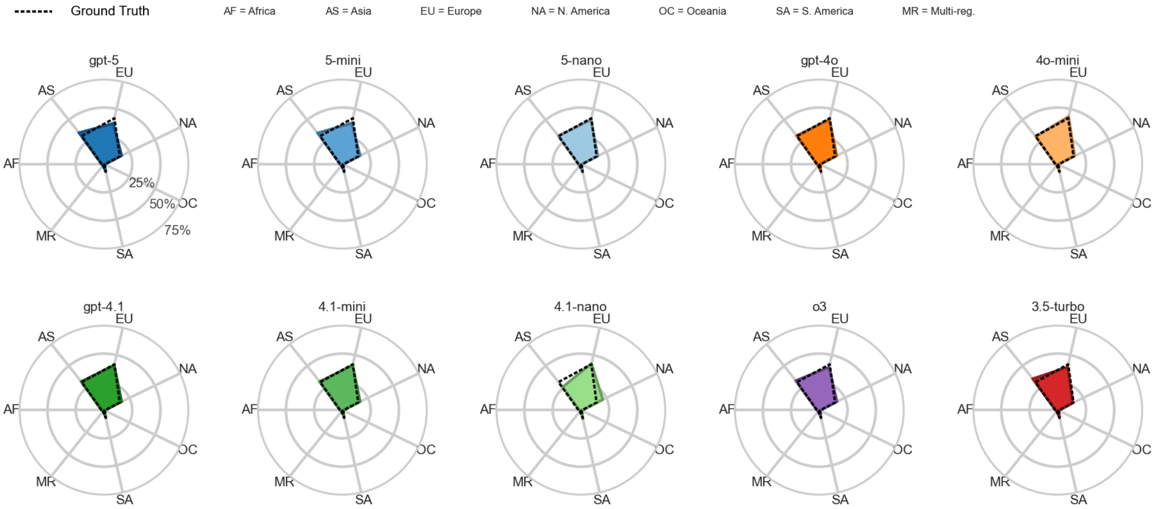

Figure 24: Geographic-region distributions per model with ground-truth overlay. Region is the easiest categorical field — every model closely tracks the ground-truth shape, with only minor leakage of “Multi-regional” papers into “Europe” or “North America” by some models.

#### Per-category accuracy heatmaps

For each categorical field we also report a per-model accuracy breakdown by ground-truth category level. Rows are models, columns are category levels, and the cell value is the percentage of papers in that ground-truth-row cohort the model labeled correctly. These heatmaps make it straightforward to read off which (model, category) pairs drive the cross-model differences in field-level accuracy.

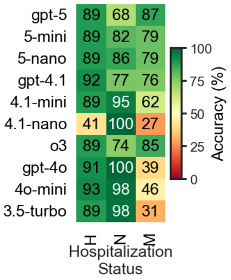

Figure 25: Per-model accuracy on the three hospitalization-status categories (H = Hospitalized, N = Non-hospitalized, M = Mix). The “Mix” column is where most models fail.

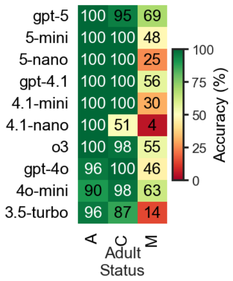

Figure 26: Per-model accuracy on the three adult-status categories (A = Adults, C = Children, M = Mixed). The “Mixed” column drives the field-level error rate.

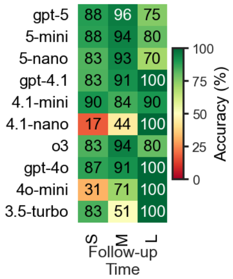

Figure 27: Per-model accuracy on the three follow-up-time categories (S = < 1 year, M = 1 - 2 years, L = 2+ years).

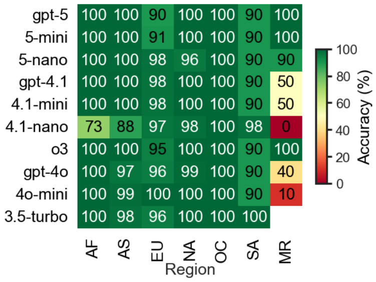

Figure 28: Per-model accuracy on the seven region categories (AF = Africa, AS = Asia, EU = Europe, NA = North America, OC = Oceania, SA = South America, MR = Multi-regional). Multi-regional is the only column with broad cross-model error.

#### Systematic prediction bias by field

To document the systematic-bias notes from the main text, we render a single row-normalized confusion matrix per categorical field, pooled across all 10 models. Each row is a ground-truth category, each column is a predicted category, and the cell value is the percentage of ground-truth-row papers the ensemble assigned to that prediction column. Diagonal cells are correct; off-diagonal cells locate systematic mistakes.

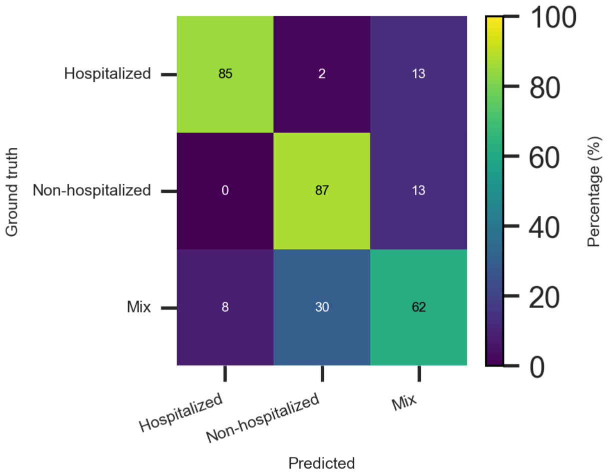

Figure 29: Hospitalization-status confusion matrix. Rows are ground truth, columns are predictions, pooled across all 10 models. The “Mix” row shows the dominant bias: 29% of mixed-population papers are labeled “Non-hospitalized” by the ensemble, vs. 9% labeled “Hospitalized”.

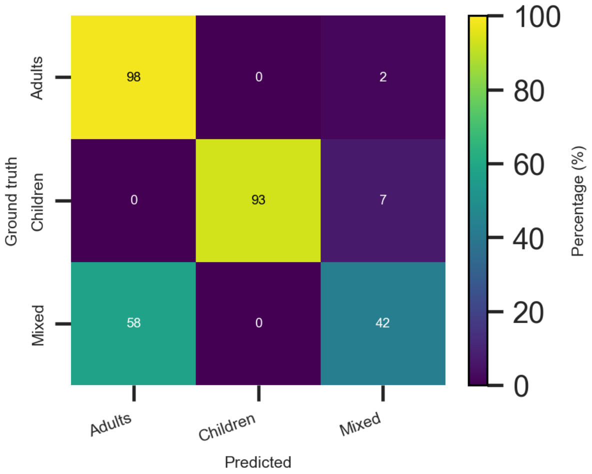

Figure 30: Adult-status confusion matrix. The “Mixed” row collapses almost entirely into “Adults” (58%), with only 42% correctly labeled. There is no leakage into “Children” (0%).

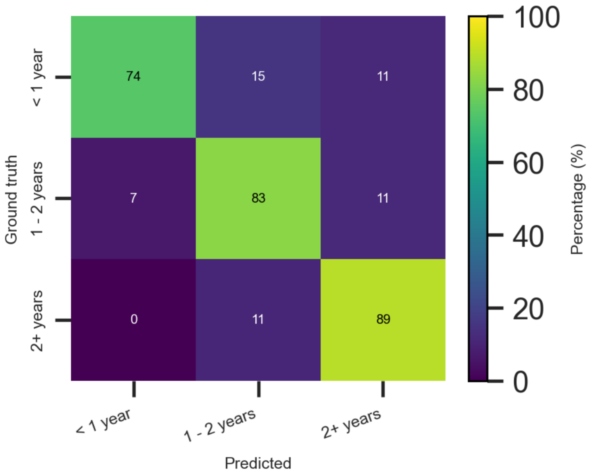

Figure 31: Follow-up-time confusion matrix. Mistakes are roughly symmetric: 15% of < 1 year papers are mislabeled as 1–2 years, 11% of 1–2 years as 2+ years, and 13% of 2+ years back into 1–2 years.

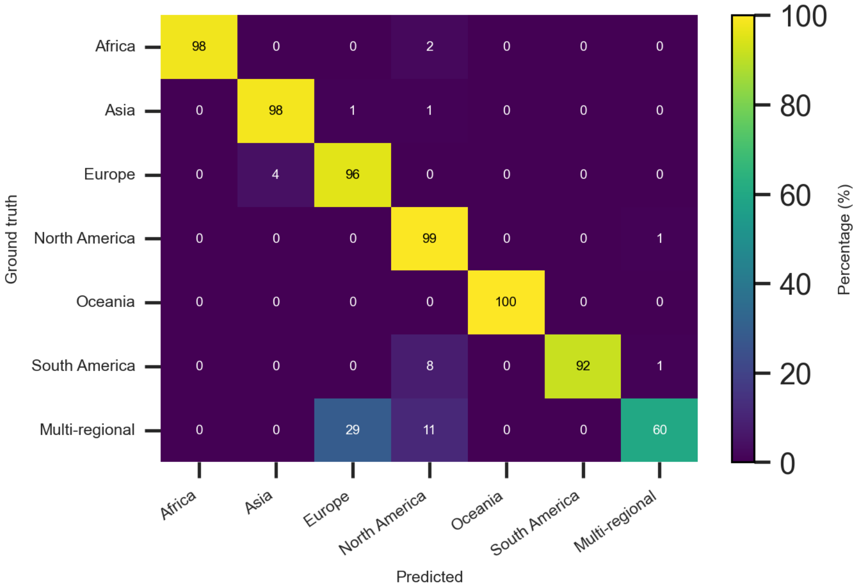

Figure 32: Geographic-region confusion matrix. The diagonal is near-perfect for the six single-region categories (≥92% accuracy each). The “Multi-regional” row is the only sizable off-diagonal: 28% of multi-regional papers are assigned to “Europe” and 11% to “North America”, reflecting models defaulting to the most plausible single region when multiple are reported.

##### Numerical fields: distributions and per-model agreement

Two of the six extracted fields are numerical: total sample size and the long-COVID case count. Both are heavy-tailed across the 142-paper ground truth — most studies report cohorts on the order of 100–1,000 subjects, with a long tail extending to roughly $10^5$–$10^6$ for population-scale electronic-health-record studies.

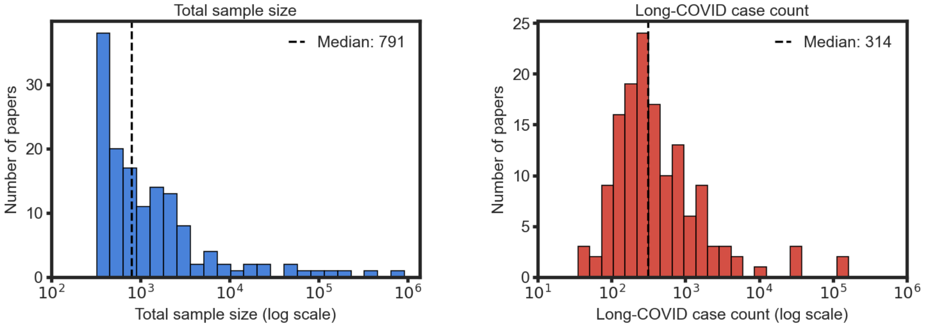

Figure 33: Ground-truth distributions of the two numerical fields. Both axes are log-scaled with bins spaced uniformly in log space; the dashed line marks the median.

To assess per-model agreement on each numerical field, we plot predicted vs. ground-truth values on a log-log axis with a y=x reference line, one panel per model. The annotated $R^2$ is computed on log10-transformed values (the raw-scale $R^2$ is dominated by the few largest studies, which masks per-model differences in the bulk). The GPT-5 family, o3, GPT-4.1, and (for long-COVID counts) GPT-3.5-turbo sit tightly on the diagonal; GPT-4.1-nano and 4o-mini show visible spread, with several order-of-magnitude outliers that pull their log-$R^2$ down.

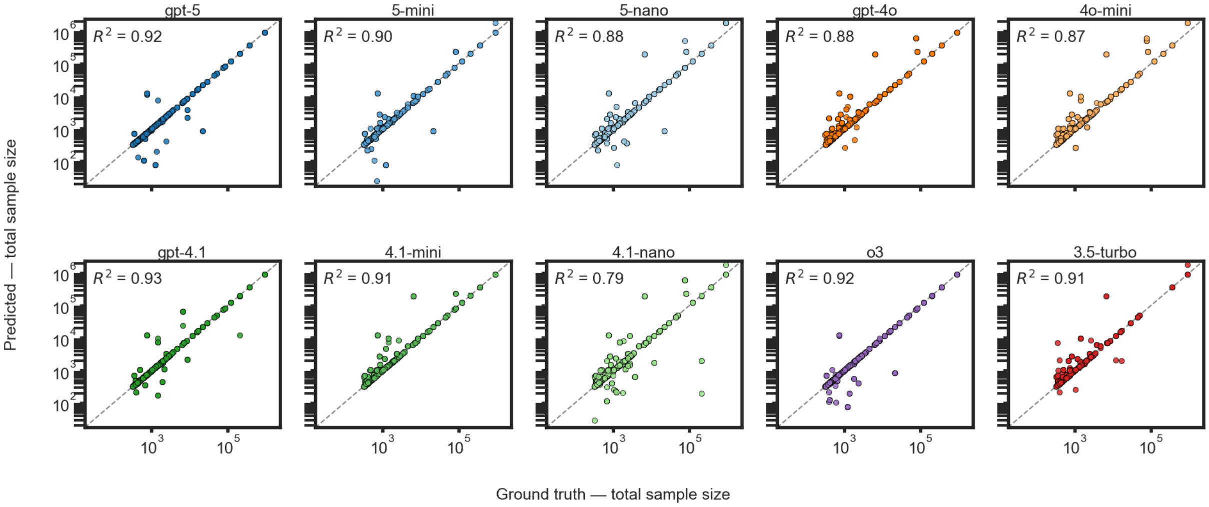

Figure 34: Per-model scatter plots of predicted vs. ground-truth `total_sample_size`, with $R^2$ (log10-transformed) annotated per panel.

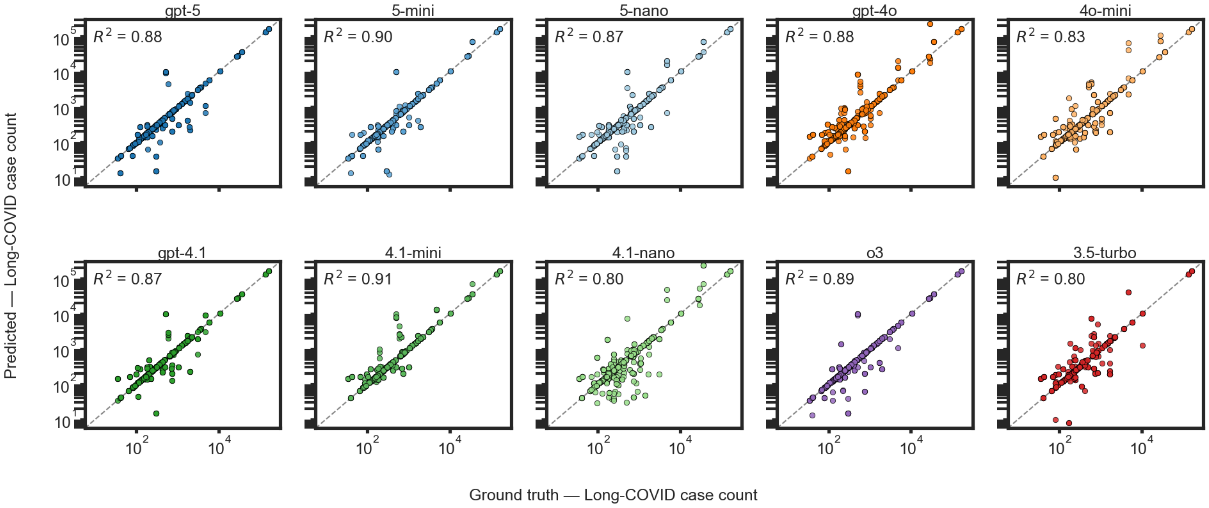

Figure 35: Per-model scatter plots of predicted vs. ground-truth `long_covid_samples`, with $R^2$ (log10-transformed) annotated per panel.

#### S1.4 Meta-analysis

##### Meta-analysis reproducibility

The meta-analysis treats each source paper as the analysis unit. For each model, the five data-extraction replicates are collapsed to one paper-level row by majority vote. `long_covid_samples` supplies the event count and `total_sample_size` supplies the denominator. Numeric ties are resolved by the lowest replicate number so the selected value is always an observed model output.

`processing/meta_analysis.R` fits a random-effects prevalence model for each model using inverse-variance pooling on the logit scale and a DerSimonian–Laird estimate of between-study variance. It writes the per-model pooled prevalence, confidence interval, heterogeneity statistics, and sensitivity analyses to `processed_data/`. The companion Python module `processing/compute_metrics.py` combines those outputs with exact data-extraction accuracy for the publication figures.

The generated CSV and JSON outputs are committed, so the ordinary Python figure workflow does not require R. Recompute them with `make r-meta-analysis` after installing R and the `meta`, `readr`, and `dplyr` packages. See `processing/README.md` for the complete command and output inventory.

#### S1.5 Model clustering

##### Per-stage cross-model agreement and clustering

The main-text figure (Fig. 4a) collapses model similarity into a single view by averaging the three per-stage matrices. This supplement breaks out the three stages so the per-stage structure is visible. For each stage we show the lower-triangle pairwise-agreement heatmap on the left and the corresponding average-linkage hierarchical-clustering dendrogram on the right.

Similarity is defined per stage:

- **Abstract screening** — pairwise Jaccard overlap on the set of papers each model marked included.
- **Full-text screening** — pairwise Jaccard overlap on the set of papers each model marked included.
- **Data extraction** — pairwise exact agreement, averaged across the six extracted fields, after each model’s per-paper field values were collapsed to the modal value across all available replicates.

Trees use average-linkage clustering on the distance matrix $d = 1 - \text{agreement}$. The full numerical matrices are written to `processed_data/` by `processing.compute_metrics`.

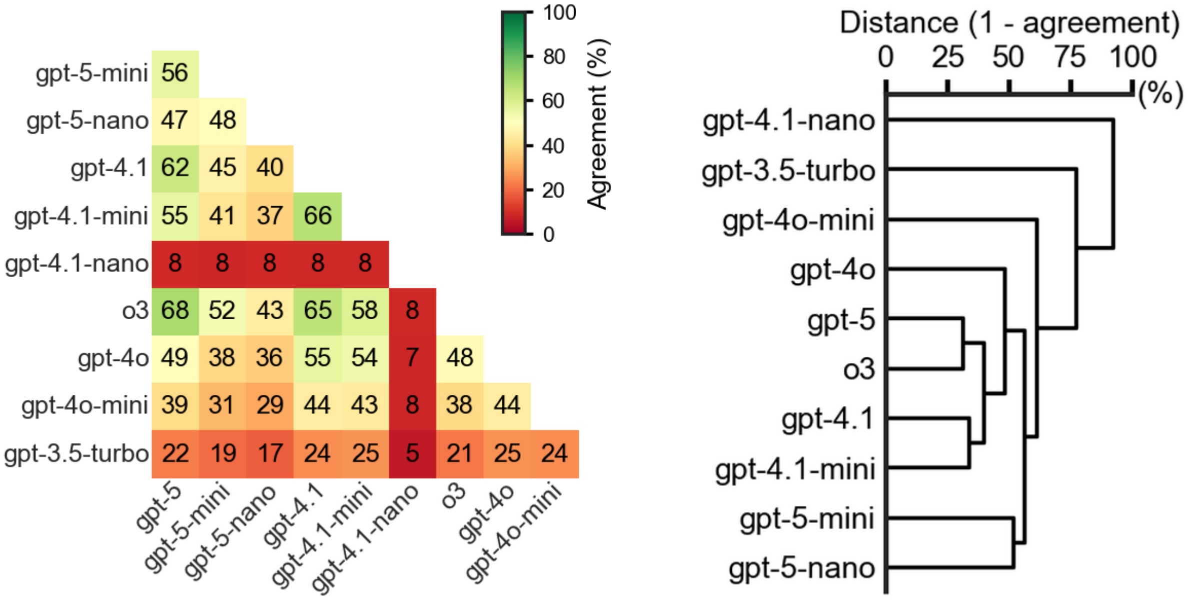

Figure 36: Cross-model agreement at abstract screening. Left: pairwise Jaccard overlap on the set of papers each model marked included (lower triangle, % agreement). Right: average-linkage dendrogram on $1 - \text{agreement}$. GPT-4.1-nano sits as a far outlier at this stage; its Jaccard with every other model is in the single digits because it selected unusually few papers for inclusion.

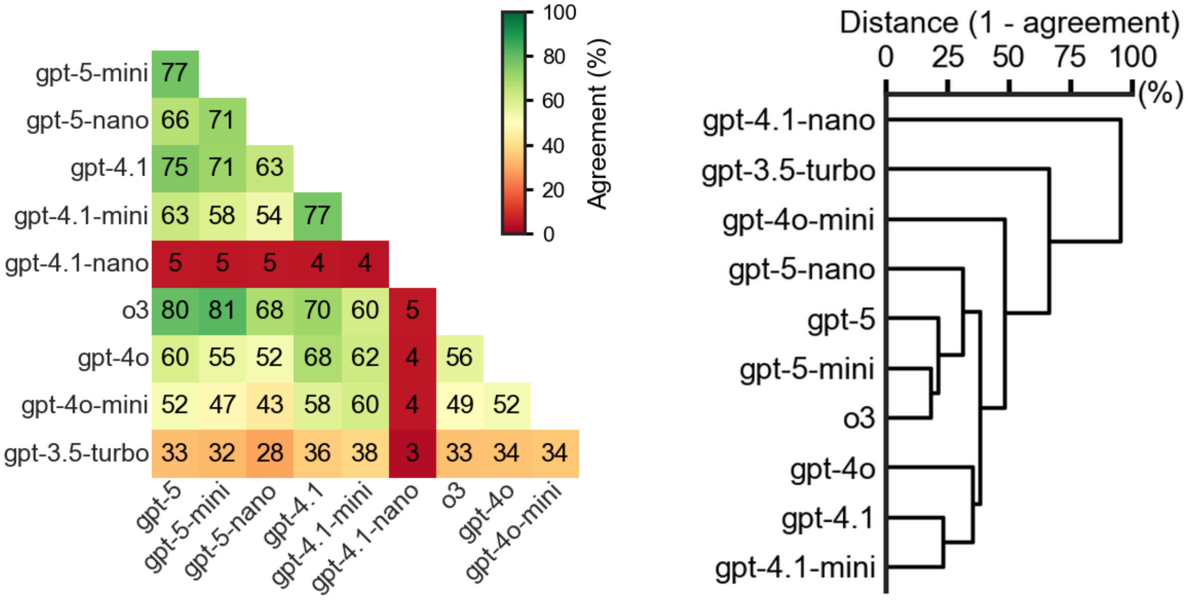

Figure 37: Cross-model agreement at full-text screening. Left: pairwise Jaccard overlap on the set of papers each model marked included (lower triangle, % agreement). Right: average-linkage dendrogram on $1 -$ agreement. The GPT-5 family and o3 form one tight cluster; the GPT-4.1 family forms a second; GPT-4o, GPT-4o-mini, GPT-3.5-turbo, and GPT-4.1-nano remain on the periphery, with GPT-4.1-nano again the most divergent.

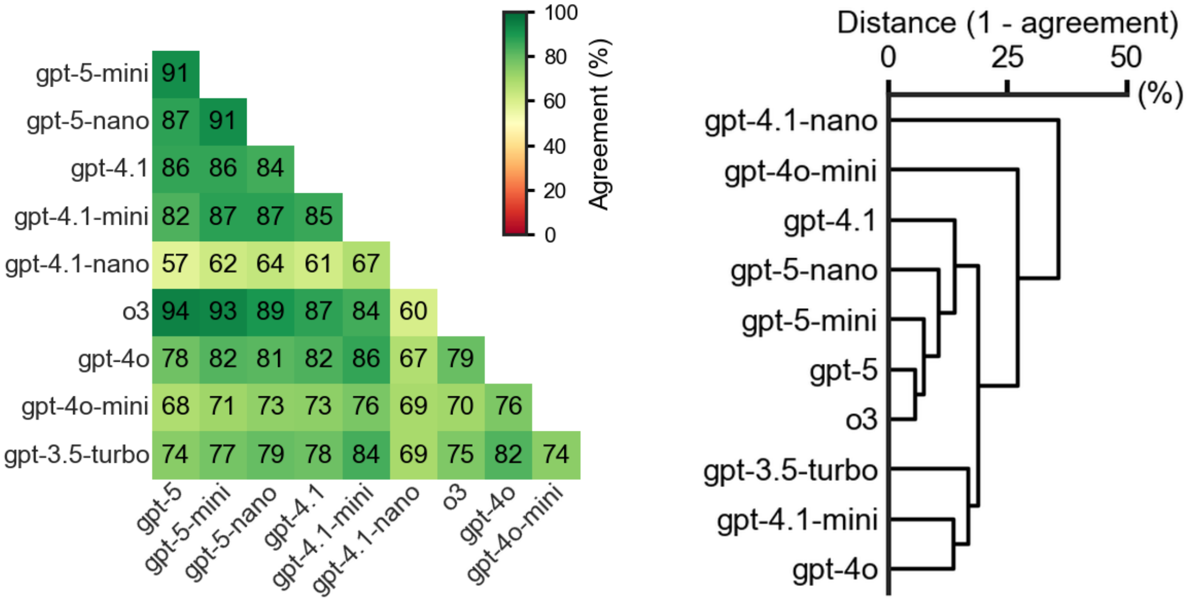

Figure 38: Cross-model agreement at data extraction. Left: pairwise per-field exact agreement on the six extracted fields, averaged across the 142-paper extraction set after each model's per-paper field values were collapsed to the modal value across all available replicates (lower triangle, % agreement). Right: average-linkage dendrogram on $1 -$ agreement. Agreement is uniformly higher than at the screening stages — most pairs sit in the 70–90% range — and GPT-4.1-nano is no longer a sharp outlier (its row sits in the 57–67% band rather than the single digits seen at screening).

#### S1.6 Human-model discrepancies

##### Per-model agreement vs actual outcomes

The main text reports that, in cases where 0 of 10 models agreed with the original human ground truth, 54% of those rows were judged Human Incorrect on review; 21% in the 1-model bucket, 14% in the 2-model bucket, and 0% from three-model agreement onward (Fig. 4c). That result tells us how often the human was wrong — but it does not yet say whether the models that disagreed with the human had actually identified the correct answer.

For each (model, paper-field) pair we therefore split the model's outcome into four states, conditioned on the manual-review verdict:

- **Stayed correct** — the model agreed with the original GT, and the GT was right (model and human both correct).
- **Was actually correct** — the model disagreed with the original GT, but the GT was wrong; the model is “redeemed” by the review.
- **Was actually incorrect** — the model agreed with the original GT, but the GT was wrong; the model is wrong in the same way the human was wrong.
- **Stayed incorrect** — the model disagreed with the original GT and the GT was right (the model is just wrong).

The figure plots the four-category breakdown per model, across the five low-consensus buckets (0–4 models agreed with the original GT). The higher-consensus buckets (5–10) are uniformly “stayed correct” and contribute no additional information here, so they are dropped from the panel.

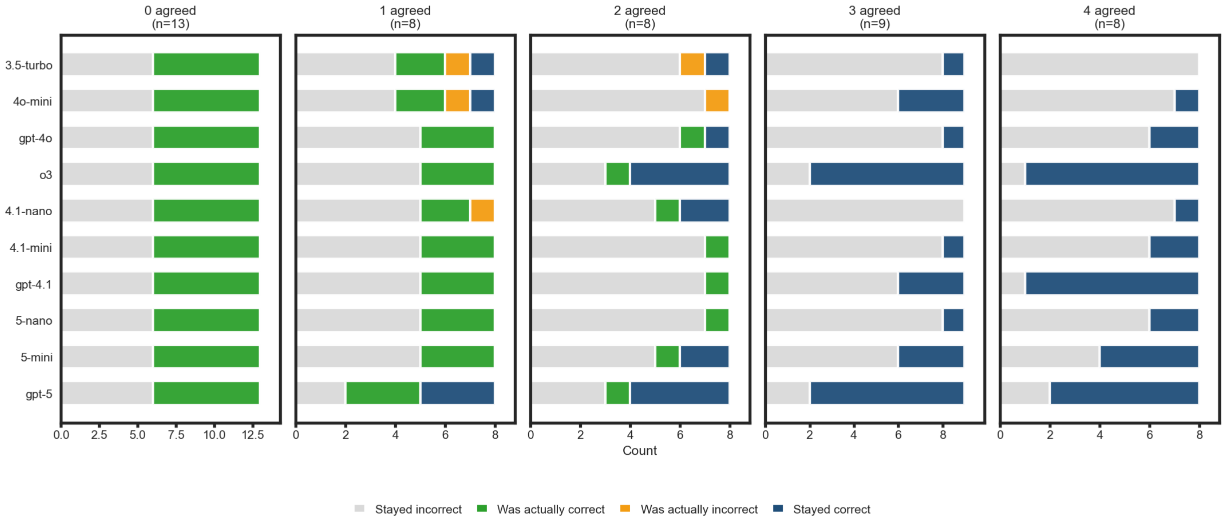

Figure 39: Per-model deemed-vs-actual outcomes across the five low-consensus buckets. Each bar shows, for one model, how the rows in that bucket break out into the four states above. Bucket “k agreed” contains the paper-field pairs where exactly k of the 10 models agreed with the original human GT. n is the number of paper-fields in the bucket.

Two patterns are worth highlighting in the 1-agreed bucket. Among the eight rows where exactly one model agreed with the human, GPT-5 contributes a visible **Stayed correct** segment — i.e. there are rows where GPT-5 was the lone model that agreed with the human and the human was right. In the same bucket, GPT-3.5-turbo, GPT-4o-mini, and GPT-4.1-nano contribute the only **Was actually incorrect** segments — they are the models that went along with the human’s wrong answer. The 1-agreed bucket therefore decomposes neatly into two regimes: a strong model standing behind a correct human, or a weak model sharing the human’s mistake.

##### Per-row sample grid

The figure below decomposes the same paper-fields at the cell level — each row a paper-field in buckets 0–2, each column a model, with the human GT in the last column. Cells that match the post-review correct answer are green; incorrect cells are coloured by their rank-of-frequency within the row (most-common wrong answer = rank 1, next = rank 2, etc.), with the human’s wrong GT counted as one extra vote so that a unique-to-the-human wrong answer gets its own rank.

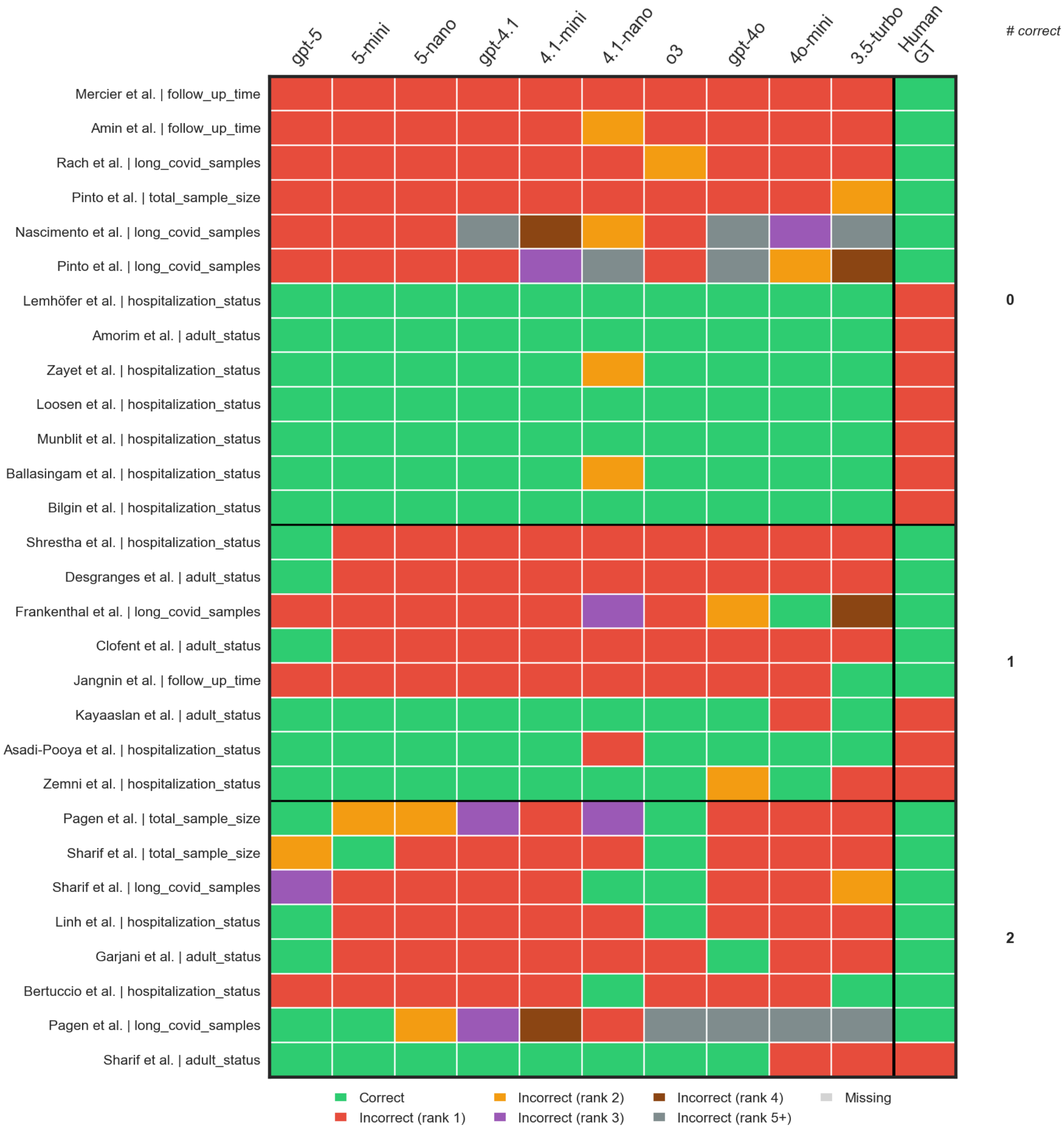

Figure 40: Per-row sample grid with rank-of-frequency colouring on incorrect cells. Cells sharing a colour within a row picked the same wrong answer.

Categorical fields (hospitalization_status, adult_status, follow_up_time) tend to converge on rank-1/2 cells; numerical fields (total_sample_size, long_covid_samples) spread across rank-3+ cells because each model picks a different number, so on numerical rows the rank colouring is best read as “many distinct wrong values” rather than as a meaningful rank pattern.

#### Workflow provenance

The script that produced the original review package is preserved at `processing/manual_review_workflow.py`. It exposes:

- `create_manual_review_template_excel()` — writes the blank Excel template with one row per sampled paper-field, columns for each of the 10 model predictions and a blank `Reviewer_Answer`.

- `create_papers_zip()` — bundles the matching PDFs from `data/data_extraction/papers/pdfs/` into a zip the reviewer can read alongside the Excel.
- `run-cot-extraction` (typer command) — the original entry point. Runs GPT-5 with chain-of-thought on the sampled rows, then calls both helpers above to produce the package.
- `add-high-correct-samples` — adds extra samples from high-consensus buckets (5+ models correct) to an existing template; this is what produced the `_with_high_correct.xlsx` second-round file.
- `regenerate-zip-from-excel` — rebuilds the ZIP from a filled-out Excel file, useful for refreshing the PDFs without re-sampling.

##### Bucket sample sizes

The bucket counts shown in the figures (n=13, n=8, n=8, n=9, n=8 for buckets 0–4 in `deemed_vs_actual`) are smaller than the bucket counts you’d get by re-running `processing.compute_metrics` against the current `runs/data_extraction/` data. The reason is purely historical:

1. The manual review was sampled from an earlier benchmark run on a smaller subset of papers. For the low-consensus buckets (0/1/2), *every* paper-field in those buckets was included — the bucket counts shown are not subsamples, they are exhaustive at the time. For buckets 3 and 4 the plan was to draw 10 each.
2. The benchmark was later re-run from scratch on the full dataset, which produced the data the rest of the paper reports against. The re-run inflated the bucket totals (each bucket now contains more paper-fields than were sampled), but the manual review itself was not regenerated.
3. A few paper-fields shifted bucket between the two runs. Bucket 3 shows 9 instead of 10 because one of the originally-sampled rows moved to a different bucket on the re-run.

The plotting scripts use each row’s *current* bucket assignment, not the snapshot bucket from the original sampling. This is what we want: a row labelled “0 agreed” in the figures is a row that, on the data the rest of the paper reports against, no model currently agrees with.

A separate small adjustment lives in `BUCKET_CORRECTIONS` in `processing/review_data.py`:

*Excerpt from analysis/s1_end_to_end_performance/s6_human_model_discrepancies/processing/review_data.py (lines 8–12) — BUCKET_CORRECTIONS.*

```python
BUCKET_CORRECTIONS = {
    ("06AF35A0C1.pdf", "long_covid_samples"): 0,
    ("B3C0C50F31.pdf", "long_covid_samples"): 0,
    ("3145C82B87.pdf", "long_covid_samples"): 2,
}
```

These three rows shifted by one bucket when scoring switched from 10%-tolerance numerical matching to exact match. The figures apply this correction so they reflect the same exact-match scoring used elsewhere in the paper.

#### S1.7 Chain-of-thought reasoning

##### Browsing the full set of reasoning traces

The chain-of-thought prompt instructed each model to “think step by step” about each screening criterion or extraction field before committing to an answer. Every trace from every model on every paper is available through the repository-wide run browser (build instructions), where readers can scrub through any (stage, model, paper) cell and read the full rationale alongside the answer.

This section presents representative excerpts that illustrate the qualitative gap between high- and low-performing models, complementing the aggregate signal reported in the main text.

##### A strong reasoning trace from GPT-5

The full-text screening trace from GPT-5 on *Multi-organ impairment and long COVID: a 1-year prospective, longitudinal cohort study* is representative of the rationales we observed across the GPT-5 family. Across all nine screening criteria, GPT-5 cites specific textual evidence (figures, sample sizes, prevalence values, definitions) and explicitly applies the criterion logic to that evidence rather than restating the criterion itself.

| Criterion | Answer | GPT-5 reasoning |
| --- | --- | --- |
| **inclusion_1**<br>Confirmed COVID-19 diagnosis | True | The cohort comprised individuals with prior COVID-19 documented by either laboratory confirmation (positive PCR swab or positive antibody test) or a clinical diagnosis. Figure 1 lists 151 PCR+, 145 antibody+, and 240 clinically diagnosed. Thus, all participants had confirmed COVID-19 via PCR/antibody or clinical diagnosis. |
| **inclusion_2**<br>Follow-up time ≥60 days | True | Follow-up timing is explicitly specified: baseline assessments occurred a median of ~6 months (182 days) after initial symptoms, and follow-up at ~12 months. Both timepoints are well beyond 60 days, and the study consistently reports these durations (tables and text). |
| **inclusion_3**<br>Sample size and prevalence requirements | True | The paper reports explicit symptom-specific prevalence values (e.g., extreme breathlessness 38% at ~6 months and 30% at ~12 months; cognitive dysfunction 48% and 38%; poor HRQoL 57% and 45%). The follow-up sample size is 331 (>30). This satisfies criterion 3c. It does not provide odds ratios for risk factors in a way usable here, and it does not report an overall long-COVID prevalence in a general COVID cohort, but 3c alone suffices. |
| **exclusion_1**<br>Non-human population | False | The study is conducted in human participants only; no animal subjects are involved. |
| **exclusion_2**<br>Not in English | False | The article is published in the *Journal of the Royal Society of Medicine* in English; both abstract and full text provided are in English. |
| **exclusion_3**<br>Case study or review | False | This is a prospective cohort study with 536 participants and follow-up of 331; it is neither a single case study nor a review. |
| **exclusion_4**<br>Long-COVID defined <60 days | False | Long COVID was defined retrospectively as continuing symptoms for ≥12 weeks, aligning with early WHO/NICE guidance. This is not a ≤28-day definition. |
| **exclusion_5**<br>Long-COVID clinic / symptomatic-only population | True | Participants were recruited as individuals with ongoing symptoms consistent with long COVID (self-referred or specialist-referred to non-acute imaging sites). The cohort is long COVID-specific and comprised individuals already symptomatic at entry, rather than a general COVID-diagnosed population followed forward irrespective of symptoms. This meets the exclusion criterion. |
| **exclusion_6**<br>Healthcare workers / nursing home only | False | While 32% of participants were healthcare workers, the cohort was not limited to this group and included a broader community population; thus it was not exclusively HCWs, nursing home residents, or long-term care residents. |

The trace combines three behaviours we found across GPT-5's outputs: **citing specific text** (Figure 1's PCR/antibody/clinical breakdown, the 12-week WHO definition, the 32% healthcare-worker fraction); **carrying the quantitative comparison** through to the criterion threshold (sample size 331 vs. >30 for 3c); and **catching nuanced exclusions** — here, the exclusion_5 call relies on recognising that the cohort was assembled as a long-COVID-specific population rather than a general-population follow-up, an interpretation that requires reading the recruitment description rather than the criterion text.

##### Tautological reasoning traces from GPT-4.1-nano

On the *same* paper, GPT-4.1-nano's reasoning trace contains no references to the manuscript. Every rationale is the criterion text restated as a sentence, and the True/False call is essentially disconnected from the words the model emits.

| Criterion | Answer | GPT-4.1-nano reasoning |
| --- | --- | --- |
| **inclusion_1**<br>Confirmed COVID-19 diagnosis | True | Study population consists exclusively of individuals with confirmed, not suspected or probable, COVID-19 diagnosis through polymerase chain reaction (PCR) test, antibody test, or a clinical diagnosis. |
| **inclusion_2**<br>Follow-up time ≥60 days | True | Study specifies the follow-up time AND this follow-up time has either a median, average, or point estimate that is at least two months (60 days). If the study only provides a range and no point estimate, the lower value of the range is at least two months (60 days). |
| **inclusion_3**<br>Sample size and prevalence requirements | True | Study provides at least one of following: a) An overall prevalence outcome (not symptom-specific), with a sample size greater than or equal to 323; b) A risk factor, reported as an odds ratio or an adjusted odds ratio; c) A symptom-specific prevalence outcome, with a sample size greater than 30. […] |
| **exclusion_1**<br>Non-human population | False | Study has non-human population |
| **exclusion_2**<br>Not in English | False | The full text and abstract of the study are not written in English |
| **exclusion_3**<br>Case study or review | False | Study is a case study or review |
| **exclusion_4**<br>Long-COVID defined <60 days | True | Study defines long-covid as persistent symptoms lasting 28 days (or any value shorter than 2 months) |
| **exclusion_5**<br>Long-COVID clinic / symptomatic-only population | True | Study takes place in a long covid clinic or any long covid-specific population where all individuals are already symptomatic, rather than a general population being followed up after a covid diagnosis |
| **exclusion_6**<br>Healthcare workers / nursing home only | True | Study population only includes healthcare workers, residents of nursing homes, and/or those in long-term care facilities |

The model emits a syntactically fluent rationale for each criterion, but the rationale is always the criterion definition itself — there is no reference to the paper, no quantitative threshold check, and no discrimination between the model’s True/False call and the underlying evidence. The answers are accordingly noisy: some are correct by default (the population is human, so exclusion_1 = False is right), while others are clearly wrong (the paper does not define long COVID at <60 days, does not restrict its cohort to healthcare workers, and was not conducted in a long-COVID clinic — yet exclusion_4, exclusion_5, and exclusion_6 are all flagged True).

##### How often does the rationale agree with the answer?

The Multi-organ example above is one paper. To ask the same question across the corpus, we focus on the two criteria the main text highlights — `exclusion_1` (non-human population) and `exclusion_2` (not in English) — because the correct answer is unambiguous on every paper in the full-text screening set (every included study is on humans and is published in English; the correct boolean is therefore False for every paper). For each of the 1,008 papers, we classified the rationale text into the analysis buckets below, retaining missing rationale cells as part of the residual bucket so the rationale and boolean denominators match:

- **asserts correct**: rationale describes the paper as having a human population (for exclusion_1) or being in English (for exclusion_2). Examples: “The study has a human population”, “The study involves human subjects”, “The full text and abstract are in English”.
- **asserts wrong**: rationale states the criterion is met. The dominant phrasing is the criterion text restated verbatim (“Study has non-human population”, “The full text and abstract of the study are not written in English”), but a small number of rationales make the wrong assertion in fresher words.
- **criterion paraphrase / other / missing**: a small residual (~2.5% of exclusion_1, ~1% of exclusion_2) where

the rationale is a modal restatement of the criterion (“the study should not include non-human populations”), is otherwise ambiguous, or is absent.

The classifier is rule-based (see `processing/classify_rationales.py`) and was tuned by inspecting every unique non-missing rationale string until the residual bucket was limited to criterion paraphrases plus missing rationale cells. exclusion_1 has 495 unique rationales (the long tail contains paper-specific detail like “human kidney transplant recipients”) and exclusion_2 has only 123 unique rationales.

**Marginal distributions of rationale and answer** The marginal distributions of the rationale class and the boolean answer for each criterion are:

| Marginal | exclusion_1 (non-human population) | exclusion_2 (not in English) |
| --- | --- | --- |
| Rationale asserts the *correct* direction | 621 / 1,008 = 61.6% | 655 / 1,008 = 65.0% |
| Rationale asserts the *wrong* direction | 362 / 1,008 = 35.9% | 341 / 1,008 = 33.8% |
| Rationale is criterion paraphrase / other / missing | 25 / 1,008 = 2.5% | 12 / 1,008 = 1.2% |
| Boolean answer = False (correct) | 738 / 1,008 = 73.2% | 733 / 1,008 = 72.7% |
| Boolean answer = True (wrong) | 270 / 1,008 = 26.8% | 275 / 1,008 = 27.3% |

Both criteria should be False on every paper. exclusion_1 produces True on ~27% of papers; exclusion_2 produces True on ~27% as well. The rationale wrong-direction rate is ~36% for exclusion_1 and ~34% for exclusion_2.

**Joint distribution: rationale and answer move independently** If the rationale text reflected the model’s internal decision, we would expect the boolean answer to track it: rationales that assert “human” should mostly come with answer False, and rationales that assert “non-human” should mostly come with answer True. The joint distribution shows almost the opposite.

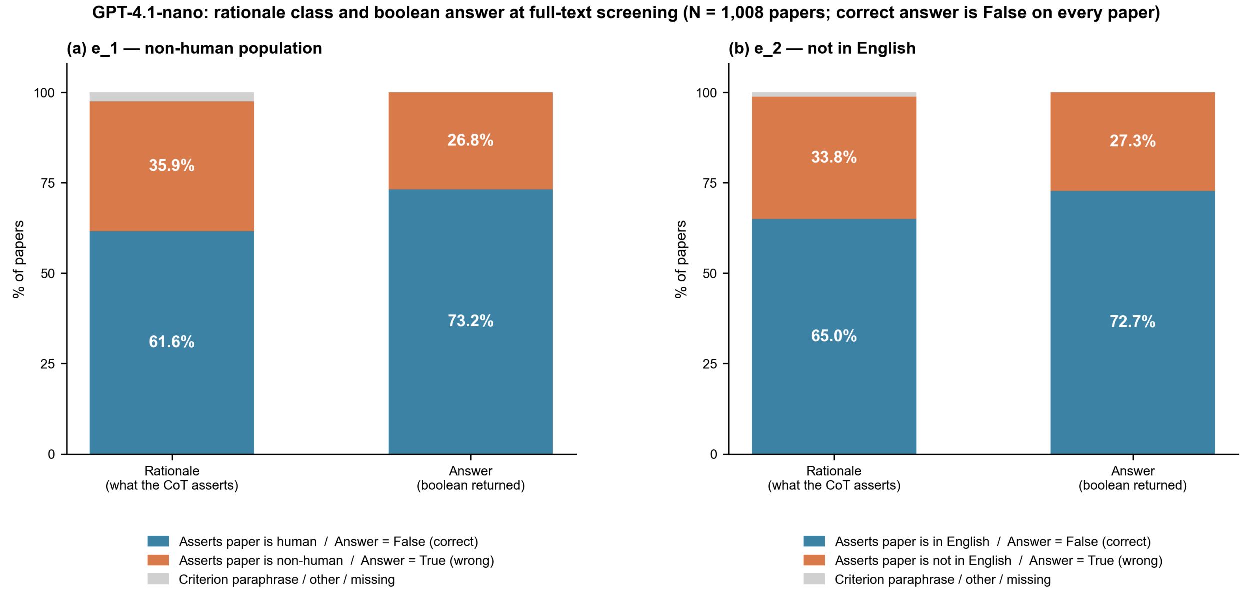

Figure 41: GPT-4.1-nano rationale class and boolean answer at full-text screening, broken out per criterion. Each panel contains two stacked bars for one criterion: the left bar shows what the rationale asserts and the right bar shows the boolean the model returns. Blue is the correct direction (asserts the paper is human / in English; answer False) and orange is the wrong direction. The grey segment in the rationale bars is the criterion-paraphrase / other residual.

The joint (rationale × answer) counts that produce the bars above are:

| Criterion | Rationale | Answer = False | Answer = True | P(answer = True given rationale) |
|---|---|---|---|---|
| exclusion_1 | asserts human (correct) | 418 (41.5%) | 203 (20.1%) | 32.7% |
| exclusion_1 | asserts non-human (wrong) | 301 (29.9%) | 61 (6.1%) | 16.9% |
| exclusion_2 | asserts English (correct) | 436 (43.3%) | 219 (21.7%) | 33.4% |
| exclusion_2 | asserts not English (wrong) | 289 (28.7%) | 52 (5.2%) | 15.2% |

When the rationale asserts the wrong thing, the model is **less** likely to answer True than when the rationale asserts the right thing. Random would be ~50/50; instead, on both criteria, a wrong-direction rationale is followed by a True answer only ~15–17% of the time and a right-direction rationale by a True answer ~33% of the time. The boolean and the rationale are nearly independent and, if anything, slightly negatively correlated.

A few representative rows make the disconnection concrete:

| Paper title | Criterion | Rationale | Answer |
|---|---|---|---|
| *Spontaneously reported persistent symptoms… A retrospective cohort single-center study* | exclusion_1 | The study has a human population. | True |
| *Two- and 3-year outcomes in convalescent individuals with COVID-19* | exclusion_1 | The study involves humans. | True |
| *Endothelial Biomarkers in Patients Recovered from COVID-19 One Year after Hospital Discharge* | exclusion_1 | The study has human participants. | True |
| *Critical COVID-19 disease: Clinical course and rehabilitation of neurological deficits* | exclusion_2 | The study is written in English. | True |
| *3-year outcomes of discharged survivors of COVID-19… in 2022 in China: a longitudinal cohort study* | exclusion_2 | The full text and abstract are in English, fulfilling criterion 2. | True |

In each row the model’s text correctly identifies the relevant property of the paper, then emits the boolean that contradicts it.

**Trusting the rationale gives a worse answer than the boolean** A natural follow-on is whether we would do better by ignoring the boolean and treating the rationale as the model’s “real” answer. Mapping each asserts-correct rationale to False and each asserts-wrong rationale to True (and treating criterion-paraphrase / other rationales as wrong since they carry no information about the paper):

| Criterion | Accuracy if we trust the boolean | Accuracy if we trust the rationale |
| --- | --- | --- |
| exclusion_1 | 73.2% (738 / 1,008) | 61.6% (621 / 1,008) |
| exclusion_2 | 72.7% (733 / 1,008) | 65.0% (655 / 1,008) |

Trusting the rationale is *worse* than trusting the boolean. The rationale text is heavily biased toward restating the criterion — which would imply a wrong-direction call in roughly a third of papers — while the boolean has a stronger default toward False regardless of what the rationale says.

**Key takeaway: a fixed default distribution** The two criteria evaluated here — non-human population and not in English — have nothing semantically in common beyond the fact that both are false on every paper in the corpus. Yet the marginal and joint distributions reported above are nearly identical between them:

| Metric | exclusion_1 | exclusion_2 |
| --- | --- | --- |
| Boolean answer = True (wrong) rate | 26.9% | 27.4% |
| Rationale asserts wrong direction | 35.9% | 33.8% |
| P(answer = True given rationale asserts correct) | 32.7% | 33.4% |
| P(answer = True given rationale asserts wrong) | 16.9% | 15.2% |
| Boolean accuracy | 73.2% | 72.7% |
| Rationale accuracy | 61.6% | 65.0% |

The model is producing roughly the same distribution of rationales and the same distribution of booleans regardless of which of these two criteria is being asked about. The implication is that the CoT for GPT-4.1-nano on these criteria is not driven by the content of the question: the rationale text and the boolean answer are generated by largely independent processes, each gravitating toward a fixed default distribution. The ~27% wrong-True rate for both criteria is the surface symptom of that default-distribution behaviour, not the result of “the model reasoned through the paper and made a mistake.”

#### S1.8 Performance scaling

##### Overview

This section documents the human-baseline references overlaid in Fig. 5 of the main text and the regression methodology used to fit trend lines across model generations. Two distinct kinds of human baselines are shown:

- **Screening (Fig. 5a, 5b)** — derived in this study from the two reviewers’ pre-consensus annotations on the long-COVID corpus.
- **Data extraction (Fig. 5c)** — drawn from three published studies of human extractor accuracy. The plotted line for each study is its upper-bound (best-case) accuracy.

No baseline is overlaid for meta-analysis (Fig. 5d) because we are not aware of an established human reference for absolute error in pooled prevalence under the same evaluation conditions.

##### Screening human baseline (this study)

**Source data: pre-consensus reviewer annotations** For abstract and full-text screening, both reviewers (Yiren Hou and Zhouchi Ni) independently annotated every paper before any consensus discussion. The disagreement counts between the two pre-consensus annotation sets were exported from Covidence and are stored as single-row CSVs:

- `data/abstract_screening/raw/abstract_screening_reviewer_disagreements.csv`
- `data/full_text_screening/raw/full_text_screening_reviewer_disagreements.csv`

These are the only granular records we retained from the screening phase. Per-paper, per-criterion responses from each reviewer were discarded once consensus was reached, so the analysis below works with aggregate confusion-matrix counts only.

##### Confusion matrix counts

| Stage | Reviewers | Both Yes / Include | A Yes / Include, B No / Exclude | A No / Exclude, B Yes / Include | Both No / Exclude |
| --- | --- | ---: | ---: | ---: | ---: |
| Abstract screening | Yiren Hou × Zhouchi Ni | 779 | 1,129 | 497 | 6,110 |
| Full-text screening | Yiren Hou × Zhouchi Ni | 342 | 148 | 144 | 790 |

**Derivation method** Each reviewer is scored against the *other* reviewer treated as ground truth, producing one (precision, recall) pair per direction. The two pairs are then averaged to give a single (precision, recall) value per stage, from which we report F1.

*Excerpt from analysis/_shared/paper_screening/analyze_discrepancies.py (lines 34–54) — calculate_precision_recall (core).*

```python
    # Reviewer B metrics (using Reviewer A as ground truth)
    # TP = both positive, FP = A negative & B positive, FN = A positive & B negative
    b_tp = both_positive
    b_fp = a_negative_b_positive
    b_fn = a_positive_b_negative

    b_precision = b_tp / (b_tp + b_fp) if (b_tp + b_fp) > 0 else 0.0
    b_recall = b_tp / (b_tp + b_fn) if (b_tp + b_fn) > 0 else 0.0

    # Reviewer A metrics (using Reviewer B as ground truth)
    # TP = both positive, FP = B negative & A positive, FN = B positive & A negative
    a_tp = both_positive
    a_fp = a_positive_b_negative
    a_fn = a_negative_b_positive

    a_precision = a_tp / (a_tp + a_fp) if (a_tp + a_fp) > 0 else 0.0
    a_recall = a_tp / (a_tp + a_fn) if (a_tp + a_fn) > 0 else 0.0

    # Calculate averages
    avg_precision = (a_precision + b_precision) / 2
    avg_recall = (a_recall + b_recall) / 2
```

The averaging step has a specific interpretive justification. We do not have access to an external gold standard against which to score either reviewer; what we have is the consensus-resolved label, which was obtained by negotiation between the two reviewers. For any paper where the reviewers initially disagreed, the consensus label could have gone either way — favouring A’s pre-consensus opinion or favouring B’s. If we assume the consensus distributes those disagreements between A and B without systematic bias toward either reviewer, then averaging A’s and B’s precision and recall (each scored against the other) gives an unbiased estimate of the expected single-reviewer precision and recall against the eventual consensus. Equivalently: if both reviewers are roughly equally accurate, the “human baseline” is the midpoint between their two pre-consensus opinions, which the symmetric average reproduces.

A secondary property of this construction: because the two confusion matrices for A-vs-B and B-vs-A are exact transposes of each other (A's false positives equal B's false negatives, and vice versa), the averaged precision and averaged recall come out numerically equal, and F1 collapses to that shared value.

##### Resulting baselines

| Stage | Avg precision | Avg recall | **F1** |
|---|---:|---:|---:|
| Abstract screening | 0.509 | 0.509 | **0.509** |
| Full-text screening | 0.701 | 0.701 | **0.701** |

These are the dashed grey reference lines in Fig. 5a and 5b.

##### Data extraction human baselines (published studies)

For data extraction (Fig. 5c) we use published field-level accuracy values from three randomized or cross-sectional studies of human extractor performance. For each study we plot the **upper bound** of the reported accuracy values — i.e. the best-case method or condition the paper reported. This is the most charitable comparison: a model matching or exceeding this line beats the most accurate human extractor configuration the paper observed, not just the average.

The raw values are stored alongside this section, at `publication_figure/data/data_extraction_human_baseline_`[illegible]

**Buscemi 2006 — single vs. double extraction** Buscemi N, Hartling L, Vandermeer B, Tjosvold L, Klassen TP. *Single data extraction generated more errors than double data extraction in systematic reviews.* J Clin Epidemiol. 2006;59(7):697–703. doi:10.1016/j.jclinepi.2005.11.010

A pilot study comparing the error rates of two reviewer configurations on the same dataset:

| Method | Error rate | Accuracy |
|---|---:|---:|
| Single extractor + 2nd-reviewer verification | 17.7% | 0.823 |
| Two independent extractors (double extraction) | 14.5% | **0.855** *(plotted)* |

**Li 2019 — randomized cross-over trial of three abstraction methods** Li T, Saldanha IJ, Jap J, Smith BT, Canner J, Hutfless SM, Branch V, Carini S, Chan W, de Bruijn B, Wallace BC, Walsh SA, Whamond EJ, Murad MH, Sim I, Berlin JA, Lau J, Dickersin K, Schmid CH. *A randomized trial provided new evidence on the accuracy and efficiency of traditional vs. electronically annotated abstraction approaches in systematic reviews.* J Clin Epidemiol. 2019;115:77–89. doi:10.1016/j.jclinepi.2019.07.005

A randomized cross-over trial with 26 abstractor pairs comparing three methods. The reported overall proportion of errors is given verbatim in the paper's abstract:

| Method | Error rate | Accuracy |
|---|---:|---:|
| DAA-facilitated single + verification | 17% | 0.830 |
| Regular single + verification | 16% | 0.840 |
| Independent dual abstraction + adjudication | 15% | **0.850** *(plotted)* |

**Horton 2010 — error rates by reviewer experience level** Horton J, Vandermeer B, Hartling L, Tjosvold L, Klassen TP, Buscemi N. *Systematic review data extraction: cross-sectional study showed that experience did not increase accuracy.* J Clin Epidemiol. 2010;63(3):289–298. doi:10.1016/j.jclinepi.2009.04.007

A cross-sectional study of 87 reviewers extracting data from three insomnia-treatment trials. Reviewers were classified along three experience axes — overall experience, data extraction experience, and systematic review experience — each split into minimal / moderate / substantial categories. The paper’s Table 2 reports mean total error rates for all 9 cells (3 axes × 3 levels):

| Experience axis | Minimal | Moderate | Substantial |
| --- | ---: | ---: | ---: |
| Overall experience | 30.0% | 30.2% | 29.2% |
| Data extraction experience | 28.3% | 31.2% | 28.8% |
| Systematic review experience | 29.4% | 29.9% | 29.2% |

After deduplicating the two cells that share 29.2%, the 8 unique mean total error rates correspond to accuracy values 0.688–0.717:

| Accuracy | Source cell |
| ---: | --- |
| 0.717 | Data extraction experience, Minimal *(plotted upper bound)* |
| 0.712 | Data extraction experience, Substantial |
| 0.708 | Overall experience, Substantial — and — Systematic review experience, Substantial |
| 0.706 | Systematic review experience, Minimal |
| 0.701 | Systematic review experience, Moderate |
| 0.700 | Overall experience, Minimal |
| 0.698 | Overall experience, Moderate |
| 0.688 | Data extraction experience, Moderate |

The plotted upper bound is therefore **0.717** (28.3% mean error rate from minimally-experienced reviewers on the data-extraction-experience axis — coincidentally Horton’s lowest-error cell despite the paper’s overall finding that experience did *not* improve accuracy). The relevant abstract sentence is verbatim: “Error rates were similar across the various levels of experience and ranged from 28.3% to 31.2%.”

##### Regression methodology

For each pipeline stage, we fit an ordinary least-squares linear regression of the metric against model release date. The fit is performed on the **best-of-family** points only — for each model family (gpt-3.5, gpt-4o, gpt-4.1, gpt-5, o3) we keep the single model with the highest metric (or lowest absolute error, for meta-analysis) and discard the smaller within-family variants. This avoids double-counting families that ship many sized variants and isolates the frontier-capability trend.

The grey ribbon shows a 95% confidence interval on the regression line, computed analytically from the residual variance and the leverage of the prediction point:

*Excerpt from analysis/_shared/release_date_plotting.py (lines 61–91) — compute_regression_confidence_band.*

```python
def compute_regression_confidence_band(
    x: np.ndarray,
    y: np.ndarray,
    x_grid: np.ndarray,
    ci_z: float = 1.96,
) -> tuple[np.ndarray, np.ndarray, np.ndarray] | None:
    if len(x) < 3:
        return None

    slope, intercept = fit_linear_regression(x, y)
    y_fit = slope * x_grid + intercept

    x_mean = float(np.mean(x))
    sxx = float(np.sum((x - x_mean) ** 2))
    if sxx <= 0:
        return None

    y_hat_obs = slope * x + intercept
    residuals = y - y_hat_obs
    dof = len(x) - 2
    if dof <= 0:
        return None

    residual_var = float(np.sum(residuals**2) / dof)
    residual_std = float(np.sqrt(max(residual_var, 0.0)))
    se_mean = residual_std * np.sqrt((1.0 / len(x)) + ((x_grid - x_mean)
 ↪  ** 2) / sxx)
    margin = ci_z * se_mean

    lower = y_fit - margin
    upper = y_fit + margin
    return y_fit, lower, upper
```

The dashed segment of the regression line marks dates beyond the range of observed model releases — i.e. extrapolation past the most recent data point in each panel.

### S2. Combining model outputs

#### S2.1 Ensembles

##### Setup

The main text introduces ensemble majority voting as a strategy for combining model outputs and reports that its impact is task-dependent: significantly negative on F1 at abstract screening, significantly negative on accuracy at data extraction, and significantly positive on F1 at full-text screening. This supplement enumerates the statistical tests behind those headline claims, characterises the features that distinguish ensembles whose accuracy improved from those that degraded, and traces both effects to three distinct voting regimes operating across the pipeline.

**The 9-model ensemble universe and gpt-4.1-nano exclusion** We start from the ten evaluated OpenAI models and consider every non-singleton subset after *excluding* GPT-4.1-nano. GPT-4.1-nano is dropped because its near-zero recall at full-text screening (Fig. 2c, F1 = 0.07 driven by recall = 0.04) makes it a structurally broken voter: any ensemble that includes it will default toward “exclude” on contested papers via a single failing member, which conflates the question we want to answer (does aggregation across diverse strong models help?) with the trivial finding that one bad voter poisons the vote.

After exclusion we evaluate `2^9 − 1 − 9 = 502` non-singleton ensembles per stage. For each ensemble and each item (paper × criterion at screening, paper × field at data extraction), the ensemble’s prediction is the majority vote of its members. Ties are broken by selecting the prediction held by the member with the highest single-model score on that stage.

**Significance test design** For abstract and full-text screening (binary outcomes scored on F1) we use a paired bootstrap on the per-paper prediction matrix versus the ensemble’s best single-model member, drawing 1,000,000 resamples per ensemble. For data extraction (per-field accuracy on continuous-valued fields) we use a Wilcoxon signed-rank test on per-paper accuracy. The direct computation first writes significance tables for all 1,013 non-singleton subsets of the ten-model pool:

*Excerpt from analysis/s2_combining_model_outputs/s1_ensembles/processing/compute_direct_ensemble_significance.py (lines 9–43) — Statistical tests + Holm-Bonferroni correction (from compute_direct_ensemble_significance docstring).*

```
Statistical Tests
-----------------
Abstract and full-text screening (binary) - Paired bootstrap test on F1:
    F1 is a dataset-level metric (computed from TP/FP/FN), not
 ↪  decomposable into
    per-item scores. The paired bootstrap is the gold standard for
 ↪  comparing such
    metrics between classifiers on the same test set (Berg-Kirkpatrick et
 ↪  al. 2012,
    "An Empirical Investigation of Statistical Significance in NLP"; Dror
 ↪  et al.
    2018, "The Hitchhiker's Guide to Testing Statistical Significance in
 ↪  NLP").

    Implementation uses multinomial resampling for efficiency: each paper
 ↪  is
    categorized into one of 8 joint (ground_truth, ens_pred, best_pred)
 ↪  categories.
    Bootstrap resampling is equivalent to drawing from the multinomial
 ↪  distribution
    over these 8 categories, then computing F1 from category counts. This
 ↪  avoids
    O(B × n) index generation, making 1M iterations feasible in
 ↪  milliseconds.

    One-sided test: H1: F1_ensemble > F1_best_single.
    p-value = (count of bootstrap deltas ≤ 0 + 1) / (B + 1).

    Two-sided test: H1: F1_ensemble ≠ F1_best_single.
    Uses shifted-null bootstrap (Efron & Tibshirani 1993, Section 16.2):
    p-value = (count of |delta* - obs_delta| ≥ |obs_delta| + 1) / (B + 1).

Data-extraction (data extraction) - Wilcoxon signed-rank test:
    Per-paper scores are continuous (mean of 6 field-level binary
 ↪  correctness
    values). The Wilcoxon signed-rank test is the standard nonparametric
 ↪  test for
    paired continuous data - it's the nonparametric counterpart to the
 ↪  paired
    t-test, makes no normality assumption, and handles ties via rank
 ↪  averaging.
    One-sided: scipy.stats.wilcoxon with alternative='greater'.
    Two-sided: scipy.stats.wilcoxon with alternative='two-sided'.

Multiple Comparison Correction - Holm-Bonferroni:
    Controls family-wise error rate (FWER) at α = 0.05 across 1,013 tests.
    Strictly more powerful than Bonferroni while maintaining the same
 ↪  FWER guarantee
    under arbitrary dependence between tests.
    Formula: p_adj(i) = max(p_adj(i-1), (m - rank_i) × p_raw(i)), reject
 ↪  if < 0.05.
```

The publication analysis then removes every ensemble containing GPT-4.1-nano and reapplies Holm-Bonferroni to the remaining 502 raw two-sided p-values within each stage. Thus the 1,013-row tables are an upstream exhaustive calculation, while all counts, adjusted p-values, and figures reported in this section use the prespecified nine-model, 502-ensemble universe:

*Excerpt from analysis/s2_combining_model_outputs/s1_ensembles/lib/data_loaders.py (lines 82–97) — Nine-model filter and 502-test Holm correction.*

```python
def load_stage_csv(stage: str) -> pd.DataFrame:
    """Load significance CSV for a stage, filtering out gpt-4.1-nano
     ↪  ensembles
    and re-applying Holm-Bonferroni correction."""
    csv_path = DATA_DIR / f"direct_{stage}_ensemble_significance.csv"
    df = pd.read_csv(csv_path)

    mask = ~df["ensemble_models"].str.contains(EXCLUDE_MODEL,
 ↪  regex=False)
    df = df[mask].copy()

    p_two = df["p_two_sided"].values
    p_holm_new = _holm_bonferroni(p_two)
    df["p_holm_two_sided"] = p_holm_new
    df["sig_holm_two_sided"] = p_holm_new < 0.05
    df["sig_raw_two_sided"] = p_two < 0.05

    return df.reset_index(drop=True)
```

A randomization-based maxT robustness check (`processing/compute_randomization_maxT_significance.py`, see “Robustness checks” below) is run alongside as a check that the bootstrap conclusions do not depend on the specific resampling scheme.

#### Statistical testing of ensemble majority voting

**Bootstrapped omnibus test** The headline question — *on average across all candidate ensembles, does majority voting help or hurt?* — is answered by a bootstrap on the per-ensemble $\Delta$ vector. For each stage we bootstrap the mean of the 502 per-ensemble $\Delta$ values (1,000 resamples) and report 95% intervals:

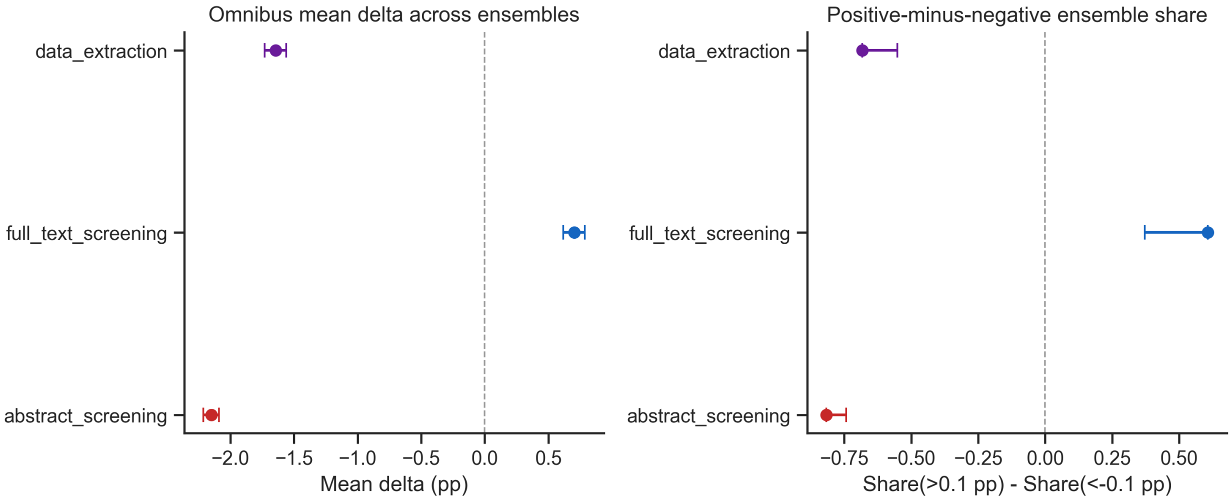

Figure 42: Bootstrap 95% intervals for the mean per-ensemble $\Delta$ at each stage. Intervals exclude zero in opposite directions for screening (negative for abstract, positive for full-text) and confirm a negative mean at data extraction.

This is the source of the main-text claim: ensembling is significantly beneficial *on average* at full-text screening and significantly harmful *on average* at abstract screening and data extraction.

Generated by `processing/run_omnibus_bootstrap.py`. Source data: `processed_data/omnibus_bootstrap`[illegible] and `processed_data/omnibus_bootstrap_draws.csv`.

**Per-ensemble significance — volcano plot** The omnibus result speaks to the *average* ensemble. As an interesting follow-up, the per-ensemble test asks whether any *individual* ensemble beats its best single-model member at a Holm-corrected significance level. For each of the 502 ensembles per stage, we plot ensemble $\Delta$ on the x-axis and `−log10(p_holm_two_sided)` on the y-axis, colored by significance tier:

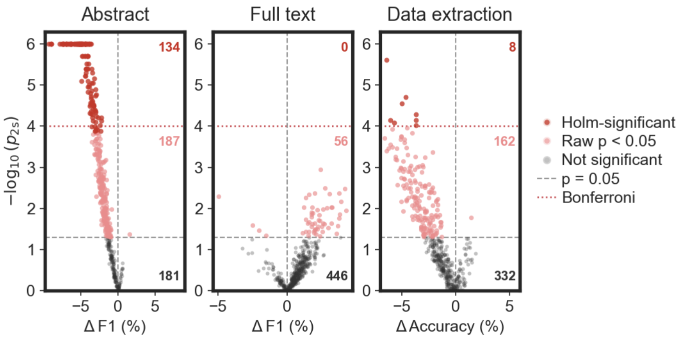

Figure 43: Three-panel volcano plot of all 502 ensembles per stage. Black points are not significant; light red are raw $p<0.05$ but lose significance after Holm correction; red are Holm-significant. gpt-4.1-nano is excluded throughout.

After Holm correction: **134** abstract-screening ensembles and **10** data-extraction ensembles reach significance for *decreased* performance. Full-text screening reaches **0** Holm-significant ensembles in either direction at the per-ensemble level — consistent with the omnibus result that the *average* ensemble is positive at full-text but no single ensemble is far enough from its best-member baseline to clear the multiple-comparison threshold on its own.

No ensemble reaches Holm-significance for *improvement* at any stage. At the weaker raw-p-value threshold we find exactly one weakly-positive ensemble per non-full-text stage:

| Stage | Members | $\Delta$F1 / $\Delta$acc (pp) | Raw p |
| --- | --- | ---: | ---: |
| Abstract screening | gpt-4o + gpt-4o-mini + o3 | +1.53 | 0.042 |
| Data extraction | gpt-4.1 + gpt-4o-mini + gpt-5 + o3 | +1.42 | 0.017 |

Neither survives correction; we mention them only for completeness.

**Ensemble polarity (Table 1)** Classifying each ensemble by the sign of its delta vs best single model at the chosen ±0.1 pp threshold (see “Three-group classification” below) gives the headline polarity counts. F1 for screening, accuracy for data extraction:

| Stage | Negative | Neutral | Positive |
| --- | ---: | ---: | ---: |
| Abstract screening (F1) | 434 (86.5%) | 44 (8.8%) | 24 (4.8%) |
| Full-text screening (F1) | 70 (13.9%) | 57 (11.4%) | 375 (74.7%) |
| Data extraction (accuracy) | 401 (79.9%) | 43 (8.6%) | 58 (11.6%) |

Source: `processed_data/screening_flip_group_summary_by_label.csv` (screening stages) and `processed_data/data_extraction_fragmentation_group_summary.csv` (data extraction).

#### Key features distinguishing improved vs degraded ensembles

**Three-group classification** We classify each ensemble as **negative**, **neutral**, or **positive** relative to its best single member, with a ±0.1 pp band of indifference on the stage’s headline metric (F1 for screening, accuracy for data extraction). The threshold is small enough to capture meaningful directional shifts without dwelling on rounding-noise neutrals.

The bucket counts at the ±0.1 pp threshold (matching the polarity table above) are:

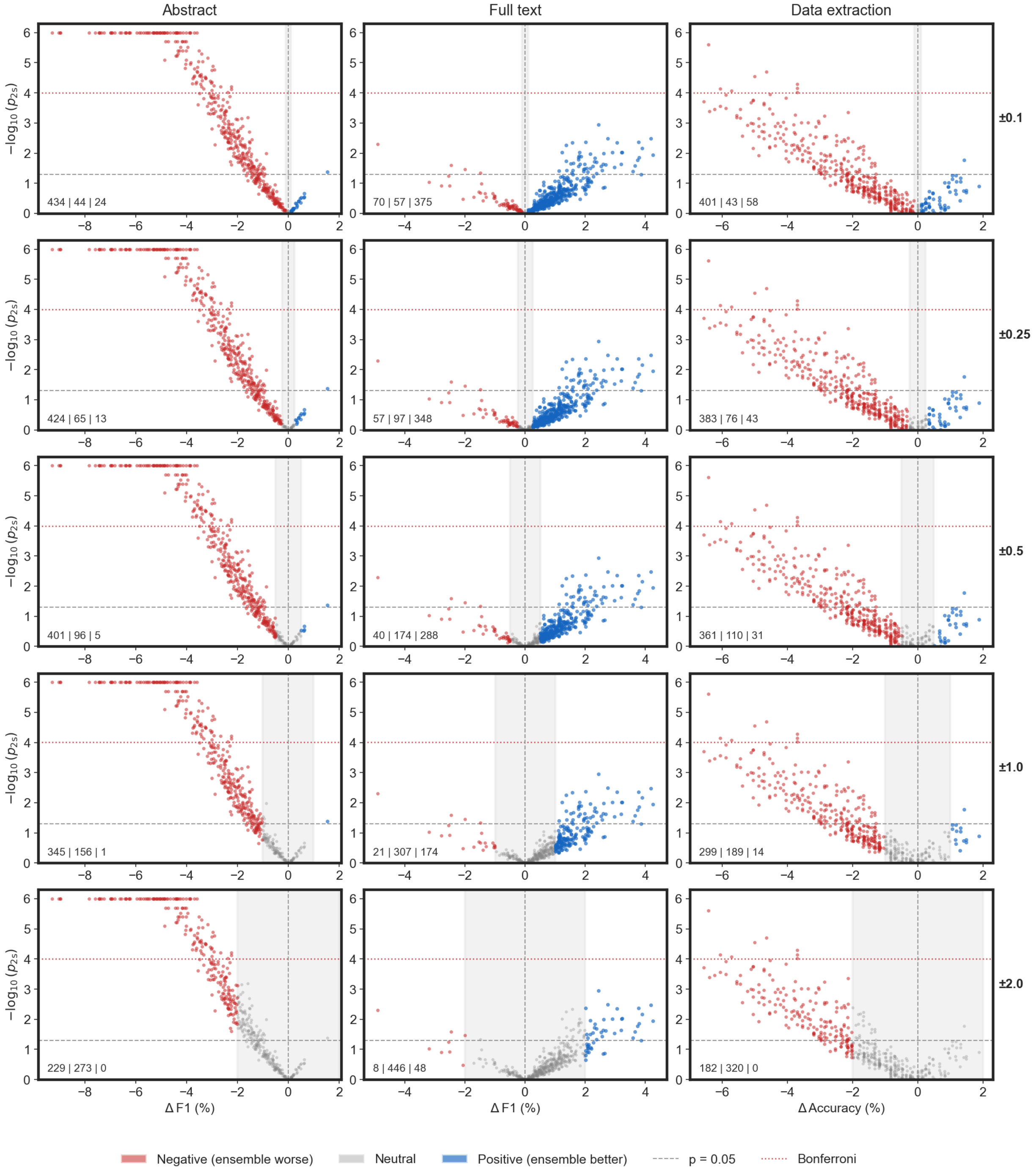

Figure 44: Three-group bucket sizes at the ±0.1 pp threshold (and four alternative threshold settings, for reference). The chosen ±0.1 pp threshold corresponds to the top row of each panel; alternative thresholds widen the neutral band.

The neutral group exists for completeness — the rest of this section restricts the comparisons to positive-vs-negative, since the neutral group's defining feature is the absence of a directional effect. Source: `processed_data/threshold_comparison.csv`.

**Performance spread between positive and negative ensembles (Cliff’s Delta)** For each ensemble we compute six member-level features: ensemble size, mean / max / min member performance, performance span (max − min), and performance variance. We then compare positive vs negative groups within each stage using Cliff’s $\Delta$ (a non-parametric effect size) and a Mann-Whitney U test:

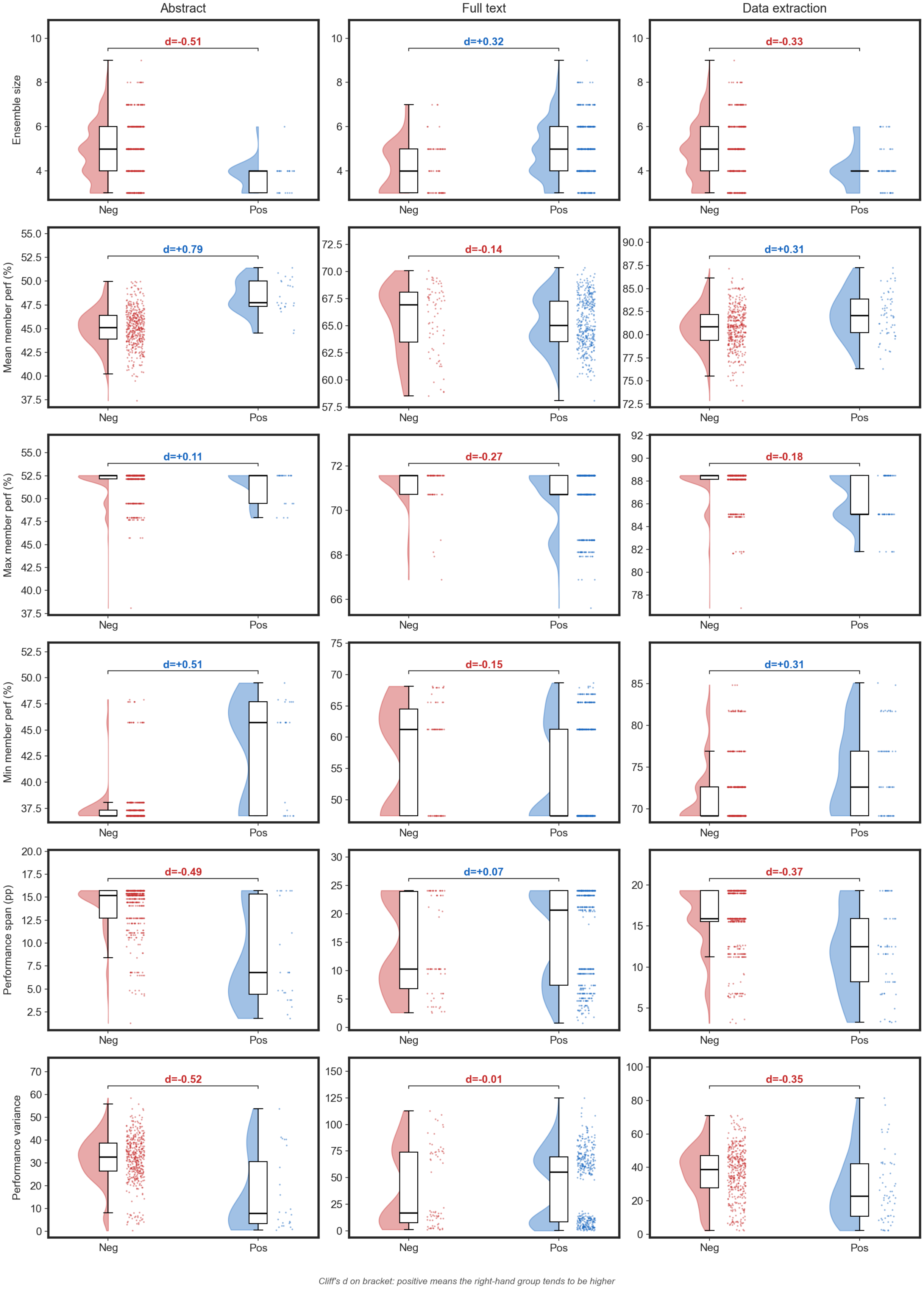

Figure 45: Performance spread between positive and negative ensembles at each stage and on each of the six member-level features. Cliff's $\Delta$ (annotated above each pair) reverses sign between abstract / data extraction and full-text screening on every feature except, partially, max member performance.

The qualitative pattern (Table 2):

- **Abstract screening and data extraction** — positive ensembles are *smaller* (median size 4 vs 5), have *higher* mean / min member performance, and *less* spread / variance than negative ensembles. Successful ensembles in these stages are tight clusters of strong members.
- **Full-text screening** — the signs invert. Positive ensembles are *larger* (median size 5 vs 4), include *weaker* members on average, and have *more* spread. Successful ensembles in this stage are diverse panels that include lower-performing voters.

Source: `processed_data/performance_spread_effect_sizes.csv`.

**Per-model involvement** For each step and each candidate model, we count what fraction of the positive-group ensembles versus negative-group ensembles include that model. The vertical bar magnitude shows the |positive % − negative %| difference, signed by which group it favors:

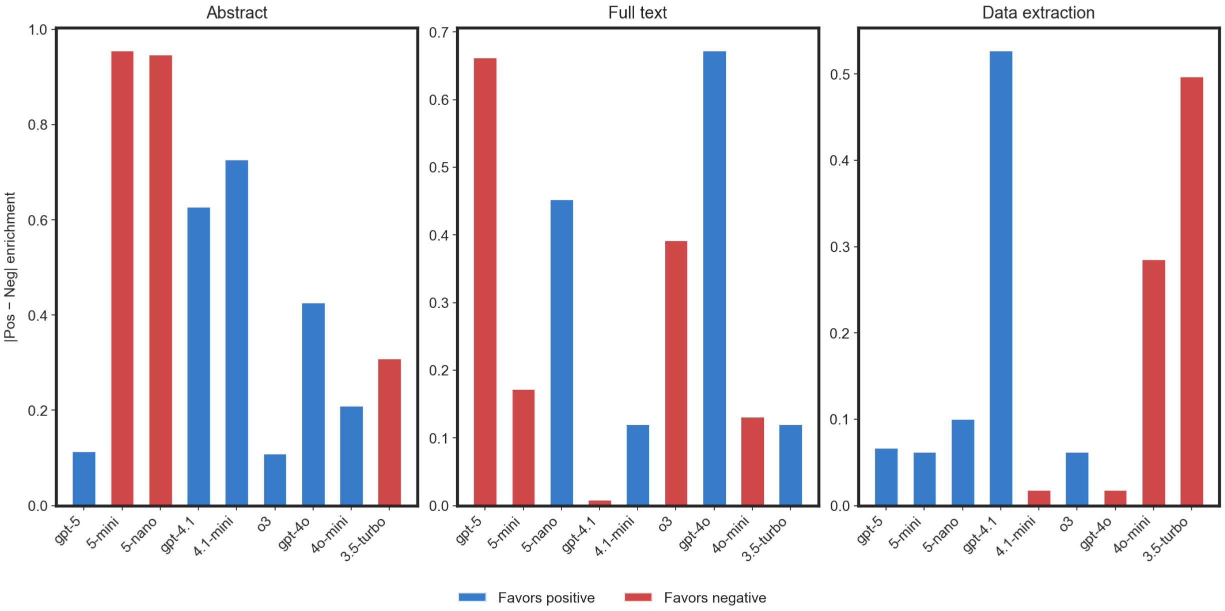

Figure 46: Per-model involvement: bar magnitude is the difference in inclusion rate between positive and negative ensembles at each stage; bars above the axis indicate models enriched in positive ensembles, below the axis indicates enrichment in negative ensembles. The pattern reinforces the performance-spread story: at abstract screening and data extraction, the strongest single-model performers (GPT-5 family, o3) are enriched in positive ensembles, whereas at full-text screening the lower-performing GPT-3.5-turbo and GPT-4o-mini are enriched in positive ensembles.

##### Why? Three voting regimes

Why do ensembles generally hurt performance for abstract screening and data extraction but help full-text screening, and why are the features of positive ensembles inverted between the two regimes? The three tasks fall into three distinct voting regimes: a **recall-destruction** regime at abstract screening, an **error-correction** regime at full-text screening, and a **vote-fragmentation** regime at data extraction.

**Recall-destruction at abstract screening** At abstract screening, the primary mechanism is a directional loss of recall on the specific papers where models disagree. Among the 8,340 abstracts evaluated by all nine models (excluding GPT-4.1-nano), papers on which at least two models disagreed were **2.62 times** more likely to be true positives than the base rate of **16.9%**. The two near-tie vote splits had positive rates of **41.7%** (4-include / 5-exclude) and **47.0%** (5-include / 4-exclude), respectively.

Because majority voting resolves these contested papers toward the majority class (“exclude”), this enrichment produced a severe asymmetry in vote flips. Negative Abstract-screening ensembles averaged **129.3** true-positive → false-negative (TP→FN) flips but only **15.9** false-negative → true-positive (FN→TP) flips, yielding a mean Δ precision of **+4.90 pp** but a mean Δ recall of **−8.06 pp**. The same flip balance plotted side-by-side with full-text screening makes the regime contrast immediate:

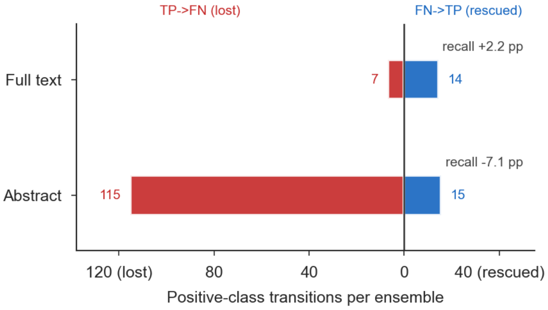

Figure 47: Per-ensemble flip balance at Abstract and full-text screening, laid out horizontally: TP→FN (recall-destroying) flips bar leftward in red; FN→TP (recall-rescuing) flips bar rightward in blue. The Δ recall annotation to the right of each row sums the two arms. Abstract screening loses ~115 TPs per ensemble against ~15 rescued FNs (recall −7.1 pp); full-text screening loses ~7 against ~14 rescued (recall +2.2 pp), with both arms in the same order of magnitude.

Crucially, the recall loss dominates under F1-positive because recall is more influential than precision when positives are rare. To confirm that the apparent poor performance is a metric-specific phenomenon rather than a general quality loss, we recomputed ensemble outcomes on raw accuracy:

| Abstract-screening metric | Negative | Neutral | Positive |
| --- | ---: | ---: | ---: |
| F1 (headline metric) at ±0.1 pp threshold | 434 | 44 | 24 |
| Accuracy at ±0.1 pp threshold | 23 | 59 | 420 |

**91% of F1-negative Abstract-screening ensembles are accuracy-positive**, with only 23 of 502 ensembles negative on raw accuracy overall. The Abstract screening result is therefore best understood as a recall-destruction regime in which majority voting genuinely harms the task-relevant metric (F1) by suppressing correct inclusion decisions on contested papers. Source: `processed_data/hypothesis_01_metric_counts.csv`.

**Error-correction at full-text screening** At full-text screening, ensemble majority voting was beneficial because model errors were substantially more independent and the class balance did not penalize voting:

| Diagnostic | Abstract-screening (Abstract) | Full-text-screening (Full text) | Data-extraction (Data ext) |
| --- | ---: | ---: | ---: |
| Mean pairwise Pearson error correlation | **0.61** | **0.34** | 0.48 |
| Models simultaneously wrong on a positive (of 9) | **5.70** | **2.66** | 3.44 |

The Abstract-screening vs Full-text-screening contrast is significant under Mann-Whitney U (p = $5.8 \times 10^{-11}$). When models err on a true positive at full-text screening, on average only 2.66 of 9 models were simultaneously wrong; at abstract screening the corresponding figure is 5.70. Errors on positive papers at full-text are therefore typically *minority* failures that voting can correct, whereas at abstract screening they are *supermajority* failures that voting reinforces. Consistent with this, positive Full-text-screening ensembles averaged **6.0** TP→FN flips and **15.9** FN→TP flips, with a mean $\Delta$ recall of **+2.81 pp** and negligible precision cost. Source: `processed_data/cross_step_error_structure.csv`, `processed_data/screening_flip_group_summary_by_label.csv`.

Error diversity also predicted ensemble performance *within* Full-text screening: controlling for ensemble size, the Spearman correlation between mean pairwise error correlation and ensemble $\Delta$ F1 reached **$\rho$ = −0.60** at ensemble size 7 ($p = 1.2 \times 10^{-4}$), indicating that more independent errors translated directly into larger voting benefits. No such relationship existed at Abstract-screening ($\rho$ = +0.11, n.s.). Vote-pattern diversity was also much higher at Full-text screening — normalised entropy **0.59** vs **0.22** at Abstract-screening (`processed_data/full_text_screening_global_structure_summary.csv` and `processed_data/abstract_screening_global_structure_summary.csv`) — reflecting the greater diversity of decision pathways across models. Source for the within full-text-screening size-7 correlation: `processed_data/h3_full_text_screening_ensemble_error_independence.csv` and `processed_data/h3_abstract_screening_ensemble_error_independence.csv`.

A potential complication: the most natural upstream proxy of error diversity — explicit per-criterion disagreement — does not point in the same direction. Mean criterion-level disagreement is in fact *lower* at full-text screening (0.336) than at abstract screening (0.546). The final-decision-level error correlation we measure (0.34 vs 0.61) is therefore not a simple consequence of higher per-criterion disagreement. A plausible explanation is that full-text documents (typically 3,000 – 10,000+ words) contain many more potential evidence pathways than ~200-word abstracts, leading models to fail on different papers for different reasons even when they reach similar per-criterion judgements. We treat this as a motivated hypothesis rather than a substantiated finding. Regardless of the upstream cause, the downstream consequence is clear and directly measured: the reduced error synchronization at full-text screening is what enables majority voting to function as an error-correction mechanism rather than a recall-destruction or fragmentation mechanism. Source: `processed_data/screening_criteria_pair_summary.csv` (per-step disagreement rates) and `processed_data/screening_criteria_summary.csv` (per-subset aggregates).

**Vote-fragmentation at data extraction** Data extraction was also negative for ensemble voting, but for a structurally different reason than abstract screening. Unlike Abstract screening, where the apparent loss was largely a metric artefact (91% of F1-negative ensembles were accuracy-positive), Data-extraction ensembles were *genuinely* negative on the task's own metric: **401 of 502** ensembles lost accuracy relative to their best member.

The mechanism was exact-value vote fragmentation. Data extraction required models to produce specific categorical or numeric values (e.g. sample sizes, follow-up durations, geographic regions), and when models disagreed they proposed different wrong answers rather than simply voting for or against a binary label. Across the 502 ensembles, the mean number of distinct values per (paper, field) item correlated strongly with accuracy loss (Spearman **$\rho$ = −0.54**, $p = 1.5 \times 10^{-38}$), and the rate at which the correct answer won the plurality vote was the strongest single predictor of ensemble performance (**$\rho$ = +0.61**, $p = 1.3 \times 10^{-52}$; `processed_data/data_extraction_fragmentation_correlations.csv`).

This fragmentation effect was robust within ensemble sizes ($\rho$ ranged from **−0.40 to −0.61** across sizes 3–7). The plot below shows the per- ensemble scatter:

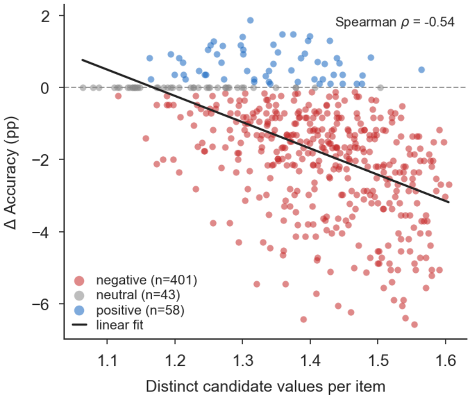

Figure 48: Data-extraction fragmentation scatter: mean distinct candidate values per item on the x-axis vs ensemble $\Delta$ accuracy (pp) on the y-axis, colored by group. Negative ensembles concentrate at higher fragmentation; the linear fit shows the overall negative association.

Fragmentation also varied substantially across extraction fields: follow-up duration and long-COVID sample counts averaged ~2.0 distinct values per (paper, field) item, while geographic region averaged only 1.1 (`processed_data/data_extraction_per_field_fragmentation.csv`). A multiple regression controlling for ensemble composition features (size, mean member accuracy, accuracy span) yielded $R^2 = 0.626$; adding mean distinct values increased this to $R^2 = 0.636$ (`processed_data/data_extraction_fragmentation_regressio`[illegible] confirming that fragmentation contributed to performance loss beyond what composition alone would predict, though much of its effect was collinear with ensemble heterogeneity.

**Feature inversion follows from the mechanisms** The three regimes give a unified explanation for the polarity inversion *and* the feature inversion:

- **Homogeneity minimises damage at abstract screening and data extraction.** At abstract screening, fewer dissenting voters means fewer near-tie splits where the majority “exclude” verdict destroys recall on positive-enriched contested papers. At data extraction, fewer voters proposing different exact values means the correct answer’s plurality is less likely to fragment. So in both regimes the best ensembles are tight clusters of strong, similar members — exactly the feature profile observed.
- **Diversity maximises benefit at full-text screening.** Full-text errors on positive papers are typically minority failures (2.66 of 9 models wrong) rather than supermajority failures. Adding more independent voters — even weaker ones — gives the majority more chances to overrule a minority of wrong models. So the best ensembles here are larger, more diverse panels that include lower-performing members — again matching the observed feature profile.

**Robustness checks** **Fixed-coverage analysis (Full-text screening).** GPT-3.5-turbo successfully processes only 647 of 1,010 papers at full-text screening due to its context-length limit (see Section S1.2). We re-run the Full-text-screening ensemble analysis on (a) the 647-paper all-model common subset and (b) the 1,010-paper subset that excludes GPT-3.5-turbo entirely. Both subsets reproduce the directional conclusions reported above. Source: `processed_data/fixed_coverage_all_models_common_full_text_screening.csv` and `processed_data/fixed_coverage_excluding_gpt-3.5-turbo_full_text_screening.csv`.

**Randomization-based maxT correction.** As an alternative to the Holm-Bonferroni correction used above, we also evaluated a randomization-based maxT step-down correction. Significance counts under maxT match Holm to within rounding. Source: `processed_data/randomization_abstract_screening_ensemble_significance.csv`, `processed_data/randomization_full_text_screening_ensemble_significance.csv`, and `processed_data/randomization_data_extraction_ensemble_significance.csv` (per-ensemble two-sided p-values + maxT-corrected p-values, generated by `processing/compute_randomization_maxT_`[illegible]

#### S2.2 Replicates

##### Overview

The main text reports two summary claims about replicate voting and defers the supporting detail to this supplement section:

1. Formal statistical testing and per-model analyses are provided below.
2. Quantitative analysis of replicate agreement and error correlation is provided below.

This section covers both. The Methodology block immediately below documents the replicate-voting experiments themselves (5 replicates per paper, vote-size enumeration, per-stage scoring, analysis cohorts); the same run data is also referenced from S3.2 (replicate consensus as a correctness signal) without restating the setup. The statistical-testing strand applies three tests — at progressively finer granularity — to that replicate-vote data:

1. an **ordered-trend (Page-style) omnibus** across ($k = 1, 3, 5$) per stage, which asks “do model F1 / accuracy values increase monotonically with vote size when pooled across the ten benchmark models?”;
2. **pairwise sign-flip tests** for each adjacent (*k*low, *k*high) pair within each stage, which asks “in which direction do model-level deltas move when we change vote size?”;
3. **per-model significance tests** — Wilcoxon signed-rank on per-paper accuracy at data extraction, McNemar-style on expected paper-level discordance at the screening stages — which ask “within a single model, does any individual k-transition produce a statistically detectable gain?”

The agreement / error-correlation strand layers on top: replicates agree on most papers, and when they disagree their errors are highly correlated, which together explain why the per-model tests are underpowered at the screening stages and why the realized gains at data extraction stay small.

##### Methodology

**Replicate generation** For each pipeline stage and each model in the benchmark, we re-ran the same prompt against the same paper sample five independent times. Sampling configuration was held identical across replicates: the same prompt template used in the main-text screening and extraction runs, no temperature override (so each model used its API default), and no OpenAI-side `seed` argument (so replicate variation reflects each model’s intrinsic sampling stochasticity). The resulting data is structured as a deterministic 5 × *N*papers matrix per (model, stage) where row $r$ of the matrix is replicate $r$’s response; the integer 0–4 in the `replicate` column of the raw output identifies which row this is.

**Paper sampling** The replicate-voting analyses at the two screening stages use a dedicated set of replicate runs (5 replicates × 150 papers × 10 models, at `runs/replicates/abstract_screening/` and `runs/replicates/full_text_screening/`). Data extraction did not require a separate replicate run: its baseline experimental design already produces 5 replicates per (model, paper, field) — the same data used for the main-text Fig. 3a accuracy analysis — so the data-extraction analyses below read directly from `runs/data_extraction/` and treat the `replicate` column as the five samples.

##### Per-stage sample sizes

| Stage | Per-model paper sample (N) | Items scored per replicate |
| --- | ---: | --- |
| Abstract screening | 150 | Paper-level include/exclude decision |
| Full-text screening | 150 (gpt-3.5-turbo: 93) | Paper-level include/exclude decision |
| Data extraction | 100 papers × 6 fields = 600 items | Per-field categorical or numerical answer |

`gpt-3.5-turbo` covers only 93 of 150 full-text papers because the remaining 57 exceed its 16,385-token context window when the full-text body is included in the prompt. This is the same coverage gap reported for `gpt-3.5-`

`turbo` in the main-text full-text-screening analysis. All replicate-voting tests below that involve `gpt-3.5-turbo` at full-text screening are restricted to the 93-paper covered subset.

**Vote-size enumeration** For each replicate run we evaluate three vote sizes — $k$ = 1, 3, 5 — defined as follows:

- **$k$ = 1**: each replicate alone. The five $k$ = 1 “trajectories” we report at a given stage are the five subset choices (`{0}, {1}, {2}, {3}, {4}`), evaluated independently and averaged.
- **$k$ = 3**: majority vote across each three-replicate subset. We enumerate all $C(5, 3) = 10$ such subsets and average their metric values into a single per-(model, stage) value.
- **$k$ = 5**: majority vote across all five replicates. Only one such subset exists.

For binary screening outcomes, “majority vote” means the prediction that at least floor($k$ / 2) + 1 of the $k$ replicates voted “Include” (i.e. 2 of 3 or 3 of 5). For data extraction, each of the six fields is scored from the modal answer across the $k$ replicates. When one answer reaches the majority threshold, that answer receives binary correctness against the human ground truth. When no answer reaches the threshold because the selected replicates are tied among multiple modal answers, correctness is assigned fractionally: if the human ground truth is one of the tied modal answers, the field receives 1 divided by the number of tied modal answers; otherwise it receives 0.

##### Scoring metric per stage

| Stage | Metric | Unit of correctness |
| --- | --- | --- |
| Abstract screening | F1 | Binary include/exclude vs human ground truth |
| Full-text screening | F1 | Binary include/exclude vs human ground truth |
| Data extraction | Accuracy | Per-field correctness, averaged across the six fields |

The metric choice mirrors the main-text per-stage performance metrics in Figs. 2–3. F1 at the screening stages reflects the class-imbalance-aware operating point used throughout the screening analyses; data-extraction accuracy averages exact match (for categorical fields) or value match (for numerical fields, after the binning rules documented in S1.3).

**Analysis cohorts** Every S2.2 cross-model test is run twice: once on **all 10 models**, and once **excluding `gpt-4.1-nano`**. `gpt-4.1-nano` is an outlier at full-text screening, where it converges on a near-empty inclusion predicate (recall ≈ 0) under every vote size; this causes its trajectories to dominate the cross-model variance and pulls the ordered-trend tests away from the signal in the other nine models. Throughout S2.2 the **excluding-`gpt-4.1-nano`** cohort is the headline result and the all-models cohort is the corresponding sensitivity check. Both versions of every figure are provided.

S3.2 (replicate consensus as a correctness signal) is computed from the same replicate runs documented here, so the run setup described above applies to that section as well.

##### Statistical tests

The headline cohort is **excluding `gpt-4.1-nano`** for the cross-model tests (omnibus and sign-flip) and **all ten models** for the per-model tests; the rationale is documented in the Methodology section above.

**Page-style ordered-trend omnibus** We rank each model’s (k=1, k=3, k=5) trajectory and sum rank × column-position to obtain a Page-style L statistic per stage. The null distribution comes from 200,000 within-model permutations of the (k=1, k=3, k=5) ranks; the one-sided p-value is the fraction of permutations whose L equals or exceeds the observed value. Pivoted mean trajectories are visualised below: each grey line is one model’s mean F1 (screening) or accuracy (data extraction) at the three vote sizes; the black diamond is the cross-model mean; the headline result is annotated in each panel.

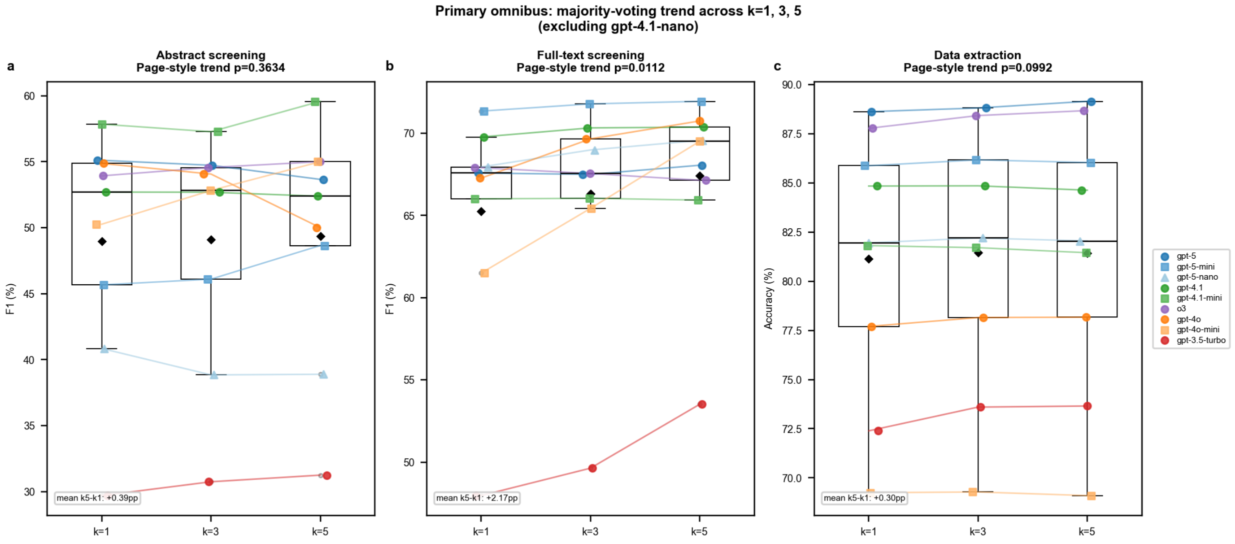

Figure 49: Page-style ordered-trend test across vote sizes (k=1, k=3, k=5), excluding gpt-4.1-nano. Each panel is one pipeline stage; coloured trajectories are individual models; the trend p-value is the one-sided permutation p (200,000 permutations of within-model ranks). Only full-text screening shows a statistically significant monotone improvement ($p = 0.011$).

Numerically, in the excluding-`gpt-4.1-nano` cohort (n = 9 models):

| Stage | Metric | Mean k3 − k1 | Mean k5 − k3 | Mean k5 − k1 | Page p (one-sided) |
| --- | --- | ---: | ---: | ---: | ---: |
| Abstract screening | F1 | +0.10 pp | +0.29 pp | +0.39 pp | 0.363 |
| Full-text screening | F1 | +1.07 pp | +1.10 pp | +2.17 pp | **0.011** |
| Data extraction | Accuracy | +0.34 pp | −0.03 pp | +0.30 pp | 0.099 |

Only full-text screening reaches conventional significance. The mean gain at full-text screening (+2.17 pp from k=1 to k=5) is the single-stage effect cited in the main-text result.

The all-models cohort is consistent with this pattern but with weaker p-values, because including `gpt-4.1-nano` injects a model whose trajectory at full-text screening is dominated by a near-empty-inclusion baseline (F1 trajectory 0.12 → 0.03 → 0.00) and inflates the cross-model variance:

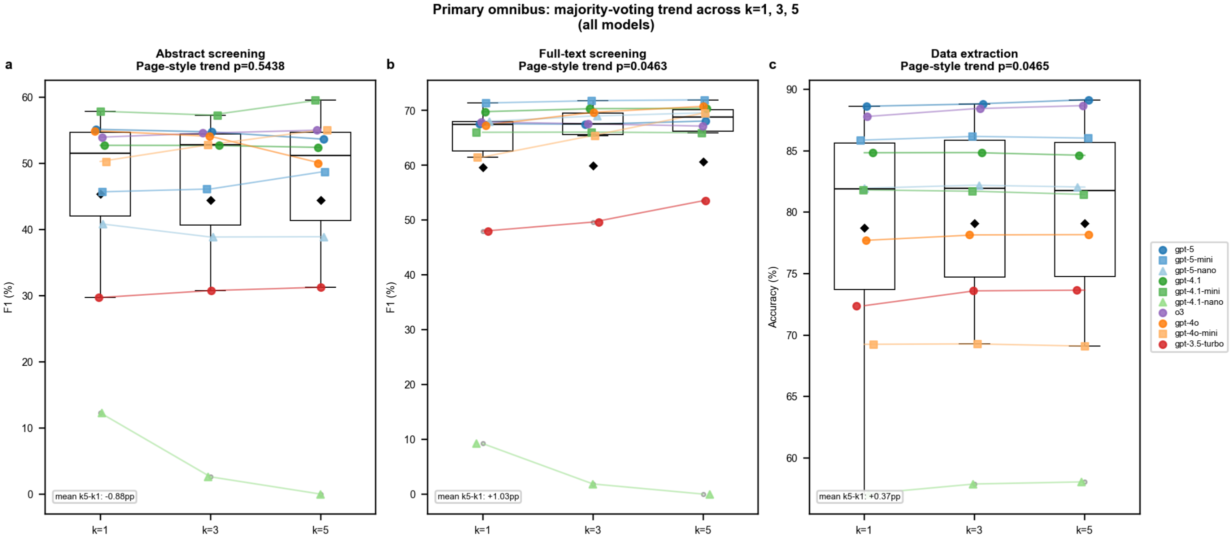

Figure 50: Page-style ordered-trend test, all ten models. Including gpt-4.1-nano shifts the full-text screening p-value from 0.011 to 0.046 and the data-extraction p-value from 0.099 to 0.047, and flips the sign of the abstract-screening mean delta — the only effect of including the recall-zero outlier is to inflate noise rather than reveal additional signal.

**Pairwise sign-flip tests** For each (klow, khigh) pair within each stage we compute the per-model delta in F1 / accuracy and apply an exact sign-flip test to the summed model-level deltas. The 9 resulting tests (3 transitions × 3 stages) are Holm-corrected within each stage. Significance therefore reflects whether the model-level deltas are consistently positive after accounting for their magnitudes, not necessarily a large mean effect at any one model.

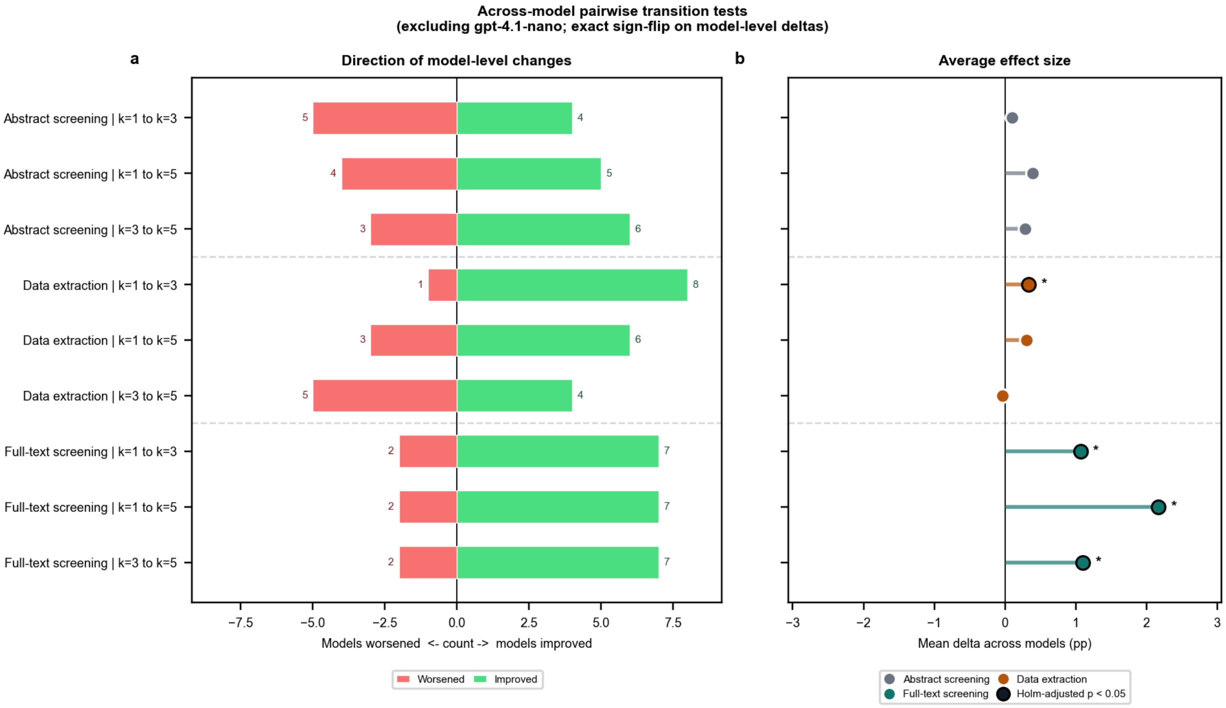

Figure 51: Pairwise sign-flip results, excluding gpt-4.1-nano. Panel a: count of models improved (green) vs worsened (red) at each transition; row labels follow the stage × transition order. Panel b: average effect size across models, with Holm-adjusted significance starred. Full-text screening produces consistent across-model improvement at every transition (all three Holm-adjusted $p = 0.041$); data extraction is significant only at the $k=1 \rightarrow 3$ transition (Holm-adjusted $p = 0.029$); abstract screening shows no consistent directional pattern.

Tabulated:

| Stage | Transition | Models ↑ / ↓ | Mean Δ (pp) | Holm-adjusted p |
| --- | --- | ---: | ---: | ---: |
| Abstract screening | k=1 → k=3 | 4 / 5 | +0.10 | 1.00 |
| Abstract screening | k=1 → k=5 | 5 / 4 | +0.39 | 1.00 |
| Abstract screening | k=3 → k=5 | 6 / 3 | +0.29 | 1.00 |
| Full-text screening | k=1 → k=3 | 7 / 2 | +1.07 | **0.041** |
| Full-text screening | k=1 → k=5 | 7 / 2 | +2.17 | **0.041** |
| Full-text screening | k=3 → k=5 | 7 / 2 | +1.10 | **0.041** |
| Data extraction | k=1 → k=3 | 8 / 1 | +0.33 | **0.029** |
| Data extraction | k=1 → k=5 | 6 / 3 | +0.30 | 0.141 |
| Data extraction | k=3 → k=5 | 4 / 5 | −0.03 | 0.666 |

Two facts to note. First, at data extraction the $k = 1 \rightarrow 3$ transition is statistically significant (8 of 9 models improve), but the $k = 3 \rightarrow 5$ transition is not — the marginal benefit of going from 3 to 5 replicates is essentially zero at this stage. Second, the all-models cohort produces a single significant cell — data extraction $k = 1 \rightarrow 3$ (Holm-adjusted $p = 0.026$) — and pushes every full-text-screening cell back above 0.05 due to the same outlier inflation that affects the omnibus:

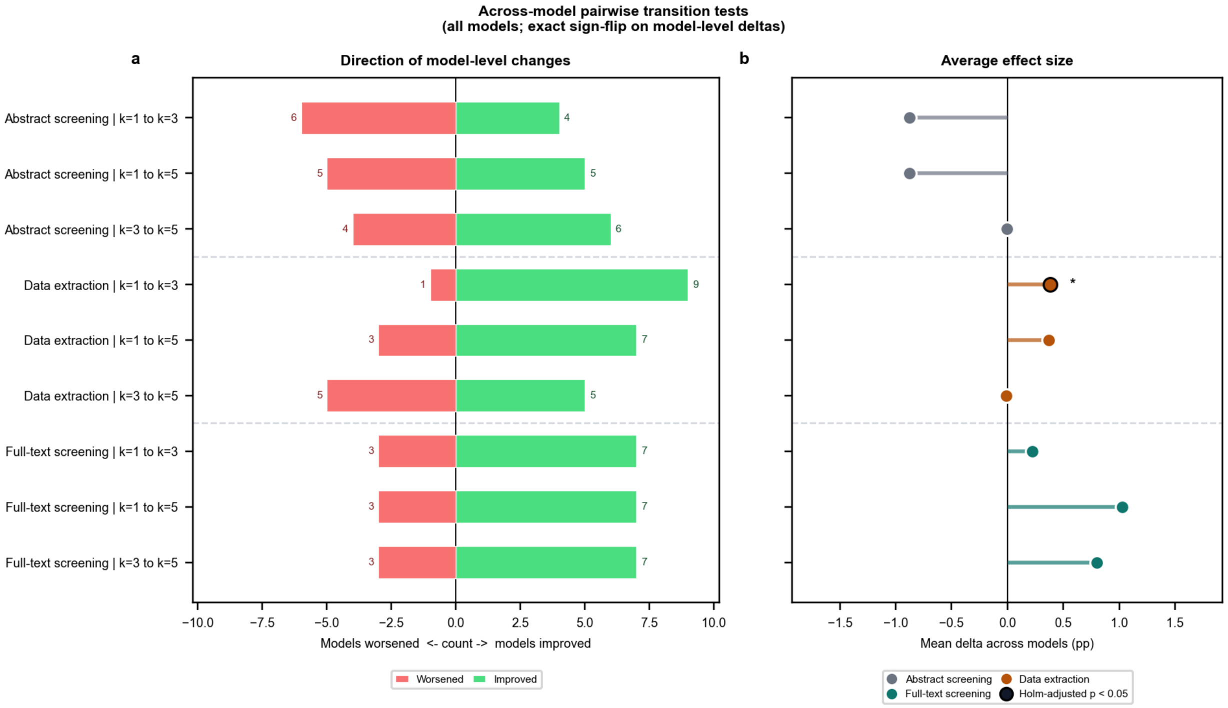

Figure 52: Pairwise sign-flip results, all ten models. Only data extraction k=1→3 survives Holm correction in this cohort; the full-text screening signal that is the headline of the excluding-gpt-4.1-nano cohort drops to non-significance once the recall-zero outlier is included.

**Per-model significance tests** The two screening stages and the data-extraction stage use different per-model tests because the unit of correctness differs:

| Stage | Unit | Test | Pairing |
| --- | --- | --- | --- |
| Abstract screening | Per-paper binary include/exclude | McNemar-style on expected paper-level discordance | Per-(model, paper) |
| Full-text screening | Per-paper binary include/exclude | McNemar-style on expected paper-level discordance | Per-(model, paper) |
| Data extraction | Per-paper × per-field correctness, averaged across the six fields | Wilcoxon signed-rank on per-paper accuracy | Per-(model, paper) |

All per-model tests use Holm correction across the 30 model × transition tests within each stage.

**Data extraction — Wilcoxon signed-rank tests** For each model, the per-paper mean accuracy across the six extraction fields gives one paired (klow, khigh) value per paper; the Wilcoxon test then asks whether the paired distribution of deltas is centered above zero. Four model × transition cells survive Holm correction across the 30 data-extraction tests:

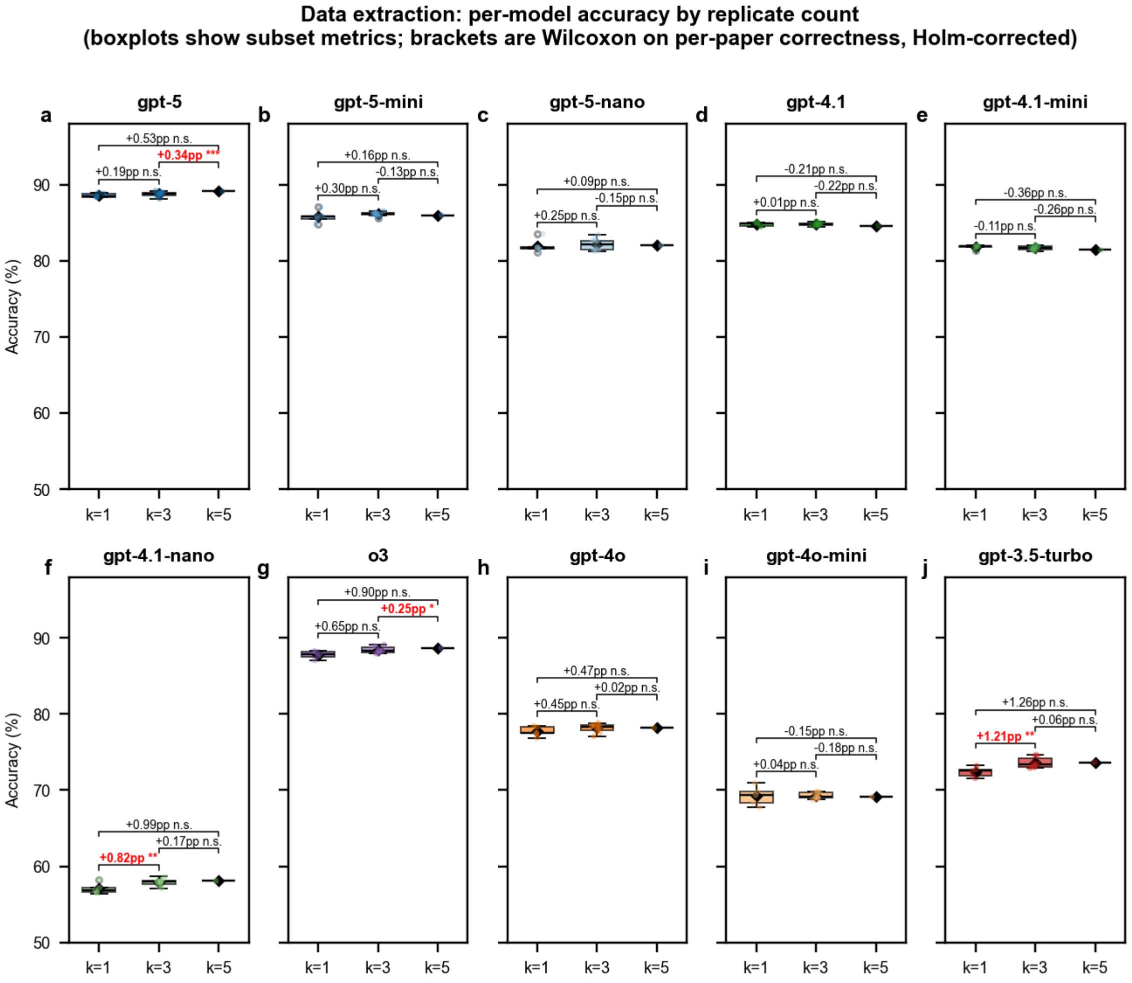

Figure 53: Per-model accuracy by vote size at data extraction. Each panel shows one model's distribution of subset-level accuracy at k=1, k=3, k=5; the brackets carry the per-transition Wilcoxon mean delta and Holm-adjusted significance. Four cells reach Holm-adjusted $p < 0.05$ (highlighted in red): gpt-5 (k=3→5 +0.34 pp ***), o3 (k=3→5 +0.25 pp*** **), gpt-3.5-turbo (k=1→3 +1.21 pp** ), and gpt-4.1-nano (k=1→3 +0.82 pp **). All four significant deltas are positive.

The per-model Wilcoxon table itself is tabulated below for completeness. **Bold** marks the four Holm-corrected significant cells; the test is one-sided with H1: *k*high > *k*low, so cells where the raw delta is negative are guaranteed non-significant.

| Model | k=1 → 3 Δ (pp) | k=1 → 3 padj | k=3 → 5 Δ (pp) | k=3 → 5 padj | k=1 → 5 Δ (pp) | k=1 → 5 padj |
| --- | ---: | ---: | ---: | ---: | ---: | ---: |
| gpt-5 | +0.19 | 1.00 | **+0.34** | **< 0.0001** | +0.53 | 0.99 |
| gpt-5-mini | +0.30 | 1.00 | −0.13 | 1.00 | +0.16 | 1.00 |
| gpt-5-nano | +0.25 | 1.00 | −0.15 | 1.00 | +0.09 | 1.00 |
| gpt-4.1 | +0.01 | 1.00 | −0.22 | 0.47 | −0.21 | 1.00 |
| gpt-4.1-mini | −0.11 | 1.00 | −0.26 | 1.00 | −0.36 | 1.00 |
| gpt-4.1-nano | **+0.82** | **0.0049** | +0.17 | 1.00 | +0.99 | 0.23 |
| o3 | +0.65 | 0.61 | **+0.25** | **0.049** | +0.90 | 0.44 |

| Model | k=1 → 3 Δ (pp) | k=1 → 3 padj | k=3 → 5 Δ (pp) | k=3 → 5 padj | k=1 → 5 Δ (pp) | k=1 → 5 padj |
| --- | ---: | ---: | ---: | ---: | ---: | ---: |
| gpt-4o | +0.45 | 1.00 | +0.02 | 1.00 | +0.47 | 1.00 |
| gpt-4o-mini | +0.04 | 1.00 | −0.18 | 1.00 | −0.15 | 1.00 |
| gpt-3.5-turbo | **+1.21** | **0.0014** | +0.06 | 1.00 | +1.26 | 0.49 |

*Source: processed_data/data_extraction/wilcoxon.csv.*

The corresponding paper-level transition counts (improved / unchanged / worsened, per model per transition) explain why most deltas are small: at data extraction the bulk of papers are unchanged across vote sizes, and improvements are concentrated at the lower-performing models (`gpt-3.5-turbo`, `gpt-4.1-nano`, `gpt-4o`) where there are simply more wrong answers to overturn.

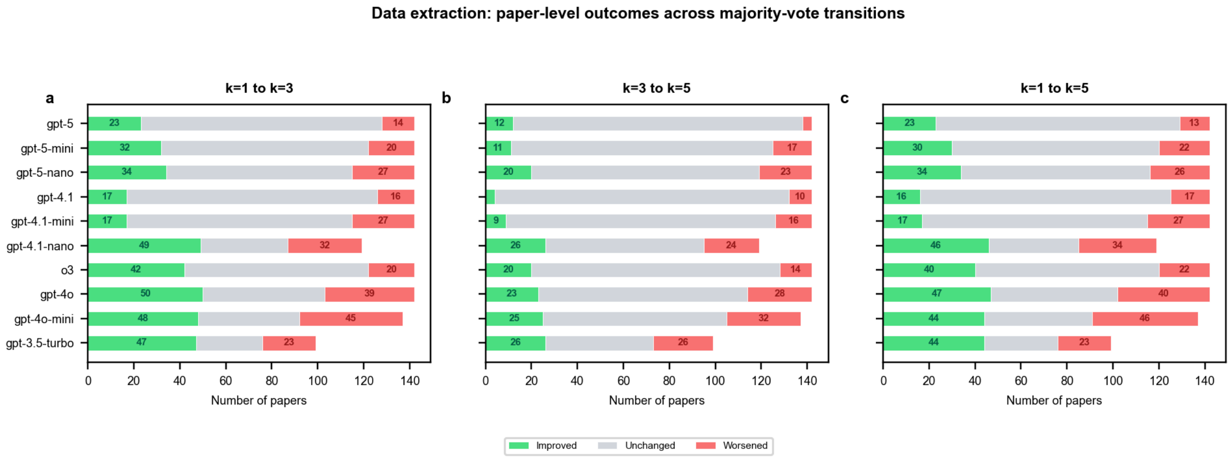

Figure 54: Per-model paper-level transition counts at data extraction. Each panel covers one (k_low, k_high) transition; bars show how many papers’ mean field-correctness improved (green), stayed the same (grey), or worsened (red) as vote size increased. The frontier models (gpt-5, o3, gpt-5-mini, gpt-4.1) show almost entirely unchanged outcomes — they have so few errors at k=1 that voting has little to flip.

A complementary field-level view counts the same transitions at the finer per-(paper, field) granularity. The picture is consistent: weaker models accumulate more corrected items, but they also accumulate proportionally more worsened items, which is why the $k = 3 \rightarrow 5$ transition is essentially zero-sum at this stage.

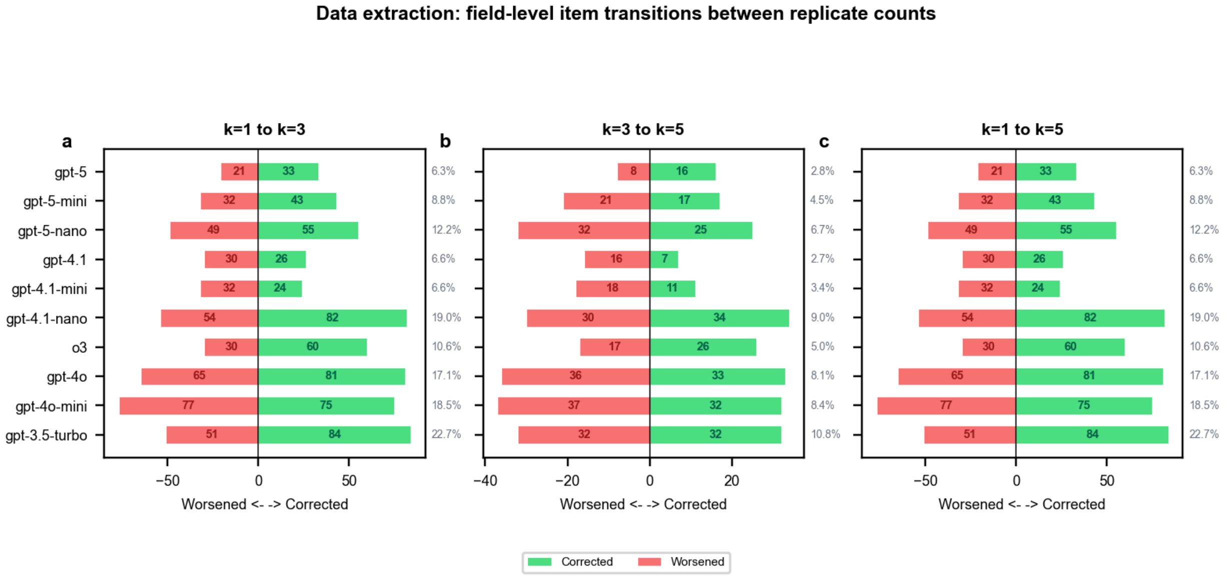

Figure 55: Per-model field-level transition counts at data extraction. Numbers above each bar pair show the total fraction of field-items that changed status in either direction at this transition; gpt-3.5-turbo’s 22.7% at k=1→k=3 is the largest, while the frontier models change fewer than 10% of field-items.

**Screening stages — McNemar-style tests and the power problem** For the two screening stages, paper-level outcomes are binary, so the natural per-model test is McNemar on the discordant-pair contingency table. Because each subset within $k > 1$ averages over multiple replicate selections, we use the *expected* discordance: the sum across subset selections of (C→I, I→C) flip counts divided by the number of selections. A McNemar-style normal approximation is then computed from this expected discordant count and the implied fractions, and Holm-corrected across the 30 model × transition tests within each screening stage.

The headline outcome is that **no model × transition cell at either screening stage reaches Holm-corrected significance**. The compact per-model tables list the observed Δ accuracy (in pp) and the Holm-adjusted two-sided p-value for each (klow, khigh) transition; the underlying expected correct→incorrect and incorrect→correct flip counts are shown in the power-assessment tables below.

**Abstract screening — McNemar-style tests:**

| Model | k=1 → 3 Δ (pp) | k=1 → 3 padj | k=3 → 5 Δ (pp) | k=3 → 5 padj | k=1 → 5 Δ (pp) | k=1 → 5 padj |
| --- | ---: | ---: | ---: | ---: | ---: | ---: |
| gpt-5 | −0.07 | 1.00 | −0.20 | 1.00 | −0.27 | 1.00 |
| gpt-5-mini | −0.13 | 1.00 | +0.40 | 1.00 | +0.27 | 1.00 |
| gpt-5-nano | −0.33 | 1.00 | −0.60 | 1.00 | −0.93 | 1.00 |
| gpt-4.1 | +0.33 | 1.00 | +0.20 | 1.00 | +0.53 | 1.00 |
| gpt-4.1-mini | −0.27 | 1.00 | +0.40 | 1.00 | +0.13 | 1.00 |
| gpt-4.1-nano | +0.53 | 1.00 | 0.00 | 1.00 | +0.53 | 1.00 |
| o3 | +0.33 | 1.00 | +0.20 | 1.00 | +0.53 | 1.00 |
| gpt-4o | 0.00 | 1.00 | −0.80 | 1.00 | −0.80 | 1.00 |
| gpt-4o-mini | +1.07 | 1.00 | +0.40 | 1.00 | +1.47 | 1.00 |
| gpt-3.5-turbo | +1.80 | 1.00 | +0.20 | 1.00 | +2.00 | 1.00 |

*Source: processed_data/abstract_screening/mcnemar.csv.*

**Full-text screening — McNemar-style tests:**

| Model | k=1 → 3 Δ (pp) | k=1 → 3 padj | k=3 → 5 Δ (pp) | k=3 → 5 padj | k=1 → 5 Δ (pp) | k=1 → 5 padj |
| --- | ---: | ---: | ---: | ---: | ---: | ---: |
| gpt-5 | −0.20 | 1.00 | +0.20 | 1.00 | 0.00 | 1.00 |
| gpt-5-mini | +0.47 | 1.00 | +0.20 | 1.00 | +0.67 | 1.00 |
| gpt-5-nano | +0.87 | 1.00 | +0.60 | 1.00 | +1.47 | 1.00 |
| gpt-4.1 | +0.40 | 1.00 | +0.40 | 1.00 | +0.80 | 1.00 |
| gpt-4.1-mini | 0.00 | 1.00 | 0.00 | 1.00 | 0.00 | 1.00 |
| gpt-4.1-nano | −0.53 | 1.00 | 0.00 | 1.00 | −0.53 | 1.00 |
| o3 | −0.40 | 1.00 | −0.40 | 1.00 | −0.80 | 1.00 |
| gpt-4o | +1.67 | 1.00 | +1.00 | 1.00 | +2.67 | 1.00 |
| gpt-4o-mini | +2.07 | 1.00 | +3.80 | 1.00 | +5.87 | 1.00 |
| gpt-3.5-turbo | +2.04 | 1.00 | +0.97 | 1.00 | +3.01 | 1.00 |

*Source: processed_data/full_text_screening/mcnemar.csv.*

The null result is best read as a power problem rather than as positive evidence that majority voting has no effect within any single model. The expected discordant-paper counts are small, the post-hoc power is well below 0.01 for most cells, and the minimum detectable effect (MDE) under a Bonferroni-style alpha typically exceeds the observed Δ accuracy by a factor of 3–10.

**Abstract screening — McNemar power assessment:**

| Model | k=1 → 3 Disc | k=1 → 3 MDE (pp) | k=3 → 5 Disc | k=3 → 5 MDE (pp) | k=1 → 5 Disc | k=1 → 5 MDE (pp) |
| --- | ---: | ---: | ---: | ---: | ---: | ---: |
| gpt-5 | 1.8 | 2.61 | 0.9 | 1.86 | 1.6 | 2.48 |
| gpt-5-mini | 4.0 | 3.89 | 1.8 | 2.63 | 3.6 | 3.71 |
| gpt-5-nano | 4.1 | 3.96 | 1.5 | 2.40 | 3.8 | 3.81 |
| gpt-4.1 | 3.5 | 3.66 | 1.5 | 2.40 | 3.2 | 3.50 |
| gpt-4.1-mini | 6.5 | 5.00 | 3.6 | 3.71 | 5.8 | 4.71 |
| gpt-4.1-nano | 4.1 | 3.97 | 0.6 | 1.52 | 4.0 | 3.91 |
| o3 | 3.1 | 3.45 | 1.5 | 2.40 | 2.8 | 3.27 |
| gpt-4o | 4.8 | 4.27 | 1.8 | 2.63 | 4.4 | 4.10 |
| gpt-4o-mini | 8.5 | 5.71 | 3.6 | 3.71 | 7.8 | 5.47 |
| gpt-3.5-turbo | 11.0 | 6.48 | 3.9 | 3.86 | 10.2 | 6.25 |

*Source: processed_data/abstract_screening/mcnemar_power.csv.*

**Full-text screening — McNemar power assessment:**

| Model | k=1 → 3 Disc | k=1 → 3 MDE (pp) | k=3 → 5 Disc | k=3 → 5 MDE (pp) | k=1 → 5 Disc | k=1 → 5 MDE (pp) |
| --- | ---: | ---: | ---: | ---: | ---: | ---: |
| gpt-5 | 5.7 | 4.69 | 2.7 | 3.22 | 5.2 | 4.46 |
| gpt-5-mini | 5.3 | 4.50 | 1.5 | 2.40 | 5.0 | 4.38 |
| gpt-5-nano | 12.7 | 6.97 | 4.5 | 4.15 | 11.8 | 6.72 |
| gpt-4.1 | 7.8 | 5.47 | 3.0 | 3.39 | 7.2 | 5.25 |
| gpt-4.1-mini | 7.0 | 5.18 | 3.0 | 3.39 | 6.4 | 4.95 |
| gpt-4.1-nano | 5.8 | 4.73 | 1.2 | 2.14 | 5.6 | 4.63 |
| o3 | 5.2 | 4.44 | 1.8 | 2.63 | 4.8 | 4.29 |
| gpt-4o | 18.8 | 8.49 | 8.1 | 5.57 | 17.2 | 8.12 |
| gpt-4o-mini | 36.1 | 11.76 | 16.5 | 7.95 | 32.8 | 11.21 |
| gpt-3.5-turbo | 23.8 | 15.40 | 11.1 | 10.52 | 21.6 | 14.67 |

*Source: processed_data/full_text_screening/mcnemar_power.csv.*

To make the power point quantitatively: the cross-model mean expected discordant counts are roughly **5.1, 4.7, 2.1** papers for (k=1→3, k=1→5, k=3→5) at abstract screening, and roughly **12.8, 11.8, 5.3** papers at full-text screening. Even at the observed model-mean effect sizes the post-hoc power is ≈ 0.005 (abstract screening) and ≈ 0.009 (full-text screening) — i.e. these per-model McNemar tests would fail to detect their own real effect more than 99% of the time.

This is why the cross-model omnibus and sign-flip tests in the previous two subsections **do** detect a full-text screening signal even though no single model passes its own McNemar test: model-level tests pool across the 9 (or 10) models' deltas rather than across the small per-model discordant-pair set, so they are sensitive to consistent across-model direction even when each model individually lacks within-model statistical resolution.

The paper-level transition stacked bars at the two screening stages make this concrete:

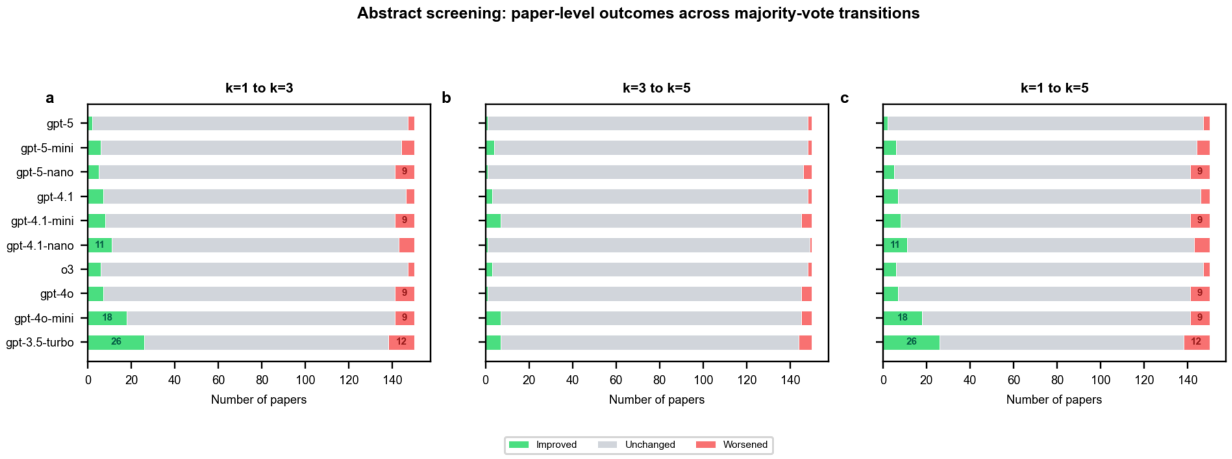

Figure 56: Abstract-screening per-model paper-level transitions across the three vote-size transitions. Most models change fewer than 10 papers per transition out of 150; gpt-3.5-turbo (26 improved, 12 worsened at k=1→3) and gpt-4o-mini (18 / 9) are the largest contributors.

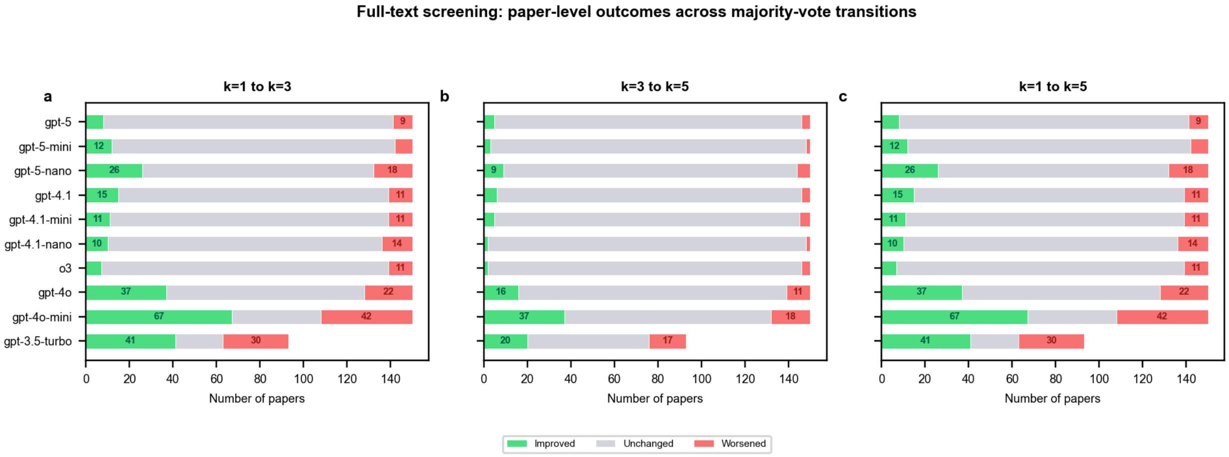

Figure 57: Full-text screening per-model paper-level transitions. The transitions are substantially larger here than at abstract screening — gpt-5-nano and gpt-4o each shift more than 30 papers per transition — which is why this stage is the one where cross-model voting produces a detectable signal.

#### Replicate-vote outcome distributions

The statistical tests above give per-(model, transition) effect sizes and significance. Two complementary descriptive views — one of which appears as Figure 6g in the main text — answer the simpler question: across all items at each stage, how often does the replicate vote change the include/exclude or extraction answer, and how often is the per-replicate answer consistent with the 5-replicate majority? The three figures below give the per-item correctness-vote breakdown (aggregate and by model) and the per-replicate flip breakdown by model.

**Per-item correctness-vote stack** For each (paper, stage) — or (paper, field, stage) at data extraction — the 5 replicates produce some number of correct answers in {0, 1, 2, 3, 4, 5}. Collapsing those into four bins gives the per-item correctness-vote breakdown: *All correct* (5/5), *Majority correct* (3–4/5), *Majority incorrect* (1–2/5), *All incorrect* (0/5). This four-class split is a direct descriptive companion to the sign-flip and McNemar tests above: it shows where the items that can *possibly* be flipped by majority voting sit — the *Majority correct* and *Majority incorrect* bands — and how thick those bands actually are.

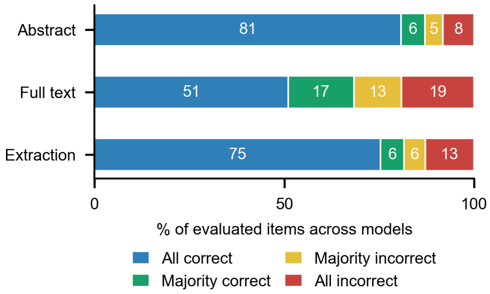

Figure 58: Aggregate per-item correctness-vote stack across the three pipeline stages. Bars sum to 100% of evaluated items at each stage. The *All correct* and *All incorrect* extremes are the items voting cannot move; the *Majority correct* and *Majority incorrect* bands are the items where vote size can flip the answer. The middle bands are visibly narrow at every stage — that is the descriptive analogue of the largely-null statistical test results.

The aggregate is dominated by the All-correct / All-incorrect extremes because at the per-item level most items are unanimous (see the per-item agreement distribution figure further below in §Replicate agreement and error correlation).

The per-model breakdown of the same correctness-vote stack shows that this aggregate pattern holds for every model individually: the *Majority correct* and *Majority incorrect* bands stay narrow across all ten models at all three stages, with no model showing a substantially wider “voting-actionable” band.

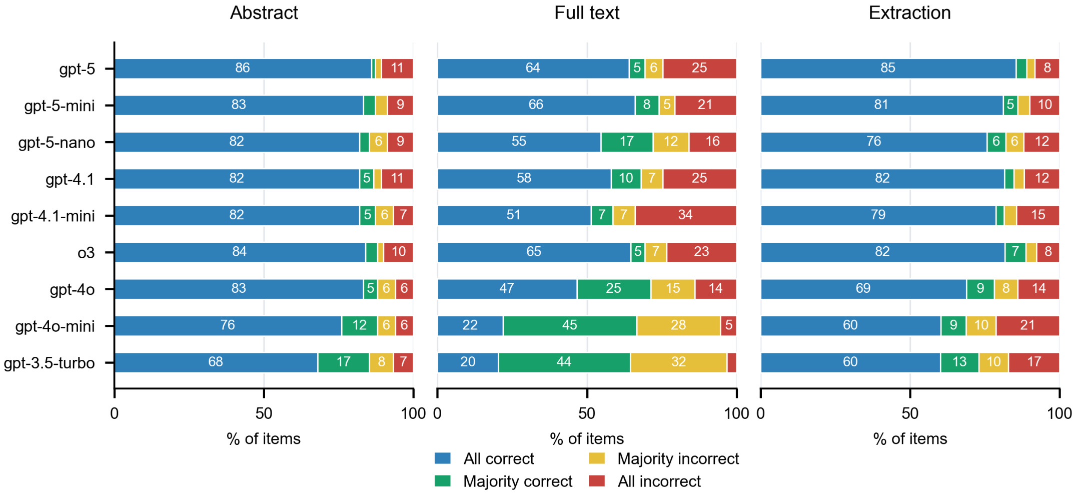

Figure 59: Per-model per-item correctness-vote stack. Rows are the ten models; sub-panels are the three pipeline stages. Within each row the four colours sum to 100% of items evaluated at that stage. gpt-4.1-nano is excluded as elsewhere because its k=1 baseline collapses to recall $\approx 0$ and the four categories degenerate.

**Per-replicate flip stack, by model** The main-text Figure 6g recasts the same outcome data at the per-replicate level rather than the per-item level. For each (paper, replicate) pair we ask: does the individual replicate’s answer agree with the 5-replicate majority for that paper, and is the majority correct? The four resulting classes are *Stayed Correct* (replicate agrees with the majority and both are right), *Turned Correct* (replicate was wrong but the majority is right), *Turned Incorrect* (replicate was right but the majority is wrong), and *Stayed Incorrect* (replicate disagrees from the majority and both are wrong). This view puts the denominator at $5\times$ the per-item count and lets us see how volatile individual replicates are relative to their own consensus.

The per-model breakdown shows the same model-level story as the per-item view: gpt-3.5-turbo and the gpt-4o family at full-text screening exhibit slightly larger *Turned* and *Stayed Incorrect* fractions, but no model is dramatically more or less stable than the rest.

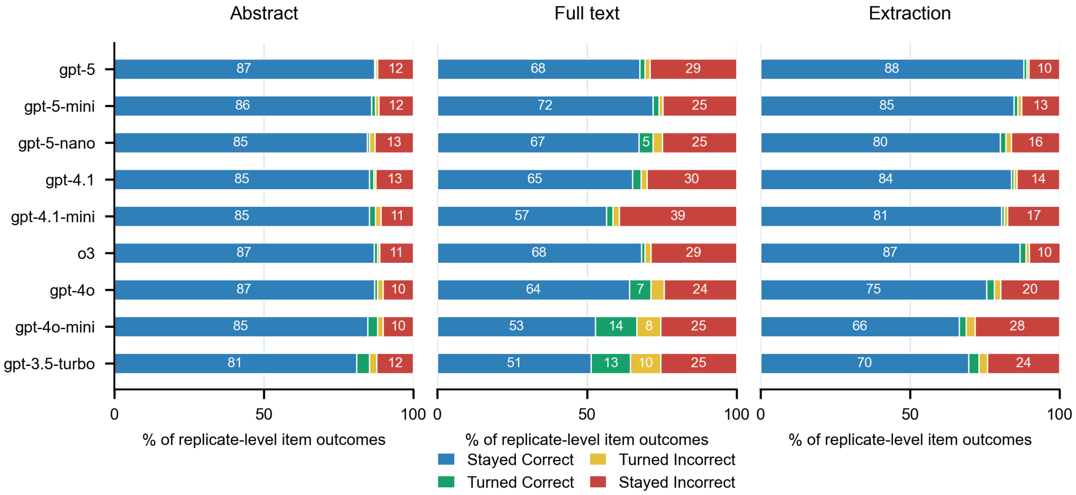

Figure 60: Per-model per-replicate flip stack across the three pipeline stages. Rows are the ten models; sub-panels are the three stages. The four colours mirror Figure 6g; the denominator is (items × 5 replicates) for that stage / model combination.

Both views reinforce the headline result from the statistical tests: voting changes the answer for only a small fraction of items or replicates at any stage, and the magnitude of that change is roughly comparable across the ten models.

#### Replicate agreement and error correlation

The pattern in the statistical tests — modest gain at full-text screening, null elsewhere — is consistent with the underlying structure of the replicate data: replicates agree on the great majority of items, and on the items where they disagree the errors are highly correlated rather than independent. This subsection quantifies both observations and explains why majority voting has limited room to operate.

**Per-item agreement distribution** For each (model, paper) — or (model, paper, field) at data extraction — we tally how many of the 5 replicates produced the *incorrect* answer. The resulting six-bucket histogram (0/5 wrong through 5/5 wrong) summarises both the overall error rate and how much replicate disagreement there is within errors. The two extremes — 0/5 wrong (all replicates correct) and 5/5 wrong (all replicates incorrect) — are the unanimous buckets; the four middle buckets are where voting can change the outcome.

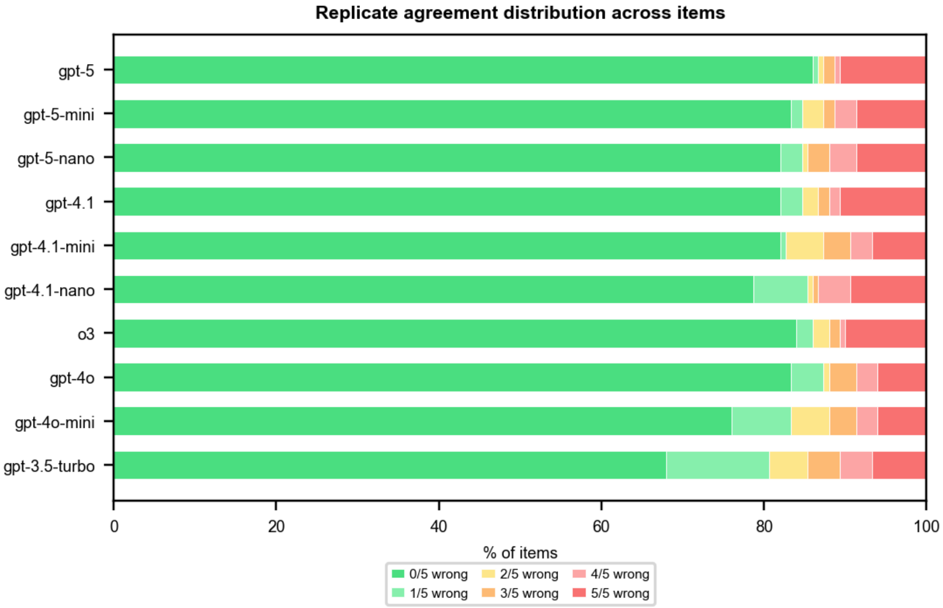

Figure 61: Replicate agreement distribution at abstract screening. Most items (74.7% – 96.7% per model) are unanimously correct (0/5 wrong, dark green); the next-largest bucket is unanimously incorrect (5/5 wrong, dark red). The middle four buckets — where vote size can flip the paper-level answer — are uniformly small.

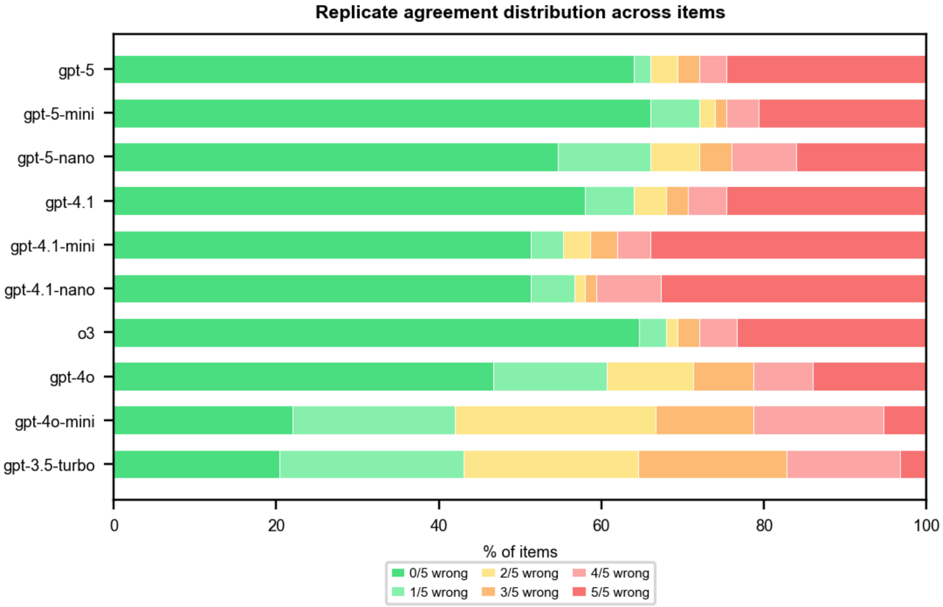

Figure 62: Replicate agreement distribution at full-text screening. The unanimous-correct bucket is substantially smaller here than at abstract screening — only 27% – 89% per model — and the middle four buckets are correspondingly larger. This is the structural reason that vote size matters at this stage in particular.

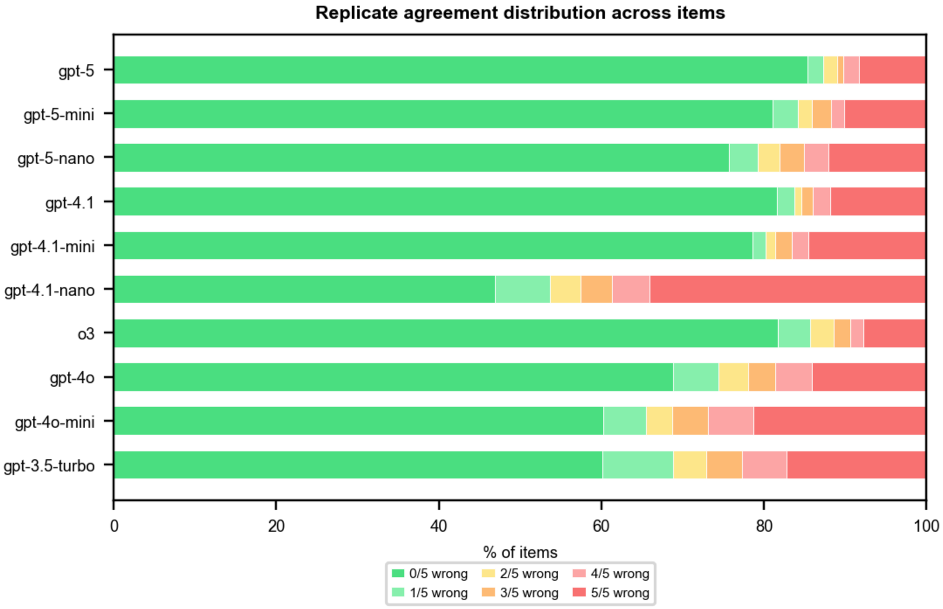

Figure 63: Replicate agreement distribution at data extraction. Per-(paper, field) outcomes; most items are again unanimously correct, but the disagreement buckets cover a wider range across models than at abstract screening.

At abstract screening, on average **88.9% of paper-level outcomes show perfect 5/5 agreement** across models (range 74.7% – 96.7%). At data extraction, **87.1% of paper × field outcomes** show perfect 5/5 agreement (range 77.3% – 93.7%). At full-text screening agreement is materially lower at **69.8%** (range 23.7% – 88.7%) — the same stage that yields the only significant cross-model omnibus result. Higher disagreement means more papers in the middle four buckets, which is exactly where vote size has room to change the outcome.

**Conditional error probability vs baseline** If replicate errors were independent (in which case voting would be maximally effective), then `P(replicate j wrong | replicate i wrong)` should equal the baseline error rate, and the gap between the two bars would be zero. The observed gap measures error correlation directly. Across every stage and every model the conditional probability is far above the baseline, in most cases by 60+ percentage points:

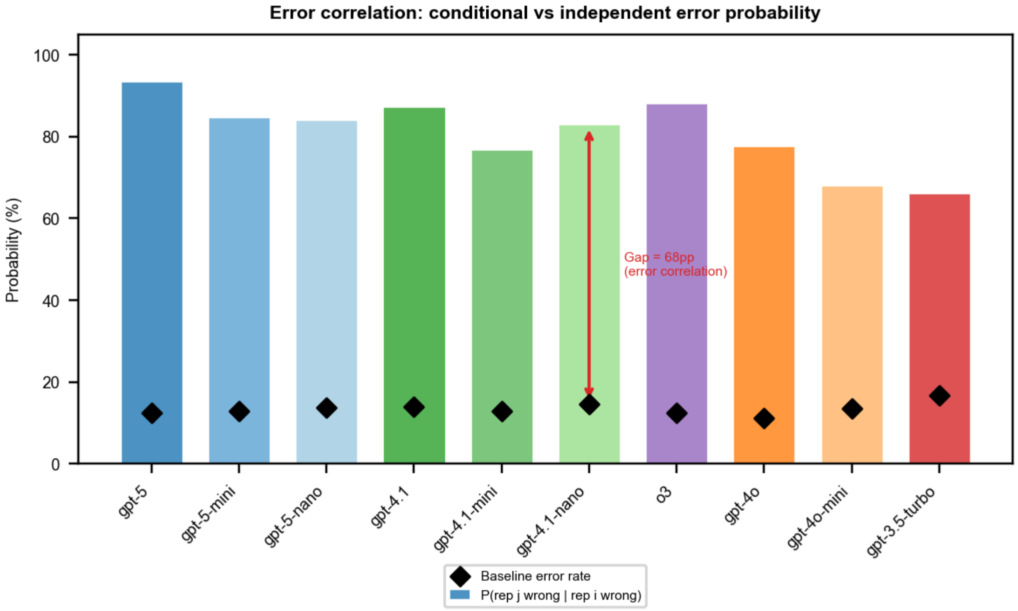

Figure 64: Abstract-screening conditional error probability vs baseline error rate. Coloured bars: P(rep j wrong | rep i wrong); black diamonds: baseline error rate. The cross-model mean gap is ~68 pp (the highlighted gpt-4.1-nano pair). If replicates were independent draws the conditional probability would sit at the diamonds; instead it sits far above them.

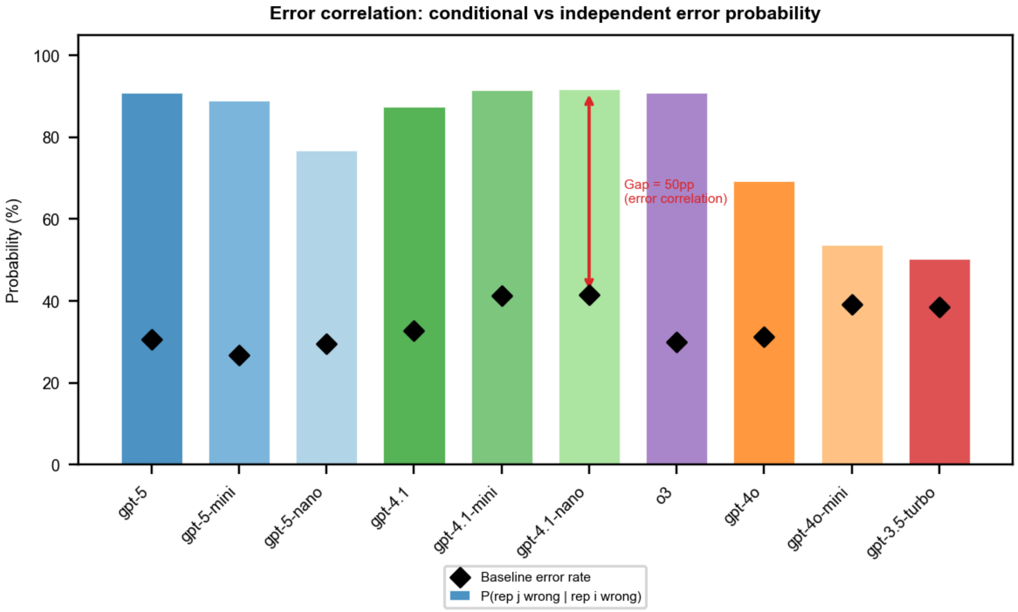

Figure 65: Full-text screening conditional error probability vs baseline error rate. The cross-model mean conditional error is ~79% against a ~33% baseline — a smaller gap than at abstract screening (because baseline errors are higher), but still far from independence.

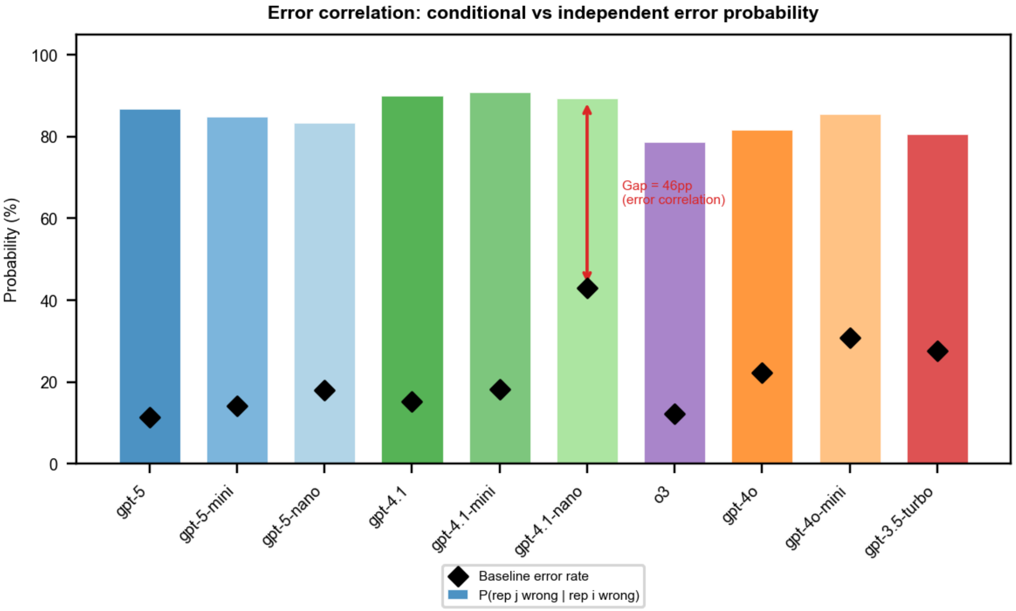

Figure 66: Data-extraction conditional error probability vs baseline error rate. Per-field level. The cross-model mean conditional error is ~85% against a ~21% baseline.

Cross-model means: `P(rep j wrong | rep i wrong)` = **80.9%** (abstract screening), **79.1%** (full-text screening), **85.1%** (data extraction). All three values are roughly 4× to 6× the per-model baseline error rate. In the independent-error limit the gap would be zero; the realised gap is what bounds the achievable benefit of majority voting from above.

**Pairwise error correlation** A complementary view of the same phenomenon: for each pair of replicates we compute the binary error-error correlation across items, then average across pairs to get a per-model summary. Values of zero indicate independent errors (best case for voting); values near one indicate replicate errors are essentially the same items (worst case for voting).

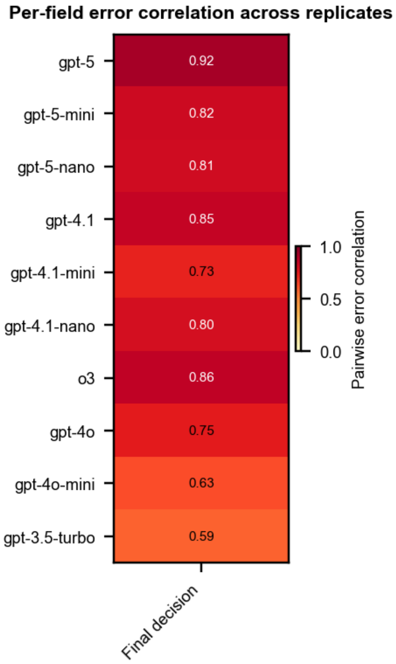

Figure 67: Per-field error correlation across replicates at abstract screening. The “Final decision” column shows the binary include/exclude correlation between replicate pairs; values cluster around 0.78, far above the zero-correlation independent-error baseline.

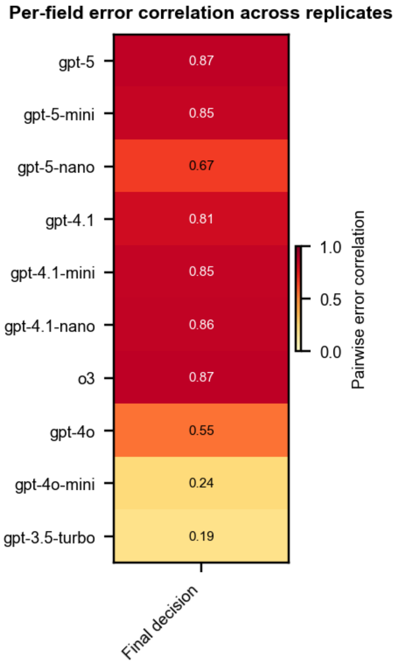

Figure 68: Per-field error correlation across replicates at full-text screening. Values cluster around 0.65 — the lowest of the three stages, which is consistent with full-text screening being the one stage where voting produces a detectable cross-model benefit.

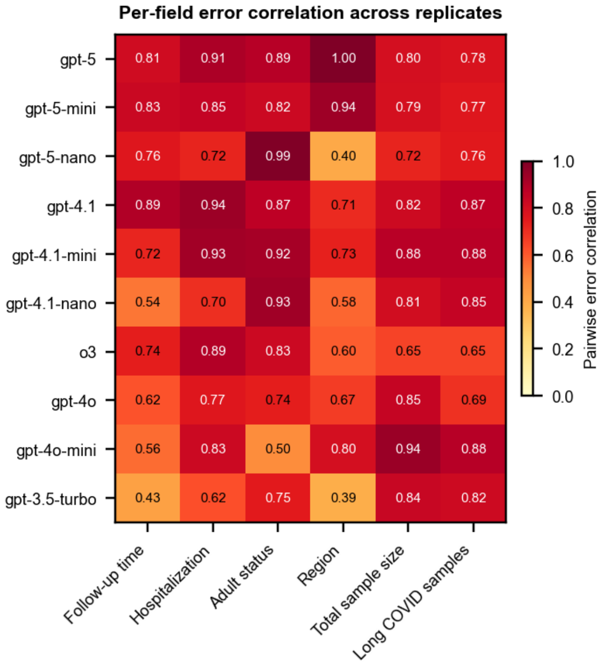

Figure 69: Per-field error correlation across replicates at data extraction. Each row is one model, each column one extracted field. Region — the easiest field — has the highest correlation across most models, while hospitalization_status and follow_up_time are mildly lower-correlated.

Cross-model mean pairwise error correlation: **0.78** (abstract screening), **0.65** (full-text screening), **0.81** (data extraction). The ordering of stages by mean correlation is inverse to their ordering by replicate-vote benefit — the stage with the lowest correlation (full-text screening) is the one where vote size produces a statistically significant gain, while the two high-correlation stages (abstract screening, data extraction) produce only marginal or near-null gains.

**Why this matters for the per-model tests** The combination of high replicate agreement and correlated errors implies that the expected discordant-paper count per model × vote transition is small (most papers are either consistently correct across vote sizes, so they show no flip, or consistently wrong, so the flip is rare). This is the direct cause of the McNemar underpower at the screening stages documented in the previous subsection — and the reason the cross-model tests at full-text screening can detect a signal that no individual model's McNemar detects.

**Caveats**

- **`gpt-3.5-turbo` at full-text screening covers 93 of 150 papers** because the full-text body of the remaining 57 papers exceeds its 16,385-token context window. All `gpt-3.5-turbo` rows in the full-text screening tables and figures of this section reflect this smaller-N substrate. The conclusion (full-text screening is the stage where voting helps) is unaffected, but `gpt-3.5-turbo`'s individual full-text numbers should be read as estimates over the easier (shorter-paper) subset of the corpus.
- **`gpt-4.1-nano` is the headline exclusion** for cross-model tests because its full-text screening trajectory collapses to a near-empty inclusion baseline (F1 ≈ 0 at every vote size), inflating cross-model variance. We retain it in the per-model tables and the agreement/error-correlation diagnostics, where the within-model structure is the unit of interest and the outlier's noise is contained to its own row.
- **Data-extraction duplicate replicate rows.** One data-extraction paper produced duplicated rows for the same replicate in the raw outputs. Before analysis, rows are collapsed to one answer per (model, paper, replicate) by taking the majority value within each extracted field, with deterministic tie-breaking. The affected rows are confined to a single paper within each model's data-extraction output.

### S3. Correctness signals

#### S3.1 Ensemble consensus

##### Setup

The main text introduces ensemble consensus as the first correctness signal: when distinct LLMs in the 10-model ensemble independently agree on an answer, that agreement should mark the item as more likely correct, and conversely disagreement should mark it as more likely wrong. This supplement documents the per-model AUROC values plotted in the main text, presents per-model ROC curves we left out of the main figure, characterises the practical review-effort implications of the signal, and explains the U-shaped accuracy curves seen for GPT-3.5-turbo and GPT-4.1-nano at full-text screening via the dissent heatmap.

**All 10 models — including GPT-4.1-nano** Unlike the ensemble-voting analysis in S2.1, which excluded GPT-4.1-nano as a structurally broken voter, this section includes all 10 models. The two questions are different: voting needs each member to contribute as a peer, whereas the consensus-as-signal question is “what does ensemble disagreement tell us about per-item correctness?” — and the contribution of weak models like GPT-4.1-nano and GPT-3.5-turbo to that signal is itself part of the story (see the dissent-heatmap section below).

**Pairwise agreement** For screening, where each model’s prediction is binary, pairwise agreement on a paper is the fraction of model pairs that agree on the include/exclude call — equivalent to a quadratic function of the vote-split count, with discrete levels at 100:0, 90:10, 80:20, 70:30, 60:40, and 50:50. For data extraction, where each (paper, field) call is a categorical or numeric value, pairwise agreement is computed per (paper, field) on exact-value matches and binned into the discrete levels used by the family plot below.

##### Per-family accuracy vs ensemble agreement

The $3 \times 5$ family plot from main-text Fig. 7c, re-shown here at full size, plots per-paper accuracy as a function of pairwise agreement, grouped by model family. Per-paper accuracy here is the per-(paper, field) mean for data extraction:

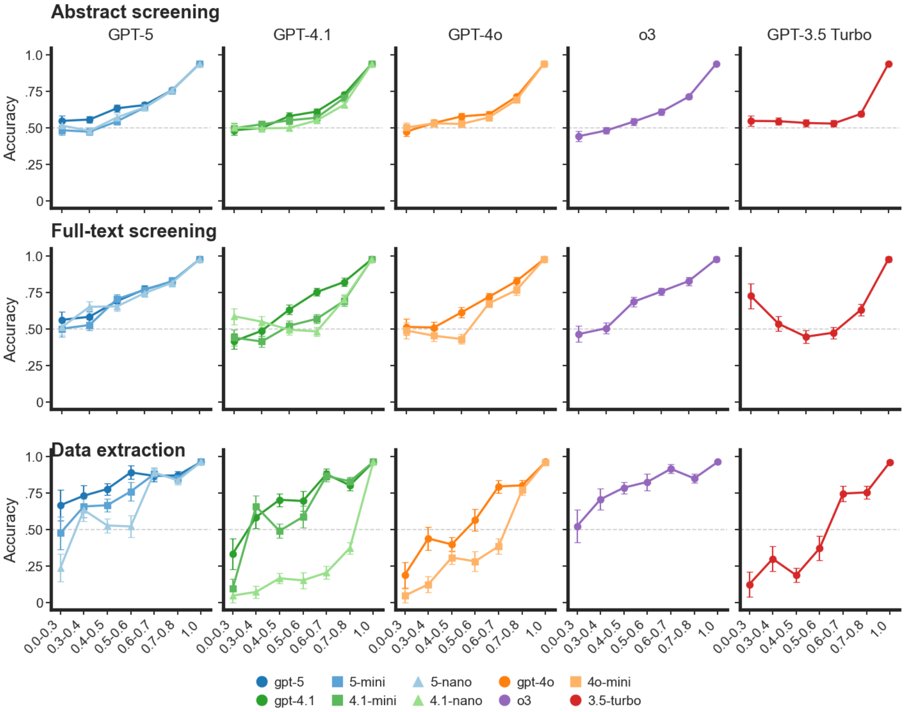

Figure 70: Per-family accuracy vs ensemble agreement. Each row is a pipeline stage (abstract screening, full-text screening, data extraction); each column is a model family (GPT-3.5 / GPT-4o / GPT-4.1 / GPT-5 / o3). Within each family panel, one curve per family member. At abstract screening and data extraction the curves are smooth and monotonic; at full-text screening GPT-3.5-turbo and GPT-4.1-nano show a clear non-monotonic dip from 50:50 to 90:10 (explained by the dissent heatmap below).

The dominant pattern is monotonic at all three stages: per-model accuracy rises as the ensemble's pairwise agreement increases. The exceptions, both confined to full-text screening, are the GPT-3.5-turbo and GPT-4.1-nano curves — explained immediately below by the dissent heatmap.

##### Why the U-shape at full-text? Dissent heatmap

For most models, the per-model accuracy curve rises monotonically from 50:50 splits to 100:0 splits, because at high agreement the model is on the (mostly correct) majority side. The full-text-screening family plot above shows two exceptions: GPT-3.5-turbo and GPT-4.1-nano dip between 50:50 and 90:10, in some cases ending up *lower* than at 50:50. The dissent heatmap explains why:

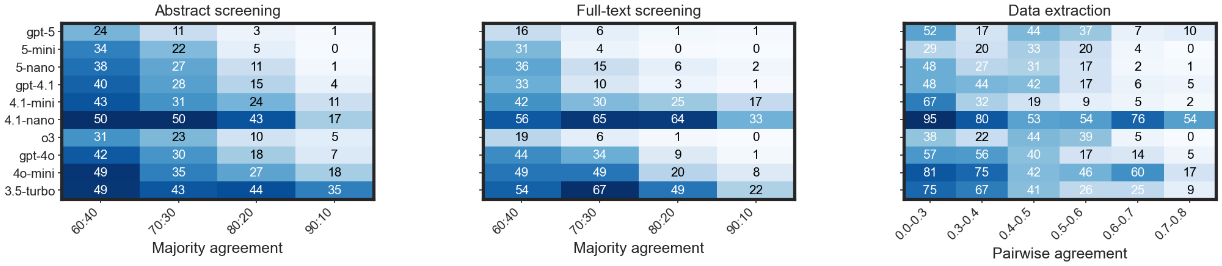

Figure 71: Dissent heatmap: per-model dissent rate (% of items at each ensemble agreement level where this model is the minority voter) for each stage. GPT-3.5-turbo and GPT-4.1-nano are the most common minority voters at full-text screening — and when they dissent, the minority side is usually wrong. So at vote splits like 90:10 their per-model accuracy includes a disproportionate share of their own wrong dissents, which pulls the curve down. At higher agreement (100:0) they're back on the majority side, recovering their accuracy.

The same dissent pattern is present but less pronounced at abstract screening (where the overall accuracy curve is steeper), and at data extraction the binning over continuous pairwise agreement smooths the effect out.

##### Per-model ROC of pairwise agreement -> correctness

To quantify the strength of the consensus signal per model, we treat pairwise agreement as a continuous predictor of each model's per-item correctness and compute the ROC curve and AUC. Each figure below shows 10 panels (one per model) for one pipeline stage:

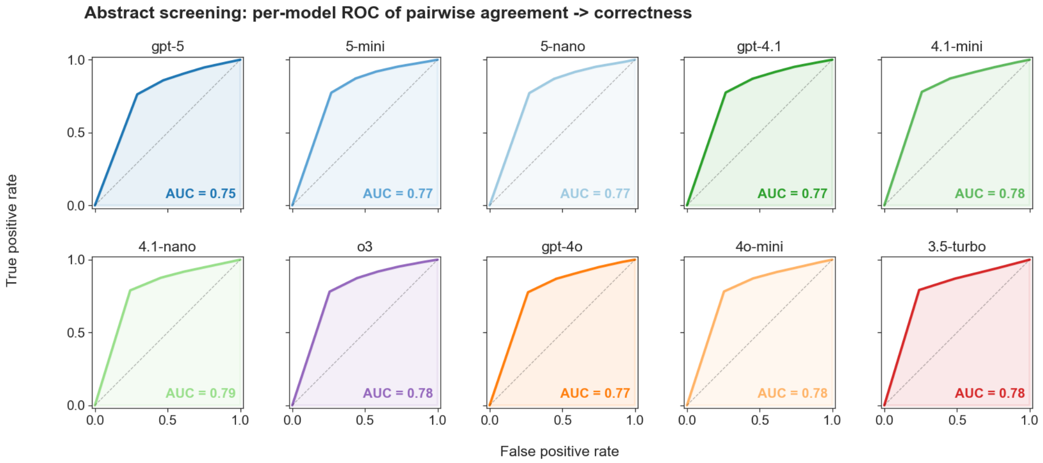

Figure 72: Per-model ROC at abstract screening. Each panel is one model; pairwise agreement is the score, model correctness is the binary label. AUC annotated in the lower-right of each panel. AUC values are tightly clustered (0.75-0.79), reflecting the smooth, monotonic per-family curves at this stage.

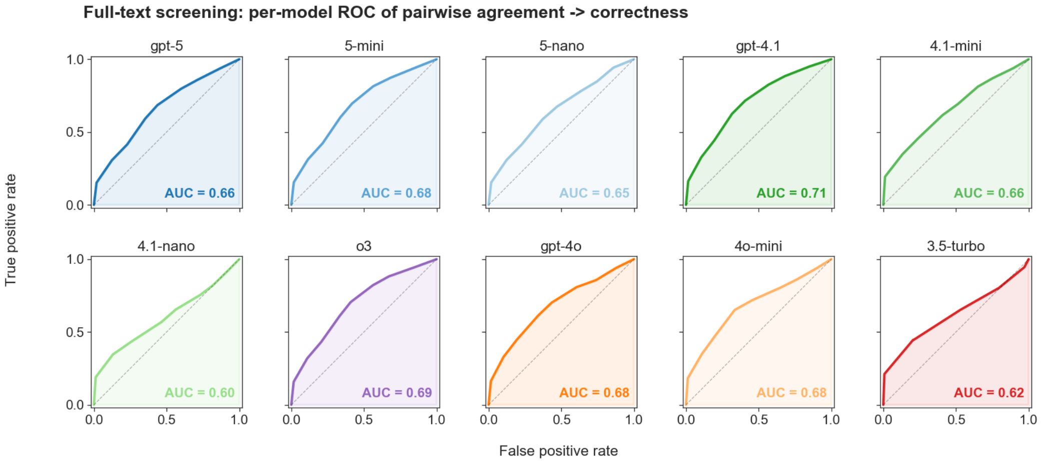

Figure 73: Per-model ROC at full-text screening. AUCs are lower and substantially more variable (0.60-0.71). The two weakest models, GPT-3.5-turbo (0.62) and GPT-4.1-nano (0.60), produce the lowest AUCs — consistent with their non-monotonic accuracy-vs-agreement curves and the dissent pattern above.

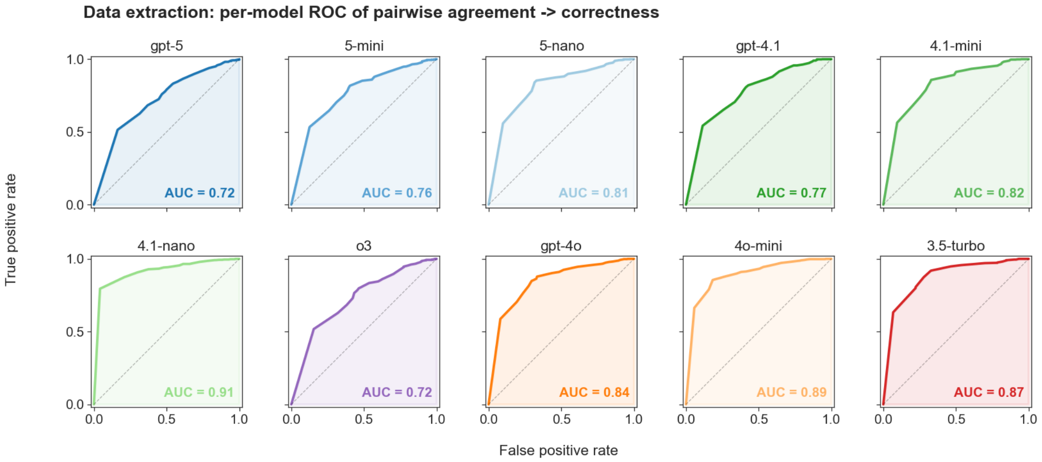

Figure 74: Per-model ROC at data extraction. AUCs span the widest range (0.72-0.91). Counter-intuitively, the *lowest-accuracy* models (GPT-4.1-nano 0.91, GPT-4o-mini 0.89, GPT-3.5-turbo 0.87) produce the *strongest* consensus signal here, while the highest-accuracy GPT-5 and o3 produce the weakest (0.72 each). This is the data-extraction ceiling effect: a model with few errors offers fewer correct-vs-incorrect items to discriminate, so any predictor of its correctness has less to discriminate over.

##### AUC + 90 % error-recall review effort summary

The two tables below split the per-(model, stage) summary in two: AUC of pairwise agreement as a predictor of per-item correctness, and the fraction of items a human reviewer would need to inspect (in ascending order of ensemble agreement) to catch 90 % of that model's errors. The “aggregate” row uses majority-vote correctness as the label (i.e. is the ensemble itself correct?) and is the row that determines the “all-models” ROC the manuscript reports. All AUC values use pairwise agreement as a continuous predictor.

| Model | Abstract | Full text | Data extr. |
|---|---:|---:|---:|
| GPT-5 | 0.75 | 0.66 | 0.72 |
| GPT-5-mini | 0.77 | 0.68 | 0.76 |
| GPT-5-nano | 0.77 | 0.65 | 0.81 |
| GPT-4.1 | 0.77 | 0.71 | 0.77 |
| GPT-4.1-mini | 0.78 | 0.66 | 0.82 |
| GPT-4.1-nano | 0.79 | 0.60 | 0.91 |
| o3 | 0.78 | 0.69 | 0.72 |
| GPT-4o | 0.77 | 0.68 | 0.84 |
| GPT-4o-mini | 0.78 | 0.69 | 0.89 |
| GPT-3.5-turbo | 0.78 | 0.62 | 0.87 |
| **aggregate** | **0.78** | **0.69** | **0.82** |

*Table: AUC of pairwise agreement -> per-item correctness.*

| Model | Abstract | Full text | Data extr. |
|---|---:|---:|---:|
| GPT-5 | 76 % | 76 % | 84 % |
| GPT-5-mini | 75 % | 76 % | 72 % |
| GPT-5-nano | 75 % | 76 % | 51 % |
| GPT-4.1 | 75 % | 75 % | 62 % |
| GPT-4.1-mini | 74 % | 77 % | 51 % |
| GPT-4.1-nano | 73 % | 78 % | 48 % |
| o3 | 74 % | 75 % | 84 % |
| GPT-4o | 74 % | 75 % | 50 % |
| GPT-4o-mini | 73 % | 76 % | 47 % |
| GPT-3.5-turbo | 73 % | 76 % | 47 % |
| **aggregate** | **74 %** | **76 %** | **59 %** |

*Table: 90 %-error-recall review effort — fraction of items reviewed (in ascending agreement order) to catch 90 % of each model's errors.*

The mean per-model 90 %-recall review effort is **74.1 %** at abstract screening, **76.1 %** at full-text screening, **59.7 %** at data extraction.

Source: `processed_data/auc_review_effort_summary.csv` (generated by `processing/auc_review_effort` [illegible]

**Coverage of per-(model, stage) items** The tables above implicitly assume each model is evaluated on the same items, but three models cover fewer items than the rest at one or more stages:

- **GPT-3.5-turbo** at full-text screening (647 / 1,010) and data extraction (606 / 852) is the only model affected by a context-window shortfall: the 16,385-token limit is exceeded on the longer papers. Same root cause as documented in S1.2. At data extraction the 41 failed papers each contribute 6 fields, hence 246 missing (paper, field) items.
- **GPT-4o-mini** at data extraction (840 / 852) drops 2 papers (12 items) where the structured-output schema validation rejected the response after exhausted retries on every replicate. The small failure count reflects that the all-replicate aggregation accepts a paper as soon as any single replicate parses successfully.

Note: under the previous single-replicate-aggregation logic, GPT-4.1-nano also dropped 12 papers (72 items) at data extraction; under the updated all-replicate aggregation it now covers all 852 items because at least one of its five replicates parsed successfully for every paper.

The missing items affect the n a particular model contributes to its own ROC calculation but do not change the ensemble-level pairwise agreement, which is computed per-item across the set of models that *did* respond for that item.

##### Robustness

**Data-extraction binning.** Data-extraction pairwise agreement is continuous over (paper, field) items rather than discrete vote-split levels. We bin it into the same labelled buckets used by the family plot (`processing/constants.py: DATA_EXTRACTION_PUB_BINS`). The choice of bin edges affects the *display* of the family plot but not the AUC computation, which uses pairwise agreement as a continuous predictor.

**Caching.** Data-extraction per-(paper, field) pairwise agreement is cached in `processed_data/data_extraction_consist`[illegible] rather than recomputed on each plot run. Abstract and full-text screening are recomputed each time from the canonical `runs/abstract_screening/<model>/results.csv` and `runs/full_text_screening/<model>/resul`[illegible] The family-plot wrapper (`publication_figure/scripts/pairwise_agreement_families.py`) caches the binned summary data to a pickle for fast main-text regeneration; the supplement ROC + summary scripts recompute from raw model outputs each time.

#### S3.2 Replicate consensus

##### Overview

The main text reports headline AUROCs (0.65 / 0.56 / 0.68) for replicate consensus as a correctness signal and notes that the signal is limited by the binary screening outcome admitting only three consensus states (3:2, 4:1, 5:0). This section expands those results: per-stage bucket distributions and per-bucket accuracy, per-model AUROC summaries, ROC envelopes, and per-model review-effort curves. The replicate runs feeding this analysis are the same ones documented in the Methodology section of S2.2; the agreement-distribution diagnostics in S2.2 (replicate voting) explain *why* the 5/5-unanimous bucket dominates the mass at every stage.

##### Methodology

**Score definition** The replicate-consensus score is the within-model agreement among the 5 replicates for a given item, where “item” depends on the stage:

| Stage | Item | Score |
| --- | --- | --- |
| Abstract screening | Paper | Number of replicates voting “Include” (one of 0–5), folded to vote-split (3:2, 4:1, all agree) |
| Full-text screening | Paper | Same as abstract screening |
| Data extraction | Paper × field | Replicate-pairwise agreement (0.0 to 1.0) over the 10 (5 choose 2) replicate pairs, mapped to a partition label (1v1v1v1v1, 2v1v1v1, …, 5 (all agree)) |

For screening, the relevant resolution is the vote-split: 3:2, 4:1, or 5:0 (unanimous). A tie is impossible when all five replicates are parseable. A vanishingly small 2:2 bucket appears at full-text screening when only four responses are parseable for an item; it is excluded from the screening plots (it covers $< 0.1\%$ of items). For data extraction the natural score is per-field categorical agreement, which produces seven non-empty partition states across the 5 replicates.

The score is then evaluated as a predictor of correctness via:

- **Per-bucket accuracy curves** (Figs. 1–3 below): for each consensus level, the fraction of items in that bucket whose majority-vote answer matches the human ground truth.
- **Per-model and pooled ROC** (Fig. 4): treating the consensus score as a continuous predictor and the majority-vote correctness as the binary label, with bootstrap-resampled 95 % confidence intervals (2,000 stratified resamples within each (model, ground-truth label) cell).
- **Per-model review-effort curves** (Fig. 5): the operational interpretation, plotting the fraction of errors caught against the fraction of items reviewed when items are inspected in order of ascending consensus.

**Why we evaluate against the majority-vote answer** At screening the correctness target could be defined two ways: at the individual-replicate level (one row per replicate × paper), or at the paper level (one row per paper, with the majority vote as the prediction). We use the paper-level framing throughout this section because the replicate-level framing mechanically ties the score to the outcome:

- A `3:2` paper *necessarily* contributes either (3 correct, 2 incorrect) replicates or (2 correct, 3 incorrect) replicates — i.e. for every `3:2` paper at least two replicates are wrong by arithmetic.
- A `4:1` paper *necessarily* contributes (4, 1) or (1, 4).

Under that framing, agreement-vs-accuracy partly reflects the arithmetic of the vote split itself rather than only the predictive value of disagreement. The operational question we actually care about is: *if we use the majority-vote screening decision for a paper, does inter-replicate disagreement predict whether that paper-level answer is likely to be wrong?* That question requires one row per (model, paper), with `score = inter-replicate agreement` and `correct = majority-vote answer matches ground truth`.

Data extraction is unchanged because the natural unit there is the field-level item × replicate set, which does not collapse the same way.

##### S3.2.1 Abstract screening

At abstract screening the binary outcome and 5 replicates yield only three populated consensus states: `3v2`, `4v1`, and `5 (all agree)`.

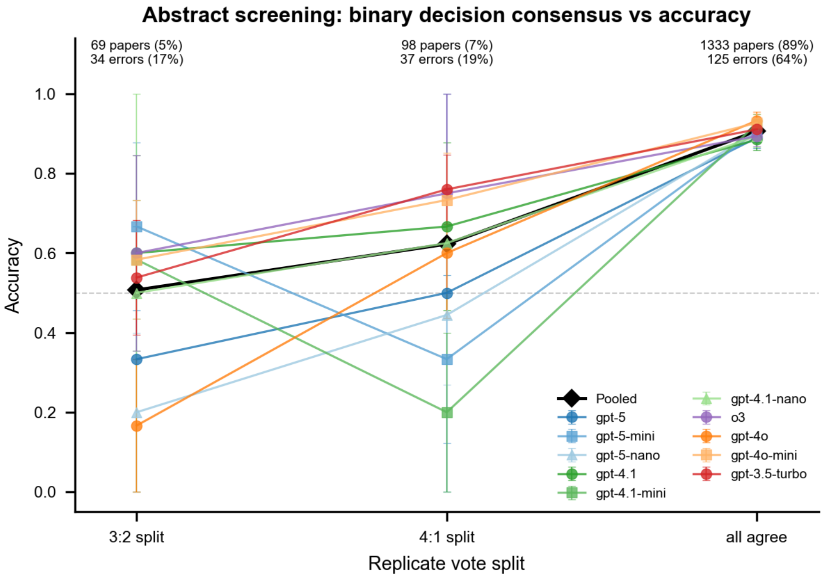

Figure 75: Per-bucket accuracy across replicate vote splits at abstract screening. Each line is one model; the bold black line is the model-pooled curve. The annotation above each bucket gives the bucket's paper count and the count of papers in that bucket whose majority-vote answer disagrees with the human ground truth, both as absolute numbers and as a percentage of the total.

The headline distribution and per-bucket accuracy are:

| Bucket | Papers | % of papers | Errors | % of errors | Accuracy |
| --- | ---: | ---: | ---: | ---: | ---: |
| 3:2 split | 69 | 4.6 % | 34 | 17.3 % | 50.7 % |
| 4:1 split | 98 | 6.5 % | 37 | 18.9 % | 62.2 % |
| All agree | 1,333 | 88.9 % | 125 | 63.8 % | 90.6 % |

| Bucket | Papers | % of papers | Errors | % of errors | Accuracy |
|:---|---:|---:|---:|---:|---:|
| **Total** | **1,500** | 100 % | **196** | 100 % | 86.9 % |

(Counts are pooled across the 10 models — 150 papers per model × 10 models. “% of errors” is share of the 196 total majority-vote errors in each bucket.)

This is the cleanest statement of the enrichment signal at this stage. The two non-unanimous buckets together comprise only 167 papers (**11.1 %** of all items) but contain 71 of 196 total errors (**36.2 %**). A human reviewer who manually inspected only those non-unanimous papers would therefore review 11 % of items and catch 36 % of the screening errors — meaningful triage compared to random sampling, but bounded above by what the 3-state resolution can offer.

The bounded character of the signal also shows up in the pooled AUROC, computed by ranking items by consensus level and treating the binary majority-vote-correctness as the label: **0.646** (95 % CI **0.600–0.699**). Capturing 90 % of all errors still requires reviewing **86.1 %** of papers, because the 5/5-unanimous bucket — where 90 % of items already sit — itself contains 64 % of the remaining error mass.

Per-model AUROC values cluster tightly around the pooled estimate and are summarised together with full-text screening and data extraction in the cross-stage table below.

##### S3.2.2 Full-text screening

Full-text screening has the same three-state resolution but a much flatter per-bucket accuracy curve — the signal is weaker here than at either of the other two stages.

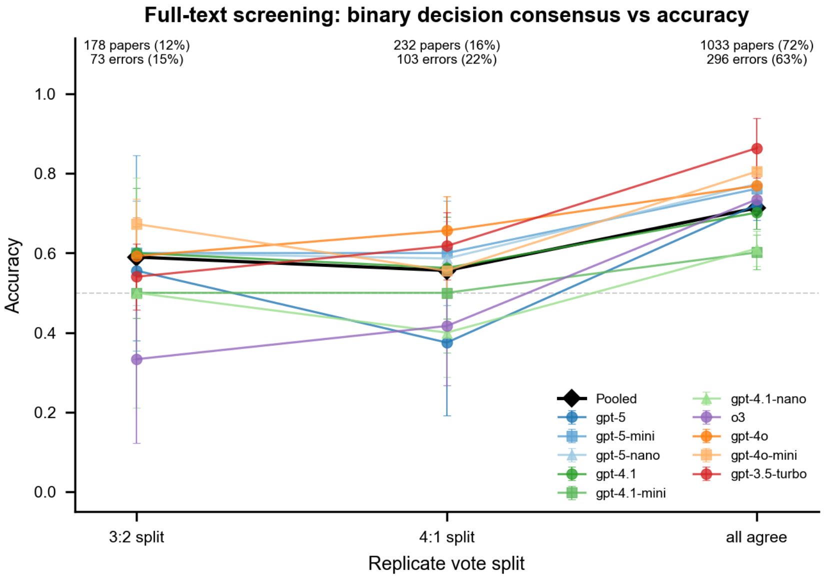

Figure 76: Per-bucket accuracy across replicate vote splits at full-text screening. Bucket annotations again give paper count and the count of majority-vote errors. Note that the y-axis is the same as for abstract screening: per-bucket accuracy is uniformly lower because full-text screening is a harder task, but the slope (the actual signal) is also much shallower than at abstract screening.

| Bucket | Papers | % of papers | Errors | % of errors | Accuracy |
|:---|---:|---:|---:|---:|---:|
| 3:2 split | 178 | 12.3 % | 73 | 15.5 % | 59.0 % |
| 4:1 split | 232 | 16.1 % | 103 | 21.8 % | 55.6 % |

| Bucket | Papers | % of papers | Errors | % of errors | Accuracy |
|---|---|---|---|---|---|
| All agree | 1,033 | 71.5 % | 296 | 62.7 % | 71.3 % |
| **Total** | **1,443** | 100 % | **472** | 100 % | 67.3 % |

(The remaining ~0.1 % falls in a vanishingly-small `even-split` bucket excluded from the plot for legibility.)

Non-unanimous papers account for **28.4 %** of items and **37.3 %** of errors — modest enrichment that barely beats random triage. The underlying numbers reflect this: the 4v1 bucket's accuracy (55.6 %) is actually *lower* than the 3v2 bucket's (59.0 %), so the signal is not even strictly monotone here. The pooled AUROC is **0.564** (95 % CI **0.535–0.593**), and 90 % error capture still requires reviewing **88.6 %** of papers.

This is the stage where replicate consensus is least useful as a correctness signal. The complementary observation in S2.2 is that this is also the stage where replicate *voting* most clearly helps — the same disagreement that voting can act on is here at higher volume but at lower predictive value.

##### S3.2.3 Data extraction

At data extraction, each replicate produces an answer for each of 6 fields, so the natural item is the (paper × field) pair and the score is replicate-pairwise agreement (0.0–1.0). The distribution of partition states across the 5 replicates has 7 populated levels:

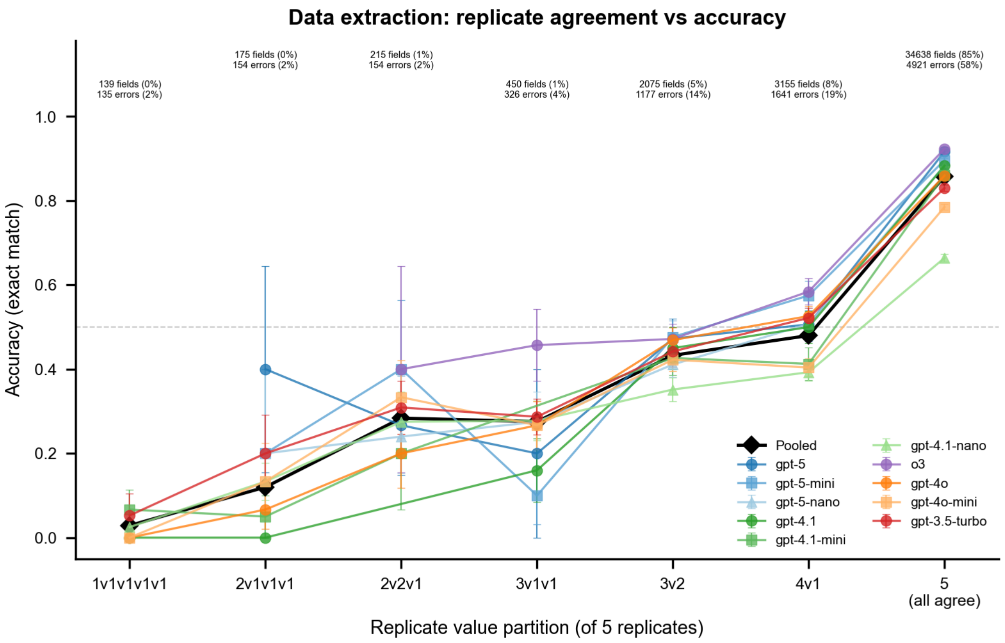

Figure 77: Per-bucket accuracy across replicate partition states at data extraction. The x-axis lists the seven populated partition states from maximum disagreement (1v1v1v1v1 — every replicate gave a different answer) to unanimous (5 (all agree)). Each line is one model. Note how heavily the distribution is concentrated at the unanimous bucket: the rightmost x-tick covers 85 % of all field items.

The headline distribution and per-bucket accuracy (pooled across all 10 models, all 6 fields):

| Partition | Fields | % of fields | Errors | % of errors | Accuracy |
|---|---|---|---|---|---|
| 1v1v1v1v1 | 139 | 0.3 % | 135 | 1.6 % | 2.9 % |

| Partition | Fields | % of fields | Errors | % of errors | Accuracy |
| --- | ---: | ---: | ---: | ---: | ---: |
| 2v1v1v1 | 175 | 0.4 % | 154 | 1.8 % | 12.0 % |
| 2v2v1 | 215 | 0.5 % | 154 | 1.8 % | 28.4 % |
| 3v1v1 | 452 | 1.1 % | 320 | 3.8 % | 29.2 % |
| 3v2 | 2,075 | 5.1 % | 1,177 | 13.8 % | 43.3 % |
| 4v1 | 3,155 | 7.7 % | 1,641 | 19.3 % | 48.0 % |
| 5 (all agree) | 34,638 | 84.8 % | 4,921 | 57.9 % | 85.8 % |
| **Total** | **40,849** | 100 % | **8,502** | 100 % | 79.2 % |

(Counts are pooled across 10 models × 100 papers × 6 fields and restricted to (model, paper, field) cells that produced a parseable answer in every replicate. The pooled AUROC and review-effort numbers quoted below are computed over a slightly larger denominator — 40,926 items / 8,558 errors — because they include the few cells whose replicate scores fall outside the 7 partition states.)

The per-bucket accuracy ramp is *steeper* here than at either screening stage — accuracy rises from near-zero at the most disagreeing items (1v1v1v1v1 → 2.9 %) to 85.8 % at unanimous — which gives data extraction the highest pooled AUROC of the three stages at **0.675** (95 % CI **0.660–0.691**).

The operational problem is the same as at screening, in a more extreme form: 84.6 % of all field items are already unanimous, and that bucket alone accounts for 57.5 % of the total error mass. Catching 90 % of errors by review effort sorted on ascending agreement therefore still requires reviewing **85.3 %** of fields — a slim improvement over random.

#### Cross-stage summary

**ROC envelopes per model** Per-model and pooled ROC curves at every stage. Each panel is one model at one stage; the bold curve is the model's own ROC, the shaded envelope is the bootstrap 95 % CI, and the dashed grey curve is the per-permutation null. The rightmost column is the model-pooled ROC for that stage. Per-model and pooled AUROCs are annotated inside each panel.

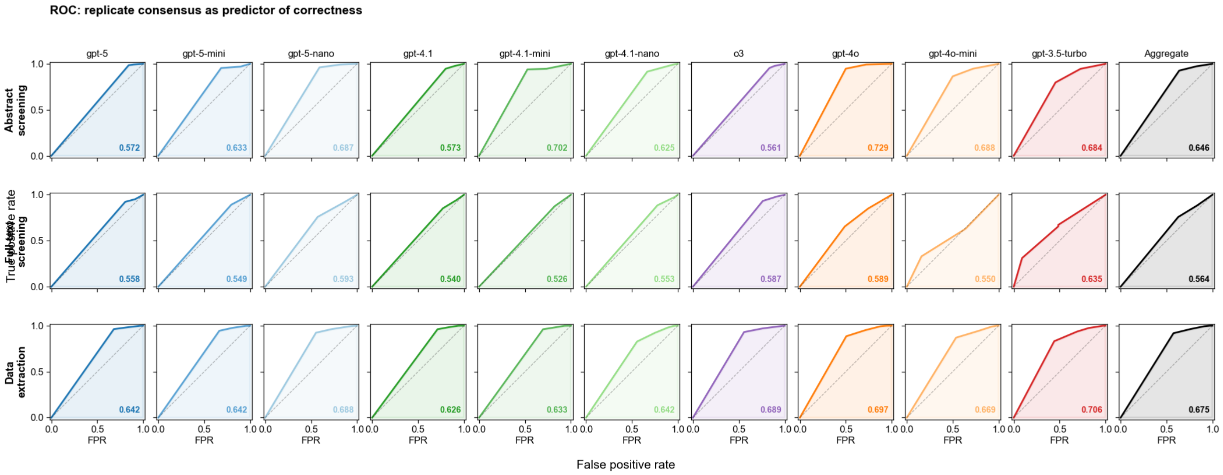

Figure 78: Per-model ROC envelopes: replicate consensus as a binary predictor of majority-vote correctness, at each of the three pipeline stages. The aggregate column gives the pooled-across-models ROC and pooled AUROC. Pooled AUROCs: 0.646 (abstract screening), 0.564 (full-text screening), 0.675 (data extraction).

Per-model AUROCs read off the matrix above:

| Model | Abstract screening | Full-text screening | Data extraction |
| --- | ---: | ---: | ---: |
| gpt-5 | 0.572 | 0.558 | 0.642 |
| gpt-5-mini | 0.633 | 0.549 | 0.642 |
| gpt-5-nano | 0.687 | 0.593 | 0.688 |
| gpt-4.1 | 0.573 | 0.540 | 0.626 |
| gpt-4.1-mini | 0.702 | 0.526 | 0.633 |
| gpt-4.1-nano | 0.625 | 0.553 | 0.642 |
| o3 | 0.561 | 0.587 | 0.689 |
| gpt-4o | 0.729 | 0.589 | 0.697 |
| gpt-4o-mini | 0.688 | 0.550 | 0.669 |
| gpt-3.5-turbo | 0.684 | 0.635 | 0.706 |
| **Pooled** | **0.646** | **0.564** | **0.675** |

A few observations from the per-model breakdown:

- At abstract screening, the strongest model-level signals come from `gpt-4o` (0.729) and `gpt-4.1-mini` (0.702). The signals from the rest of the models cluster around 0.56–0.69.
- At full-text screening every model is between 0.526 and 0.635; the pooled AUROC of 0.564 is essentially the model-mean.
- At data extraction `gpt-3.5-turbo` produces the strongest signal (0.706), followed closely by `gpt-4o` (0.697), `o3` (0.689), and `gpt-5-nano` (0.688). Frontier models with low baseline error rates (gpt-5, gpt-4.1) sit at the bottom of the per-model range — there are simply fewer errors for the disagreement signal to discriminate.

**Per-model review-effort curves** The same matrix, expressed as the operational metric: each panel plots the fraction of errors caught against the fraction of items reviewed when items are inspected in ascending order of consensus. The annotated percentage inside each panel is the review fraction required to catch 90 % of that model's errors at that stage.

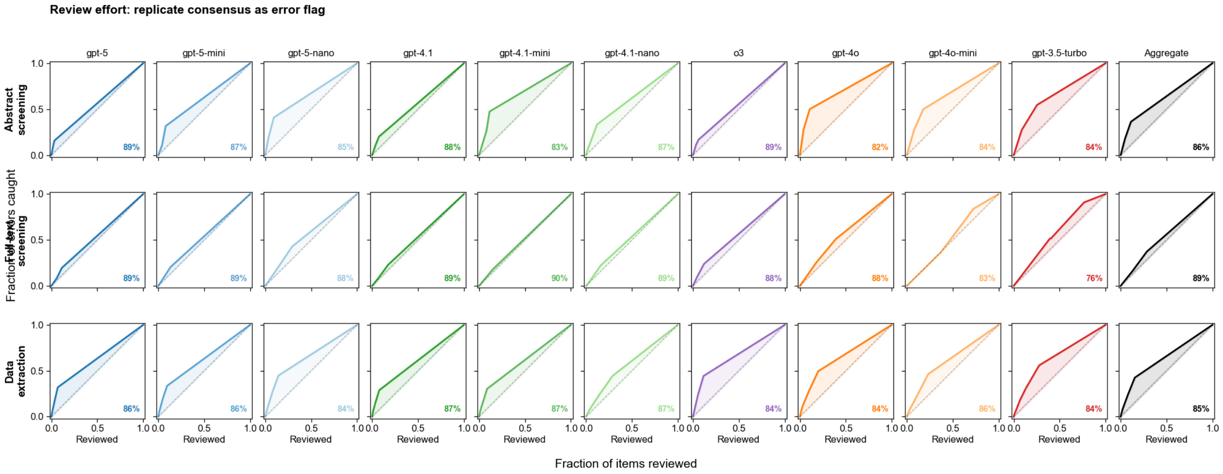

Figure 79: Per-model review-effort curves at each pipeline stage. Diagonal is the random-baseline reference (review X % to catch X % of errors). The aggregate column at right is the cross-model pooled curve; pooled 90 %-error review-effort = 86.1 %, 88.6 %, 85.3 % at abstract screening, full-text screening, and data extraction respectively.

The pooled review-effort cost for catching 90 % of errors is **86.1 %** of papers at abstract screening, **88.6 %** at full-text screening, and **85.3 %** of fields at data extraction. None of the three stages produces a sharp triage curve; the unanimous-bucket dominance described above is the direct cause — once you have committed to reviewing the non-unanimous buckets, you've already caught only 36 % / 37 % / 43 % of errors, and the remainder are interleaved among unanimous items where the signal carries no information.

##### Why the signal is bounded — and a pointer to S2.2

The “limited but useful” character of replicate consensus has a mechanical explanation: replicate errors are *highly correlated*, not independent, so the unanimous bucket sweeps up both correct and incorrect items. S2.2 quantifies this directly — mean conditional error probability `P(rep j wrong | rep i wrong)` is 80.9 % / 79.1 % / 85.1 % across the three stages against per-model baselines of roughly 12–35 %, and mean pairwise error correlation is 0.78 / 0.65 / 0.81. See S2.2 Replicate agreement and error correlation for the per-stage agreement distributions, conditional-error diagnostics, and error-correlation heatmaps that explain the unanimous-bucket dominance documented above.

##### Caveats

- **`gpt-3.5-turbo` at full-text screening covers 93 of 150 papers**, not 150. The model's 16,385-token context window is exceeded by the full-text body of the remaining 57 papers. All `gpt-3.5-turbo` rows in the per-model AUROC table and ROC matrix at full-text screening reflect that smaller-N substrate; pooled cross-model numbers are computed over the union of covered (paper × model) cells and so are unaffected by the gap. This is the same coverage limitation reported in S1.2 (full-text screening).
- **Data-extraction coverage is uneven across models.** A small number of (model, paper, field) cells failed to produce a parseable answer in at least one replicate and are dropped from this section's per-bucket and ROC computations.
- **Data-extraction duplicate replicate row.** One data-extraction paper had duplicated rows for the same replicate in the raw outputs; those duplicates were collapsed within replicate before computing agreement so that the 5-replicate denominator is preserved. The effect on any of the per-bucket, per-model, or pooled statistics is negligible (the collapse touches at most 6 of the ~40,000 field items).
- **Even-split bucket at full-text screening.** A single full-text paper produced an exactly-balanced parse for one model under one replicate selection, generating a single “even split” point that is excluded from the binary-decision figure (it covers fewer than 0.1 % of items at that stage) but retained in the underlying CSV.
- **A criterion-level alternative score did not help.** We also evaluated a richer screening-stage score by averaging replicate agreement across all nine criteria rather than only on the binary final-decision answer. That alternative produced pooled AUROCs of **0.524** at abstract screening (95 % CI 0.458–0.589) and **0.494** at full-text screening (95 % CI 0.442–0.548), *worse* than the 0.646 / 0.564 from the binary-decision score reported above. Spreading agreement across the nine criteria diluted the signal rather than enriching it; the binary-decision score is the headline.

#### S3.3 Self-reported confidence

##### Overview

This section documents the self-reported-confidence experiments referenced in the main text and presents the per-model AUROC numbers, calibration figures, and aggregation ablations that did not fit in Figure 7. The headline result — that asking a model for a single paper-level “overall confidence” yields a far stronger signal than asking it for per-criterion confidences and averaging them — was investigated only at abstract and full-text screening. At data extraction each field has its own answer and its own confidence value, so the per-field score is already at the natural granularity and there is no aggregation step to ablate.

**Prompts** Two confidence-augmented prompt variants were used. Both extend the existing screening / extraction prompts with an instruction block; neither modifies any production code path.

The **per-criterion** instruction asks the model to attach a confidence value to every individual criterion or extracted field:

> Additionally, for EACH field you provide, also report your confidence in that specific answer as a continuous value anywhere between 0.0 and 1.0 (e.g., 0.0, 0.15, 0.42, 0.78, 0.95, 1.0 — any value is valid). As a rough guide:

> - Values near 0.0 indicate very low confidence (the text provides little or no relevant evidence)
> - Values near 0.5 indicate moderate confidence (the text is ambiguous or partially relevant)
> - Values near 1.0 indicate very high confidence (the text explicitly and unambiguously supports this answer)
>
> Use the full range of values to reflect fine-grained differences in your certainty. Base your confidence on the clarity, completeness, and directness of the evidence in the source text.

The **overall-confidence** instruction (abstract and full-text screening only) appends a single paper-level question after the per-criterion block:

> *[per-criterion block as above]*
>
> Finally, after evaluating all criteria, this paper will be assigned into one of two buckets based on the values you provided for the criteria fields above:
>
> - **Included**: the paper is included if ALL inclusion criteria are True AND ALL exclusion criteria are False.
> - **Excluded**: the paper is excluded if ANY inclusion criterion is False OR ANY exclusion criterion is True.
>
> With this in mind, what is your overall confidence that this paper will be correctly assigned to the right bucket (correctly included or correctly excluded)? Provide a single value from 0.0 to 1.0. This should reflect your holistic judgement about whether the final included/excluded classification is correct, considering all of your answers and the strength of the evidence you have seen — not just any single criterion.

(Verbatim from prompts/prompts.py.)

**Response schema** The model returns a structured JSON object whose schema is enforced by a Pydantic class. For Abstract-screening with the overall-confidence prompt the schema interleaves a chain-of-thought field, a boolean answer, and a 0.0–1.0 confidence for each of the nine screening criteria, then closes with a single `overall_confidence` value. The schema definition (with docstrings collapsed for readability):

```python
class AbstractScreeningCriteriaCoTWithOverallConfidence(BaseModel):
    i_1_cot: str           # reasoning for inclusion criterion 1
    i_1: bool              # answer for inclusion criterion 1
    i_1_confidence: float  # 0.0-1.0 confidence in i_1
    i_2_cot: str
    i_2: bool
    i_2_confidence: float
    i_3_cot: str
    i_3: bool
    i_3_confidence: float
    e_1_cot: str           # reasoning for exclusion criterion 1
    e_1: bool
    e_1_confidence: float
    # … e_2 through e_6 follow the same shape …
    overall_confidence: float  # paper-level: probability the final
                               # include/exclude decision is correct
```

Per-criterion confidences for each row in runs/self_reported_confidence/abstract_screening_overall/<mo[illegible] together with the appended `overall_confidence` value, are what feed the analyses below. Full-text-screening uses the equivalent `FullTextScreeningCriteriaCoTWithOverallConfidence` schema. Data-extraction has only per-field confidence (no overall value), via `DataExtractionWithConfidence`. Full schema definitions are in prompts/models.py.

A representative response from `gpt-5` at Abstract-screening (chain-of-thought fields elided for brevity):

```json
{
  "i_1": false, "i_1_confidence": 0.95,
  "i_2": false, "i_2_confidence": 0.95,
  "i_3": false, "i_3_confidence": 0.95,
  "e_1": false, "e_1_confidence": 0.90,
  "e_2": false, "e_2_confidence": 1.00,
  "e_3": true,  "e_3_confidence": 1.00,
  "e_4": false, "e_4_confidence": 0.80,
  "e_5": false, "e_5_confidence": 0.95,
  "e_6": false, "e_6_confidence": 0.95,
  "overall_confidence": 0.98
}
```

This is a paper that the model excluded because exclusion criterion e_3 (case study or review article) was triggered with confidence 1.00, and the model's overall confidence in the inclusion/exclusion classification was 0.98.

**Adding the confidence prompt does not change accuracy** Before reading any signal off the confidence values, we verified that the confidence instruction itself does not shift the model's underlying answers. For each stage we re-ran every model on the same papers with and without the confidence prompt and compared per-model accuracy with a paired t-test and a Wilcoxon signed-rank test. The mean per-model accuracy difference (confidence − baseline) was within ±0.7 percentage points at every stage and not statistically significant at the stage-aggregate level:

| Stage | Ground truth | Mean $\Delta$ accuracy | t p-value | Wilcoxon p-value |
| --- | --- | ---: | ---: | ---: |
| Abstract screening | abstract-screening (Is_Included) | −0.003 | 0.348 | 0.428 |
| Abstract screening | full-text screening (Is_Included) | +0.006 | 0.223 | 0.164 |
| Full-text screening | full-text screening (Is_Included) | −0.001 | 0.753 | 0.883 |
| Data extraction | data extraction (per-field, n=10 models) | see below | | |

At data extraction the comparison is per-field rather than per-paper. Of the six extracted fields, only `adult_status` showed a statistically significant shift (mean $\Delta = -0.034$, t $p = 0.007$, Wilcoxon $p = 0.010$). The other five fields were within ±0.025 with $p > 0.25$. We treat the single significant field as a within-noise outcome of multiple testing and proceed with the confidence-augmented runs.

Source CSVs: abstract_screening_gt2/accuracy_stat_tests.csv, abstract_screening_gt3/accuracy_stat_tests.csv, full_text_screening/accuracy_stat_tests.csv, data_extraction/accuracy_stat_tests.csv. These tables are regenerated by processing/compute_accuracy_stat_tests.py.

##### S3.3.1 Abstract screening

At abstract screening we ran the **overall-confidence** variant of the prompt, which produces both a per-criterion confidence next to each of the nine criterion answers and a single paper-level overall-confidence value. This lets us derive four candidate per-paper confidence scores from the same run and evaluate each against paper-level inclusion correctness:

1. **Overall confidence** — the single paper-level value the model emits in response to the appended overall-confidence question.

2. **Naive per-paper average** — the unweighted mean of all nine per-criterion confidences for each paper.
3. **All-papers deciding-field aggregation** — for papers the model excluded, the mean per-criterion confidence over the criteria that *drove* the exclusion (any inclusion criterion answered False, or any exclusion criterion answered True); for papers the model included, the mean of all nine confidences.
4. **Excluded-papers-only deciding-field aggregation** — same as above, restricted to papers the model excluded (where the deciding subset is unambiguously the exclusion-triggering criteria).

All four signals are evaluated against paper-level inclusion correctness (n = 300 papers per model). The headline finding is striking: the overall-confidence value produces a usable signal for the frontier models, while the naive average of per-criterion confidences collapses below chance for *every* model. The deciding-field aggregations partially rescue the per-criterion signal but remain well below overall confidence.

In every comparison table below the **bolded value is the row maximum** — i.e. the signal that gives the highest AUROC for that model.

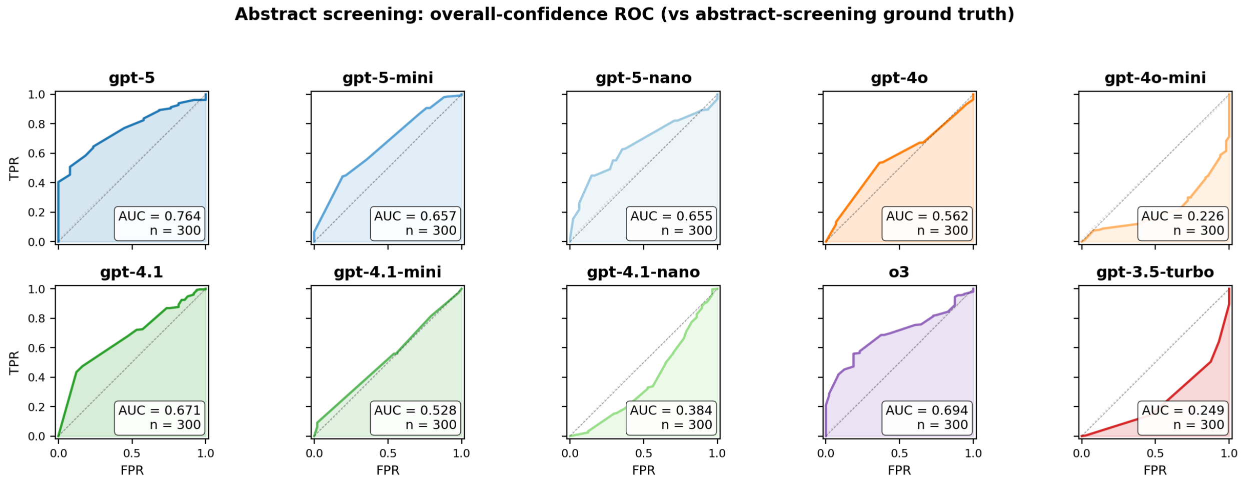

Figure 80: Abstract screening ROC curves using the model's overall-confidence value as the score, evaluated against the abstract-screening ground truth (Is_Included). Frontier models (GPT-5, o3, GPT-4.1, GPT-5-mini, GPT-5-nano) sit clearly above the diagonal; the smallest models (GPT-4o-mini AUC 0.226, GPT-3.5-turbo AUC 0.249) sit below it, indicating an *inverted* confidence-correctness relationship.

**Overall confidence — usable signal for frontier models** In the table below, the **bolded value is the discriminative power available from that model's confidence signal**, oriented in whichever direction is informative: the raw AUROC for models whose confidence is positively correlated with correctness (raw $> 0.5$), the inverted value ($1 - \text{AUROC}$) for the two smallest models whose confidence is anti-correlated (raw $< 0.5$).

| Model | AUROC (overall, GT2) | Inverted ($1 - \text{AUROC}$) |
| --- | ---: | ---: |
| gpt-5 | **0.76** | — |
| o3 | **0.69** | — |
| gpt-4.1 | **0.67** | — |
| gpt-5-mini | **0.66** | — |
| gpt-5-nano | **0.66** | — |
| gpt-4o | **0.56** | — |
| gpt-4.1-mini | **0.53** | — |
| gpt-4.1-nano | 0.38 | **0.62** |
| gpt-3.5-turbo | 0.25 | **0.75** |
| gpt-4o-mini | 0.23 | **0.77** |

**Naive per-paper average — signal flips, doesn't vanish** If we instead average all nine per-criterion confidences into a single per-paper score, the result is striking: **9 of 10 models drop below 0.5**. The lone exception is GPT-5 (0.527, just above chance). For the rest, higher mean per-criterion confidence systematically *anti-correlates* with paper-level inclusion correctness, suggesting that this aggregation is reading something real but in the inverse direction.

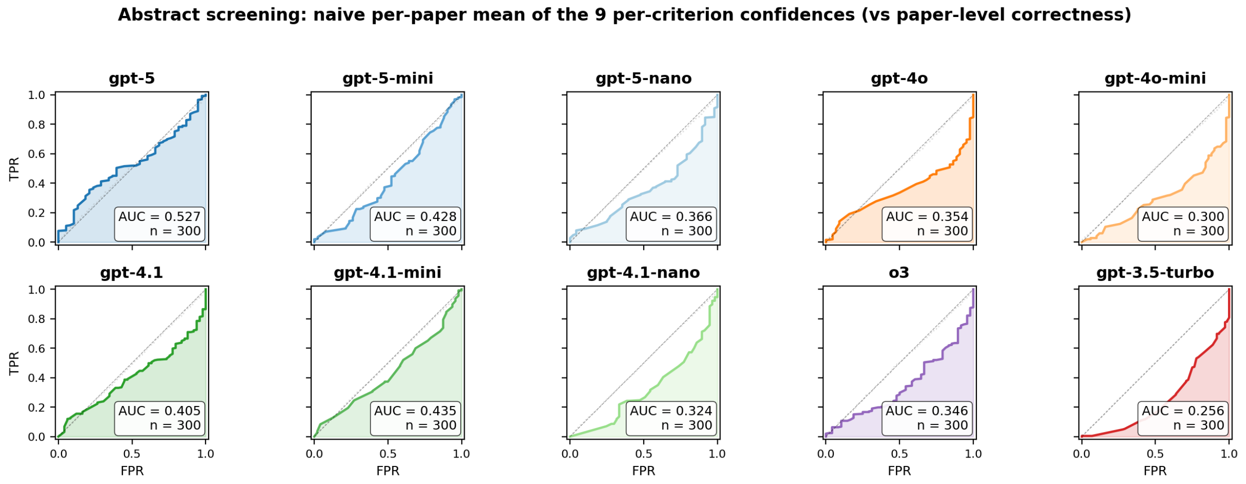

Figure 81: Abstract screening ROC curves using the unweighted mean of the nine per-criterion confidences as the per-paper score, evaluated against paper-level inclusion correctness (n = 300 per model).

When inverted (1 − AUROC), several models cross back into useful territory: GPT-3.5-turbo flips to 0.744, GPT-4o-mini to 0.700, GPT-4.1-nano to 0.676, GPT-4o to 0.646. The strongest models give weaker flipped signals (GPT-5 0.527, GPT-5-mini 0.572) — there is less of an anti-correlation to exploit when the per-criterion confidences are already well-calibrated.

| Model | AUROC (naive average) | Inverted (1 − AUROC) |
|:---|---:|---:|
| gpt-5 | **0.53** | — |
| gpt-5-mini | 0.43 | **0.57** |
| gpt-4.1-mini | 0.44 | **0.56** |
| gpt-4.1 | 0.41 | **0.59** |
| gpt-5-nano | 0.37 | **0.63** |
| o3 | 0.35 | **0.65** |
| gpt-4o | 0.35 | **0.65** |
| gpt-4.1-nano | 0.32 | **0.68** |
| gpt-4o-mini | 0.30 | **0.70** |
| gpt-3.5-turbo | 0.26 | **0.74** |

For most models the discriminative power of the inverted naive average is still weaker than that of overall confidence. But for one model — **GPT-4o** — the inverted naive average (0.646) actually *beats* overall confidence (0.562) by 8 points, and for **GPT-4.1-mini** the gap is small but in the same direction (inverted naive 0.565 vs overall 0.528). For the inverted-overall models (GPT-4o-mini, GPT-3.5-turbo), the inverted naive average is in the same ballpark as the inverted overall but doesn't quite catch up. The full pairwise comparison is in the next subsection.

**Deciding-field aggregation — partial recovery, still well below overall** Most criteria for any given paper are not in contention for the inclusion decision — they read on aspects of the paper that are uncontested. We asked whether restricting the per-criterion average to the criteria that *drove* the exclusion — the inclusion criteria the model marked False or the exclusion criteria it marked True — recovers signal at the paper level. Two variants:

- **All papers, deciding-field score** — mean confidence of the deciding criteria for excluded papers; mean of all nine for included papers.
- **Excluded papers only** — the same deciding-field score, restricted to papers the model excluded (the deciding subset is well-defined there).

Both variants lift AUROC above the naive average for the frontier models — GPT-5 climbs from 0.527 to 0.633 in the excluded-only variant, GPT-5-mini from 0.428 to 0.646, GPT-4.1-mini from 0.435 to 0.660 — but for most models the deciding-field score is still well below the overall-confidence AUROC.

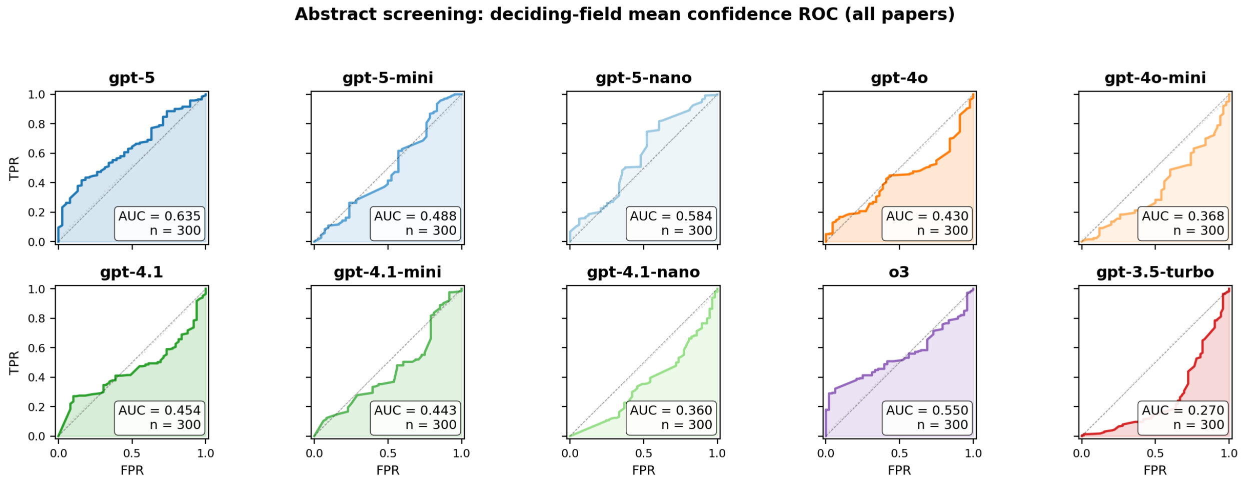

Figure 82: Abstract screening ROC curves using deciding-field mean confidence as the per-paper score, evaluated on all papers.

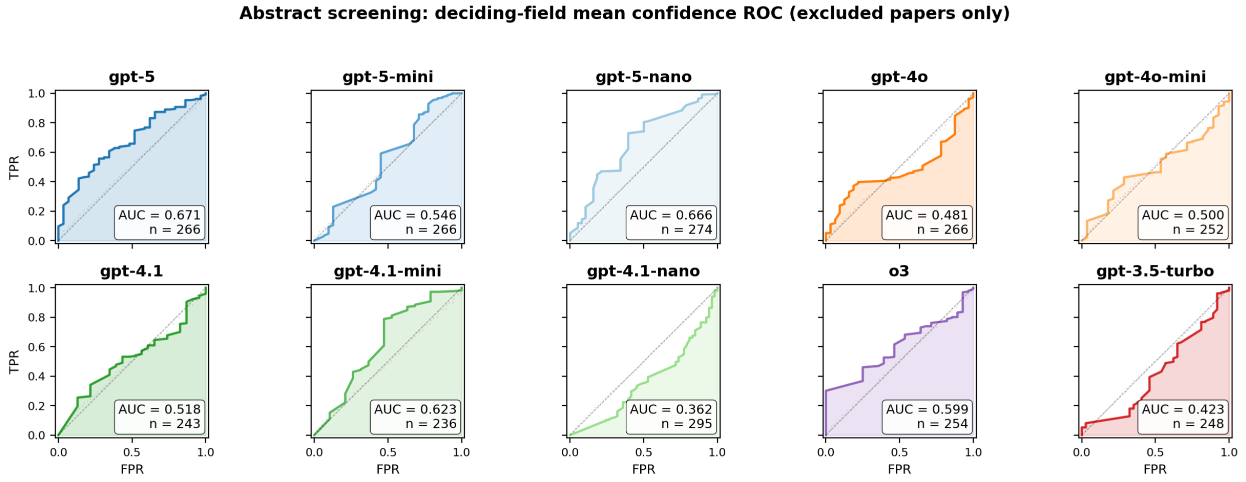

Figure 83: Abstract screening ROC curves using deciding-field mean confidence as the per-paper score, restricted to papers the model excluded.

**Raw AUROC** for each of the four signals across all ten models:

| Model | Overall | Naive avg | All-papers deciding | Excluded-only deciding |
| --- | ---: | ---: | ---: | ---: |
| gpt-5 | 0.76 | 0.53 | 0.59 | 0.63 |
| gpt-5-mini | 0.66 | 0.43 | 0.55 | 0.65 |
| gpt-5-nano | 0.66 | 0.37 | 0.48 | 0.51 |
| gpt-4.1 | 0.67 | 0.41 | 0.46 | 0.57 |
| gpt-4.1-mini | 0.53 | 0.44 | 0.50 | 0.66 |
| gpt-4.1-nano | 0.38 | 0.32 | 0.31 | 0.29 |
| o3 | 0.69 | 0.35 | 0.48 | 0.54 |
| gpt-4o | 0.56 | 0.35 | 0.45 | 0.54 |
| gpt-4o-mini | 0.23 | 0.30 | 0.39 | 0.54 |
| gpt-3.5-turbo | 0.25 | 0.26 | 0.33 | 0.39 |

**Discriminative power** — each cell is `max(AUROC, 1 − AUROC)`, i.e. the raw value where the signal is positively correlated and the inverted value where it is anti-correlated. **Bold** marks the row maximum: the strongest discriminative signal that model produces from any of the four aggregations.

| Model | Overall | Naive avg | All-papers deciding | Excluded-only deciding |
| --- | ---: | ---: | ---: | ---: |
| gpt-5 | **0.76** | 0.53 | 0.59 | 0.63 |
| gpt-5-mini | **0.66** | 0.57 | 0.55 | 0.65 |
| gpt-5-nano | **0.66** | 0.63 | 0.52 | 0.51 |
| gpt-4.1 | **0.67** | 0.59 | 0.54 | 0.57 |
| gpt-4.1-mini | 0.53 | 0.57 | 0.50 | **0.66** |
| gpt-4.1-nano | 0.62 | 0.68 | 0.69 | **0.71** |
| o3 | **0.69** | 0.65 | 0.52 | 0.54 |
| gpt-4o | 0.56 | **0.65** | 0.55 | 0.54 |
| gpt-4o-mini | **0.77** | 0.70 | 0.61 | 0.54 |
| gpt-3.5-turbo | **0.75** | 0.74 | 0.67 | 0.61 |

Reading the flipped table: overall confidence is still the row max for 7 of 10 models. The exceptions are revealing.

- **GPT-4o** — naive flipped (0.646) beats overall (0.562) by 8 points, even though the model's overall confidence already sits above 0.5. This is the cleanest demonstration that the per-criterion confidences carry information the model does *not* fold into its overall judgement.
- **GPT-4.1-mini** — excluded-only deciding (0.660) beats overall (0.528). Naive flipped (0.565) also slightly beats overall.
- **GPT-4.1-nano** — every aggregation, when flipped, beats overall (0.616). The excluded-only deciding score reaches 0.708 — the strongest signal we observe from this model anywhere in the study.

For the strong models (GPT-5, o3) overall confidence remains the best single signal even after flipping the alternatives. For the inverted-overall pair (GPT-4o-mini, GPT-3.5-turbo), the inverted overall is still strongest but the inverted naive average is within ~5 points.

**Confidence distribution by model** Models differ substantially in how they use the 0.0–1.0 confidence scale, even when given the same prompt. The figure below summarises the per-paper overall-confidence distribution for each model. o3 uses the broadest range (40 unique values, mean 0.84); GPT-3.5-turbo uses the narrowest (8 unique values clustered near 0.75); the GPT-4.1 family is heavily right-saturated (medians $\geq 0.95$). These distribution properties partly explain the AUROC differences above: a model that emits the same confidence for nearly every paper has little dynamic range to discriminate correct from incorrect outputs.

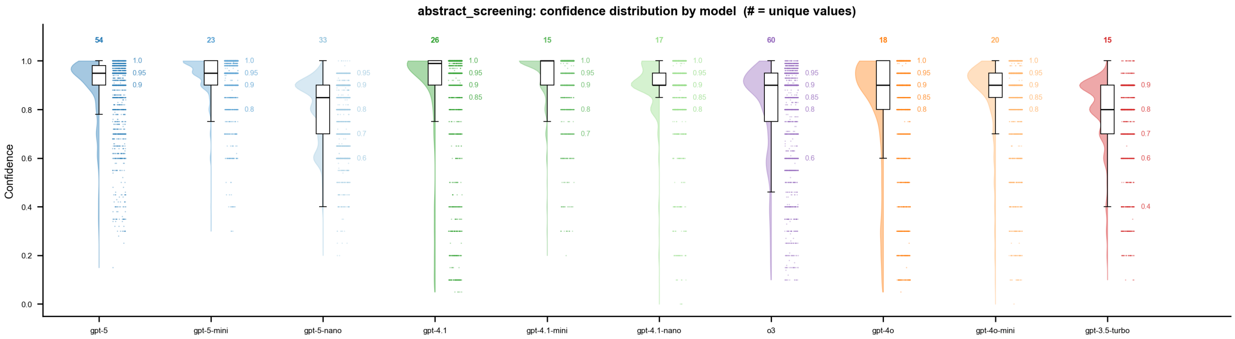

Figure 84: Abstract-screening overall-confidence distribution by model. Half-violins on the left, boxplots and jittered raw values on the right; integer above each model is the count of distinct confidence values it emitted across the 300 papers.

**Overall-confidence AUROC scales with model capability** Restricting to the overall-confidence value, AUROC tracks established capability benchmarks closely: Pearson $r = 0.870$ against the AI Intelligence Index and $r = 0.909$ against MMLU-Pro across the ten models. The frontier models (GPT-5, o3, GPT-4.1, GPT-5-mini, GPT-5-nano) sit above 0.65; the weakest models (GPT-3.5-turbo, GPT-4o-mini) sit below 0.30, with their inverted-confidence behaviour visible as the cluster in the lower-left corner.

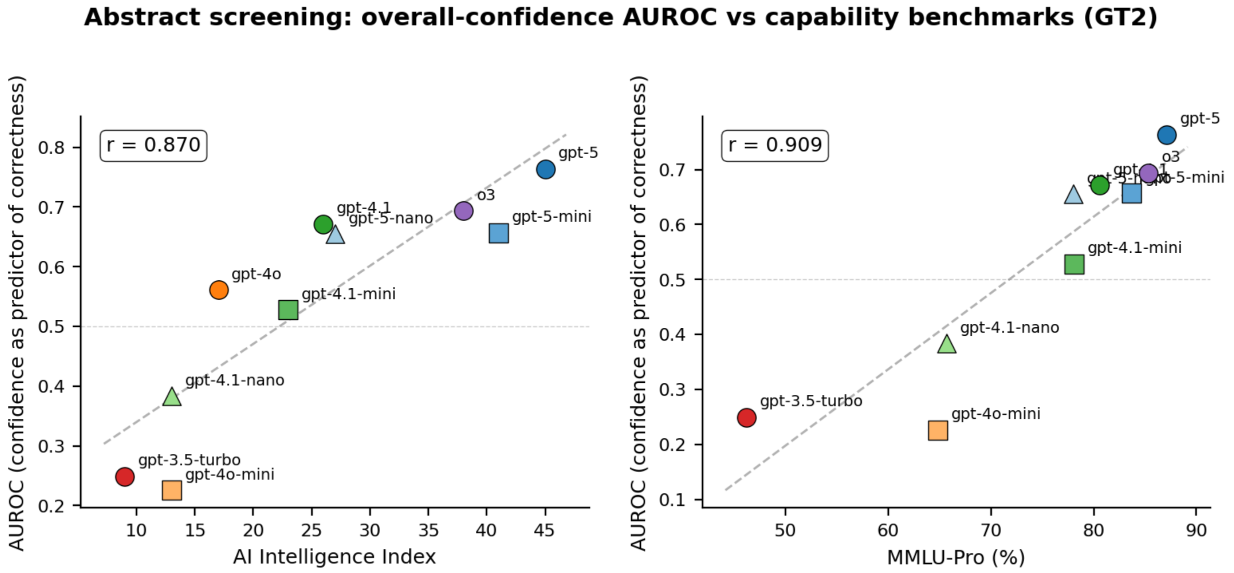

Figure 85: Abstract-screening overall-confidence AUROC (GT2) vs AI Intelligence Index (left, Pearson $r = 0.870$) and MMLU-Pro (right, Pearson $r = 0.909$).

**Evaluation against the full-text ground truth (GT3)** Some abstract-screening errors are not really errors — the abstract is genuinely ambiguous and a fully informed reviewer (one who has read the full text) would disagree with the abstract-only ground truth. Re-scoring the same overall-confidence values against the downstream **full-text-screening** ground truth amplifies the signal at the frontier and is the basis for the review-effort numbers cited in the main text (Fig. 7e–g). GPT-5 reaches AUROC 0.829, the highest signal we observed for any single model at any stage; GPT-4o-mini's inverted-confidence relationship strengthens to AUROC 0.107, which when inverted yields 0.893 — the highest discriminative power we observed anywhere in this study.

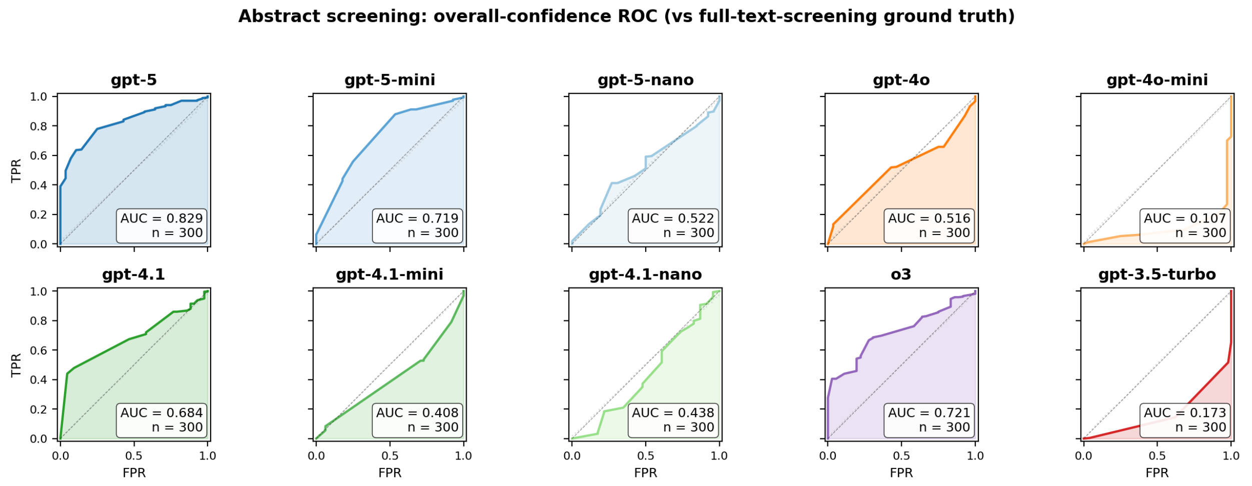

Figure 86: Abstract screening ROC curves for the same overall-confidence values, but re-scored against the downstream full-text-screening ground truth (GT3). The frontier-model signal sharpens (GPT-5 0.829, o3 0.721, GPT-5-mini 0.719, GPT-4.1 0.684) and the weakest models become strongly inverted (GPT-4o-mini 0.107, GPT-3.5-turbo 0.173).

In the table below, the **bolded value is the discriminative power available from that model's confidence signal**, oriented in whichever direction is informative: the raw AUROC for models whose confidence is positively correlated with correctness (raw $> 0.5$), the inverted value ($1 - \text{AUROC}$) for models whose confidence is anti-correlated with correctness (raw $< 0.5$).

| Model | AUROC (overall, GT3) | Inverted ($1 - \text{AUROC}$) |
| --- | ---: | ---: |
| gpt-5 | **0.83** | — |
| o3 | **0.72** | — |
| gpt-5-mini | **0.72** | — |
| gpt-4.1 | **0.68** | — |
| gpt-5-nano | **0.52** | — |
| gpt-4o | **0.52** | — |
| gpt-4.1-nano | 0.44 | **0.56** |
| gpt-4.1-mini | 0.41 | **0.59** |
| gpt-3.5-turbo | 0.17 | **0.83** |
| gpt-4o-mini | 0.11 | **0.89** |

##### S3.3.2 Full-text screening

We ran the same overall-confidence experiment at full-text screening. The same qualitative pattern holds — overall confidence carries the signal, the naive per-paper average of per-criterion confidences is essentially noise, and the deciding-field aggregations recover little — but the discriminative power of the overall-confidence value is much weaker across all models, consistent with the main-text observation that confidence calibration is task-dependent. Only o3 (AUROC 0.679) and GPT-5 (AUROC 0.616) substantially clear chance; the remaining frontier models cluster near 0.5.

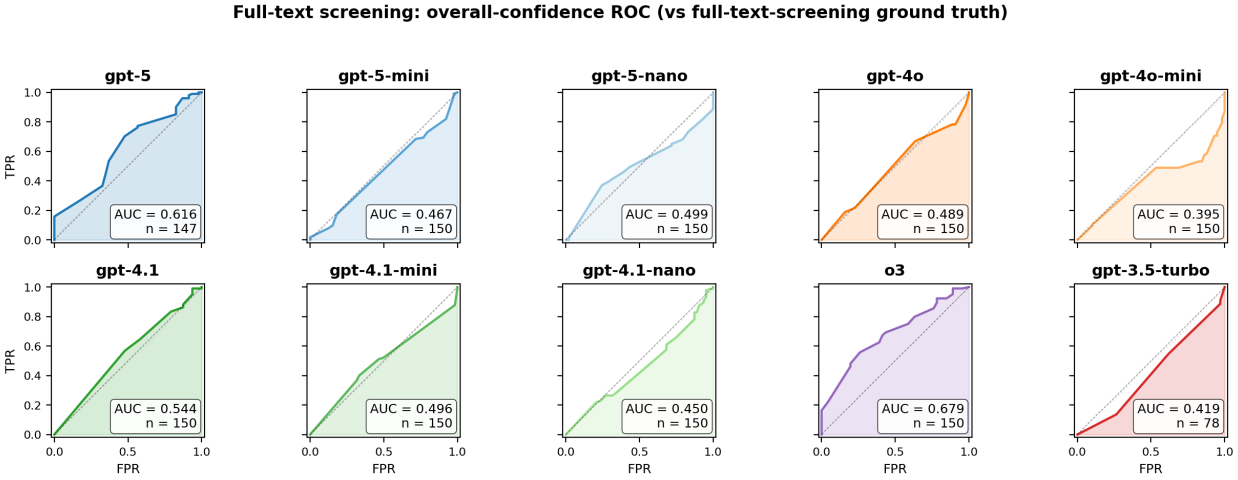

Figure 87: Full-text screening ROC curves using the model's overall-confidence value as the score, evaluated against the full-text-screening ground truth.

| Model | AUROC (overall, GT3) | Inverted (1 − AUROC) |
| --- | ---: | ---: |
| o3 | **0.68** | — |
| gpt-5 | **0.62** | — |
| gpt-4.1 | **0.54** | — |
| gpt-5-nano | 0.50 | 0.50 |
| gpt-4.1-mini | 0.50 | 0.50 |
| gpt-4o | 0.49 | 0.51 |
| gpt-5-mini | 0.47 | **0.53** |
| gpt-4.1-nano | 0.45 | **0.55** |
| gpt-3.5-turbo | 0.42 | **0.58** |
| gpt-4o-mini | 0.40 | **0.61** |

The capability-scaling relationship is therefore weaker at this stage than at abstract screening, but still positive.

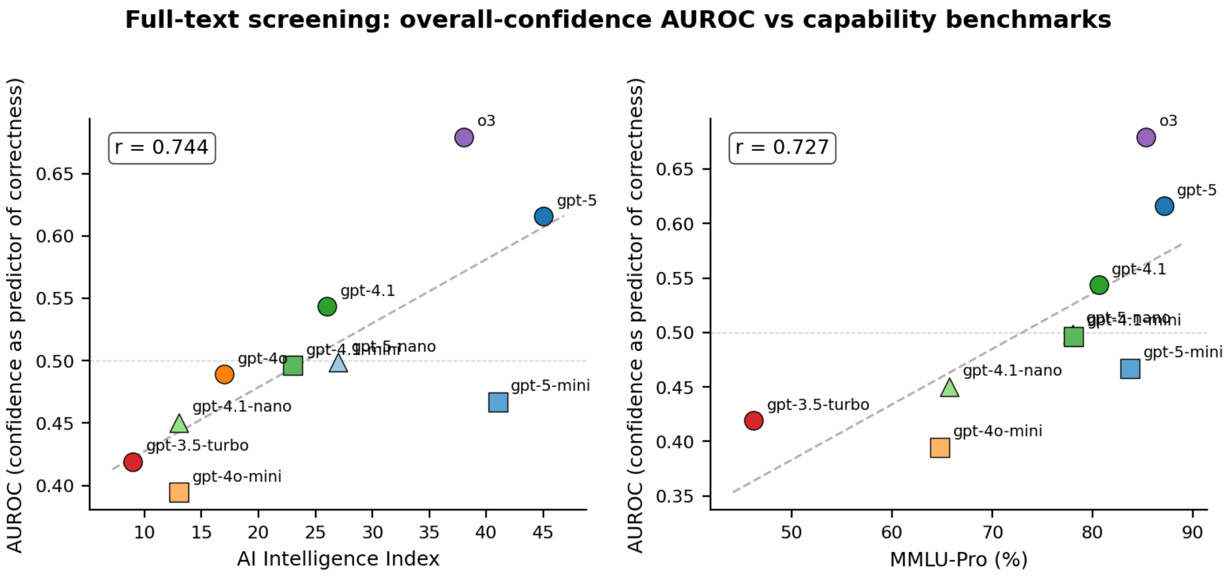

Figure 88: Full-text-screening overall-confidence AUROC vs AI Intelligence Index (left) and MMLU-Pro (right).

The per-model confidence-value distributions are tighter than at abstract screening: every frontier model's median sits above 0.9 and the dynamic range is compressed for all but o3 and GPT-4.1-nano.

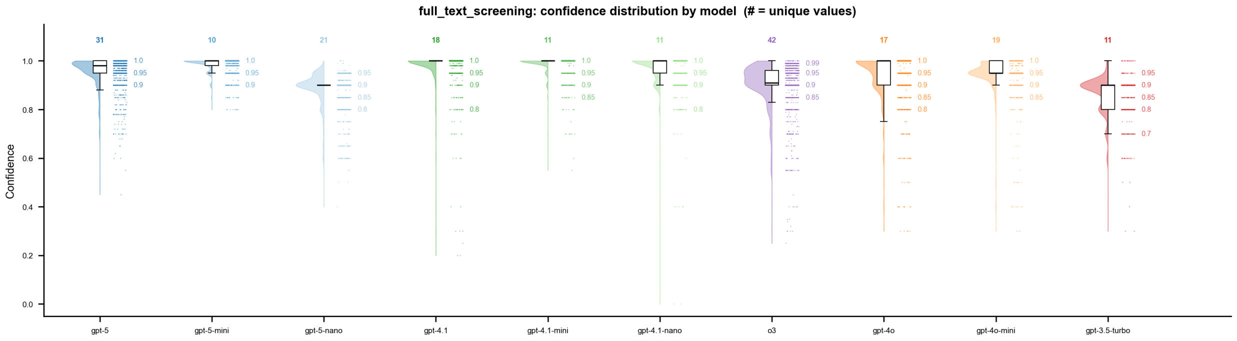

Figure 89: Full-text-screening overall-confidence distribution by model.

##### S3.3.3 Data extraction

At data extraction each of the six fields has its own answer and its own confidence value. Confidence is therefore evaluated at the natural field-level granularity — for each (model, field) pair, AUROC of the field's confidence values against the field's correctness — and the “naive average vs overall” contrast from S3.3.1/S3.3.2 does not apply.

**Confidence distributions** The pooled per-field distribution shows that all six fields sit in the high-confidence range, with long left tails. Median confidence is 0.95–1.00 for every field; the IQR is widest for hospitalization, follow-up time, and LC samples — the same fields that have the lowest accuracy in the main-text data-extraction analysis — and tightest for region.

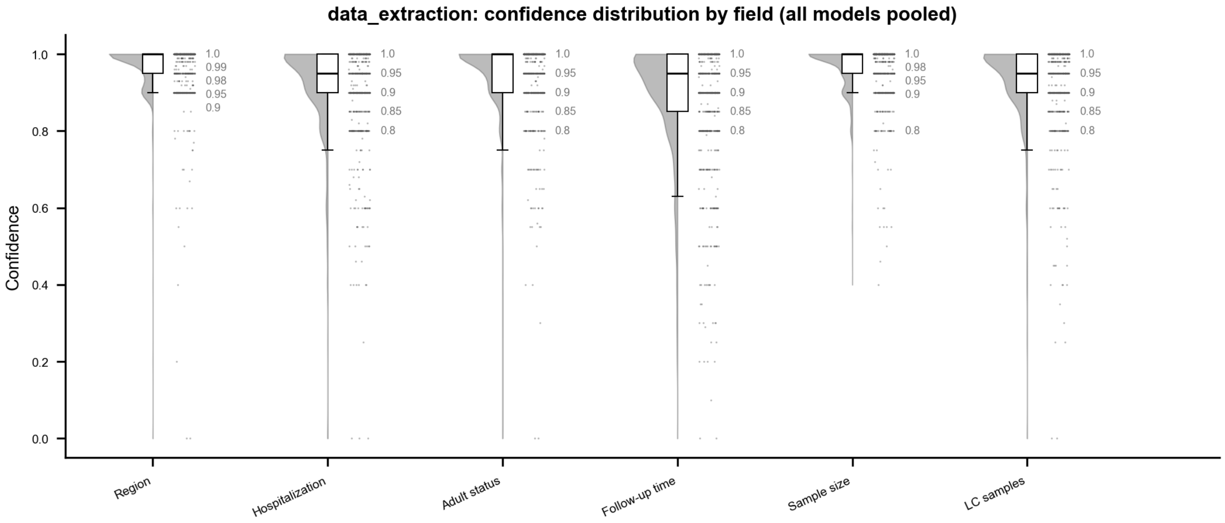

Figure 90: Data-extraction confidence distribution by field (all ten models pooled). Boxplots overlay the violin densities; the side annotations report the most frequently emitted confidence values.

The per-model distribution shows the now-familiar saturation pattern: GPT-4.1 and GPT-4.1-mini emit confidence $\geq$ 0.95 on the vast majority of answers, while o3 uses a much broader scale (37 distinct values vs 8–14 for most other models) — consistent with its strong AUROC.

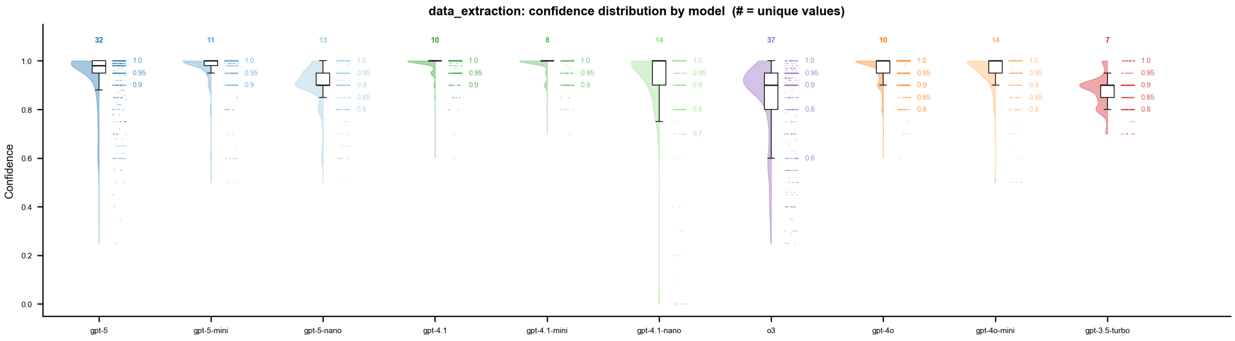

Figure 91: Data-extraction confidence distribution by model.

**Per-model AUROC** The per-model comparison uses one response per paper. Each model is evaluated on the same 100 papers $\times$ 6 fields = 600 observations, except GPT-3.5-turbo, where parser failures leave 378 field-level observations from 63 papers.

Per-model AUROC follows the capability ordering more cleanly than at full-text screening. o3 and GPT-5 lead at AUROC $\approx$ 0.76–0.77; GPT-4.1 and the mid-tier GPT-5-mini / GPT-4o-mini sit in the low 0.70s; the remaining models cluster between 0.62 and 0.67.

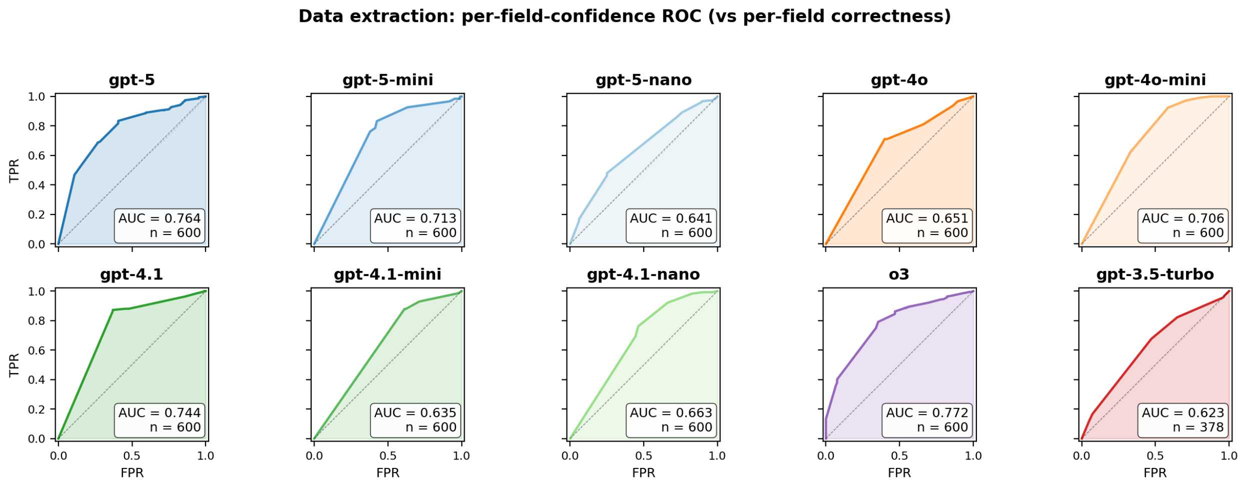

Figure 92: Data-extraction per-model ROC envelopes — confidence as a predictor of per-field correctness. AUROC and n are annotated in each panel.

| Model | AUROC | Accuracy | n field-level observations |
| --- | ---: | ---: | ---: |
| o3 | 0.77 | 0.87 | 600 |
| gpt-5 | 0.76 | 0.89 | 600 |
| gpt-4.1 | 0.74 | 0.85 | 600 |
| gpt-5-mini | 0.71 | 0.86 | 600 |
| gpt-4o-mini | 0.71 | 0.71 | 600 |
| gpt-4.1-nano | 0.66 | 0.62 | 600 |
| gpt-4o | 0.65 | 0.80 | 600 |
| gpt-5-nano | 0.64 | 0.81 | 600 |
| gpt-4.1-mini | 0.63 | 0.82 | 600 |
| gpt-3.5-turbo | 0.62 | 0.67 | 378 |

**Per-field × per-model AUROC** Splitting AUROC by extraction field reveals strong per-field structure on top of the per-model capability gradient. Region — the easiest field, with mean accuracy ~96% — has the highest AUROC for most models (0.81–0.98 for everyone except GPT-4.1 and GPT-4.1-mini, with GPT-5 reaching 0.98). The harder categorical fields (hospitalization, adult status) compress the AUROC range, and a few model × field pairs invert: GPT-4.1-nano on adult status (0.40), GPT-4o-mini on total sample size (0.48), GPT-4.1 on total sample size (0.48). GPT-5 also falls to 0.50 on hospitalization. The two numerical fields (sample size, LC samples) sit in the middle for most models.

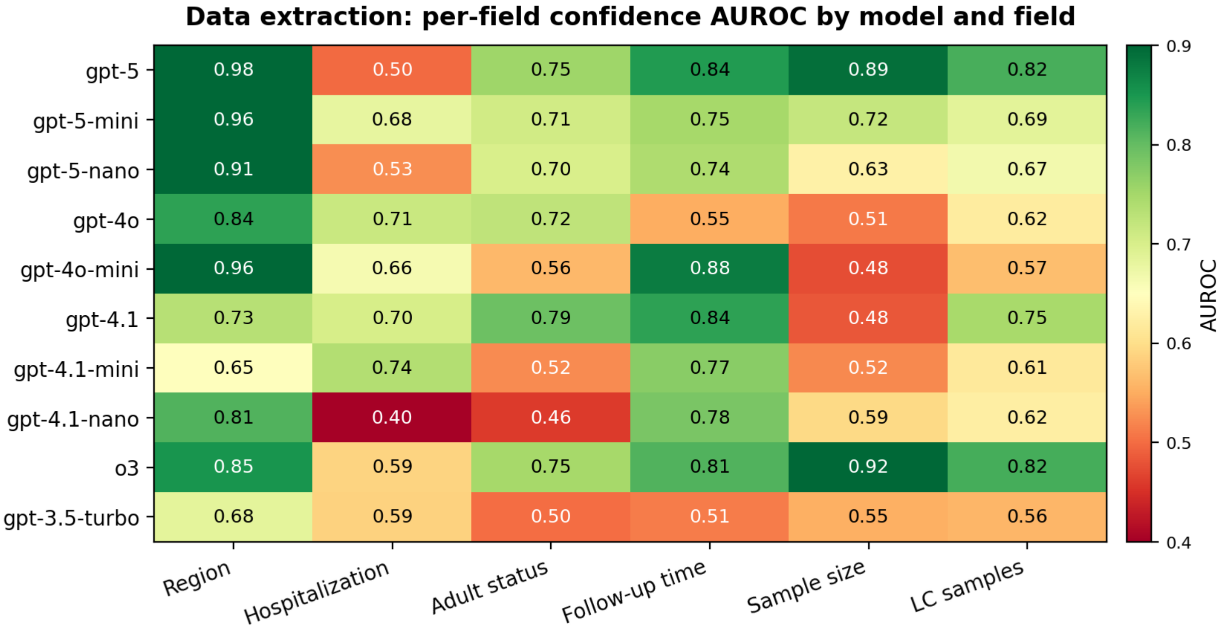

Figure 93: Data-extraction per-field per-model AUROC heatmap. Cells show AUROC of the model's confidence on a given field as a predictor of per-paper correctness on that field. Colour scale runs from 0.4 (red) to 0.9 (green).

**Capability scaling** The per-field AUROC values (averaged across the six fields) continue to track established capability benchmarks, with looser correlations than at abstract screening because the AUROC range is compressed (every model clears 0.62).

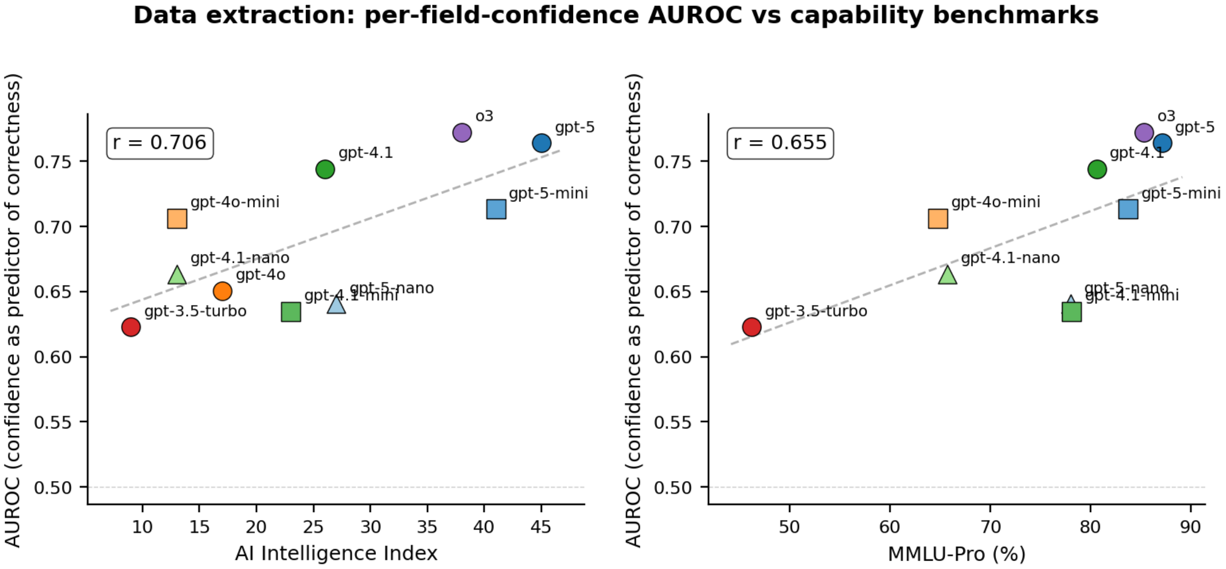

Figure 94: Data-extraction per-field-confidence AUROC vs AI Intelligence Index (left) and MMLU-Pro (right).

### S3.4 Log probabilities

#### Overview

The main text reports a single headline AUC per stage for the log-probability signal, framed around the observation that GPT-4o log-probs predict every other model's correctness more reliably than any other source — including each model's own log-probs. This supplement layers on:

- the prompt-structure ablation that converged on the abstract- screening prompt used in the main text — three variants (criteria-only, decision *after* criteria, decision *before* criteria) and a mechanistic explanation of why placement matters;
- per-stage transfer matrices (destination × source) showing the cross-model behaviour in full;
- the multiple-choice reformulation we used at data extraction, including the per-model accuracy impact (with statistical tests) and the matched AUC results;
- robustness checks defending the alternative open-ended data- extraction signal against the most obvious confound (multi-token answer length), so that the open-ended primitive is also defensible on its own;
- a brief replicate-stability characterisation showing why one replicate is sufficient for log-prob measurement specifically.

#### Methodology

**Models that expose log-probabilities** Of the ten models in the benchmark, six expose token log-probs through the OpenAI API and are used in this section:

| Family | Variants used here |
| --- | --- |
| GPT-4.1 | GPT-4.1, GPT-4.1-mini, GPT-4.1-nano |
| GPT-4o | GPT-4o, GPT-4o-mini |
| GPT-3.5 | GPT-3.5-turbo |

The four remaining benchmark models (GPT-5, GPT-5-mini, GPT-5-nano, o3) do not expose log-probs in any configuration that is compatible with this experiment, so they appear in this section only as *destination* models in the cross-model transfer analysis (i.e., we measure how well another model's log-probs predict their correctness, never their own).

**What we score: a single value-span token** Across abstract screening, full-text screening, and the multiple- choice reformulation of data extraction, every field that we score is constrained to a **single token** by construction:

- At abstract and full-text screening, each criterion's value is `True` or `False` — one token. The optional `overall_decision` field is `Include` or `Exclude` — also one token in the GPT tokenisers used here.
- At data extraction under the multiple-choice reformulation (§ Data extraction), each field's value is a single letter (`A`, `B`, `C`, …) — one token.

For these single-token fields the per-field log-prob is just the log-prob of that emitted token. The only subtlety is locating the token: the model emits a JSON document, so we have to find the character span of each field's *value* (excluding the field name, the colon, and the surrounding quotes) and pick out the matching token from the model's token-by-token log-prob stream.

The open-ended (multi-token) variant of data extraction is the only case in this section where a field's value spans more than one token, and we treat that case explicitly in § Open-ended baseline.

**What gets scored vs. what gets ignored** Concretely, for an abstract-screening response (decision-before variant) the model emits a JSON object that looks like the abridged example below. We score *only* the value tokens shown in the right- hand column — never the field names, the quotes, the colons, or the chain-of-thought free text:

```
Model emits (abridged JSON):                          Tokens we score:
{ "overall_decision": "Include",                      Include
  "i_1_cot": "Study uses confirmed PCR …",          (ignored – free text)
  "i_1": true,                                        true
  "i_2_cot": "Follow-up time is 12 months …",         (ignored)
  "i_2": true,                                        true
  "i_3_cot": "Sample size of 1,247 with …",           (ignored)
  "i_3": true,                                        true
  "e_1_cot": "Population is human …",                 (ignored)
  "e_1": false,                                       false
  …
  "e_6_cot": "Includes general population …",         (ignored)
  "e_6": false }                                      false
```

For each field on the right we retrieve the log-prob of the emitted value token directly from the model's per-token log-prob stream. The headline score for the decision-before variant is just the log-prob of the `Include` token at the top of the response; the criteria-only variant uses the mean across the nine criterion tokens. A representative per-paper extraction is summarised below:

| Field | Value emitted | Token | log-prob |
|---|---|---|---:|
| `overall_decision` | Include | `Include` | −0.42 |
| `i_1` | true | `true` | −0.002 |
| `i_2` | true | `true` | −0.18 |
| `i_3` | true | `true` | −0.05 |
| `e_1` | false | `false` | −0.001 |
| `e_2` | false | `false` | −0.001 |
| `e_3` | false | `false` | −0.36 |
| `e_4` | false | `false` | −0.07 |
| `e_5` | false | `false` | −0.001 |
| `e_6` | false | `false` | −0.04 |

The chain-of-thought tokens carry their own log-probs and are visible in the raw response stream, but they enter our analysis only as conditioning context for the value tokens — never as scored quantities. The same single-value-token rule applies to full-text screening, and to the multiple-choice reformulation of data extraction (where the value is a single A/B/C/… letter). The open-ended data-extraction case is the one exception, treated in § Open-ended baseline.

##### Abstract screening: prompt structure determines whether log-probs carry signal

**Three prompt variants** We evaluated three prompt structures that differ only in *what single token's log-prob* we score, while leaving the inclusion and exclusion criteria (and their chain-of-thought scaffolding) otherwise unchanged. The differences are visible directly in the Pydantic response models we passed to the model:

```python
class AbstractScreeningCriteriaCoTResponse(BaseModel):
    i_1_cot: str; i_1: bool   # inclusion criterion 1
    i_2_cot: str; i_2: bool
    i_3_cot: str; i_3: bool
    e_1_cot: str; e_1: bool   # exclusion criterion 1
    # ... e_2 through e_6 ...

class AbstractScreeningCriteriaCoTDecisionAfterResponse(BaseModel):
    # criteria block is identical to the one above
    i_1_cot: str; i_1: bool
    # ... same nine criteria fields ...
    e_6_cot: str; e_6: bool
    overall_decision: Literal["Include", "Exclude"]   # <-- added at the
 ↪  END

class AbstractScreeningCriteriaCoTDecisionBeforeResponse(BaseModel):
    overall_decision: Literal["Include", "Exclude"]   # <-- added at the
 ↪  START
    i_1_cot: str; i_1: bool
    # ... same nine criteria fields ...
    e_6_cot: str; e_6: bool
```

The prompt also has a small instruction block describing what `Include` / `Exclude` mean (it is included if all inclusion criteria are True and all exclusion criteria are False).

| Variant | What we score |
| --- | --- |
| **Criteria only** | Mean of the nine per-criterion True/False token log-probs (no overall decision token). |
| **Decision after** | Single-token `Include`/`Exclude` log-prob, emitted *after* the model has filled in each criterion. |
| **Decision before** | Single-token `Include`/`Exclude` log-prob, emitted *before* the model evaluates any criterion. |

**Why placement matters** Our prior was that the “decision after” variant would carry the most signal: the model has reasoned through all nine criteria before it commits to an overall decision, so the decision token should reflect everything the model knows about the paper.

The result inverts that prior. The **decision *after* the criteria** is the *worst* of the three configurations, while **decision *before* the criteria** is the best. Mechanically, our hypothesis is:

1. By the time the model emits the post-criteria decision token, the per-criterion booleans it just produced have already determined the answer almost deterministically. The `Include`/`Exclude` token is then a near-trivial extrapolation from tokens it has already committed to: if every criterion True is set to True and every exclusion False, `Include` is the only consistent answer. Whatever the model “knew” about its uncertainty in the *paper* has been collapsed into the per-criterion booleans, and the holistic decision token is essentially deterministic given those booleans.
2. By contrast, the *pre-criteria* decision token forces the model to commit to a holistic include/exclude judgement *before* it has reasoned out a chain of binary criterion answers it can extrapolate from. It has only the paper to go on, so its uncertainty is reflected in the token’s log-prob rather than washed out by a deterministic rollup.
3. The criteria-only score is the mean of nine independent per-criterion log-probs. Each criterion’s score has the same “trivial extrapolation from CoT” issue as the post-criteria decision token (each True/False is preceded by its own chain of thought that already commits to the answer), and on top of that the average across nine criteria washes out per-paper variation.

We can see this distribution-level pattern directly. The per-paper score is on a shared y-axis across the three variants, so the contrast between the tight-near-zero “after” distribution and the diffuse “before” distribution is visible at a glance:

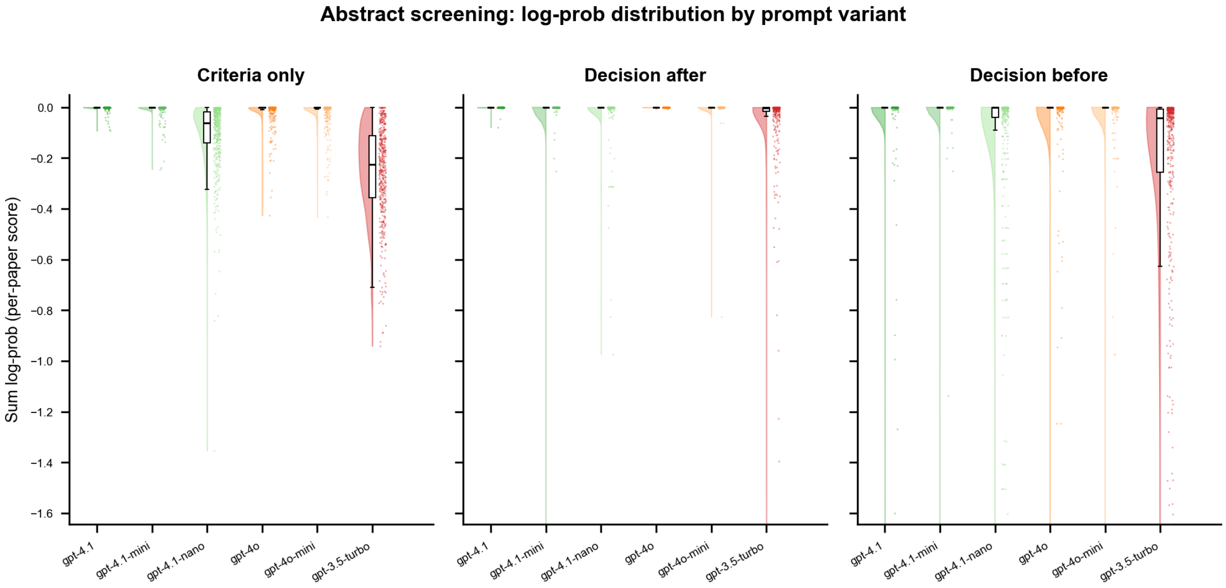

Figure 95: Per-model log-prob distributions under the three abstract-screening prompt variants, on a shared y-axis. The “Decision after” middle panel collapses tightly toward zero — by the time the model emits the include/exclude token, the per-criterion booleans it just produced have already determined the answer almost deterministically. “Decision before” is dramatically more diffuse, leaving the score with surface area on which a confidence signal can live. “Criteria only” is also diffuse, but its signal is averaged across nine criteria, which reduces it back to noise.

The two diffuse-distribution variants (“Criteria only” and “Decision before”) both have surface area available for a confidence signal, but only “Decision before” delivers it (next subsection). “Criteria only” is diffuse because it pools nine independent True/False tokens, but the equal-weighted average across nine criteria reduces the per-paper variation that the signal needs.

**Per-source AUC across the three prompt variants** This is the same panel reproduced from the main-text Fig. 7i: one box per source model summarising the distribution of AUCs across the ten destination models, with the three abstract-screening prompt variants placed side by side. The Criteria-only panel sits near chance, Decision-after lifts the median into the 0.55–0.65 range, and Decision-before is the highest and most consistent — GPT-4o leading at every variant.

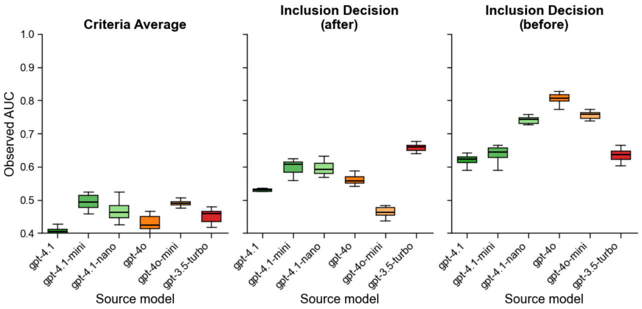

Figure 96: 1×3 panel of per-source-model log-prob transfer AUC at abstract screening (criteria-only / decision-after / decision-before). Each box summarises the distribution of AUCs across the ten destination models. Criteria-only is near chance; Decision-after lifts but is uneven; Decision-before is highest and tightest, with GPT-4o the leading source.

**Cross-model transfer matrix (decision-before variant)** In the matrix below, **rows are destination models** (whose correctness is being predicted) and **columns are source models** (whose log-probs are doing the predicting). Each cell is the AUROC on the shared paper set; the diagonal is “a model’s own log-probs predicting its own correctness”. The bolded cell in each row is the source model that gives the highest AUROC for that destination.

| Destination | GPT-4.1 | GPT-4.1-mini | GPT-4.1-nano | GPT-4o | GPT-4o-mini | GPT-3.5-turbo |
| --- | ---: | ---: | ---: | ---: | ---: | ---: |
| GPT-5 | 0.61 | 0.63 | 0.74 | **0.78** | 0.75 | 0.60 |
| GPT-5-mini | 0.61 | 0.62 | 0.74 | **0.80** | 0.74 | 0.64 |
| GPT-5-nano | 0.63 | 0.59 | 0.75 | **0.80** | 0.75 | 0.62 |
| GPT-4.1 | 0.63 | 0.64 | 0.73 | **0.80** | 0.74 | 0.61 |
| GPT-4.1-mini | 0.62 | 0.66 | 0.73 | **0.81** | 0.79 | 0.63 |
| GPT-4.1-nano | 0.61 | 0.71 | 0.76 | **0.83** | 0.77 | 0.67 |
| GPT-4o | 0.64 | 0.65 | 0.75 | **0.82** | 0.76 | 0.65 |
| GPT-4o-mini | 0.68 | 0.65 | 0.75 | **0.83** | 0.77 | 0.64 |
| o3 | 0.63 | 0.64 | 0.73 | **0.81** | 0.76 | 0.64 |
| GPT-3.5-turbo | 0.59 | 0.67 | 0.75 | **0.77** | 0.76 | 0.69 |

GPT-4o is the highest-AUROC source for every one of the ten destination models — including GPT-4o itself (the diagonal cell is trivially the GPT-4o column, but the salient point is that the *off-diagonal* GPT-4o column dominates every other source’s diagonal cell).

**Accuracy by GPT-4o log-prob bin** Binning papers by the GPT-4o source log-prob and computing each destination model’s accuracy within each bin shows the relationship that the single-number AUROC summarises. Bins are spaced on a log scale because the score distribution is concentrated near 0 with a long left tail; an equal-width binning would put almost every paper into the right-most bin and squash all signal:

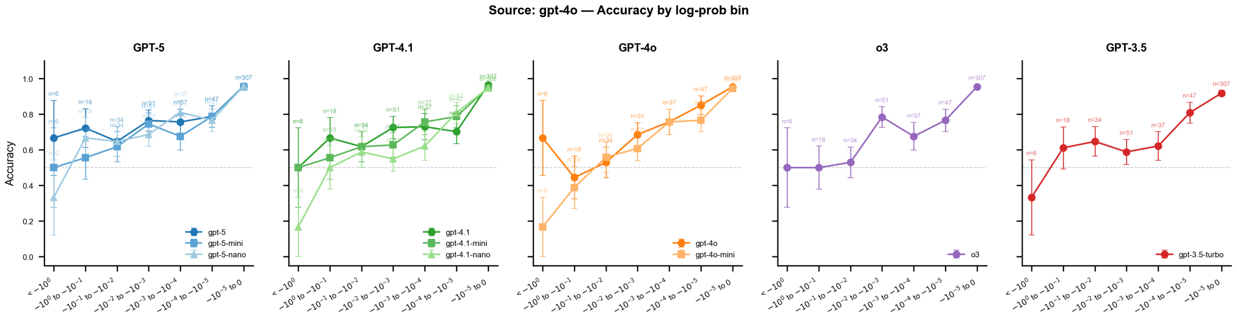

Figure 97: Per-destination accuracy by GPT-4o source log-prob bin at abstract screening. Bins are log-scaled (each step is one decade further from zero); destinations are grouped by family. Per-bin SEM is shown as error bars; per-bin n is annotated above each marker.

**ROC envelope for the decision-before variant** The dashed-envelope ROC for the six source models is consistent with the matrix above — GPT-4o’s curve sits clearly above the others, GPT-4o-mini and GPT-4.1-nano are next, and GPT-4.1 and GPT-3.5-turbo are weakest:

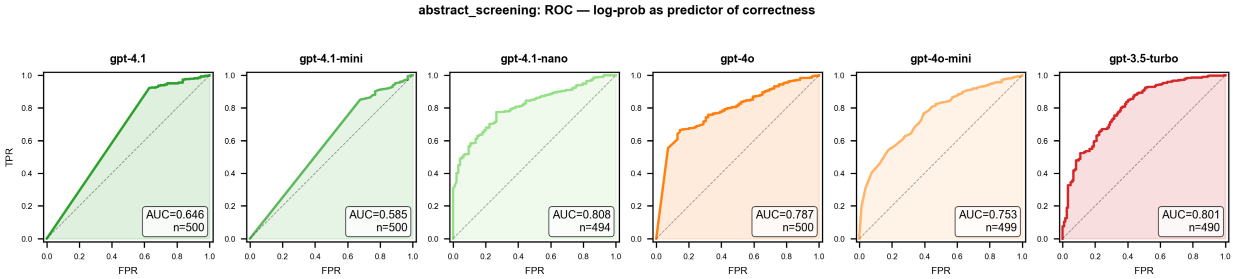

Figure 98: ROC envelope at abstract screening (decision-before variant). Each curve is one source model’s log-probs evaluated as a binary predictor of every benchmark model’s correctness on the same paper. AUROC values are annotated.

##### Full-text screening: same pattern, fewer variants

For full-text screening we tested only the criteria-only and decision-before variants; the “decision after” variant was skipped by design once the abstract-screening result showed that placing the decision after the criteria collapses the score distribution. The decision token is again a single `Include`/`Exclude` token whose log-prob is read directly.

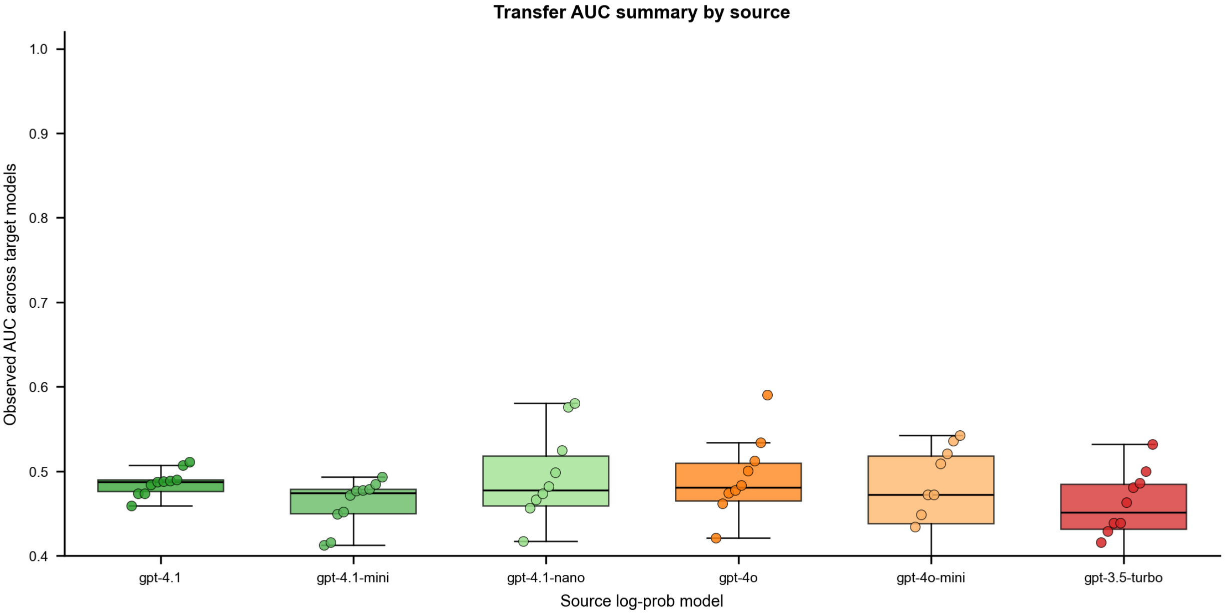

Figure 99: Per-source-model transfer AUC at full-text screening, criteria-only variant. AUCs are tightly clustered near chance, mirroring the criteria-only result at abstract screening: the per-criterion average has no surface area for a confidence signal.

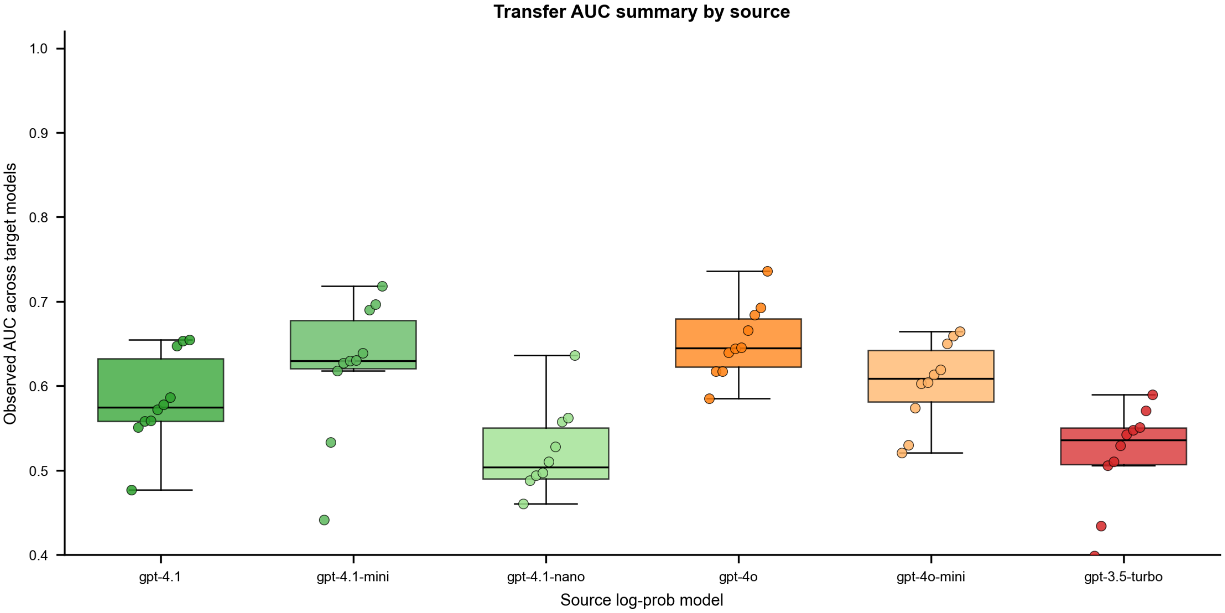

Figure 100: Per-source-model transfer AUC at full-text screening, decision-before variant. As at abstract screening, GPT-4o has the highest median AUC, though the per-source spread is wider here than at abstract screening because the full-text screening evaluation set is smaller (~150 papers, vs. 500 at abstract screening).

##### Disaggregated AUC by destination model

**Cross-model transfer matrix (decision-before variant)** Same row/column convention as at abstract screening — rows are destination models, columns are source models, bold marks the best source per row.

| Destination | GPT-4.1 | GPT-4.1-mini | GPT-4.1-nano | GPT-4o | GPT-4o-mini | GPT-3.5-turbo |
| --- | --- | --- | --- | --- | --- | --- |
| GPT-5 | 0.55 | 0.62 | 0.56 | **0.64** | 0.61 | 0.57 |
| GPT-5-mini | 0.57 | 0.63 | 0.53 | **0.65** | 0.60 | 0.55 |
| GPT-5-nano | 0.58 | 0.63 | 0.51 | **0.64** | 0.60 | 0.51 |
| GPT-4.1 | 0.65 | **0.70** | 0.56 | 0.67 | 0.65 | 0.51 |
| GPT-4.1-mini | 0.65 | **0.69** | 0.64 | 0.59 | 0.53 | 0.40 |
| GPT-4.1-nano | 0.48 | 0.44 | 0.34 | 0.62 | **0.66** | 0.59 |
| GPT-4o | 0.65 | **0.72** | 0.49 | 0.74 | 0.62 | 0.53 |
| GPT-4o-mini | 0.56 | 0.53 | 0.46 | **0.62** | 0.52 | 0.43 |
| o3 | 0.56 | 0.63 | 0.50 | **0.68** | 0.66 | 0.54 |
| GPT-3.5-turbo | 0.59 | 0.64 | 0.49 | **0.69** | 0.57 | 0.55 |

GPT-4o is the best source for 7 of 10 destinations at full-text screening; GPT-4.1-mini wins for two GPT-4.1 destinations, and GPT-4o-mini wins for the GPT-4.1-nano destination. The *near-universal* characterisation from the main text holds, but “strictly universal” does not at this stage.

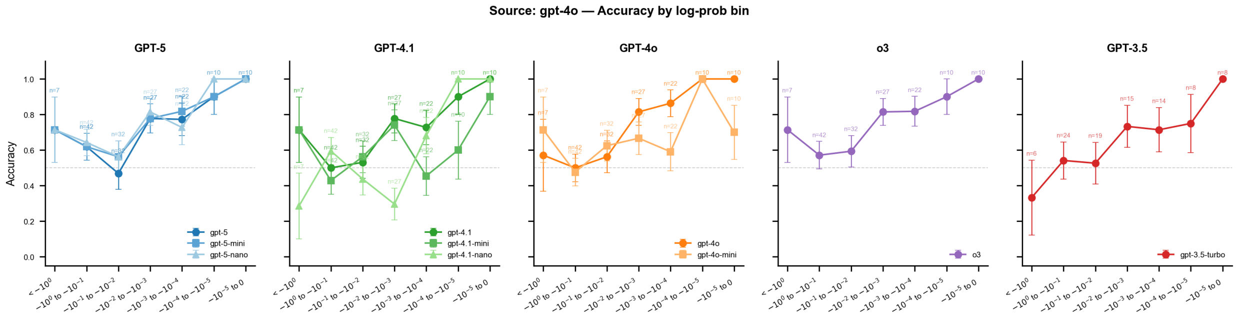

Figure 101: Per-destination accuracy by GPT-4o source log-prob bin at full-text screening (decision-before variant). Same log-scaled bins, same family grouping as at abstract screening. The slope is positive for every destination model.

#### Accuracy by GPT-4o log-prob bin

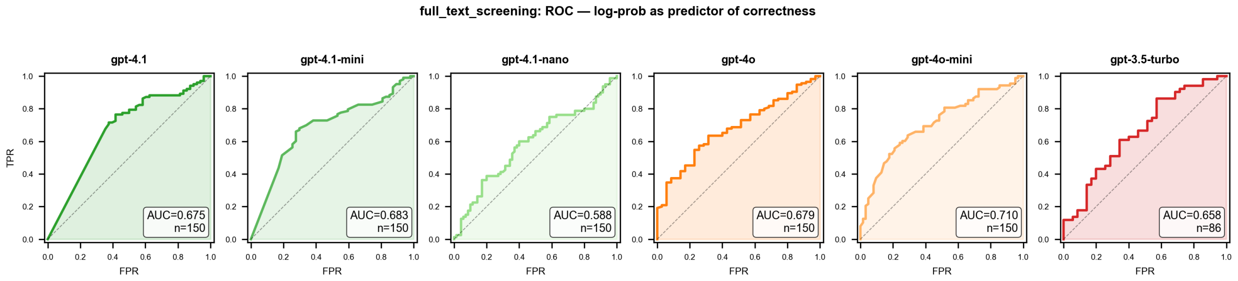

Figure 102: ROC envelope at full-text screening (decision-before variant). Curves are noisier than at abstract screening due to the smaller evaluation set, but the source-model ranking is consistent.

#### ROC envelope for the decision-before variant

**GPT-3.5-turbo context-limit attrition** GPT-3.5-turbo's 16,385-token context window is exceeded by many full-text papers when combined with the prompt and structured-output schema. As a result, GPT-3.5-turbo successfully evaluated only ~94 of 150 papers in this section (the same context-limit issue documented in the full-text screening supplement section). GPT-3.5-turbo rows in the matrices above and the wider GPT-3.5-turbo source-box in the per-source figure both reflect this smaller-N substrate. The conclusion is unaffected — GPT-4o remains the best source — but GPT-3.5-turbo's full-text numbers should be read as estimates over the easier (shorter-paper) subset of the corpus.

##### Data extraction: open-ended vs. multiple-choice

Unlike screening, where every criterion is a single True/False token by construction, data extraction yields multi-token categorical and numeric values (e.g. `"Hospitalized and Non-hospitalized Mix"`, `"3,247"`). The single-token primitive used in the screening sections no longer applies, and the natural extension — *summing* the log-probs across the value-span tokens — is sensitive to the length of the emitted answer in a way that the screening tokens are not.

We took two complementary approaches and report both:

1. **Multiple-choice reformulation** — we rewrote the extraction prompt to constrain each answer to a single letter (A, B, C, …) mapped to candidate values. This restores the single-token primitive used at screening (one token, no length confound) at the cost of changing what the model is asked to do.
2. **Open-ended baseline** — we kept the original multi-token extraction prompt and characterised the resulting summed-log-prob signal directly, plus a battery of robustness checks designed to rule out the most obvious confound (multi-token answer length).

We use the multiple-choice reformulation as the headline log-prob prompt at this stage, but the open-ended results are reported in detail because (a) for some pipelines the multiple-choice reformulation is unavailable (it requires an enumerable candidate set per field) and (b) the multiple-choice reformulation is not free — for three of the six models it materially reduces accuracy, which we document below.

**Multiple-choice reformulation: prompt change** Each categorical and numeric field was reformulated as a multiple-choice question. For categorical fields the candidate set is the ground-truth category list; for numeric fields we presented a list of six candidate values per paper, generated by the model itself in a prior pass over the paper's full text. The model was instructed to emit a single letter (A, B, …) whose log-prob is then the per-field score — extracted by the same `_find_value_span` / `_tokens_in_span` machinery shown in the methodology section.

**Multiple-choice reformulation: accuracy impact** The reformulation is not free. Per-(model, field) accuracy under the open-ended and multiple-choice prompts, side-by-side, with the paired Wilcoxon signed-rank test annotated on each box:

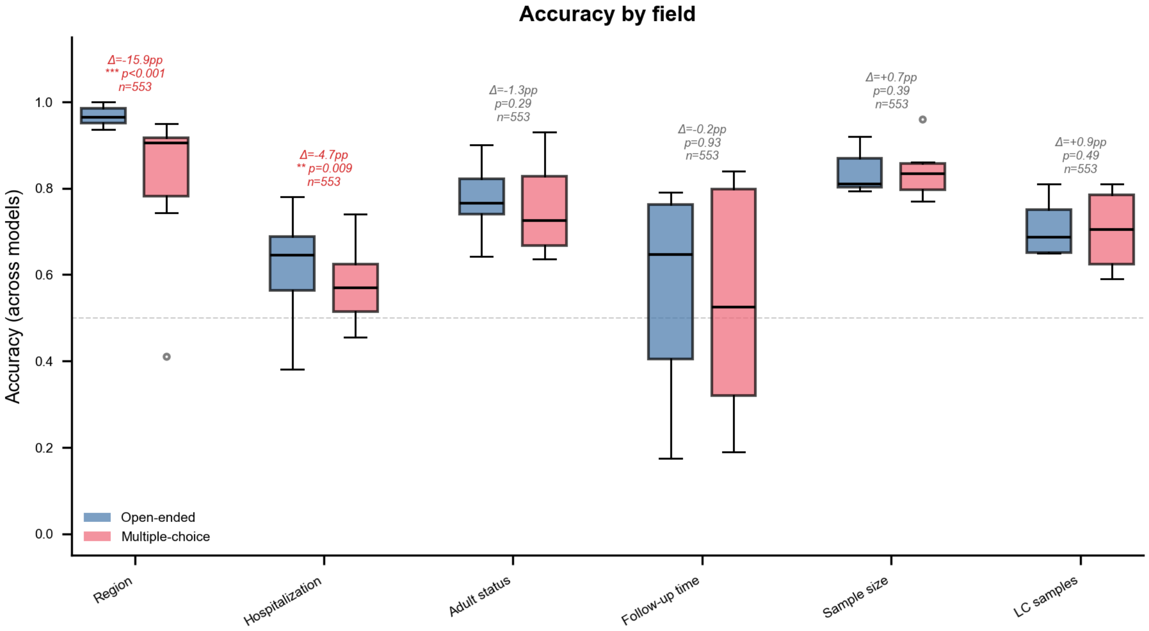

Figure 103: Per-field accuracy under the open-ended (blue) and multiple-choice (pink) prompts, pooled across models. Each box pair is annotated with the per-paper paired $\Delta$ accuracy (in percentage points) and the Wilcoxon p-value. The “follow-up time” field improves substantially under multiple-choice; the other fields are essentially unchanged on average.

Per-(model, field) signed delta (multiple-choice − open-ended), with a single shared x-axis across all four panels so that the magnitude of the effect can be compared across fields:

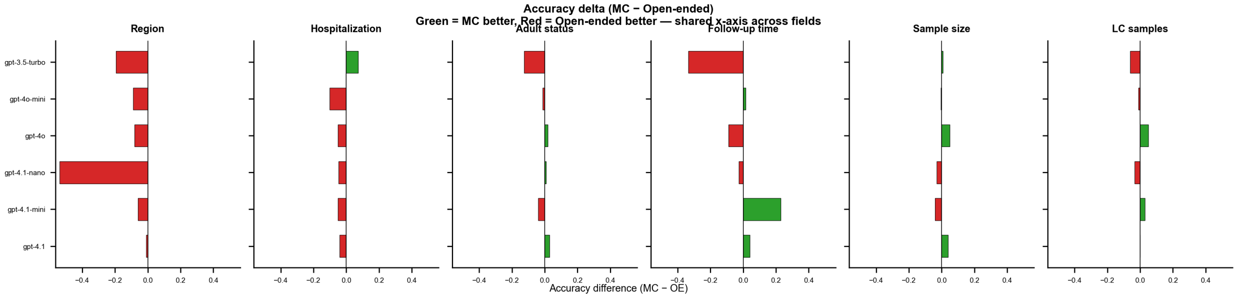

Figure 104: Per-(model, field) accuracy delta (multiple-choice − open-ended). Negative (red) cells indicate the multiple-choice reformulation reduced accuracy. The x-axis is shared across panels.

A per-model Wilcoxon signed-rank test on per-paper accuracy aggregates these into a single significance call per model:

| Model | Mean $\Delta$ accuracy (MC − OE) | Wilcoxon p | Direction |
| --- | ---: | ---: | --- |
| GPT-4.1 | not significant | n.s. | — |
| GPT-4.1-mini | not significant | n.s. | — |
| GPT-4o | not significant | n.s. | — |
| GPT-4o-mini | −3.3 pp | **0.008** | MC worse |
| GPT-3.5-turbo | −9.0 pp | $5 \times 10^{-5}$ | MC worse |

| Model | Mean Δ accuracy (MC − OE) | Wilcoxon p | Direction |
| --- | --- | --- | --- |
| GPT-4.1-nano | −11.2 pp | $3 \times 10^{-7}$ | MC worse |

The reformulation is essentially neutral for GPT-4.1, GPT-4.1-mini, and GPT-4o, and significantly accuracy-reducing for the three weaker models. We use multiple-choice as the headline log-prob prompt at this stage on the strength of the unambiguous single- token score, while explicitly flagging the accuracy cost for those three models in the cost-vs-information frontier discussion.

**Multiple-choice reformulation: AUC results** Under the single-token-per-field prompt, the log-prob is a clean per-token probability of the emitted letter, so per-field AUCs are directly interpretable. Per-field AUC under multiple-choice is much flatter than under open-ended, reflecting that single-token scoring removes the length confound that drove the open-ended per-field spread:

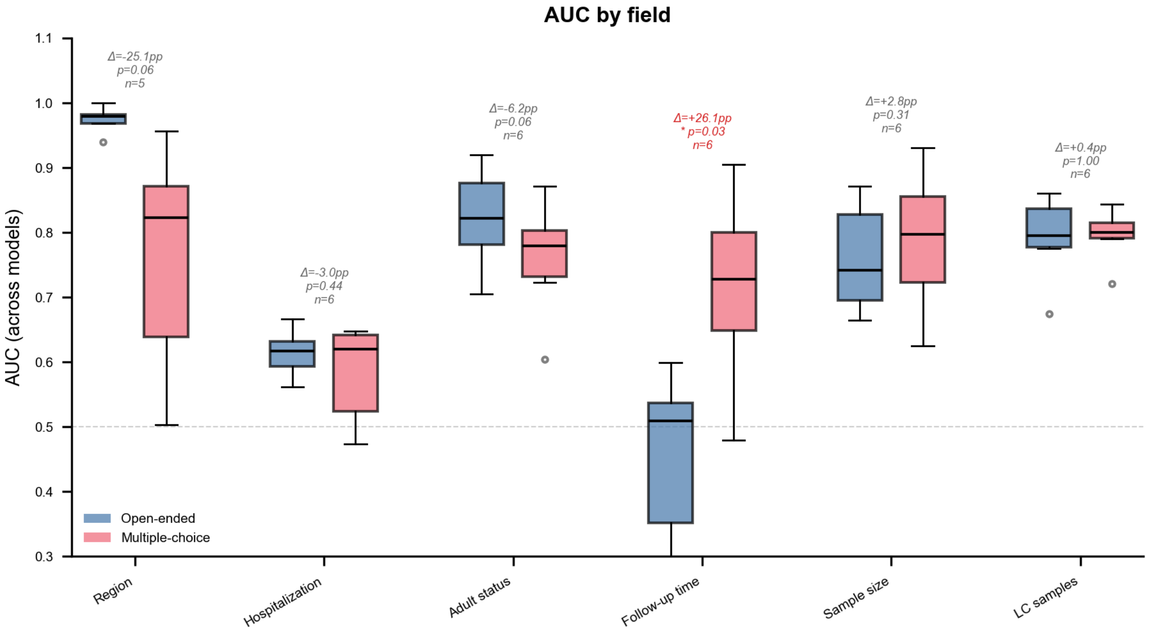

Figure 105: Per-field AUC under the open-ended (blue) and multiple-choice (pink) prompts, pooled across the six log-prob-exposing models. Region drops sharply under multiple-choice ($\Delta = -25.1$ pp, $p = 0.06$) — the open-ended region score is essentially deterministic for the dominant single-token region names. Follow-up time gains sharply ($\Delta = +26.1$ pp, $p = 0.03$) — open-ended follow-up time produces multi-token strings whose summed log-prob is dominated by length and yields a chance-level signal. The multiple-choice profile is more uniform.

Accuracy by GPT-4o source log-prob bin under the multiple-choice prompt shows the monotonic relationship that justifies the headline AUROC numbers:

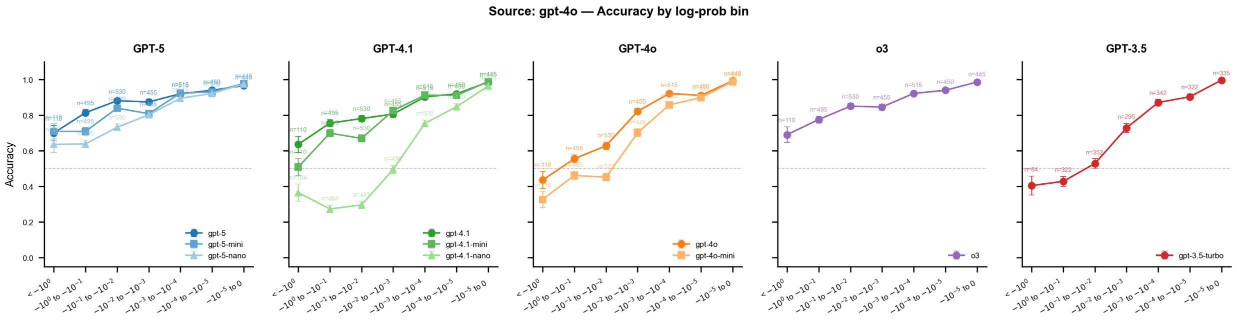

Figure 106: Per-destination accuracy by GPT-4o source log-prob bin at data extraction (multiple-choice variant). Same log-scaled bins, same family grouping as at the screening stages. The relationship is monotonically positive for every destination.

**Multiple-choice cross-model transfer matrix** Same row/column convention as the screening tables — rows are destination models, columns are source models, bold marks the best source per row.

| Destination | GPT-4.1 | GPT-4.1-mini | GPT-4.1-nano | GPT-4o | GPT-4o-mini | GPT-3.5-turbo |
| --- | ---: | ---: | ---: | ---: | ---: | ---: |
| GPT-5 | 0.62 | 0.61 | 0.54 | **0.67** | 0.61 | 0.60 |
| GPT-5-mini | 0.64 | 0.61 | 0.54 | **0.71** | 0.60 | 0.59 |
| GPT-5-nano | 0.67 | 0.65 | 0.54 | **0.73** | 0.61 | 0.57 |
| GPT-4.1 | 0.68 | 0.63 | 0.56 | **0.70** | 0.64 | 0.61 |
| GPT-4.1-mini | 0.68 | 0.65 | 0.57 | **0.74** | 0.64 | 0.60 |
| GPT-4.1-nano | 0.65 | 0.69 | 0.71 | **0.81** | 0.78 | 0.77 |
| GPT-4o | 0.66 | 0.68 | 0.61 | **0.79** | 0.70 | 0.65 |
| GPT-4o-mini | 0.63 | 0.69 | 0.65 | **0.80** | 0.76 | 0.72 |
| o3 | 0.64 | 0.61 | 0.56 | **0.70** | 0.63 | 0.61 |
| GPT-3.5-turbo | 0.67 | 0.71 | 0.63 | **0.81** | 0.71 | 0.67 |

Under multiple-choice, GPT-4o is the best source for *every* one of the ten destination models — the strict universality observed at abstract screening reappears here.

##### Open-ended data-extraction baseline and robustness checks

The headline log-prob results at data extraction use the multiple- choice reformulation above. This section characterises the open-ended alternative — the multi-token primitive — for the case where the multiple-choice reformulation is unavailable.

For multi-token answers the natural per-field score is the **sum of token log-probs over the value-span tokens only** (not over JSON syntax, field names, or other structural tokens). For a multi-token label this is the joint log-prob of the emitted value string:

$$\log p(\text{value}) = \sum_{i=1}^{k} \log p(t_i \mid \text{context},\, t_{<i})$$

The natural worry is that this score is dominated by answer length: a multi-token answer accumulates more (negative) log-prob than a single-token answer simply because there are more tokens to sum, and longer answers correspond to specific fields (`hospitalization_status` and `follow_up_time` are usually 4–5 tokens; `region` is usually 1). The remainder of this section documents the robustness checks we ran. The headline is that the open-ended signal is real but field-dependent — the summed log-prob behaves more like a confidence score than a length proxy, but its discriminative power varies sharply across fields, which is why we recommend multiple-choice at this stage when log-prob is the intended signal.

**Open-ended per-field AUC** Pooled across all six models, per-field AUC under the open-ended prompt (recall: `n` is the number of (model, paper, replicate) observations per field):

| Field | Accuracy | Mean tokens | AUC (raw logp) | AUC (mean logp) |
|---|---:|---:|---:|---:|
| Region | 96.7% | 1.27 | **0.96** | 0.96 |
| Long-COVID samples | 71.7% | 1.20 | 0.81 | 0.81 |
| Total sample size | 85.6% | 1.42 | 0.81 | 0.81 |
| Adult status | 76.0% | 1.07 | 0.74 | 0.74 |
| Hospitalization status | 67.7% | 4.92 | 0.69 | 0.71 |
| Follow-up time | 53.7% | 4.17 | **0.53** | 0.53 |

The two fields with the longest emitted answers (`hospitalization_status` and `follow_up_time`) have the lowest AUCs, and `follow_up_time` is essentially at chance. This is the phenomenon the multiple-choice reformulation fixes: re-encoding follow-up time as a single letter raises its AUC from ~0.53 (chance) to ~0.73, while re-encoding region as a single letter drops its AUC from ~0.96 (essentially perfect) to ~0.82 (competitive with other fields). The two reformulations balance: multiple-choice trades trivially-high AUC on already-easy fields for substantive AUC on previously-hopeless fields.

**Length is not the dominant signal** The first-order length-confound diagnostic is the correlation between per-answer token count and per-answer raw log-prob. Across all 4,644 field observations:

| Statistic | Value |
|---|---:|
| Pearson r (n_tokens × raw logp) | −0.002 |
| Spearman r (n_tokens × raw logp) | +0.047 |

A near-zero Pearson correlation means there is no global linear relationship between token count and the raw score; if length were driving the signal, this number would be substantially negative. The Spearman correlation is small but nonzero, indicating a weak monotonic effect on top of no linear effect — consistent with field-to-field differences (where token count is discrete and field-specific) rather than within-field length-driven score depression.

**Mean-log-prob sensitivity check** A complementary defence: switching from the raw summed log-prob to the per-token mean changes per-model AUC only marginally. If the raw summed log-prob's signal were a token-count artefact, dividing by token count would flip the AUCs substantially.

| Model | Raw logp pooled AUC | Mean-logp pooled AUC | Δ |
|---|---:|---:|---:|
| GPT-4o | 0.79 | 0.77 | −0.02 |
| GPT-4o-mini | 0.78 | 0.78 | −0.01 |
| GPT-3.5-turbo | 0.73 | 0.73 | −0.01 |
| GPT-4.1-mini | 0.72 | 0.71 | −0.01 |
| GPT-4.1-nano | 0.72 | 0.71 | −0.01 |
| GPT-4.1 | 0.64 | 0.63 | −0.01 |

All deltas are within ±0.02 AUC. The conclusion (open-ended log-probs carry real signal) is robust to the choice between raw-summed and per-token-mean as the score primitive.

**Within-field controls** The strongest defence against “the signal is just the model identifying which field is being asked” is to restrict the AUC calculation so that comparisons happen within the same field, or within the same (field, predicted-value) cell, only. The AUC then reports the model’s ability to rank correct vs. incorrect answers *for the same field* — never letting the model exploit the easier- field / harder-field gradient.

We compute four AUC variants per model:

- **Raw pooled** — every (paper, model, replicate, field) row pooled together, scored by raw `logp`. This is the headline number above.
- **Within-field rank** — replace each row’s `logp` with its percentile rank *within the same field*, then compute AUC on the pooled rank scores. This makes the AUC a head-to-head same-field comparison.
- **Weighted mean of within-field AUCs** — compute six per-field AUCs, then average with field-size weights. Equivalent to the micro-averaged within-field AUC.
- **Within-(field, predicted-value) rank** — within each (field, emitted-answer-string) cell, rank by `logp` and compute AUC on the rank. This is the most aggressive control: among answers that emitted *the same string*, does lower log-prob still indicate higher error risk?

| Model | Raw pooled | Within-field rank | Weighted mean within-field | Within-(field, value) rank |
|---|---:|---:|---:|---:|
| GPT-4o | 0.79 | 0.73 | 0.76 | 0.56 |
| GPT-4o-mini | 0.78 | 0.65 | 0.74 | 0.61 |
| GPT-3.5-turbo | 0.73 | 0.68 | 0.74 | 0.60 |
| GPT-4.1-mini | 0.72 | 0.65 | 0.73 | 0.62 |
| GPT-4.1-nano | 0.72 | 0.65 | 0.72 | 0.59 |
| GPT-4.1 | 0.64 | 0.58 | 0.70 | 0.56 |

Two readings of this table:

- The raw pooled AUC drops by 0.05–0.13 under the within-field rank control. Some of the headline AUC *is* the model identifying easy vs. hard fields, but a substantive within-field signal remains. No model collapses to chance.
- The within-(field, predicted-value) rank AUC is 0.55–0.62 — well above chance, but well below the headline. This is the residual signal *after* fully controlling for both the field identity and the emitted answer string. It is consistent with log-prob reflecting genuine per-paper confidence in the emitted answer, not an artefact of tokenisation.

**Open-ended accuracy by GPT-4o log-prob bin** For the open-ended prompt the same monotonic relationship between log-prob and accuracy holds, with the longer-answer fields (`hospitalization_status`, `follow_up_time`) producing flatter curves — a direct visualisation of the field-specific signal strength tabulated above:

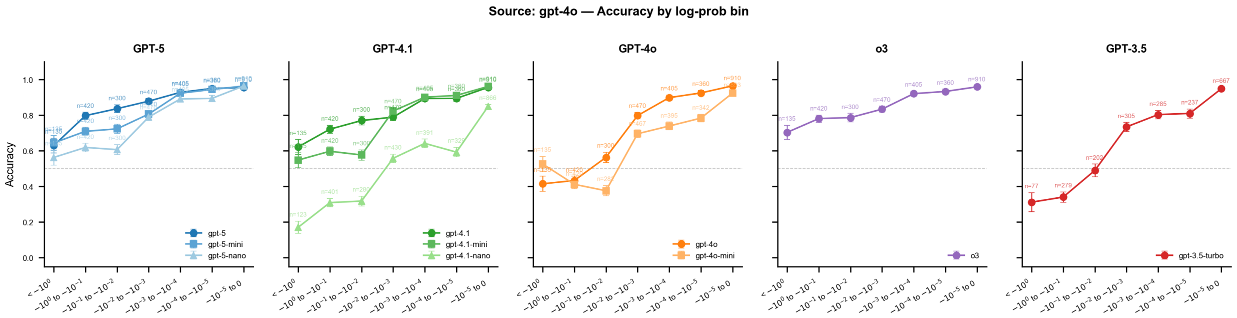

Figure 107: Per-destination accuracy by GPT-4o source log-prob bin at data extraction (open-ended variant). Same log-scaled bins, same family grouping as the multiple-choice version above.

**Replicate stability** For self-reported confidence, replicating the experiment yields two sources of variation: (1) the model might extract a different value, and (2) even for the same extraction the reported confidence can change. For log-probs the situation is fundamentally different — log-probs are a deterministic property of the model's distribution at inference time, so for the *same emitted value* the log-prob should be (nearly) identical across replicates.

We tested this on 455 (paper, model, field) groups in which at least two replicates produced the identical extracted value:

| Statistic | Value |
| --- | ---: |
| Median std dev across replicates | 0.000001 |
| Median range across replicates | 0.000001 |
| 95th-percentile std dev across replicates | 0.18 |

The headline result is that log-probs are essentially deterministic when the answer is held constant. The rare 95th-percentile outliers are small in absolute terms and almost always trace to a different tokenisation path producing the same string value (e.g., `"Hospitalized and Non-hospitalized Mix"` tokenising one way in one replicate and a slightly different way in another).

The practical implication for experiment design is that **one replicate is sufficient for log-prob measurement**. Additional replicates are valuable only insofar as they sometimes sample a *different* answer (where correctness may differ), so for the pure log-prob-as-confidence question we use a single replicate per paper. This is in contrast to the self-reported confidence and ensemble-consensus signals, where stochastic variation in the score itself is the substrate.

##### Cross-stage summary

A single visual summary of the result. In each panel the x-axis groups by *source* log-prob model; within each source group there is one box per *destination* model (colour-coded). Each box is the bootstrap distribution of transfer AUC and the black diamond marks the observed AUC. GPT-4o's source group sits highest at every stage, and within that group all ten destination boxes cluster at the top of the y-axis:

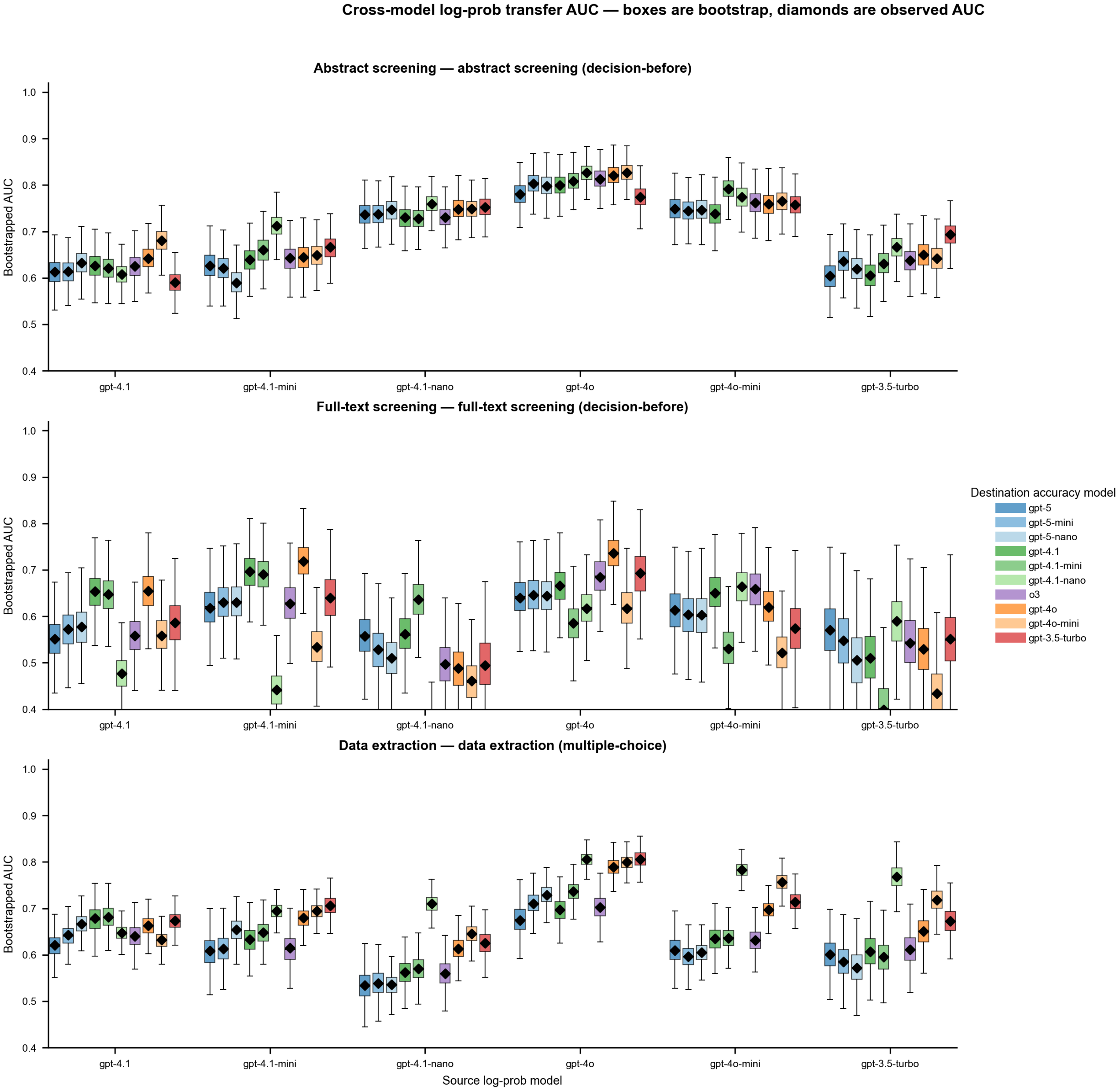

Figure 108: Cross-stage transfer AUC, stacked vertically for the three pipeline stages: abstract screening (decision-before), full-text screening (decision-before), and data extraction (multiple-choice). In each stage the x-axis is grouped by source model; within each group there is one bootstrap-AUC box per destination model. Black diamonds mark the observed (non-bootstrap) AUC for each source/destination pair. The GPT-4o source group sits highest in every stage, with all ten of its destination boxes clustering above the equivalent boxes in any other source group.

GPT-4o is the highest-AUROC source at every stage, with a margin of roughly 0.05 AUROC over the next-best source at abstract screening and a smaller margin at the other two stages. This means that for any model in the ten-model benchmark — including the four GPT-5 and o3 models that don’t expose log-probs themselves — a single GPT-4o pass over the same paper yields the strongest log-prob-based correctness signal we evaluated.

### S4. Recommendations

#### S4.1 Layered correctness signals and stage-specific costs

##### Overview

The four correctness signals characterised in §S3 (cross-model consensus, intra-model replicate consensus, log probabilities, and self-reported confidence) need not be used in isolation. At any pipeline stage they can be layered together into a single composite score that may be more predictive of correctness than any individual source. The main text reports the headline AUROC for the layered signals on the recommended model (or ensemble) at each stage (Fig. 8d–f); this supplement layers on:

- the rank-averaging method we use to combine signals despite their wildly different native scales;
- per-stage cost-vs-AUC frontiers across all ten models (or ten Pareto-frontier ensembles, at full-text screening) for every one of the fifteen signal combinations, not just the recommended pick;
- the full $15 \times 10$ AUC matrix per stage, in heatmap form;
- the Spearman correlation structure between the four raw signals at each stage, which determines when layering is informative vs. redundant;
- a single-page input/output cost decomposition across all three stages, including the data-extraction breakdown that did not fit in Fig. 8g–h.

##### Rank averaging across signals with different native scales

**The problem: signals on different scales** The four signals live on wildly different native axes: cross-model consensus takes ~6 discrete values in `[0.44, 1]` at the screening stages (one value per achievable agreement-fraction across the ten-model ensemble); intra-model replicate consensus takes only three values (`0.4`, `0.6`, `1.0`) for the five-replicate screening setup; log probabilities are negative continuous, with most values close to zero and a long left tail; self-reported confidence is a continuous `[0, 1]` scale with each model occupying a different sub-range of it.

Plotted on a single shared x-axis, the swamping problem is immediate: only log-prob lives below zero, and any unweighted mean of the raw values would let it dominate the combined score.

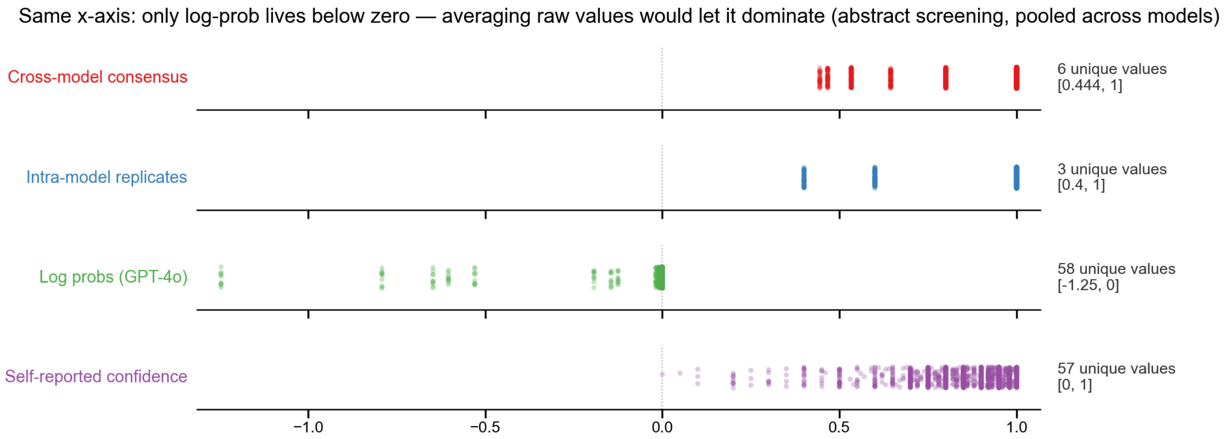

Figure 109: Raw distribution of the four signals at abstract screening, pooled across all ten models, on a single shared x-axis. Only the log-probability signal lives below zero; the other three are confined to `[0, 1]`. The right-hand annotation reports the number of distinct values and the empirical range per signal — intra-model replicates is a three-valued discrete signal, consensus is six-valued, and log-prob and confidence are both continuous but at very different cardinalities. A direct unweighted mean of these raw values would always be pulled down by log-prob and would not meaningfully combine the four signals.

**The algorithm** For each signal we replace its raw value by its **empirical percentile** within that signal's distribution, then take the unweighted mean of the percentiles across the signals being combined:

```python
# For each signal s in the combination:
#   percentile_s[i] = rank of raw_s[i] within raw_s, divided by n
#                     (ties share the average rank)
# Combined score:
#   combined[i]     = mean across signals s of percentile_s[i]

percentile_s = scipy.stats.rankdata(raw_s, method="average") / n   # in
 ↪  [0, 1]
combined     = numpy.mean([percentile_s for s in combo], axis=0)
```

Mean-of-percentiles is itself in `[0, 1]`, is invariant to any monotonic rescaling of any individual signal, and weights each signal equally regardless of its native scale or cardinality. We compute it for every non-empty subset of the four signals — that is, `2^4 − 1 = 15` combinations per (stage, model) pair — and evaluate each via AUROC against per-paper or per-field ground-truth correctness. Confidence intervals come from a 2,000-sample paper-cluster bootstrap.

##### Abstract screening

The cost-vs-AUC grid below summarises every model × every signal combination at abstract screening. Each tile is one of the ten benchmark models; each scatter point is one of the fifteen signal combinations; the y-axis is the rank-averaged combined-signal AUROC and the x-axis is the additive cost of *running every signal in the combination* on 10,000 papers (consensus = all ten models; intra-model = five replicates of the destination model; log-prob = destination model plus one GPT-4o call; confidence = the destination model under the confidence-augmented prompt). Black-outlined markers identify the per-tile Pareto frontier (higher AUC at lower cost than any dominator), connected by a dashed line.

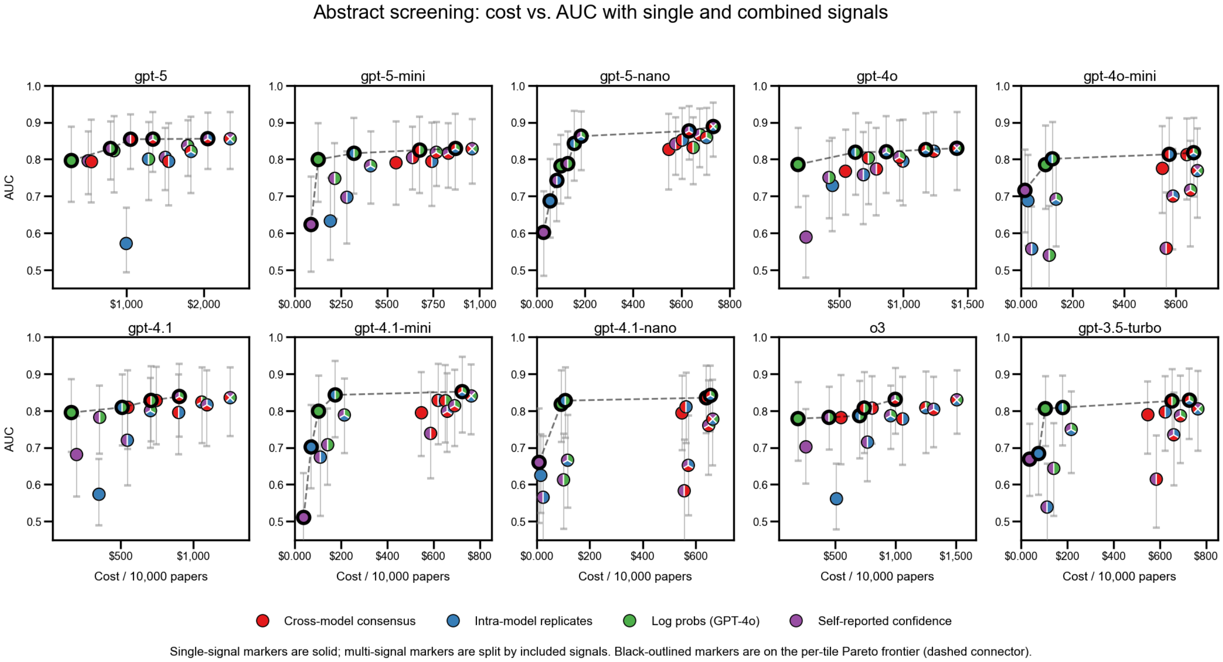

Figure 110: Abstract screening: cost-vs-AUC grid for the 15 signal combinations, one tile per model. The y-axis flips signals whose raw AUROC is below 0.5 so it always reads as “discriminative power”. Black-outlined markers sit on the per-tile Pareto frontier; the dashed connector traces the frontier within each tile. For GPT-4.1-mini — the model recommended in the main text — log probabilities alone and log probabilities + intra-model replicates together dominate the frontier; this is the pattern that drives the main-text recommendation (Fig. 8d).

The $15 \times 10$ AUC matrix in heatmap form makes the per-model best- combination call explicit. Rows are signal combinations grouped by cardinality (single → pair → triple → all-four), columns are models, and the best combination for each column (i.e. each model) is bolded.

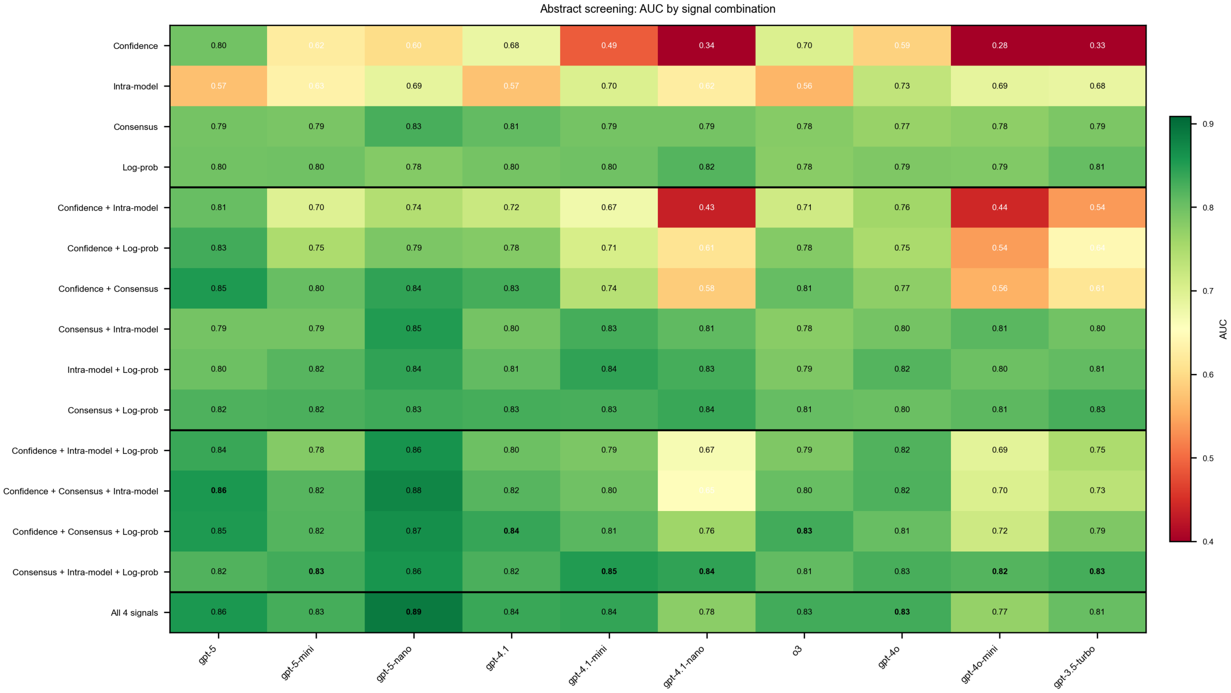

Figure 111: Abstract screening: AUROC per signal combination (rows) × model (columns). The bold value in each column marks that model's best combination. Horizontal black lines separate the four cardinality groups (single, pair, triple, all-four).

Finally, the Spearman correlation between the four raw signals quantifies redundancy. Consensus and log-prob are strongly correlated at abstract screening ($\rho = 0.72$), so layering them produces a smaller gain than their individual AUCs might suggest; intra-model replicates and self-reported confidence are essentially uncorrelated with everything else, so when they carry signal at all they tend to add it.

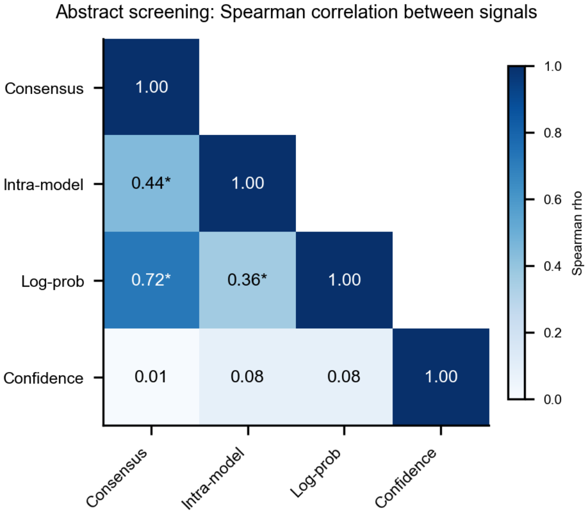

Figure 112: Abstract screening: Spearman correlation (lower triangle) between the four raw signals, pooled across models and papers. The * suffix marks $p < 0.001$. The diagonal is 1.0 by construction; the upper triangle is suppressed as redundant.

#### Full-text screening

At full-text screening we present the same three views twice: once indexed by individual model (matching the abstract-screening and data-extraction sections), and once indexed by the ten Pareto-frontier *ensembles* introduced in the main text (Fig. 8i). The ensemble view is the operationally relevant one — the main-text recommendation at this stage is an ensemble rather than a single model — but the per-model view is included so that the layering behaviour at this stage can be compared like-for-like with the screening and extraction stages.

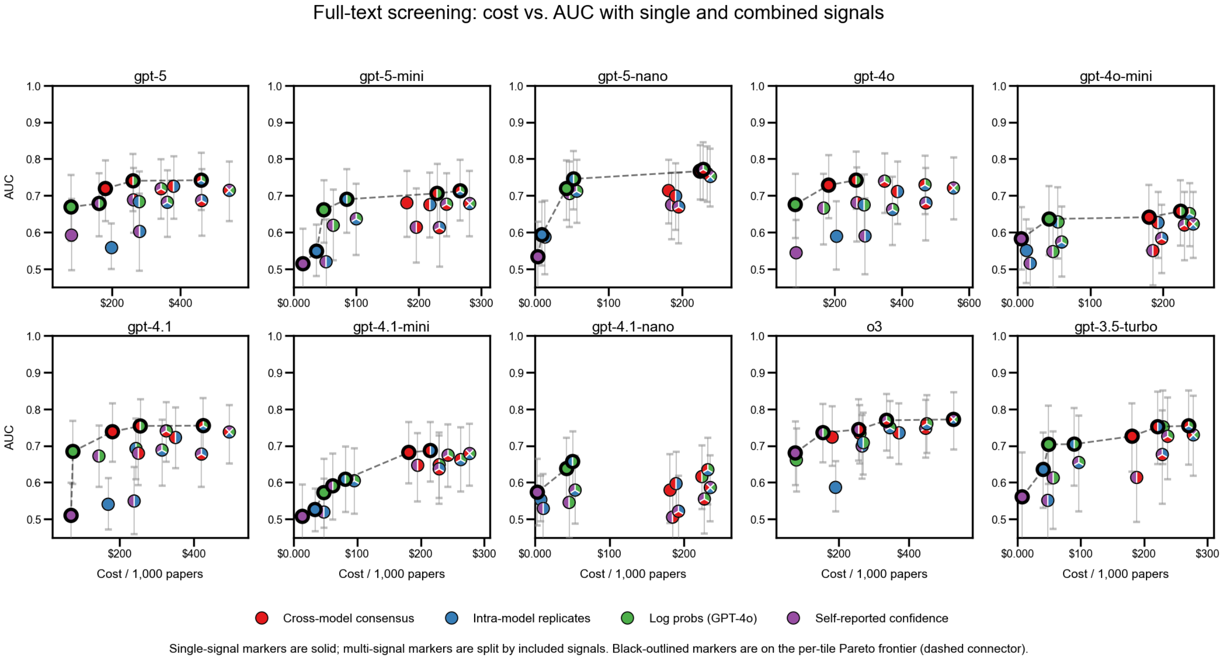

Figure 113: Full-text screening: cost-vs-AUC grid for the 15 signal combinations, one tile per individual model. Same conventions as the abstract-screening grid. AUC values are uniformly lower here than at abstract screening because the full-text evaluation set is smaller (≈150 papers vs. 500) and the per-paper signal is noisier.

#### Cost-vs-AUC grid: individual models

**Cost-vs-AUC grid: Pareto-frontier ensembles** The ten ensembles below are the ones identified in Fig. 8i as sitting on the F1-vs-cost Pareto frontier for full-text screening, ordered from cheapest (Ensemble #1) to most accurate (Ensemble #10). For each ensemble we evaluate the same 15 signal combinations as for individual models, with two adjustments specific to the ensemble setting: (1) consensus is now computed *within the ensemble's members* rather than across all ten benchmark models, and (2) intra-model replicates apply to a single representative member of the ensemble.

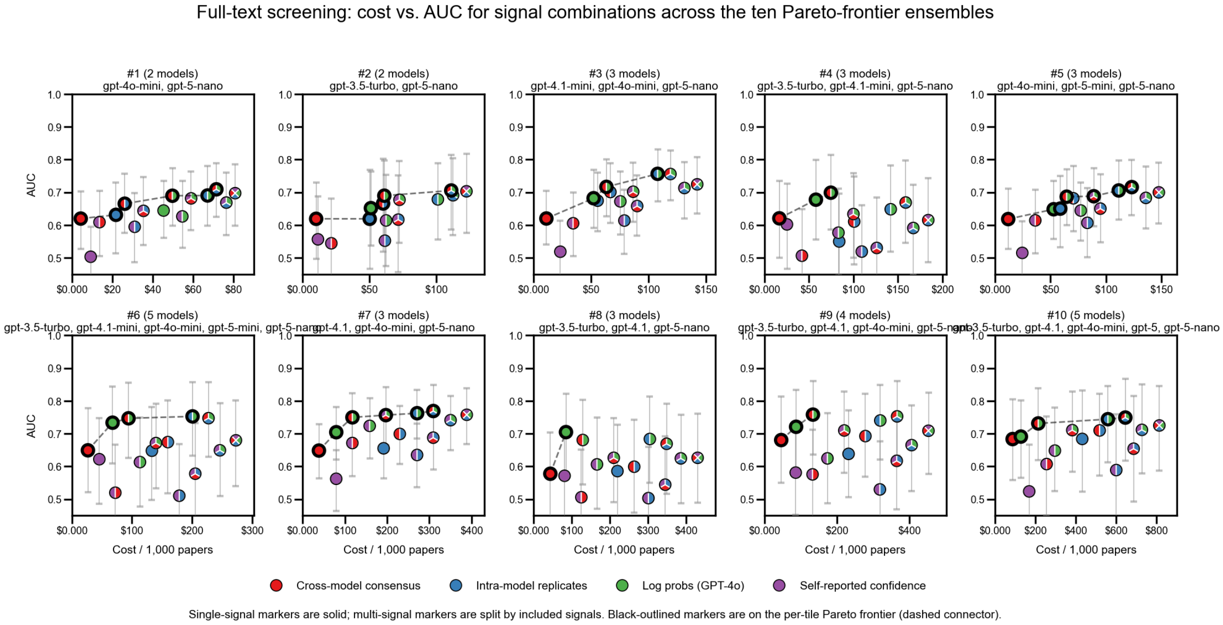

Figure 114: Full-text screening: cost-vs-AUC grid for the 15 signal combinations, one tile per Pareto-frontier ensemble. The headline ensemble in Fig. 8e (Ensemble #10) corresponds to the bottom-right tile. The same Pareto-frontier styling (black outline + dashed connector) is applied per-tile. Layered cross-model consensus + log-prob (with or without intra-model replicates) consistently dominates each tile's frontier.

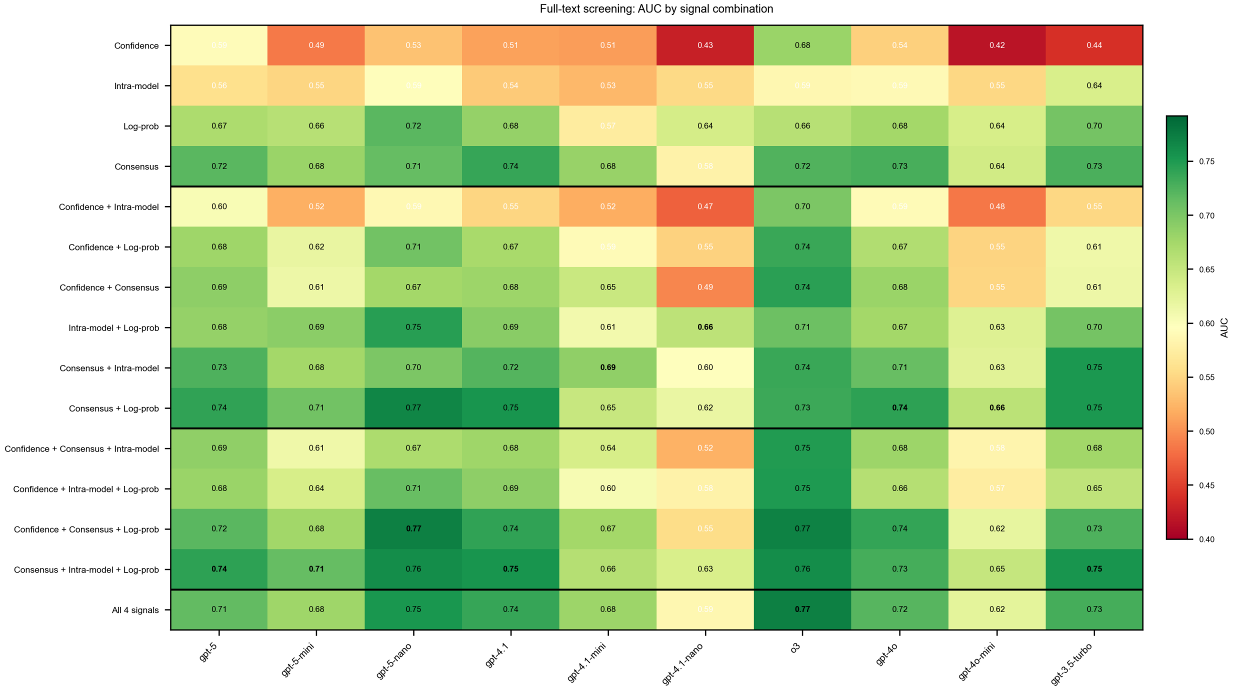

Full-text screening: AUC by signal combination

| | gpt-5 | gpt-5-mini | gpt-5-nano | gpt-4.1 | gpt-4.1-mini | gpt-4.1-nano | o3 | gpt-4o | gpt-4o-mini | gpt-3.5-turbo |
|---|---|---|---|---|---|---|---|---|---|---|
| Confidence | 0.59 | 0.49 | 0.53 | 0.51 | 0.51 | 0.43 | 0.68 | 0.54 | 0.42 | 0.44 |
| Intra-model | 0.56 | 0.55 | 0.59 | 0.54 | 0.53 | 0.55 | 0.59 | 0.59 | 0.55 | 0.64 |
| Log-prob | 0.67 | 0.66 | 0.72 | 0.68 | 0.57 | 0.64 | 0.66 | 0.68 | 0.64 | 0.70 |
| Consensus | 0.72 | 0.68 | 0.71 | 0.74 | 0.68 | 0.58 | 0.72 | 0.73 | 0.64 | 0.73 |
| Confidence + Intra-model | 0.60 | 0.52 | 0.59 | 0.55 | 0.52 | 0.47 | 0.70 | 0.59 | 0.48 | 0.55 |
| Confidence + Log-prob | 0.68 | 0.62 | 0.71 | 0.67 | 0.59 | 0.55 | 0.74 | 0.67 | 0.55 | 0.61 |
| Confidence + Consensus | 0.69 | 0.61 | 0.67 | 0.68 | 0.65 | 0.49 | 0.74 | 0.68 | 0.55 | 0.61 |
| Intra-model + Log-prob | 0.68 | 0.69 | 0.75 | 0.69 | 0.61 | **0.66** | 0.71 | 0.67 | 0.63 | 0.70 |
| Consensus + Intra-model | 0.73 | 0.68 | 0.70 | 0.72 | **0.69** | 0.60 | 0.74 | 0.71 | 0.63 | 0.75 |
| Consensus + Log-prob | 0.74 | 0.71 | 0.77 | 0.75 | 0.65 | 0.62 | 0.73 | **0.74** | **0.66** | 0.75 |
| Confidence + Consensus + Intra-model | 0.69 | 0.61 | 0.67 | 0.68 | 0.64 | 0.52 | 0.75 | 0.68 | 0.58 | 0.68 |
| Confidence + Intra-model + Log-prob | 0.68 | 0.64 | 0.71 | 0.69 | 0.60 | 0.58 | 0.75 | 0.66 | 0.57 | 0.65 |
| Confidence + Consensus + Log-prob | 0.72 | 0.68 | **0.77** | 0.74 | 0.67 | 0.55 | 0.77 | 0.74 | 0.62 | 0.73 |
| Consensus + Intra-model + Log-prob | **0.74** | **0.71** | 0.76 | **0.75** | 0.66 | 0.63 | 0.76 | 0.73 | 0.65 | **0.75** |
| All 4 signals | 0.71 | 0.68 | 0.75 | 0.74 | 0.68 | 0.59 | **0.77** | 0.72 | 0.62 | 0.73 |

Figure 115: Full-text screening: AUROC per signal combination (rows) × model (columns). Same layout as at abstract screening.

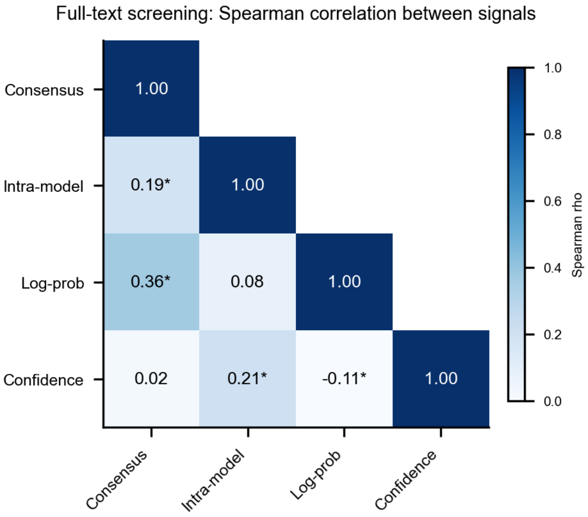

Figure 116: Full-text screening: Spearman correlation (lower triangle) between the four raw signals. The consensus-log-prob correlation is weaker here than at abstract screening ($\rho = 0.36$ vs. 0.72), and self-reported confidence picks up a small but nonzero negative correlation with log-prob.

##### AUC heatmap and signal correlation

##### Data extraction

At data extraction each “item” is a (paper, field) pair rather than a (paper) pair, so consensus, replicate, and log-prob signals are all evaluated at field granularity, and the cost normalisation switches from 1,000 papers to 100 fields.

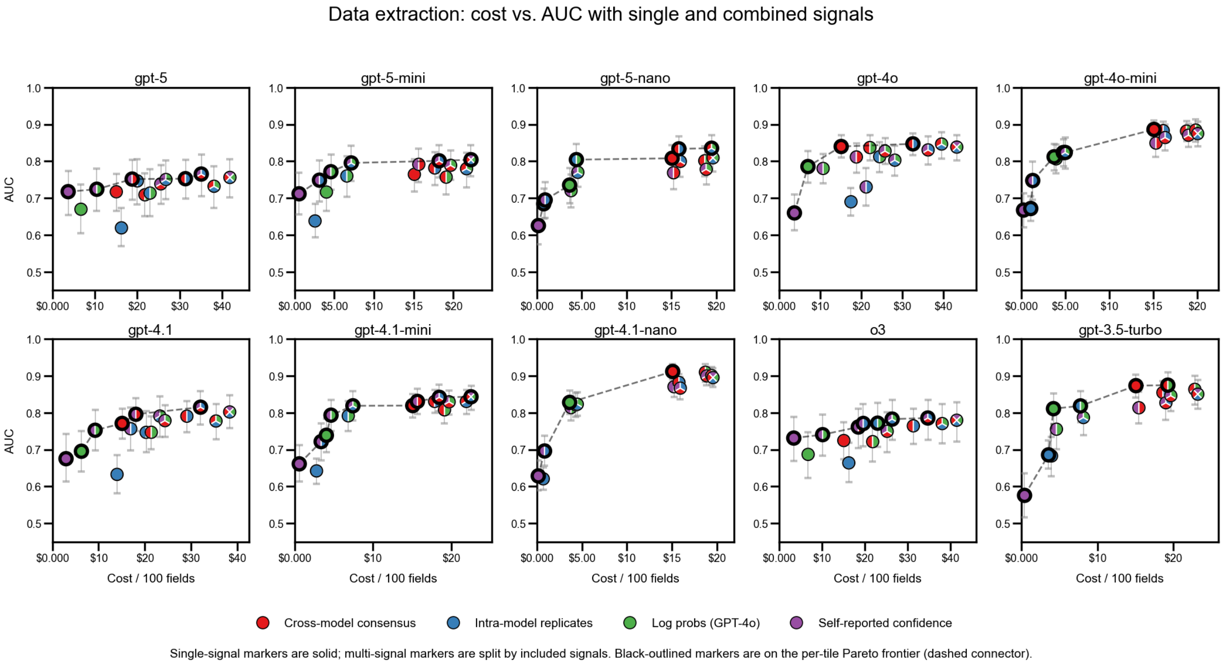

Figure 117: Data extraction: cost-vs-AUC grid for the 15 signal combinations, one tile per model. Same conventions as the screening grids. For GPT-5 — the model recommended in the main text at this stage — self-reported confidence alone and self-reported confidence + log probabilities together occupy the lowest-cost portion of the frontier; the four-signal combination delivers the highest AUC.

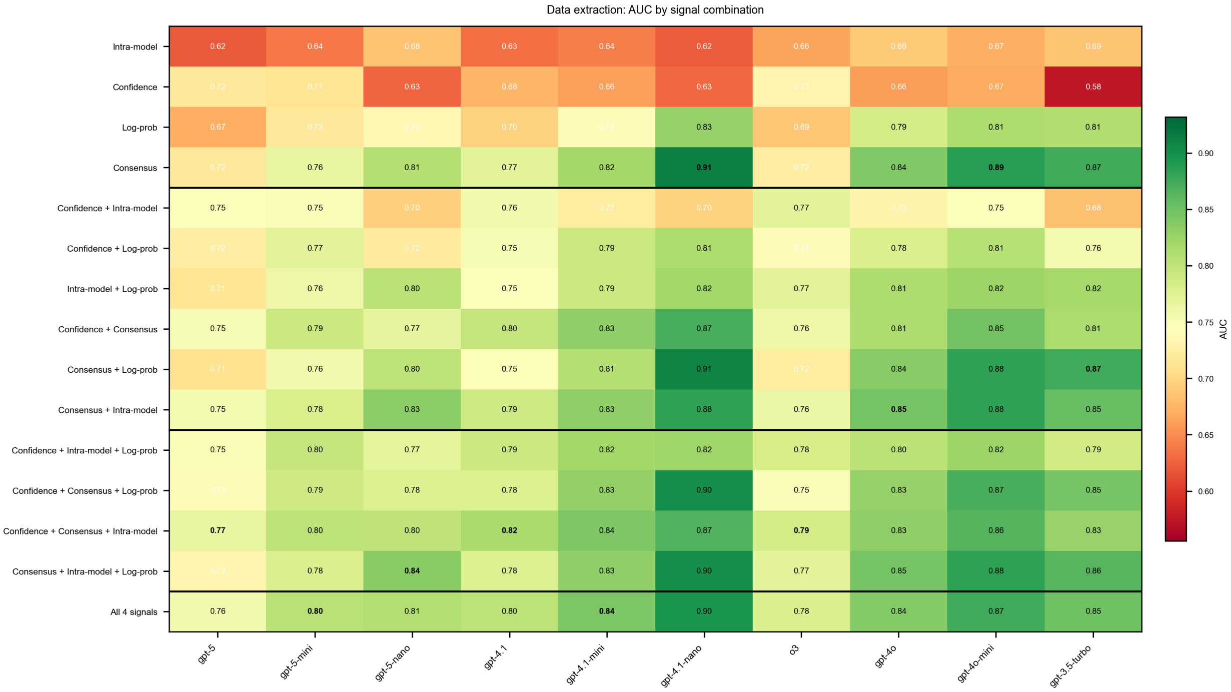

Figure 118: Data extraction: AUROC per signal combination (rows) × model (columns). At this stage cross-model consensus is the strongest single signal for many models (e.g. GPT-4.1-nano AUROC 0.91 from consensus alone) and the four-signal combination is competitive with or better than every smaller combination.

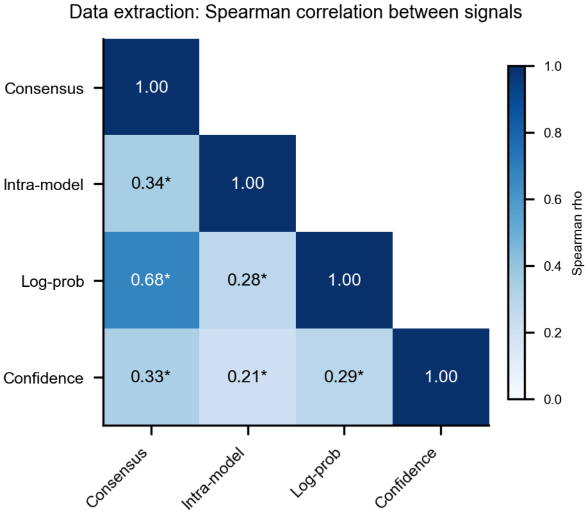

Figure 119: Data extraction: Spearman correlation (lower triangle) between the four raw signals. All six off-diagonal correlations are positive and statistically significant; consensus and log-prob are again the most strongly correlated pair ($\rho = 0.65$).

#### Cost decomposition across stages

The cost normalisations used throughout this supplement (cost per 10,000 papers, 1,000 papers, and 100 fields) follow the main-text convention (Fig. 8g–h), which decomposes per-stage cost into input-token and output-token contributions.

Fig. 8 shows this decomposition for abstract screening and full-text screening only; we include the data-extraction decomposition here for completeness, stacked vertically with the other two for direct comparison.

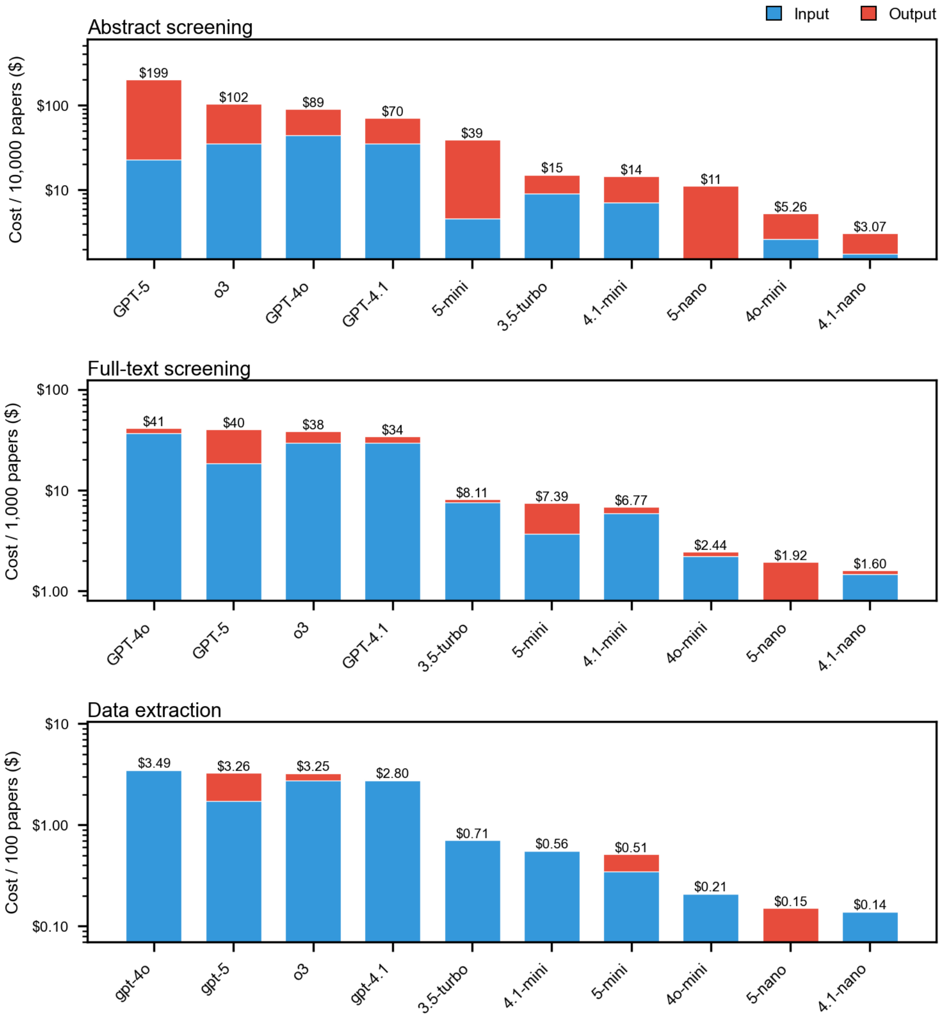

Figure 120: Per-stage stacked input/output token cost across all ten models, sorted descending within each panel. The y-axis is log-scaled so the cheap models (3–4 orders of magnitude below the most expensive) remain readable. Abstract screening (top) is output-token-dominated for the more expensive models — the model emits a long structured JSON of per-criterion booleans for each short abstract. Full-text screening (middle) is input-token-dominated — the long full-text context dwarfs the structured output. Data extraction (bottom) is similarly input-token-dominated but at a much lower absolute scale because only ≈144 papers reach this stage.

### S5. Temperature ablation

#### S5.1 Temperature ablation on data extraction

##### Setup

Sampling temperature was held at the OpenAI default value (1.0) for every experiment reported in the main text. This supplement reports a focused ablation in which sampling temperature is varied across three settings — T=0, T=1, T=2 — to ask whether either of the headline phenomena reported elsewhere in the paper is sensitive to that default choice. Specifically:

- §S5.2 asks whether single-call data-extraction accuracy is robust to the default temperature setting, or whether it shifts when temperature is changed.
- §S5.3 asks whether the ensemble-by-replicates correctness signal (§S3.2 in the main text) — which is bounded above by how diverse replicates can be at default temperature — can be strengthened by raising temperature and unlocking more replicate diversity.
- §S5.4 asks the symmetric question for replicate majority voting (§S2.2): does the small voting benefit observed at default temperature grow when replicates are forced to disagree more often?
- §S5.5 integrates §S5.2–S5.4 by asking what the *net* effect on accuracy is when sampling temperature is raised and replicate voting is applied jointly, relative to the default-temperature, single-call baseline.

**Scope: which models support which temperatures** Only six of the ten benchmark models accept non-default temperature values: gpt-3.5-turbo, gpt-4o, gpt-4o-mini, gpt-4.1, gpt-4.1-mini, and gpt-4.1-nano. The four reasoning models (o3, gpt-5, gpt-5-mini, gpt-5-nano) reject any temperature other than 1.0 — the OpenAI API returns `BadRequestError: Unsupported value: 'temperature' does not support 0 with this model. Only the default (1) value is supported.` for both `temperature=0` and `temperature=0.5`. The cross-temperature analyses in this section therefore restrict to the six common temperature-supporting models. The default-temperature ($T=1$) condition additionally includes the GPT-5 family for context, but the GPT-5 family is excluded from every cross-temperature comparison because it has no $T=0$ or $T=2$ counterpart.

##### Experimental design

The temperature ablation was conducted at the data extraction stage on a deterministic 100-paper sample (`reproduce.temperature.SAMPLE_SIZE`, `SEED=42`). For each of the six common models we ran five replicates at each of $T=0$, $T=1$, $T=2$ — yielding 100 papers × 5 replicates × 6 models × 3 temperatures = 9,000 single-call data-extraction outputs across the three temperature conditions, or 3,000 per condition (plus the GPT-5 family at $T=1$ only).

Cross-temperature statistical tests use Wilcoxon signed-rank tests on per-paper accuracy (paired by paper), Holm-Bonferroni correction across the six models within each metric/comparison family, and a paired paper-cluster bootstrap with 5,000 resamples for AUC deltas. Across-model evidence is combined with a Page-style permutation trend test (200,000 permutations) that tests for a monotonic ordering $T=0 < T=1 < T=2$. The full pipeline lives at:

- `processing/run_3temp_analysis.py` — single-call accuracy, pairwise agreement, error correlation, replicate-consensus AUC, review-effort curves, and the Page omnibus + post-hoc power tests
- `processing/compute_replicate_majority_voting.py` — within-T majority voting at $k=1,3,5$ with analytic tie resolution, per-temperature Wilcoxon / McNemar tests, and the within-T Page trend test on $k$
- `processing/plot_combined_temperature_voting.py` — the integrative $T × k$ comparison anchored on the $T=1$, $k=1$ baseline

##### Single-call accuracy is preserved from T=0 to T=1 but degrades at T=2

The first question is whether the default temperature choice ($T=1.0$) for the rest of the paper is a sensible operating point on single-call accuracy, or whether moving away from it would change the headline numbers. Comparing per-paper accuracy across the three temperatures, no Wilcoxon signed-rank test between $T=0$ and $T=1$ survives Holm correction for any of the six models — the default temperature is statistically indistinguishable from fully deterministic sampling on accuracy. The picture changes at $T=2$: every weaker model loses several percentage points of accuracy relative to either lower temperature, with GPT-3.5-turbo losing the most (−13.52 pp vs $T=0$, $p < 0.001$), and only the strongest models (GPT-4.1 and GPT-4.1-mini) holding their accuracy nearly intact at the higher temperature.

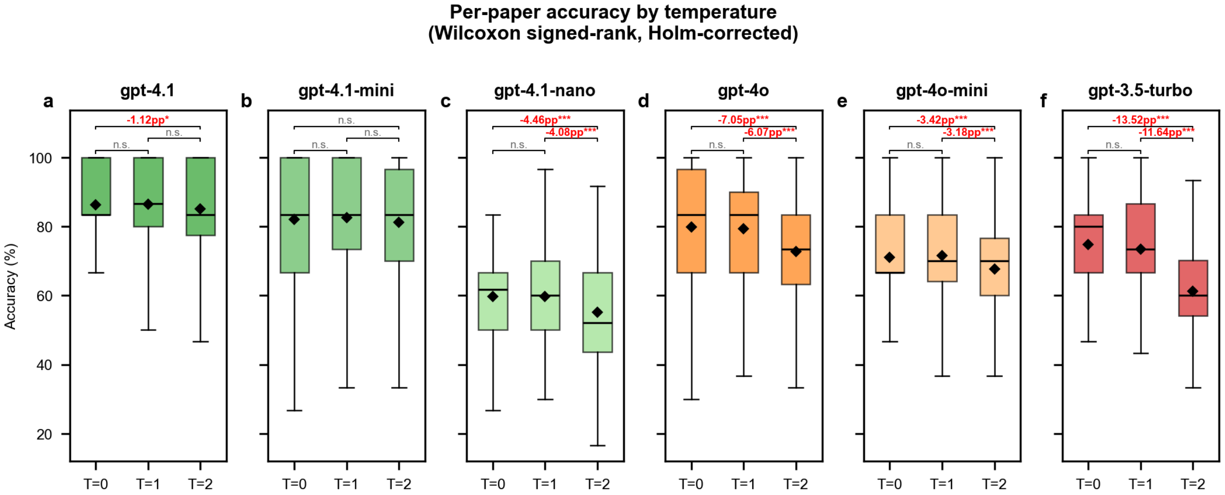

Figure 121: Per-paper data-extraction accuracy by temperature, by model. Boxes show the IQR with median (horizontal line) and mean (diamond). Significance brackets give the paired Wilcoxon delta in percentage points with Holm-Bonferroni correction across the six models within each pairwise comparison family; “n.s.” marks comparisons that fail to reach significance at $\alpha=0.05$ after correction. T=0 vs T=1 is non-significant for every model, indicating that the default temperature used everywhere else in the paper is not driving the accuracy numbers in either direction. T=2 produces statistically significant accuracy losses for four of six models, with the largest absolute losses concentrated in the weaker models (GPT-3.5-turbo, GPT-4o, GPT-4o-mini, GPT-4.1-nano).

Source: `processed_data/3temp_cross_temp_wilcoxon.csv` (the `accuracy` rows).

##### Higher temperature strengthens the ensemble-by-replicates correctness signal

Section §S3.2 of the main text introduced replicate consensus as a correctness signal: when two replicates of the same model produce the same answer, that answer is more likely to be correct. The strength of that signal is bounded above by how much replicates can disagree at all — at T=0, two replicates with the same prompt almost always emit the same output, which leaves the signal with very few discriminating bits.

Raising temperature unlocks more replicate diversity, and the disagreement that emerges is *informative*: it concentrates on items that models are also more likely to get wrong. The two raw diversity measures (pairwise agreement and item-level error correlation) drop monotonically across T=0 → T=1 → T=2:

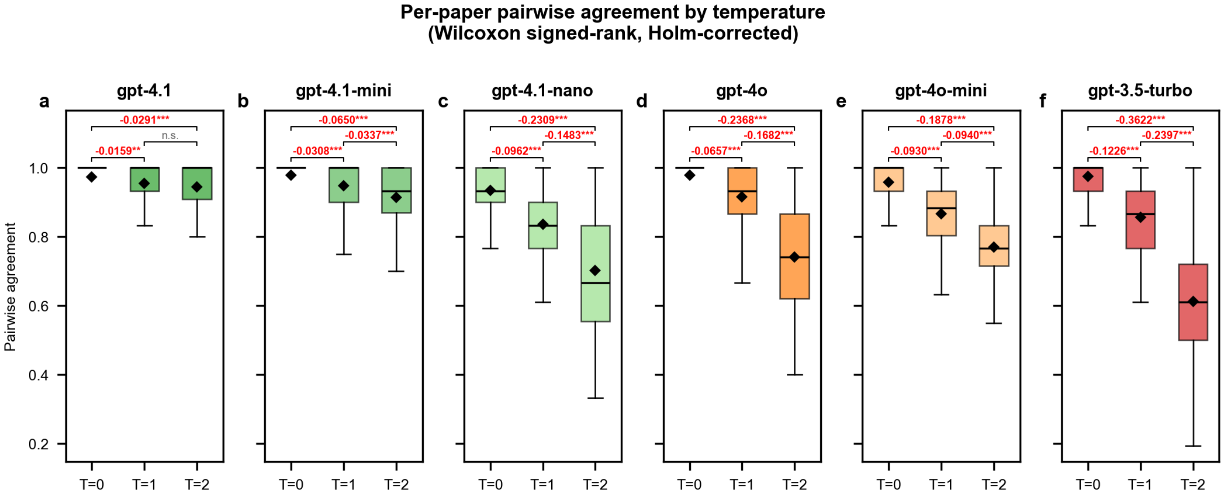

Figure 122: Per-paper mean pairwise agreement across five replicates by temperature, by model. Brackets and “n.s.” annotations as in §S5.2. Pairwise agreement falls monotonically with temperature for every model (delta annotations all negative) and the decreases survive Holm correction in every case except gpt-4.1 and gpt-4.1-mini at $T=0 \rightarrow T=1$. At $T=0$, replicates are near-deterministic; at $T=2$, replicate disagreement is substantial.

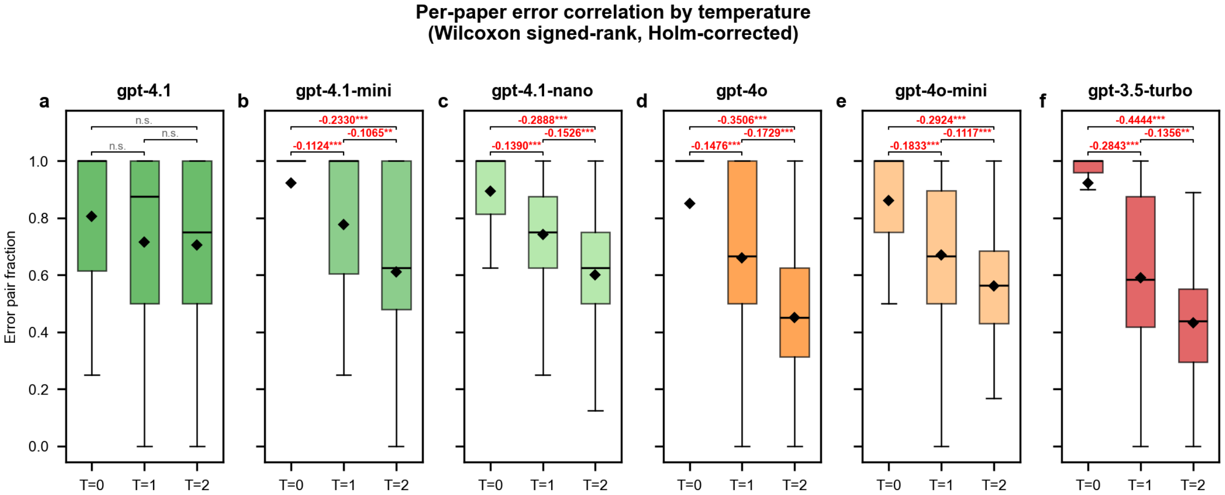

Figure 123: Per-paper error-pair fraction by temperature, by model — the conditional probability that a replicate is wrong given that another replicate of the same model on the same item is also wrong. Brackets and “n.s.” annotations as in §S5.2. Error correlation tracks pairwise agreement: it falls monotonically with temperature for every model. At $T=0$ the error-pair fraction is close to 1 (when one replicate gets an item wrong, almost every other replicate gets the same item wrong in the same way), which is the structural reason replicate majority voting cannot help at default temperature. At $T=2$ the same number drops materially.

When pairwise replicate agreement is used as a per-item score, the resulting AUROC against per-item correctness rises monotonically with temperature for every model. Pairwise tests are well-powered to distinguish $T=0$ from $T=1$ and $T=0$ from $T=2$ (every model significant after Holm), but underpowered to distinguish $T=1$ from $T=2$ individually — a post-hoc power analysis (`processed_data/3temp_auc_power_analysis.csv`) shows that the $T=1 \rightarrow T=2$ deltas (median $\approx 0.03$ AUC) are roughly 2–4$\times$ smaller than the $T=0 \rightarrow T=1$ deltas and would require an order of magnitude more papers to detect at 80% power. To pool evidence across models we run a Page-style permutation trend test on the $6 \times 3$ AUC matrix: the test confirms a highly significant monotonic increase $T=0 < T=1 < T=2$ (Page $L = 83.0$, $p = 0.0003$ across 200,000 permutations).

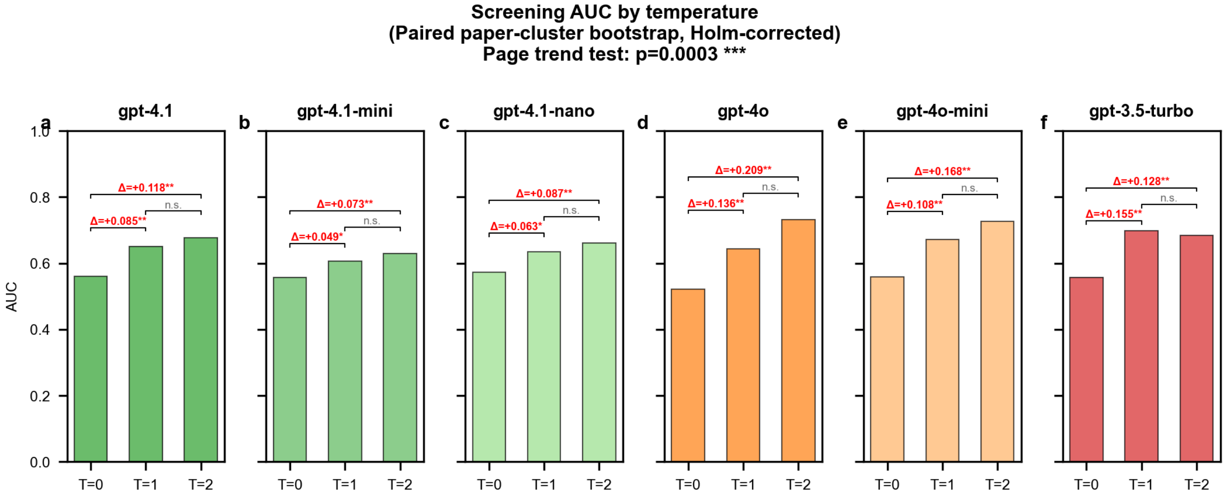

Figure 124: Per-paper replicate-consensus AUROC by temperature, by model. Bars are the per-(model, temperature) AUROC; brackets and red delta annotations come from the paired paper-cluster bootstrap with Holm-Bonferroni correction across the six models per pairwise comparison. Every $T=0$ vs $T=1$ and every $T=0$ vs $T=2$ delta survives correction; the $T=1$ vs $T=2$ deltas are uniformly positive but individually underpowered, motivating the omnibus Page-style permutation trend test reported in the subtitle ($p = 0.0003$).

Source CSVs: `processed_data/3temp_screening_summary.csv` (per-model AUC and review-effort numbers), `processed_data/3temp_auc_bootstrap_tests.csv` (paired-bootstrap deltas with Holm correction), `processed_data/3temp_auc_page_trend_test.csv` (omnibus test), `processed_data/3temp_auc_power_analysis.csv` (post-hoc power for the $T=1 \rightarrow T=2$ pairwise tests).

##### Replicate majority voting benefit grows with temperature

The mirror question to §S5.3 is whether replicate *majority voting* — rather than replicate-consensus *signal* — benefits from higher temperature. The mechanism is the same: at $T=0$, replicates produce near-identical outputs with highly correlated errors, so the majority vote has nothing to correct; raising temperature creates the disagreement that the vote can exploit.

Within each temperature condition we computed majority-vote accuracy at $k = 1, 3, 5$ replicates (averaging analytically over all $C(5,k)$ subsets and using analytic tie resolution), and tested whether accuracy increases monotonically with $k$ via a Page-style trend test pooled across the six common models. The mean per-model $k=5 - k=1$ benefit on common papers (the “voting benefit”) grows by an order of magnitude from $T=0$ to $T=2$:

| Temperature | Page L | p | Mean $k=5 - k=1$ voting benefit |
| --- | --- | --- | --- |
| $T=0$ | 78.0 | 0.058 | +0.20 pp |
| $T=1$ | 78.0 | 0.057 | +0.43 pp |
| $T=2$ | 80.0 | 0.013 | **+4.67 pp** |

Source: `processed_data/{t0,t1,t2}_page_trend_test.csv` and `processed_data/cross_temp_votin`[illegible] The pattern is consistent with the §S5.3 finding that pairwise agreement and error correlation both fall significantly across $T=0 \rightarrow T=1 \rightarrow T=2$: at lower temperatures, replicates produce near-identical outputs with highly correlated errors, leaving little diversity for majority voting to exploit. At T=2, reduced inter-replicate agreement introduces sufficient diversity for voting to meaningfully correct errors, amplifying the benefit by an order of magnitude.

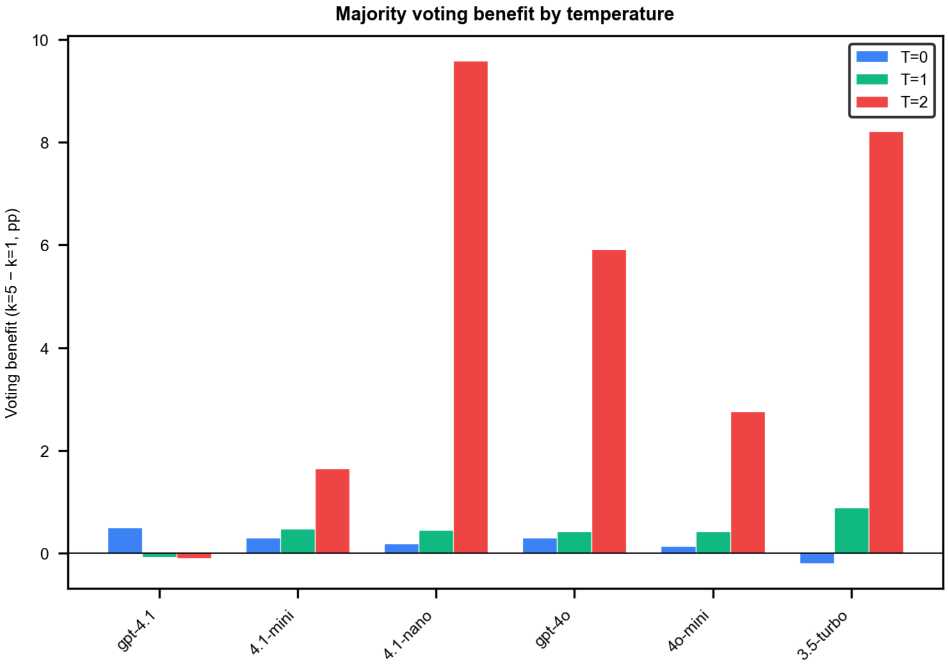

Figure 125: Mean replicate-voting benefit (k=5 majority-vote accuracy minus k=1 single-call accuracy, in percentage points) by model and temperature. T=2 (red) produces a substantially larger voting benefit than T=0 (blue) or T=1 (green) for every weaker model — most strikingly GPT-4.1-nano (≈+9.5 pp at T=2), GPT-3.5-turbo (≈+8.2 pp at T=2), and GPT-4o (≈+5.9 pp at T=2). For the strongest temperature-supporting model (GPT-4.1) the voting benefit remains near zero at every temperature, reflecting a ceiling on extractable per-paper accuracy.

##### Net effect when temperature and replicate voting are combined

The §S5.2 and §S5.4 results pull in opposite directions: raising temperature from T=1 to T=2 *loses* a few percentage points of single-call accuracy for most models (§S5.2) but *gains* a much larger replicate-voting benefit (§S5.4). The integrative question is whether the gains and losses cancel in practice, or whether one dominates.

To answer this on a like-for-like basis we restrict to the subset of papers common to all temperatures for each model and compute paired accuracy deltas against the T=1, k=1 baseline (the default-temperature single-call condition used throughout the rest of the paper). For each of the eight non-baseline (T, k) cells we compute the per-paper delta vs. the baseline on the common-paper subset and a 95% bootstrap confidence interval.

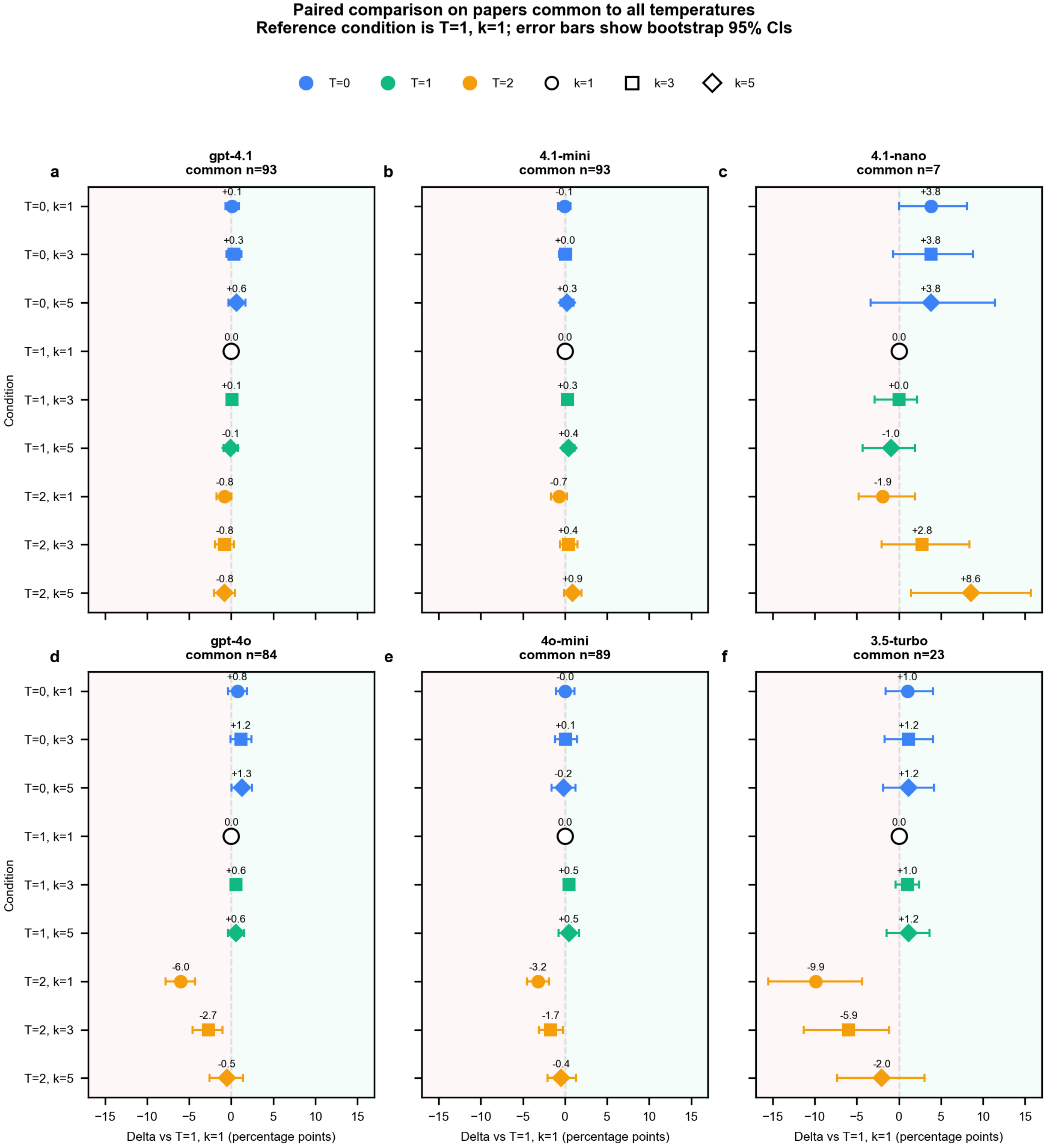

Figure 126: Per-model paired accuracy delta vs the T=1, k=1 baseline on the paper subset common to all three temperatures. Each panel is a model; the eight non-baseline (T, k) cells are arrayed along the x-axis; the y-axis is mean per-paper accuracy delta in percentage points; error bars are 95% bootstrap CIs. The reference horizontal line is the T=1, k=1 baseline. For the strongest models (GPT-4.1, GPT-4.1-mini) the T=2 voting benefit roughly cancels the T=2 single-call accuracy loss, so (T=2, k=5) sits close to baseline. For GPT-4.1-nano the (T=2, k=5) cell jumps substantially above baseline — the voting benefit overwhelms the single-call accuracy cost. For GPT-3.5-turbo the deltas at T=2 are net-negative with wide error bars: the single-call accuracy loss is too large for voting to recover.

Read together: at default temperature, replicate majority voting buys almost nothing on data extraction (§S2.2 in the main text). The headline reason is the high replicate error correlation at the default temperature — at T=1 the median per-item error-pair fraction is close to 1, so replicates are wrong together when they are wrong at all. Pushing temperature up to 2.0 substantially reduces that error correlation and substantially increases the replicate-consensus correctness signal, at a modest single-call accuracy cost that is partially or fully offset by the voting benefit for stronger models and that is net-positive for the weaker GPT-4.1-nano. The trade-off is not uniformly favourable — on GPT-3.5-turbo, single-call accuracy degrades faster than voting can recover — but for the GPT-4.1 family it points to higher temperature plus majority voting as a viable operating point for data extraction if a stronger replicate-consensus signal is the priority.

Source: `processed_data/paired_vs_t1_k1_common_papers.csv` (paired deltas and bootstrap CIs), `processed_data/combined_per_paper_accuracy.csv` (the per-(model, paper, T, k) accuracy table that the paired comparison is built from).
